# Evolutionary Analysis of Interferon Epsilon Reveals Eutherian Origin, Pseudogenisation and Divergent Promoter Region Structure across Phylogeny

**DOI:** 10.64898/2026.11.30.770323

**Authors:** Eithne Alison Cunney, Nicole Campbell, Paul Hertzog, Cliona O’Farrelly, Máire Ní Leathlobhair

## Abstract

Interferon epsilon (IFNε) is an atypical member of the type I interferon family. Due to its divergent expression pattern and regulation, its evolutionary history and distinct functions remain unclear. To elucidate this, we undertook a study of the evolutionary processes impacting the protein-coding and regulatory gene sequences of IFNε in mammals. Comparative phylogenetic and syntenic analysis support a single origin of mammalian IFNE near the base of Eutheria. Extensive genome screening identified intact *Ifne* orthologs across all major Eutherian clades, but not in Metatherian or Prototherian genomes. Vertebrate genes annotated as *Ifne* outside Eutheria were not orthologous to mammalian *Ifne*. Comparative genome annotations further revealed recurrent *Ifne* pseudogenisation events across several Eutherian lineages. In silico analysis of the upstream promoter region of *Ifne* showed conservation of predicted ETS-family binding motifs, with heterogeneous conservation of steroid-receptor, antiviral-response and embryonic development-associated motifs. Together, these findings point to an ancestral function of IFNε in the divergence of Eutheria.

## Introduction

Interferon epsilon (IFNε) is a type I interferon that provides antiviral and antibacterial immunity in mucosal epithelia, notably the female reproductive tract, respiratory tract and gastrointestinal tract (Hardy et al., 2004; Fung et al., 2013). Like other type I interferons, IFNε binds the type I interferon receptor (IFNAR1/2) and initiates the Janus kinase (JAK) / signal transducer and activator of transcription (STAT) pathway. This leads to the upregulation of interferon-stimulated genes (ISGs), which encode a large family of proteins that orchestrate many protective functions (Stetson and Medzhitov, 2006; Schneider et al., 2014). While the rest of the type I interferon family are rapidly induced following pattern-recognition receptor (PRR) engagement by microbial ligands, IFNε is constitutively expressed in epithelial tissues in the absence of infection (Hardy et al., 2004; Fung et al., 2013; Stetson and Medzhitov, 2006). Interestingly, it is under hormonal control, and its expression fluctuates with the oestrus cycle and throughout pregnancy. IFNε is stimulated by oestrogen, while progesterone leads to its downregulation (Fung et al., 2013; Bourke et al., 2022). Despite its deviation from the dogma of type I interferons, studies in humans, mice and the rhesus monkey have demonstrated that IFNε plays a distinct role in mucosal antiviral defence (Fung et al., 2013; Casazza et al., 2026; Demers et al., 2014). In the reproductive tract, knockout of *Ifne* causes increased susceptibility to herpes simplex virus-2, Zika virus and *Chlamydia muridarum* (Fung et al., 2013; Coldbeck-Shackley et al., 2023). In the gastrointestinal tract, *Ifne* depletion in mice causes increased susceptibility to enteric viral infection (Casazza et al., 2026). Beyond antiviral and antibacterial functions, Ifne exhibits tumour-suppressive activities in ovarian cancer. *In-vitro* human and mouse studies show that IFNE inhibits tumour cell line proliferation, induces apoptosis of cancerous cells and activates immune cells associated with anti-tumour immunity (Marks et al., 2019).

Compared to IFNα and IFNβ, there have been fewer publications on IFNε, leaving considerable knowledge gaps about its function and regulation (National Center for Biotechnology Information, 2026). This makes the evolutionary history of IFNε particularly unclear. Thus far, IFNε has been characterised in a range of species (Hardy et al., 2004; Demers et al., 2014; Yang et al., 2013; Robertsen, 2018). We are particularly interested in the evolution of IFNε in the three subclasses of mammals: Prototheria, Metatheria and Eutheria. Prototherians are oviparous mammals that still possess mammary glands and hair, including the duck-billed platypus and various echidna species (Flannery et al., 2022). Metatherians, such as kangaroos and koalas, are viviparous; they give birth after a short gestation period, followed by maturation of the offspring in an external abdominal pouch via lactation (Shiura et al., 2026; Jones et al., 2018). Eutherians, often referred to as ‘true placental mammals’, span a wide range of species, from humans and mice to whales and dolphins. Eutherians developed the chorioallantoic placenta, formed by the fusion of the embryonic allantois and chorion (Shiura et al., 2026). Within Eutherians, there is much variability in placentation. There are different placenta shapes, interdigitation patterns and interhaemal layer morphologies, adding complexity and variety to their reproductive strategies (Furukawa et al., 2014; Enders and Carter, 2012; Wildman et al, 2006). These mammalian lineages provide distinct models for the evolutionary changes in reproduction and placentation.

The type I interferons comprise an extensive family of subtypes with some specificity in their expression and perhaps functions. However, their many overlapping functions, which can lead to a relaxation of selection pressures that would retain an individual interferon’s function (Wang et al., 2006; Chandrasekaran and Betrán, 2008). This can create a pseudogene, a once-functional copy of a gene that can no longer be transcribed or translated into its original functional protein (Wang et al., 2006; Chandrasekaran and Betrán, 2008; Mercuri et al., 2026). Evidence of this can be seen in *Ifnw* (Li et al., 2017) and *Ifnl* (Fox et al., 2009) in humans, as well as in 7% of human Ifne sequences that contain a common nonsense mutation (Manry et al., 2011). Additionally, the Sunda pangolin carries a single pseudogenised copy of *Ifne* (Ahmad et al., 2023). In this study, we reconstruct the origin and evolutionary history of IFNε across vertebrates. To this end, we compiled and identified IFNE orthologs and pseudogenes across a broad taxonomic range and test for recurrent loss and changes in selective constraint in Eutherian mammals. We queried true intact IFNE orthologs to identify evidence of positive and purifying selection. We additionally examined the evolution of the proximal cis-regulatory architecture of IFNε, relative to IFNα, IFNβ and IFNκ, to predict the distinct transcriptional regulation of IFNε.

## Results

### IFNE originated in an ancestor to Eutheria and is absent from Metatheria and Prototheria

To investigate the evolutionary origin of IFNε within the type I interferon family, we reconstructed phylogenetic relationships among IFNα, IFNβ, IFNκ, IFNω and IFNε sequences from a diverse set of mammals, reptiles, birds and fish. Interferons demonstrate extensive lineage-specific duplication and diversification, particularly evident within the IFNα subfamily, which comprises 13 subtypes in humans with 70-100% amino acid identity (Hardy et al., 2004) (*Figure 1A*). Despite this complexity, IFNε formed a well-supported monophyletic group within the gene tree (*Figure 1B*). Notably, the IFNε sequence of the Fleay’s barred frog (*Mixophyes fleayi*) does not cluster with the rest of the IFNε clade, instead grouping with reptilian IFNα sequences.

**Figure 1.**
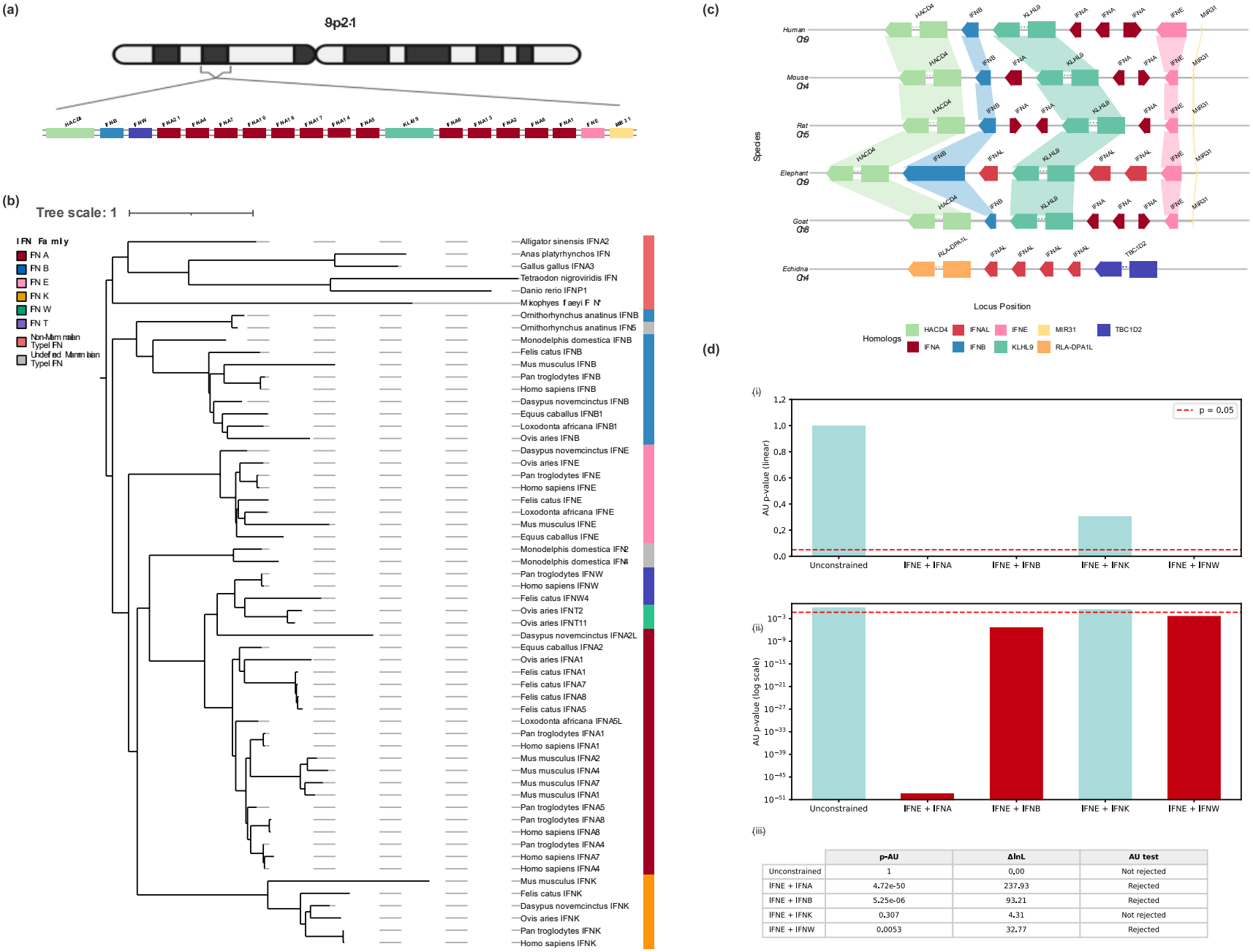
Conserved locus structure and genomic evolution of type I interferons. **(A)** Illustrative overview of the type I interferon locus in chromosome 9 of humans (not proportional). Created in https://BioRender.com. **(B)** Maximum-likelihood phylogenetic analysis of type I interferons across vertebrates rooted on the non-mammalian vertebrate lineages. “*” indicates database name replaced by broader lineage (original names in *Supplementary Table 3*). “L” suffix indicated type I interferon-like sequences. **(C)** Local synteny across the type I interferon locus in Eutherian (n=5) and non-Eutherian (n=1) mammal chromosomes. Arrows indicate gene position and strand direction. Longer gene sequences are compressed. Elephant Mir31 was placed by orthologue mapping using UCSC Genome Browser. This illustration serves as an overview of the conserved synteny of the type I interferon family in mammals, not a complete representation of IFNA and IFNA-like genes across species. **(D)** Constraint phylogenetic analyses comparing alternative evolutionary relationships of IFNε. Bar chart shows AU test p-values for each constrained topology. Table reports the p-AU, ΔlnL and hypothesis rejection status. Approximately unbiased (AU) tests were implemented in IQ-TREE v3.1.2 with 10,000 bootstrap replicates.

We then examined the local synteny of the type I interferon cluster across a select set of species (human, mouse, rat, elephant, goat and echidna). In all surveyed mammals, IFNε was located within the type I interferon locus and remained physically linked to neighbouring *IFNα* paralogs and the Mir31 short non-coding RNA. We found no evidence that IFNε emerged through transposition from another genomic location (*Figure 1C*). There was no evidence of an IFNε ortholog in this conserved position of the non-placental echidna. Other type I interferons were identified in this species.

To further elucidate the origin of IFNε, we conducted constrained phylogenetic analyses testing alternative sister-group relationships between IFNε and other type I interferons (IFNα, IFNβ, IFNκ and IFNω). Approximately unbiased (AU) tests rejected the hypotheses that IFNε is sister to IFNα, IFNβ or IFNω (p-AU < 0.05). In contrast, the hypothesis that IFNε forms a sister relationship with IFNκ could not be rejected (p-AU = 0.31) (*Figure 1D*).

To determine the species distribution of IFNε, we performed a comprehensive survey of NCBI’s IFNε orthologs across vertebrate proteomes. Candidate sequences were identified through iterative similarity searches (*Methods*) and subsequently evaluated using phylogenetic reconstruction. Across mammals, intact IFNE protein orthologs were identified in all four Eutherian super-orders (Euarchontoglires, Laurasiatheria, Afrotheria and Xenarthra). In contrast, no convincing orthologous IFNE protein sequences were identified in any queried Metatherian or Prototherian proteomes. Several non-Eutherian vertebrate genomes, including the barred frog and duck-billed platypus, contained genes annotated as “IFNε” or “IFNε-like”. However, none of these sequences clustered with IFNε in phylogenetic analysis, nor did they retain the same genomic context surrounding the type I interferon locus.

To investigate this further, we selected four Metatherian and two Prototherian proteomes (*Supplementary Table 4*) for independent BLASTp searches using the human (NP_795372.1) and armadillo (XP_023443887.1) IFNE protein sequences as queries. No significant matches were found. We subsequently constructed a profile hidden Markov model (HMM) from a multiple-sequence alignment of 250 IFNE protein orthologs. We used this alignment to search the same six non-Eutherian proteomes using the HMMER software suite. Once again, no convincing IFNε orthologs were identified (*Supplementary Table 4*). Together, the BLASTp and profile-HMM analysis failed to identify evidence of an intact IFNE protein in the six non-Eutherian species. This strongly suggests that IFNε emerged early in the divergence of Eutherians from Therians.

For phylogenetic reconstruction, we first included a conserved subset of species to obtain a restricted representation of evolutionary relationships within mammals (*Figure 2A*). This tree illustrates the distinct separation between Eutherians, with ubiquitous *IFNε* gene presence, and the Metatherians and Prototherians, who lack any evidence of IFNε orthologs. We then included a broader representation of species curated from the Senckenberg Genome Browser TOGA2 annotations (*Methods*). Sequences with evidence of inactivating mutations were excluded from this illustration. This shows IFNε sequences present across Eutheria, while orthologous sequences are absent from Metatheria and Prototheria (*Figure 2B*). Additionally, there was no evidence of inactivated *Ifne* gene sequences in Metatheria or Prototheria, validating that an IFNε ortholog was not lost to pseudogenisation during the divergence of Prototheria and Theria. It instead demonstrates that IFNε emerged recently in the phylogenetic history of mammals, emerging alongside Eutherians. This is further supported by the local synteny of the type I interferons, suggesting a single evolutionary origin of IFNε.

**Figure 2.**
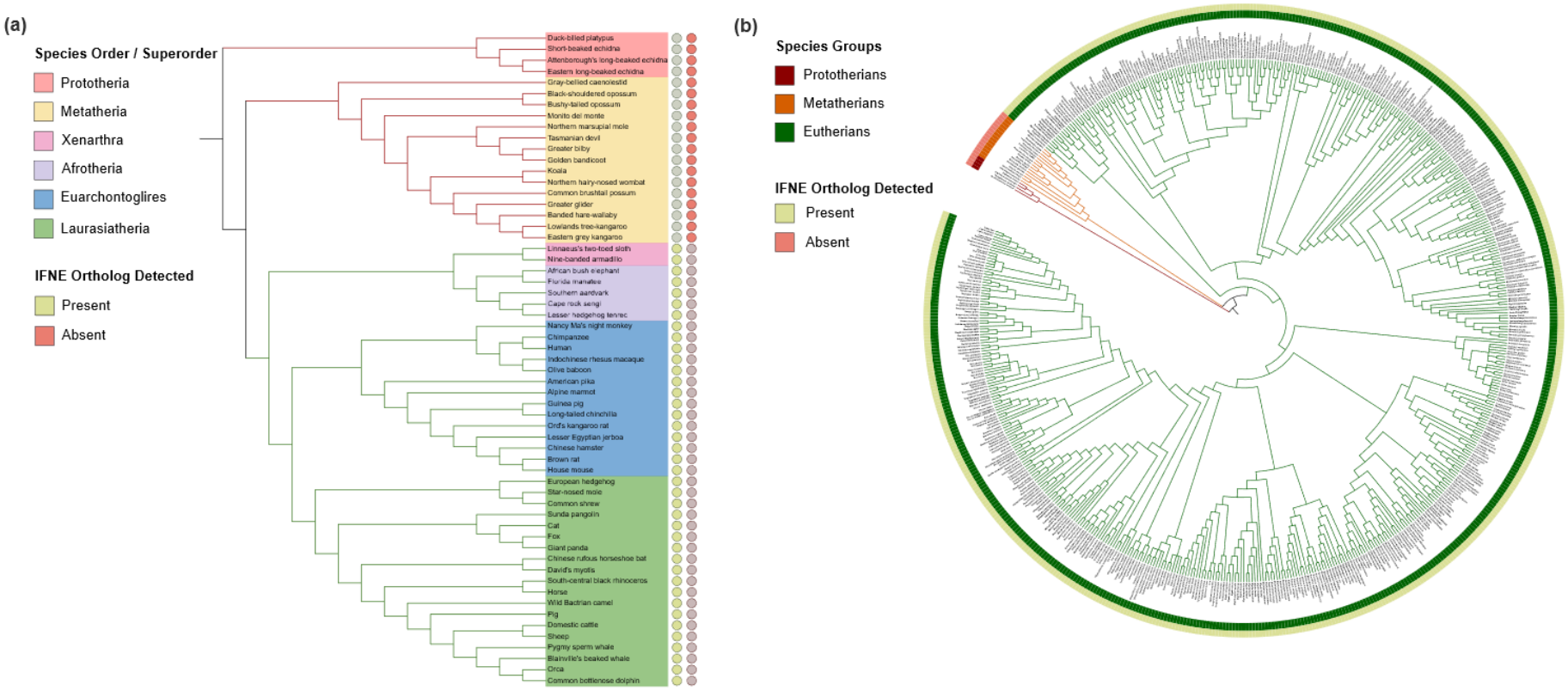
Phylogenetic distribution of IFNε in mammals. **(A)** Phylogenetic reconstruction of reduced mammal subset, including Prototherians, Metatherians and all four major subgroups for Eutherians. IFNε presence or absence is illustrated on the right. Visualised in iTOL. **(B)** Comprehensive phylogenetic distribution of all mammals containing an intact IFNε sequence according to TOGA2 annotations. Inner circle indicates the mammalian group of each species. Outer circle indicates the presence of absence of an intact IFNε ortholog. Visualised in iTOL.

### Pseudogenisation of IFNE is Widespread Across Eutherian Lineages

To gain an understanding of the selective forces driving the evolution of IFNε, we analysed the Senckenberg Genome Browser TOGA2 annotations for evidence of IFNε pseudogenisation. This tool compares sequences to human, mouse and cow reference genomes (*Methods*). Sequences were categorised based on both the database-assigned status and the reported gene-activating mutations. We refined the analysis of genes that presented as ‘probable pseudogenes’, confirming clade support before characterising them as pseudogenes. Due to inconsistencies in the cow reference genome agreeing with the other reference genomes, sequences that only aligned with the cow reference or that lacked sufficient clade support to be classed as pseudogenes were marked ‘inconclusive’. Of the 714 species with an *Ifne* annotation, 565 were classed as intact, while 87 were flagged for evidence of robust (n = 67) or weak (n = 21) pseudogenisation, and 61 were inconclusive (*Figure 3A*).

**Figure 3.**
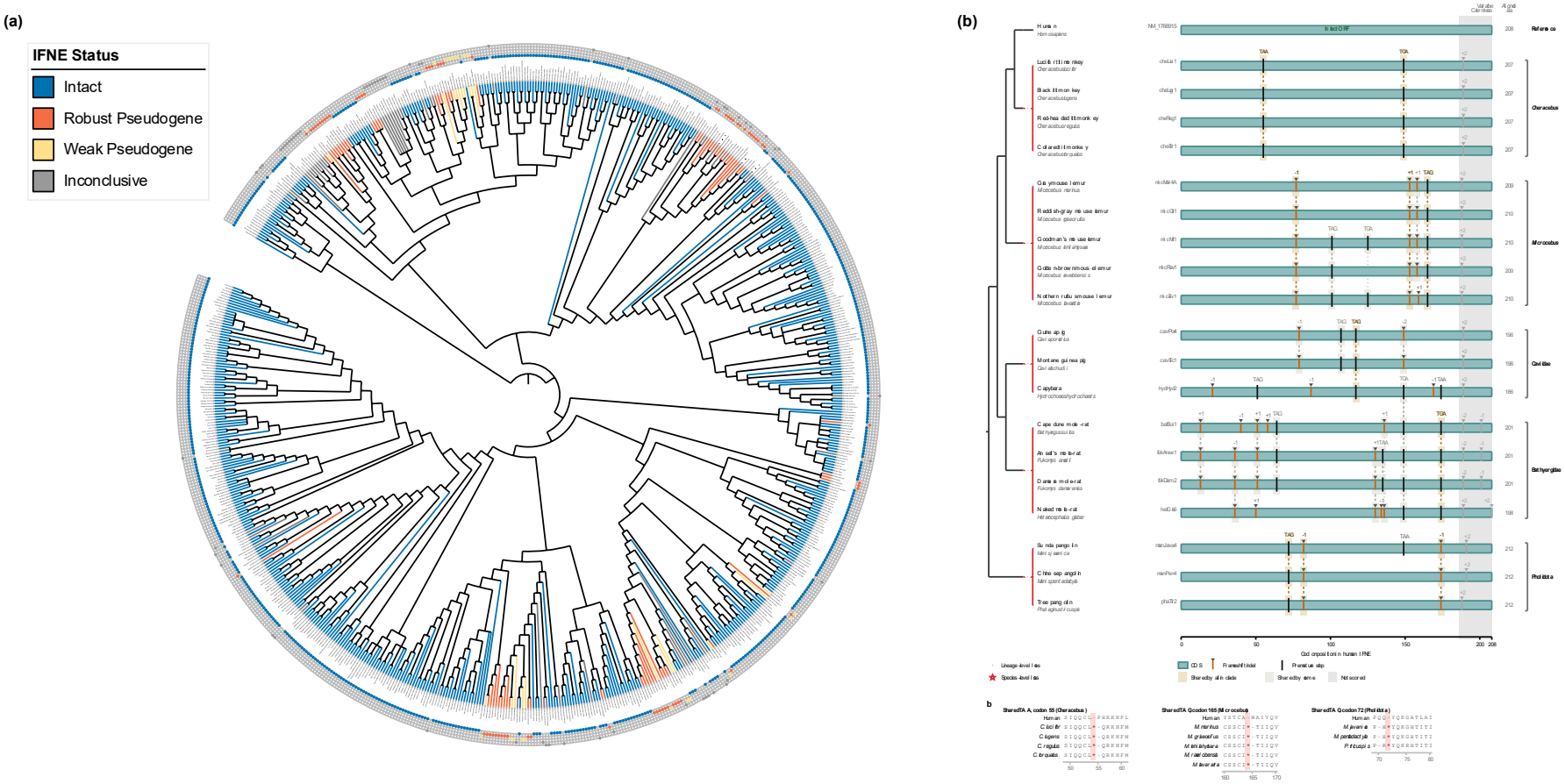
Distribution of intact and pseudogenised IFNε sequences in mammals. **(A)** Phylogenetic overview of intact and pseudogenised *Ifne* genes across Eutheria. Each species is colour-coded based on IFNE status. ***Intact:*** No evidence of pseudogenisation; ***Robust Pseudogene:*** ≥1 Lost call from the human or mouse reference and no intact projection; ***Weak Pseudogene:*** Probable loss of IFNE with support from related species; ***Inconclusive:*** no IFNE projection from human or mouse reference, or uncertain loss without support from related species. Gene sequence statuses were mapped onto a species-level phylogeny obtained from the Open Tree of Life synthetic tree and visualised using iTOL. **(B)** Visualisation of individual inactivating mutations in *Ifne* in a subset of lineages. Inactivating mutations at codons shared between species are highlighted in yellow.

We further investigated this pseudogenisation pattern in families of species with high rates of pseudogenisation within their lineage to determine if *Ifne* underwent a single pseudogenisation event or if species accumulated mutations independently. Here, we visualise frameshift mutations and internal stop codons in primates (Pitheciidae and Microcebus) and rodents (Caviidae and Bathyergidae) (*Figure 3B*). We find that, within the larger primate group, there are two internally conserved but distinct mutation patterns within the two subclades. Microcebus *Ifne* sequences consistently present with frameshifts at codons 77 and 153, alongside an internal stop codon at position 165. However, Pitheciidae instead retain two internal stop codons (TAA and TGA at codons 55 and 149, respectively). Similarly, in the rodent families, while there is conservation of a stop codon (TGA at codon 149), there are distinct patterns of accumulated mutations between Caviidae and Bathyergidae groups. Both Guinea pig species (*Cavia porcellus* and *Cavia tschudii*) demonstrate a conserved frameshift mutation at codon 79 and stop codons (TAG) at 107 and 117. In contrast, Bathyergidae species have conserved stop codons (TGA) at position 174. This suggests that the selective pressure maintaining IFNε is removed in various lineages, with these independent losses across lineages suggesting a convergent evolution event. It could indicate that IFNε had an ancestral function that has since become redundant, leading to the relaxation of evolutionary constraint acting on the gene in various lineages. Importantly, this does not define the function, or lack thereof, of the *Ifne* pseudogene.

Notably, a premature stop at codon 149 arose independently in several lineages (Hystricomorph rodents, Phyllostomidae bats, gibbons, Cheracebus and the Sunda pangolin) (*Figure 3B*). This is consistent with a CpG mutational hotspot (CGA in human) and was therefore not treated as evidence of shared ancestry between lineages.

### Purifying selection dominates selective forces acting on the intact IFNE gene

We used a Fixed Effects Likelihood (FEL) analysis using the HyPhy framework within Datamonkey to detect pervasive selection acting consistently at individual codons sites across 31 intact IFNε sequences (*Figure 4A*). Initial analysis identified 27 sites with significant evidence of purifying (negative) selection, and three sites with evidence of diversifying (positive) (p < 0.1). Following Benjamini-Hochberg correction (FDR < 0.05), six sites (34, 45, 48, 132, 156 and 157) retained significant evidence of purifying selection. No candidate sites under diversifying selection remained significant after this correction. Notably, at codon site 147, there was a β - α score of –9999.7 while the p-value remained insignificant, suggesting that FEL reached an upper optimisation bound. To determine if positive selection was affecting specific branches of phylogeny at specific codons, we implemented a Mixed Effects Model of Evolution (MEME) analysis to detect episodic diversifying selection (*Figure 4B*). Seven sites (18, 22, 81, 114, 130, 133, 145) showed nominal evidence for episodic diversification initially, however, no significant hits remained following FDR correction. This suggests that purifying selection predominates in IFNε’s evolution, with limited evidence for positive selection.

**Figure 4.**
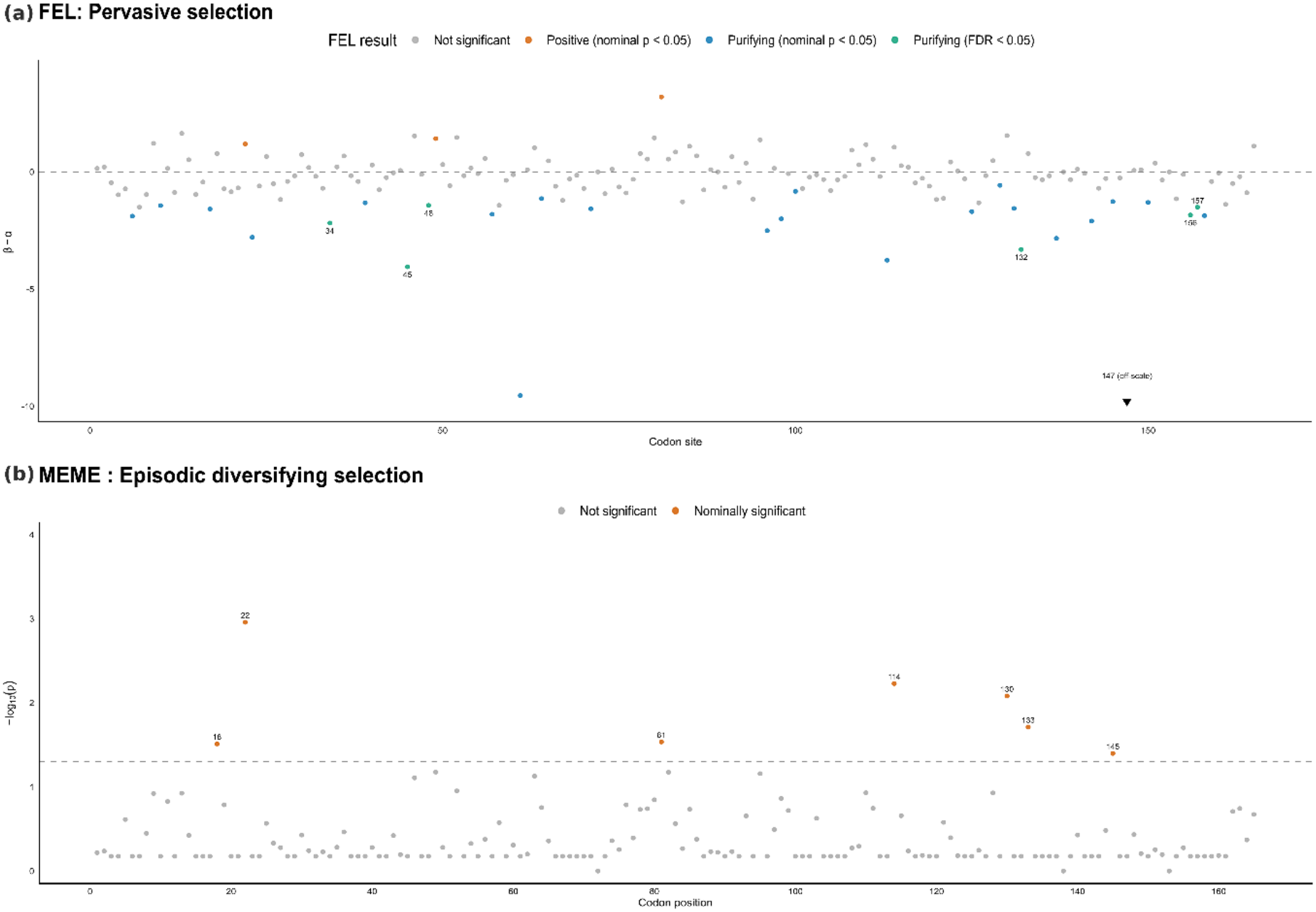
Analysis of site-specific selection acting on intact *Ifne* sequences. **(A)** Fixed Effects Likelihood (FEL) analysis across 31 intact IFNε sequences with 165 aligned codon positions. Negative β - α values (y-axis) indicate purifying selection at individual codon sites (x-axis). Statistical significance was assessed using a nominal p-value threshold of 0.1, followed by Benjamini-Hochberg correction (FDR < 0.05). **(B)** Exploratory Mixed Effects Model of Evolution (MEME) analysis across the same an intact IFNε sequences with 165 aligned codon positions. High −log_10_(p) values (y-axis) indicate evidence for episodic diversifying selection at individual codon sites (x-axis). Statistical significance was assessed using a nominal p-value threshold of 0.1. No MEME sites remained significant after FDR correction.

### Upstream IFNE Promoter Region sees Conserved Binding Sites for Transcription Factors Associated with Epithelial Cells and Trophoblast Development

To understand the unusual expression patterns of IFNε, we analysed the upstream cis-regulatory region of the Ifne gene in a selection of species. To this end, we assessed the conservation of a curated set of transcription factor binding sites (TFBSs). We utilised the Find Individual Motif Occurrences (FIMO) tool within the MEME suite software toolkit to identify TFBSs across the promoter region of 56 orthologous Ifne sequences. These were compared to the cis-regulatory regions of *Ifnα1, Ifnβ* and *Ifnκ* sequences. We selected TFBSs associated with regulation of the epithelium, steroid receptor signalling, virus-response signalling and embryonic / trophoblast development.

We can see that the E26 transformation-specific (ETS) family member binding sites are conserved across Eutherian *Ifne* promoter regions, particularly E74-like ETS transcription factor (ELF)-1, ELF3 and ELF5 (*Figure 5A, B*). This same binding site conservation was not detected in the *Ifnα1* or *Ifnβ* promoter regions. This validated the known co-expression of IFNE and ELF3, restricting IFNε’s to epithelial sites (Oettgen et al., 1997; Fung et al., 2024). It also places ELF1 and ELF5 as alternative epithelial regulators of IFNε’s expression. Interestingly, additional ETS factor binding sites were also predicted in the upstream promoter region of *Ifnκ*.

**Figure 5.**
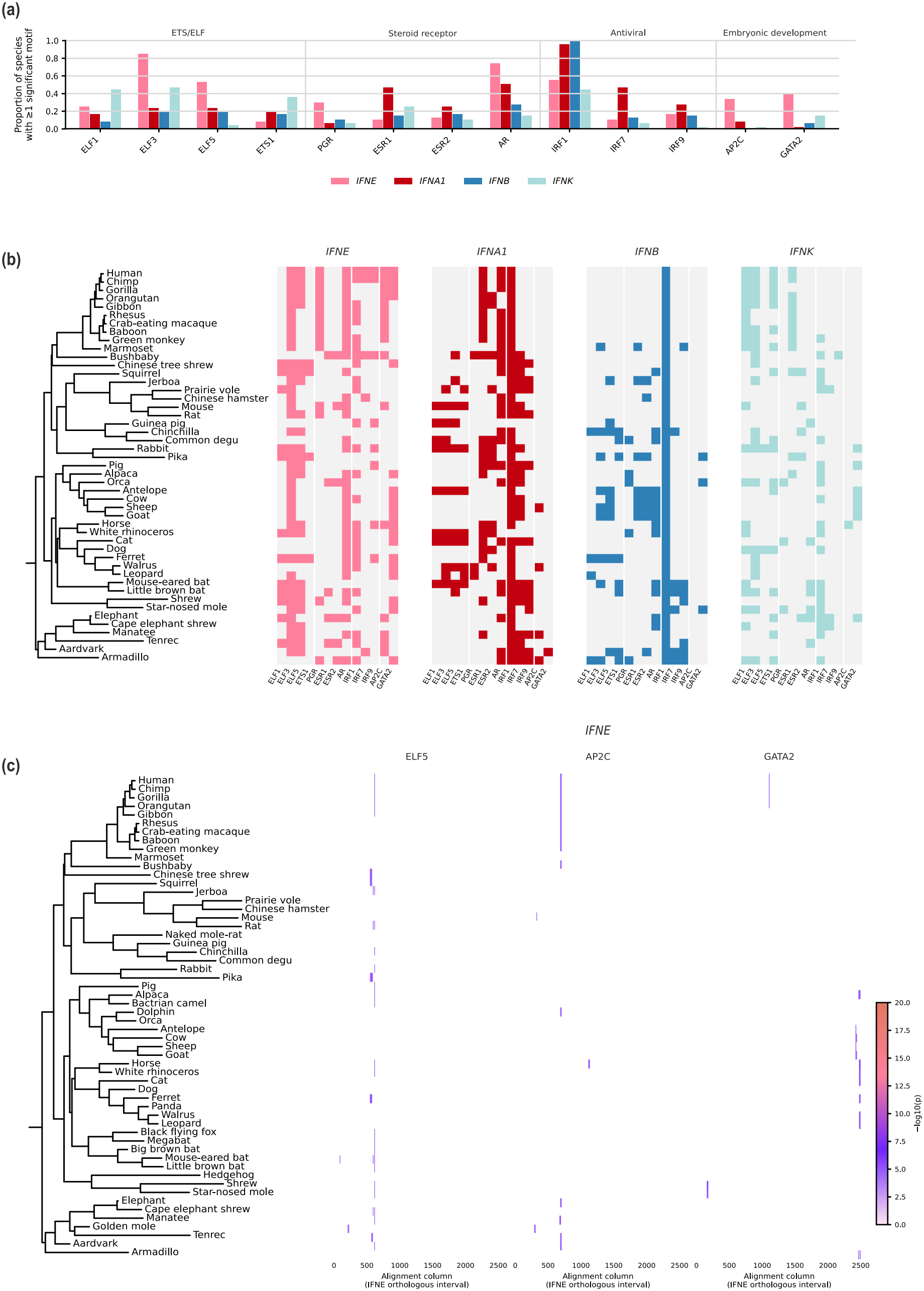
Analysis of upstream cis-regulatory regions of type I interferons. **(A)** Motif prevalence across *Ifne, Ifna1, Ifnb* and *Ifnk* demonstrating the proportion of species with significant evidence of motif binding sites of interest, including ETS/ELF sites, steroid receptor sites, antiviral transcription factor sites and embryonic development transcription factor sites. **(B)** TFBS motif presence and absence matrices for *Ifne, Ifna1, Ifnb* and *Ifnk* across phylogeny. Illustrates the prevalence of individual binding sites per species **(C)** Positional maps for embryonic development motifs (ELF-5, AP2C and GATA2) in the upstream promoter region of *Ifne* across species.

Previous studies have shown that IFNε is regulated by oestrogen and progesterone, with progesterone acting at the transcription level and the nature of oestrogen’s effects yet to be determined (Bourke et al., 2022). Upon investigation of steroid receptor binding sites, we see strong conservation of progesterone receptor (PGR) in primates, while the same conservation is less convincing in non-primate Eutherians (*Figure 5A, B*). This may suggest that the role of PGR in IFNε regulation is more species-specific, rather than a feature conserved across Eutheria. In contrast, oestrogen receptor (ESR)-1 and ESR2 showed minimal predicted binding sites across Eutherians (*Figure 5A, B*). This suggests that oestrogen regulates IFNε indirectly, rather than through direct ESR binding at the promoter. Interestingly, we also see significant predicted binding sites across species for androgen receptor (AR), suggesting a role for androgen expression in the regulation of IFNε (*Figure 5A, B*).

IFNε does not follow the same pattern of upregulation in response to PAMPs binding PRRs as other interferons (Hardy et al., 2004; Fung et al., 2013). We see a rapid increase in IFNα and IFNβ during infection, while IFNε remains stable and constitutive. Our analysis of virus-induced TFBSs (namely interferon regulatory factor (IRF)-1, IRF7 and IRF9) in the upstream promoter region of IFNε overall reveals limited conservation, which was expected based on the difference in upregulation (*Figure 5A, B*). Interestingly, we do see convincing evidence of the conservation of the IRF1 binding site in the IFNε promoter region across a range of species, which may play a role in IFNε’s constitutive expression.

Finally, we assessed binding sites for activating-protein 2 gamma (AP2C), which regulates trophoblast lineage specification (Dominguez et al., 2024) and GATA2, which is involved in haematopoiesis in the embryo (Castaño et al., 2019). Throughout Eutheria, we see strong predicted binding sites for both AP2C and GATA2 in the cis-regulatory region of IFNε, while IFNα1 and IFNβ show no convincing evidence for such binding sites (*Figure 5A*). AP2C is particularly well conserved in primate IFNε sequences, while GATA2 binding sites are found across distal species (*Figure 5B*). This could suggest IFNε has a role during pregnancy and trophoblast development.

## Discussion

IFNε proves to be a distinct member of the type I interferon family. Our research provides a new perspective on its functions in placental mammals, focusing on the evolutionary patterns and selection patterns driving its genetic composition and cis-regulatory structure. Based on our phylogenetic reconstruction and protein HMMER interrogation, we demonstrate for the first time that IFNε is a Eutherian-specific innovation, with orthologous presence in all Eutherian superorders and no evidence of intact or pseudogenised sequences in Metatherians and Prototherians. Combined with the conserved position that *Ifne* occupies across species in the type I interferon locus and permissive HMMER E-value thresholds, this collectively suggests that IFNε emerged once in a common ancestor of Eutherians. Restricted species expression could indicate an ancestral function specific to, or essential for, the evolution of a Eutherian-specific-trait.

While previous studies have suggested IFNε to be a descendant of IFNβ (Hardy et al., 2004), our AU topology analysis suggests that IFNε shares a sister-group relationship with IFNκ, a type I interferon involved in barrier defence selectively expressed in keratinocytes and innate immune cells (Li et al., 2020). Although this relationship does not establish direct ancestry, it suggests IFNε evolved from an ancestral lineage related to IFNκ, rather than IFNα, IFNβ, or IFNω, whose sister-group relationship hypotheses were rejected. Directly comparing the expression and functions of IFNε and IFNκ would further inform this hypothesis.

The extensive diversification of the type I interferon family has resulted in many pseudogenisation events. In the Sunda pangolin, the sole Ifne sequence is pseudogenised (Ahmad et al., 2023). Additionally, in humans, a nonsense mutation in Ifne causes a two-thirds reduction in protein length and is reported at a frequency of 7% (Manry et al., 2011). Our investigation of *Ifne* genes across Eutheria found widespread pseudogenisation across various lineages. The pseudogenisation of a functional gene across many species can imply a once-maintained ancestral function has become dispensable. This would permit the accumulation of deleterious mutations. Since IFNε pseudogenisation is not specific to a small number of individual species, it suggests that the relaxed functional constraint is common across Eutheria. Additionally, we see evidence of parallel gene loss, with distinct, internally conserved mutation patterns rather than a single ancient mutation in a common ancestor. We have not investigated the potential function (or lack thereof) of these IFNε pseudogenes computationally. Interrogation of public datasets and functional validation experiments in mucosal tissues of various Eutherian species may elucidate the role of the IFNε pseudogene.

Examining the evolution of intact IFNε sequences, we FEL and MEME HyPhy analyses to detect natural selection at individual codon sites. Here, we find six codons undergoing purifying selection according to FEL and seven sites with evidence of episodic positive selection according to MEME. Codons subject to purifying selection are constrained against changes. It suggests that these sites could be important to the function of IFNε, such as receptor interaction. Episodic positive selection sites suggest that there may be specific branch sites or species splits where IFNε underwent rapid adaptive change in response to environmental shifts or novel pressures.

IFNε is predominantly expressed in epithelia, transcriptionally regulated by ETS family transcription factors such as ELF-3 (Fung et al., 2024). Across Eutherians, we identified conserved, novel TFBSs in the promoter regions of IFNε. Notably, we found potential binding sites for additional ETS family members, including ELF-1 and ELF-5, conserved throughout phylogeny. These transcription factors display distinct expression patterns from ELF-3. While ELF-5 is also largely restricted to epithelial cells (Zhou et al., 2005), ELF-1 is additionally expressed by lymphoid cells and haematopoietic tissue (Bassuk et al., 1998; He et al., 2025). The presence of additional ELF factors may indicate a wider regulatory network for IFNε. Alternatively, it may suggest a TFBS with low specificity, capable of interacting with multiple ETS factors with similar structures.

When examining steroid receptor binding sites, we identified conservation of a predicted androgen receptor binding site. We also observed predicted PGR binding sites in primates, which were variably detected in other species. A possible evolutionary explanation for this is motif turnover, whereby primates have gained a PGR binding site in the upstream promoter region of IFNε. While this indicates divergence in IFNε’s transcriptional regulation in primates, further validation would be required to confirm functional binding.

Additionally, we detect predicted IRF1 binding sites, an important transcription factor that acts in response to interferon signalling to amplify ISG production and inflammation (Schneider et al., 2014). This implies a role for IRF1 in the constitutive low-level expression of IFNε in epithelial tissues, as IRF1 is also constitutively expressed in the absence of infection (Rahlf and Tarakanova, 2024).

The distinct reproductive strategies of Eutherians, Metatherians and Prototherians drove us to investigate TFBSs associated with placentation. This included AP2C, a key regulator of trophoblast lineages important for early embryogenesis and the progression of placental development (Dominguez et al., 2024). Our analysis identified high-confidence predicted binding motifs in the upstream promoter region of IFNε across species. While this analysis does not establish transcription factor occupancy or regulatory activity, this prediction suggests that AP2C has a role in IFNε regulation. Perhaps it links to the anti-tumour functions of IFNε, as trophoblasts and tumour cells exhibit similar rapid growth and invasion patterns. It would be logical to investigate this interaction functionally, given that it coincides with the Eutherian-specific expression and hormonal regulation of IFNε, as well as its enrichment in reproductive tissues.

These observations collectively expand our understanding of the evolution and genetic regulation of IFNε in mammals. Without functional validation, we must interpret these results with caution. Perhaps there is a role for IFNε beyond innate immunity, orchestrating a specific response in the reproductive immune system of Eutherian mammals. Eutherian reproduction is distinct from Metatherians and Prototherians, with prolonged gestation periods and complex placental morphologies. IFNε could have played a role in the evolution of the materno-foetal interface. However, the variability of Eutherian reproductive mechanisms and immune systems makes it difficult to accurately define an evolutionary event that coincided with the emergence of IFNε. Using these results to inform hypotheses and future experimental design would enrich the investigation of the genomic history and transcriptional expression of IFNε.

### Limitations

There are some important limitations to this study. The primary limitation is the variability in genome assembly quality and annotation accuracy across the examined species. Our promoter region motif predictions represent a second limitation, as the presence of a putative TFBS does not confirm transcription factor occupancy or a functional interaction. Additionally, promoter regions were identified using human-anchored genomic coordinates, which may not fully account for interspecies differences in promoter architecture. Furthermore, we cannot confirm from this analysis alone whether these pseudogenised sequences are functional.

## Materials and Methods

### Identification and curation of IFNE orthologs and pseudogenes

Ortholog assignments provided by the National Centre for Biotechnology Information (NCBI) were used to support the identification of orthologous sequences. The NCBI Orthologs resource [Accessed October 2026] was queried for IFNE, and the protein FASTA annotations for each orthologous sequence were curated. Candidate orthologous IFNE protein sequences (n=224) were then identified using a combination of BLASTp reciprocal best-hit tests and profile hidden Markov model (HMM) searches. The human IFNE protein sequence and the armadillo IFNE protein sequence were used as the queries for BLASTp searches against the proteome of each species in which an NCBI ortholog was annotated. We then queried the human and armadillo IFNE protein sequences against 4 Metatherian proteomes and 2 Prototherian proteomes. A sequence was considered a reciprocal best-hit where the original target sequence was recovered as the highest-scoring match, providing evidence of orthology based on sequence similarity. Percentage identity thresholds were set to 30% sequence identity. These sequences were considered the initial IFNE ortholog set for downstream analysis.

To further assess sequence homology and confirm the presence of IFNE in non-Eutherian proteomes, 4 Metatherian proteomes and 2 Prototherian proteomes from NCBI were analysed using phmmer BLASTp-like Galaxy version 3.4+galaxy0 (Finn et al., 2011) against the curated IFNE ortholog sequences. Matches were retained based on an E-value threshold of 10. Candidate sequences were considered supported orthologs when they were detected through reciprocal best-hit test searches and HMM analysis. Curated PHHMER files can be found in the supplementary (*Supplementary Table 4*).

To confirm intact IFNE orthologs, publicly available annotations were obtained from TOGA2 annotations from the Senckenberg Genome Browser (https://genome.senckenberg.de/; Accessed July 2026), which integrates gene annotation and orthology inference from whole-genome alignments. TOGA2 provides classifications of projected orthologous genes alongside predicted gene-inactivating mutations. IFNE orthologs were identified from projections using the reference annotations of Homo sapiens (hg38), Mus musculus (mm10) and Bos taurus (HLbosTau10). For each species, the predicted gene status and reported gene-inactivating mutations were recorded. Loci were classified as intact, robustly pseudogenised, probable pseudogenes or inconclusive based on database-assigned status and reported gene-inactivating mutations. Where loci were classified as ‘probable pseudogenes’, their predicted status was further evaluated by comparison with orthologous sequences from related species within a broader clade to distinguish likely pseudogenisation events from potential annotation failures. Notably, differences were repeatedly observed between IFNE annotations generated using the Bos taurus reference genome, with gene-status classifications showing inconsistencies compared to the other two reference genomes. To reduce the influence of reference-specific annotation differences, loci supported only by the Bos taurus projection were annotated as ‘inconclusive’.

### Type I interferon gene tree construction

We identified type I interferon orthologous gene sequences from NCBI RefSeq from six representative mammals and seven non-mammalian vertebrates. Each sequence was assigned a unique identifier consisting of the species name, the annotated gene name assigned by NCBI, and the accession number (*Supplementary Table 3*). To avoid overrepresentation of expanded Ifna clusters, a subset of representative ifna1, ifna4 and ifna5 paralogues was selected from each species. Sequences were obtained from the following species; human (IFNE, NP_795372.1; IFNA1, NP_076918.1; IFNA4, NP_066546.1; IFNB1, NP_002167.1; IFNK, NP_064509.2; IFNW, NP_002168.1), chimpanzee (Ifne, XP_054513958.1; Ifna1 isoform 1, PNI99234.1; Ifna4, PNI99221.1; Ifnb, XP_054513955.1; Ifnk, XP_016816192.3; Ifnw, XP_016816170.1), mouse (Ifne, NP_796322.1; Ifna1, NP_034632.2; Ifna4, NP_034634.1; Ifnb1, NP_034640.1; Ifnk, NP_954608.1), sheep (Ifne, XP_060266985.1; Ifna-h, XP_004004453.3; Ifnb2-like, XP_004004448.2; Ifnk, XP_042099440.1), cat (Ifne, NP_001265758.1; Ifna1, NP_001231949.1; Ifna5, QFR99225.1; Ifnb, NP_001009297.1; Ifnk, XP_019671621.1), armadillo (Ifne, XP_023443887.1; Ifnb, XP_004446807.1; Ifnk, XP_004482063.1), grey short-tailed opossum (Ifn2, XP_001373637.2; Ifnb, XP_001373462.2; Ifn4, XP_001373523.2;), duck-billed platypus (Ifnb, NP_001229650.1; Ifn5, NP_001229647.1), chicken (Ifna3, NP_990758.1), duck (Ifn, CAA59235.1), alligator (Ifna2-like, XP_025072365.1), zebrafish (Ifnp, NP_997523.3) and spotted-green pufferfish (Ifn, CAD67762.1). Sequences were grouped based on their assigned interferon family. Sequences whose nomenclature did not align with the standard type I interferon labels were assigned ‘unknown’.

Multiple sequence alignments were generated using MAFFT 7 under two alternative strategies; the high-accuracy local alignment using the L-INS-i algorithm (--localpair --maxiterate 1000) and a second global alignment using the G-INS-i algorithm (--globalpair --maxiterate 1000) to assess downstream phylogenetic inference sensitivity. The resulting alignments were manually inspected in MEGA11 for fragmented sequences and extensive gap-rich regions. Trimmed versions of both alignments were generated using trimAl with the -automated1 option.

Maximum-likelihood phylogenetic trees were inferred separately from the trimmed and untrimmed L-INS-i and G-INS-i alignments using IQ-TREE v3.1.2 (Thomas et al., 2025), with automatic amino-acid substitution-model selection performed under ModelFinder. Branch support was assessed using 1,000 ultrafast bootstrap replicates and 1,000 SH-like approximate likelihood-ratio test replicates. The resulting trees were visualised in the Interactive Tree of Life (iTOL), where IFN groups were distinguished using colour-coded annotations. Internal-node support values were displayed. Rooting was subsequently applied using the independently justified non-mammal clade. Branch lengths were used to assess whether Ifne was most consistent with a derivation from an ancestral Ifna-like or Ifnb-like lineage.

### Approximately unbiased topology tests

To evaluate if sister relationships between IFNE and IFNA, IFNB, IFNK or IFNW were supported over alternative evolutionary hypotheses, we performed a series of Approximately Unbiased (AU) topology tests. We inferred an unconstrained maximum-likelihood (ML) tree using IQ-TREE v3.1.2. (-zb 10,000 -au) using 10,000 RELL replicates. We then generated alternative constrained topologies (T1, T2, T3, T4) by forcing sister-group hypotheses (T1: forcing IFNE to be a sister to IFNA; T2: forcing IFNE to be a sister to IFNB; T3: forcing IFNE to be a sister to IFNK; T4: forcing IFNE to be a sister to IFNW). Per-site log-likelihood values (logL) and difference in log-likelihood values between competing topologies (deltaL) were calculated using IQ-TREE v3.1.2. Alternative topologies with an AU-p value < 0.05 were statistically rejected.

### Synteny visualisation

Type I interferon local synteny plots were generated in Rstudio 2025.05.0 + 218. Workflow was adapted from TidyLocalSynteny, a Tidyverse-based workflow for local synteny visualisation (https://github.com/cxli233/TidyLocalSynteny). The TidyLocalSynteny repository specifies region tables with columns for chromosome number, start and end sites of the gene of interest, and gene ID. An additional species attributes table had columns for gene ID, homologous group and direction of transcription. Genomic coordinates for each species were collected using NCBI’s Comparative Genome Viewer tool [Accessed May 2026]. Gene sequences were curated from a subset of Eutherian species (human, mouse, rat, elephant and goat), as well as one Prototherian reference (echidna). Coordinates were transformed relative to each locus/anchor midpoint following the TidyLocalSynteny approach. Genes were coloured by homologous group and plotted as direction arrows. The goat and elephant loci were reversed to align their orientations with other species. HACD4, KLHL9, TBC1D2 and RLA-DPA1L were visually compressed for clarity and are indicated by an ellipsis.

### Phylogenetics of IFNE species distribution and pseudogenisation

We collected a list of mammal species with intact Ifne gene sequences or absent Ifne gene sequences, determined using BLASTp reciprocal best-hit searches, HMMER comparisons and TOGA2 annotations. Sequences with evidence of pseudogenisation were removed from this analysis. Species-level phylogenetic relationships were obtained in Rstudio 2025.05.0 + 218 from the Open Tree of Life synthetic tree. The resulting tree was visualised in the Interactive Tree of Life (iTOL). Species were colour-coded based on their mammalian infraclass and whether an intact Ifne sequence was present or absent. This same method was used to visualise the spread of pseudogenisation across species.

### Site-Specific Selection Analysis

We performed Fixed Effects Likelihood (FEL) analysis and Mixed Effects Model of Evolution (MEME) analysis using HyPhy v2.6 through the Datamonkey webserver to investigate patterns of site-specific selection acting on intact IFNE. 31 protein sequences were aligned and conserved to a codon-based nucleotide alignment using PAL2NAL (https://github.com/liaochenlanruo/PAL2NAL), resulting in 165 codon sites, with codon columns containing gaps excluded from subsequent analysis. FEL employed an MG94×REV codon substitution model with GTR nucleotide substitution rates, allowing synonymous-rate variation among sites. Multiple-nucleotide substitutions were not modelled.

FEL estimates synonymous (α) and non-synonymous (β) substitution rates independently at each codon position, using a likelihood-ratio test to assess if these rates differ significantly. Sites with β > α were interpreted to be undergoing diversifying (positive) selection, while sites with β < α were classed as undergoing purifying (negative) selection. MEME was used to test for episodic diversifying selection, allowing nonsynonymous mutation rates to vary among phylogenetic branches at each site. Analysis was configured with a nominal significance threshold of p = 0.1, with Benjamini-Hochberg correction applied separately (p > 0.05) to control for false-discovery rate and account for multiple testing.

To facilitate further interpretation, sites identified by either FEL or MEME analysis were mapped to the corresponding positions in the human IFNE reference sequence (*Supplementary Table 7*). The original PAL2NAL codon alignment (including gap-containing columns) was compared to the filtered alignment. The correspondence between retained codon columns was verified across all sequences.

### Promoter region analysis

*Ifne* promoter regions were extracted from the University of California Santa Cruz (UCSC) genome browser Multiz alignments by isolating the -1000 to +100 base pair window around the TSS of each species. We applied FIMO version 5.5.9 (MEME Suite) to scan these promoters for a curated set of transcription factor position weight matrices from two independent databases (JASPAR/HOCOMOCO). These comprised steroid receptor elements [progesterone receptor (PGR), androgen receptor (AR), oestrogen response element 1 (ESR1) and ESR2], epithelial lineage transcription factors (ELF1-5, ETS1), antiviral factors (IRF1/7/9, NF-κB) and factors associated with embryogenesis and trophoblast development (AP2C, GATA2). We quantified motif quality, orientation and spacing, and characterised potential composite elements. Due to file size, the complete FIMO output is available at https://github.com/EvoGeno-TCD/IFNE.

## Data Availability Statement

### All analyses were performed using publicly available data (*Materials and Methods*)

All custom code written and described in this manuscript are available at https://github.com/EvoGeno-TCD/IFNE. All sequences are publicly available via NCBI (*Supplementary Table 2*)

