## Supplementary Table 1 for "Evolutionary Analysis of Interferon Epsilon Reveals Eutherian Origin, Pseudogenisation and Divergent Promoter Region Structure across Phylogeny"

| Species Name | Accession | Mammal Subgroup |
| --- | --- | --- |
| Acinonyx jubatus | aciJub2 | Eutheria |
| Acinonyx jubatus | aciJub3 | Eutheria |
| Acomys cahirinus | acoCah1 | Eutheria |
| Acomys cahirinus | acoCah2 | Eutheria |
| Acomys dimidiatus | acoDim1 | Eutheria |
| Acomys kempi | acoKem1 | Eutheria |
| Acomys minous | acoMin1 | Eutheria |
| Acomys percivali | acoPer1 | Eutheria |
| Acomys russatus | acoRus1 | Eutheria |
| Addax nasomaculatus | addNas1 | Eutheria |
| Aepyceros melampus | aepMel1 | Eutheria |
| Ailuropoda melanoleuca | ailMel2 | Eutheria |
| Ailuropoda melanoleuca | ailMel3 | Eutheria |
| Ailurus fulgens | ailFul2 | Eutheria |
| Alces alces | alcAlc1 | Eutheria |
| Alexandromys fortis | aleFor1 | Eutheria |
| Alexandromys fortis | micFor1 | Eutheria |
| Alexandromys oeconomus | micOec1 | Eutheria |
| Alexandromys oeconomus | aleOec1 | Eutheria |
| Allenopithecus nigroviridis | allNig1 | Eutheria |
| Alouatta caraya | aloCara1 | Eutheria |
| Alouatta palliata | aloPal1 | Eutheria |
| Amblysomus hottentotus | ambHott1A | Eutheria |
| Ammotragus lervia | ammLer1 | Eutheria |
| Anoura caudifer | anoCau1 | Eutheria |
| Antidorcas marsupialis | antMar1 | Eutheria |
| Antilocapra americana | antAme1 | Eutheria |
| Antrozous pallidus | antPal2 | Eutheria |
| Aonyx cinereus | aonCin1 | Eutheria |
| Aotus nancymaae | aotNan1 | Eutheria |
| Aplodontia rufa | aplRuf1 | Eutheria |
| Apodemus agrarius | apoAgr1 | Eutheria |
| Apodemus speciosus | apoSpe1 | Eutheria |
| Apodemus sylvaticus | apoSyl2 | Eutheria |
| Arctocephalus australis | arcAus1 | Eutheria |
| Arctocephalus gazella | arcGaz2 | Eutheria |
| Arctocephalus gazella | arcGaze3A | Eutheria |
| Arctocephalus townsendi | arcTow1 | Eutheria |
| Artibeus jamaicensis | artJam2 | Eutheria |
| Artibeus jamaicensis | artJam3 | Eutheria |
| Artibeus lituratus | artLit1A | Eutheria |
| Artibeus lituratus | artLit1B | Eutheria |
| Artibeus lituratus | artLitu2A | Eutheria |
| Artibeus lituratus | artLitu2B | Eutheria |
| Arvicanthis niloticus | arvNil1 | Eutheria |
| Arvicanthis niloticus | arvNilo2 | Eutheria |
| Arvicola amphibius | arvAmp1 | Eutheria |

| | | |
|---|---|---|
| Aselliscus stoliczkanus | aseSto2 | Eutheria |
| Aselliscus stoliczkanus | aseSto4 | Eutheria |
| Ateles belzebuth | ateBel1 | Eutheria |
| Ateles chamek | ateCha1 | Eutheria |
| Ateles fusciceps | ateFus1 | Eutheria |
| Ateles geoffroyi | ateGeo1 | Eutheria |
| Ateles geoffroyi | ateGeo2 | Eutheria |
| Ateles hybridus | ateHyb1 | Eutheria |
| Ateles marginatus | ateMar1 | Eutheria |
| Ateles paniscus | atePan1 | Eutheria |
| Axis porcinus | axiPorc2A | Eutheria |
| Axis porcinus | axiPor1 | Eutheria |
| Babyrousa celebensis | babCel1 | Eutheria |
| Balaena mysticetus | balMys1 | Eutheria |
| Balaenoptera acutorostrata | balAcu2 | Eutheria |
| Balaenoptera bonaerensis | balBon1 | Eutheria |
| Balaenoptera borealis | balBor1 | Eutheria |
| Balaenoptera borealis | balBore1A | Eutheria |
| Balaenoptera edeni | balEde1 | Eutheria |
| Balaenoptera edeni | balEden2 | Eutheria |
| Balaenoptera musculus | balMus2 | Eutheria |
| Balaenoptera physalus | balPhy2 | Eutheria |
| Balaenoptera physalus | balPhy3 | Eutheria |
| Balaenoptera physalus | balPhy4 | Eutheria |
| Balaenoptera physalus | balPhys5A | Eutheria |
| Balaenoptera ricei | balRic1 | Eutheria |
| Balaenoptera ricei | balRic2 | Eutheria |
| Bassariscus astutus | basAst1 | Eutheria |
| Bassariscus sumichrasti | basSum1 | Eutheria |
| Bathyergus suillus | batSui1 | Eutheria |
| Beatragus hunteri | beaHun1 | Eutheria |
| Bison bison bison | bisBisBis2 | Eutheria |
| Bison bonasus | bisBon1 | Eutheria |
| Blarina brevicauda | blaBrev1 | Eutheria |
| Bos frontalis | bosFro1 | Eutheria |
| Bos grunniens | bosGru1 | Eutheria |
| Bos grunniens | bosGrun2 | Eutheria |
| Bos indicus | bosIndi3 | Eutheria |
| Bos indicus | bosInd2 | Eutheria |
| Bos javanicus | bosJav1 | Eutheria |
| Bos mutus | bosMut2 | Eutheria |
| Bos taurus | bosTau10 | Eutheria |
| Bos taurus | bosTau9 | Eutheria |
| Brachyteles arachnoides | braAra1 | Eutheria |
| Brachyteles hypoxanthus | braHypo1 | Eutheria |
| Bradypus torquatus | braTor4 | Eutheria |
| Bramus lutescens | ellLut1 | Eutheria |
| Bubalus bubalis | bubBub2 | Eutheria |

| | | |
|---|---|---|
| Bubalus depressicornis | bubDep1 | Eutheria |
| Bubalus kerabau | bubKer1 | Eutheria |
| Budorcas taxicolor | budTax1 | Eutheria |
| Cacajao ayresi | cacAyr1 | Eutheria |
| Cacajao calvus | cacCal1 | Eutheria |
| Cacajao hosomi | cacHos1 | Eutheria |
| Cacajao melanocephalus | cacMel1 | Eutheria |
| Callimico goeldii | calGoe1 | Eutheria |
| Callithrix jacchus | calJac4 | Eutheria |
| Callithrix jacchus | calJac5 | Eutheria |
| Callithrix jacchus | calJacc6 | Eutheria |
| Callorhinus ursinus | calUrs1 | Eutheria |
| Callospermophilus lateralis | calLat1A | Eutheria |
| Callospermophilus lateralis | calLat1B | Eutheria |
| Camelus bactrianus | camBac1 | Eutheria |
| Camelus dromedarius | camDro2 | Eutheria |
| Camelus dromedarius | camDro3A | Eutheria |
| Camelus ferus | camFer3 | Eutheria |
| Canis aureus | canAure1 | Eutheria |
| Canis latrans | canLat1 | Eutheria |
| Canis lupus | canLup8 | Eutheria |
| Canis lupus baileyi | canLupBai8A | Eutheria |
| Canis lupus dingo | canLupDin2 | Eutheria |
| Canis lupus familiaris | canFam4 | Eutheria |
| Canis lupus familiaris | canFam5 | Eutheria |
| Canis lupus familiaris | canFam3 | Eutheria |
| Canis lupus familiaris | canFam6 | Eutheria |
| Canis lupus familiaris | canLupFam7 | Eutheria |
| Caperea marginata | capMar3 | Eutheria |
| Capra aegagrus | capAeg1 | Eutheria |
| Capra hircus | capHir2 | Eutheria |
| Capra hircus | capHirc3 | Eutheria |
| Capra ibex | capIbe1 | Eutheria |
| Capra ibex | capIbex2 | Eutheria |
| Capra nubiana | capNubi1A | Eutheria |
| Capra sibirica | capSib1 | Eutheria |
| Capreolus capreolus | capCap1 | Eutheria |
| Capreolus pygargus | capPyg1 | Eutheria |
| Capricornis sumatraensis | capSum1 | Eutheria |
| Caracal caracal | carCaa1 | Eutheria |
| Carlito syrichta | tarSyr2 | Eutheria |
| Carollia perspicillata | carPer2 | Eutheria |
| Carollia perspicillata | carPer3 | Eutheria |
| Castor canadensis | casCan3 | Eutheria |
| Castor canadensis | casCana4A | Eutheria |
| Castor canadensis | casCana5 | Eutheria |
| Castor fiber | casFibe1 | Eutheria |
| Catagonus wagneri | catWag1 | Eutheria |

| | | |
| --- | --- | --- |
| Cavia aperea | cavApe1 | Eutheria |
| Cavia porcellus | cavPor4 | Eutheria |
| Cavia tschudii | cavTsc1 | Eutheria |
| Cebuella pygmaea | calPym1 | Eutheria |
| Cebus albifrons | cebAlb2 | Eutheria |
| Cebus imitator | cebCap1 | Eutheria |
| Cephalopachus bancanus | cepBan1 | Eutheria |
| Cephalophula zebra | cepZebr1A | Eutheria |
| Cephalophus harveyi | cepHar1 | Eutheria |
| Cephalorhynchus commersonii | cepCom1 | Eutheria |
| Ceratotherium simum cottoni | cerSimCot2 | Eutheria |
| Ceratotherium simum simum | cerSimuSim3 | Eutheria |
| Cercocebus atys | cerAty1 | Eutheria |
| Cercopithecus albogularis | cerAlb1 | Eutheria |
| Cercopithecus mitis | cerMit1 | Eutheria |
| Cercopithecus mona | cerMon1 | Eutheria |
| Cercopithecus neglectus | cerNeg1 | Eutheria |
| Cercopithecus neglectus | cerNegl2 | Eutheria |
| Cervus albirostris | przAlb1 | Eutheria |
| Cervus albirostris | przAlb2 | Eutheria |
| Cervus canadensis | cerCan1 | Eutheria |
| Cervus elaphus | cerEla2 | Eutheria |
| Cervus elaphus hippelaphus | cerElapHip3 | Eutheria |
| Cervus hanglu yarkandensis | cerHanYar1 | Eutheria |
| Cervus nippon | cerNip1 | Eutheria |
| Cheirogaleus medius | cheMed1 | Eutheria |
| Cheracebus lucifer | cheLuc1 | Eutheria |
| Cheracebus lugens | cheLug1 | Eutheria |
| Cheracebus regulus | cheReg1 | Eutheria |
| Cheracebus torquatus | cheTor1 | Eutheria |
| Chinchilla lanigera | chiLan1 | Eutheria |
| Chionomys nivalis | chiNiv1 | Eutheria |
| Chiropotes israelita | chiIsr1 | Eutheria |
| Chiropotes sagulatus | chiSag1 | Eutheria |
| Chlorocebus aethiops | chlAet1 | Eutheria |
| Chlorocebus sabaeus | chlSaba4A | Eutheria |
| Choloepus didactylus | choDid2 | Eutheria |
| Choloepus hoffmanni | choHof3 | Eutheria |
| Chrysochloris asiatica | chrAsi1 | Eutheria |
| Chrysocyon brachyurus | chrBra1 | Eutheria |
| Clethrionomys rutilus | cleRut1 | Eutheria |
| Cnephaeus nilssonii | eptNil3 | Eutheria |
| Coendou prehensilis | coePre1 | Eutheria |
| Colobus angolensis palliatus | colAng1 | Eutheria |
| Colobus guereza | colGue1 | Eutheria |
| Colobus guereza | colGuer2 | Eutheria |
| Condylura cristata | conCri1 | Eutheria |
| Connochaetes taurinus | conTau2 | Eutheria |

| | | |
| --- | --- | --- |
| Corynorhinus rafinesquii | corRaf1 | Eutheria |
| Corynorhinus townsendii | corTow1A | Eutheria |
| Corynorhinus townsendii | corTow1B | Eutheria |
| Craseonycteris thonglongyai | craTho1 | Eutheria |
| Cricetomys ansorgei | criAns1 | Eutheria |
| Cricetomys gambianus | criGam1 | Eutheria |
| Cricetulus griseus | criGri3 | Eutheria |
| Cricetus cricetus | criCri1 | Eutheria |
| Crocidura gueldenstaedtii | croGuel1 | Eutheria |
| Crocidura zimmermanni | croZim1 | Eutheria |
| Crocuta crocuta | croCro2 | Eutheria |
| Cryptoprocta ferox | cryFer2 | Eutheria |
| Ctenomys sociabilis | cteSoc1 | Eutheria |
| Cynocephalus volans | cynVol1 | Eutheria |
| Cynomys gunnisoni | cynGun1 | Eutheria |
| Cynomys ludovicianus | cynLudo1 | Eutheria |
| Cynopterus brachyotis | cynBra1 | Eutheria |
| Cynopterus sphinx | cynSph1 | Eutheria |
| Dama dama | damDam1 | Eutheria |
| Dama dama | damDama2 | Eutheria |
| Damaliscus lunatus | damLun1 | Eutheria |
| Dasyprocta punctata | dasPun1 | Eutheria |
| Dasypus novemcinctus | dasNov4 | Eutheria |
| Dasypus novemcinctus | dasNove5A | Eutheria |
| Daubentonia madagascariensis | dauMad1 | Eutheria |
| Daubentonia madagascariensis | dauMad2 | Eutheria |
| Delphinapterus leucas | delLeu2 | Eutheria |
| Delphinapterus leucas | delLeu4 | Eutheria |
| Dermanura phaeotis | derPhae1A | Eutheria |
| Dermanura phaeotis | derPhae1B | Eutheria |
| Desmana moschata | desMos1 | Eutheria |
| Desmodus rotundus | desRot15A | Eutheria |
| Desmodus rotundus | desRot15B | Eutheria |
| Dicerorhinus sumatrensis harriss[illegible] | dicSumHar2 | Eutheria |
| Dicerorhinus sumatrensis sumatr[illegible] | dicSum1 | Eutheria |
| Diceros bicornis minor | dicBicMin2 | Eutheria |
| Dicrostonyx torquatus | dicTor1 | Eutheria |
| Dipodomys merriami | dipMer1 | Eutheria |
| Dipodomys ordii | dipOrd2 | Eutheria |
| Dipodomys spectabilis | dipSpe1 | Eutheria |
| Dipodomys stephensi | dipSte1 | Eutheria |
| Dipus sagitta | dipSag1 | Eutheria |
| Dolichotis patagonum | dolPat1 | Eutheria |
| Doryrhina cyclops | hipCyc2 | Eutheria |
| Dugong dugon | dugDug1 | Eutheria |
| Dugong dugon | dugDugo3A | Eutheria |
| Dugong dugon | dugDug2 | Eutheria |
| Echinops telfairi | echTel2 | Eutheria |

| | | |
|---|---|---|
| Eidolon dupreanum | eidDup1 | Eutheria |
| Eidolon helvum | eidHel2 | Eutheria |
| Eira barbara | eirBar1 | Eutheria |
| Elaphurus davidianus | elaDav1 | Eutheria |
| Elephas maximus indicus | eleMax2 | Eutheria |
| Elephas maximus indicus | eleMaxInd3A | Eutheria |
| Eliomys quercinus | eliQue1A | Eutheria |
| Eliomys quercinus | eliQue1B | Eutheria |
| Ellobius talpinus | ellTal1 | Eutheria |
| Enhydra lutris kenyoni | enhLutKen1 | Eutheria |
| Eospalax fontanierii | eosFon1 | Eutheria |
| Eptesicus fuscus | eptFus3 | Eutheria |
| Equus asinus | equAsi3 | Eutheria |
| Equus asinus | equAsin4 | Eutheria |
| Equus asinus | equAsin5 | Eutheria |
| Equus asinus asinus | equAsiAsi2 | Eutheria |
| Equus caballus | equCab3 | Eutheria |
| Equus caballus | equCaba4 | Eutheria |
| Equus caballus | equCaba5 | Eutheria |
| Equus kiang | equKian1 | Eutheria |
| Equus przewalskii | equPrz1 | Eutheria |
| Equus przewalskii | equPrze2 | Eutheria |
| Equus quagga | equQua2 | Eutheria |
| Equus quagga boehmi | equQuaBoe1 | Eutheria |
| Equus quagga quagga | equQua1 | Eutheria |
| Equus zebra | equZeb1 | Eutheria |
| Erethizon dorsatum | ereDor3 | Eutheria |
| Erignathus barbatus | eriBar1 | Eutheria |
| Erinaceus europaeus | eriEur3 | Eutheria |
| Erythrocebus patas | eryPat3 | Eutheria |
| Eschrichtius robustus | escRob3 | Eutheria |
| Eubalaena australis | eubAus1 | Eutheria |
| Eubalaena glacialis | eubGla2 | Eutheria |
| Eubalaena japonica | eubJap1 | Eutheria |
| Eudorcas thomsonii | eudTho1 | Eutheria |
| Eumetopias jubatus | eumJub1 | Eutheria |
| Eumetopias jubatus | eumJuba2 | Eutheria |
| Felis catus | felCat9 | Eutheria |
| Felis catus | felCatu10 | Eutheria |
| Felis chaus | felCha1 | Eutheria |
| Felis nigripes | felNig2 | Eutheria |
| Fukomys anselli | fukAnse1 | Eutheria |
| Fukomys damarensis | fukDam2 | Eutheria |
| Galago moholi | galMoh1 | Eutheria |
| Galago senegalensis | galSen1 | Eutheria |
| Galemys pyrenaicus | galPyr1 | Eutheria |
| Galeopterus variegatus | galVar2 | Eutheria |
| Giraffa camelopardalis | girCam2 | Eutheria |

| | | |
|---|---|---|
| Giraffa camelopardalis antiquorur[illegible] | girCamAnt3 | Eutheria |
| Giraffa camelopardalis rothschildi | girCamRot3 | Eutheria |
| Giraffa tippelskirchi | girTip1 | Eutheria |
| Giraffa tippelskirchi | girTip2 | Eutheria |
| Giraffa tippelskirchi | girTipp3 | Eutheria |
| Glaucomys volans | glaVol1 | Eutheria |
| Glis glis | gliGli1 | Eutheria |
| Globicephala melas | gloMel3 | Eutheria |
| Gorilla beringei | gorBer1 | Eutheria |
| Gorilla gorilla | gorGor7 | Eutheria |
| Gorilla gorilla gorilla | gorGor6 | Eutheria |
| Grammomys surdaster | graSur1 | Eutheria |
| Grampus griseus | graGri1 | Eutheria |
| Grampus griseus | graGris2A | Eutheria |
| Graphiurus murinus | graMur1 | Eutheria |
| Gulo gulo luscus | gulGulLus2 | Eutheria |
| Halichoerus grypus | halGry1 | Eutheria |
| Halichoerus grypus | halGry2 | Eutheria |
| Halichoerus grypus | halGryp3A | Eutheria |
| Helarctos malayanus | helMal1 | Eutheria |
| Helogale parvula | helPar1 | Eutheria |
| Herpailurus yagouaroundi | pumYag1 | Eutheria |
| Heterocephalus glaber | hetGla2 | Eutheria |
| Heterocephalus glaber | hetGla3 | Eutheria |
| Heterocephalus glaber | hetGla5 | Eutheria |
| Heterohyrax brucei | hetBru2 | Eutheria |
| Hippopotamus amphibius | hipAmp3 | Eutheria |
| Hippopotamus amphibius | hipAmp4 | Eutheria |
| Hippopotamus amphibius kiboko | hipAmphKib5A | Eutheria |
| Hipposideros armiger | hipArm1 | Eutheria |
| Hipposideros galeritus | hipGal1 | Eutheria |
| Hipposideros larvatus | hipLar2 | Eutheria |
| Hipposideros larvatus | hipLar3 | Eutheria |
| Hipposideros pendleburyi | hipPen1 | Eutheria |
| Hippotragus equinus | hipEqu1 | Eutheria |
| Hippotragus niger niger | hipNigNig2 | Eutheria |
| Holochilus nanus | holNanu1 | Eutheria |
| Homo sapiens | hg38 | Eutheria |
| Hoolock leuconedys | hooLeu1 | Eutheria |
| Hyaena hyaena | hyaHya1 | Eutheria |
| Hydrochoerus hydrochaeris | hydHyd1 | Eutheria |
| Hydrochoerus hydrochaeris | hydHyd2 | Eutheria |
| Hydrodamalis gigas | hydGig1 | Eutheria |
| Hydromys chrysogaster | hydChr1 | Eutheria |
| Hydropotes inermis | hydIne1 | Eutheria |
| Hydrurga leptonyx | hydLept1 | Eutheria |
| Hylobates agilis | hylAgi1 | Eutheria |
| Hylobates moloch | hylMol2 | Eutheria |

| | | |
|---|---|---|
| Hylobates pileatus | hylPil1 | Eutheria |
| Hyperoodon ampullatus | hypAmp2 | Eutheria |
| Hystrix brachyura | hysBra1 | Eutheria |
| Hystrix cristata | hysCri1 | Eutheria |
| Ia io | iaxIox1 | Eutheria |
| Ia io | iaxIox2A | Eutheria |
| Ictidomys tridecemlineatus | ictTri2 | Eutheria |
| Ictidomys tridecemlineatus | ictTrid4A | Eutheria |
| Ictidomys tridecemlineatus | ictTrid4B | Eutheria |
| Indri indri | indInd1 | Eutheria |
| Inia geoffrensis | iniGeo2A | Eutheria |
| Inia geoffrensis | iniGeo2B | Eutheria |
| Jaculus jaculus | jacJac2 | Eutheria |
| Kobus ellipsiprymnus | kobEll1 | Eutheria |
| Kobus leche leche | kobLecLec1 | Eutheria |
| Kogia breviceps | kogBre3 | Eutheria |
| Kogia sima | kogSim1 | Eutheria |
| Lagenorhynchus albirostris | lagAlb1 | Eutheria |
| Lagostomus maximus | lagMax1 | Eutheria |
| Lagothrix lagotricha | lagLag1 | Eutheria |
| Lama glama | lamGla1 | Eutheria |
| Lama glama chaku | lamGlaCha1 | Eutheria |
| Lama guanicoe cacsilensis | lamGuaCac1 | Eutheria |
| Lasiopodomys brandtii | lasBran1 | Eutheria |
| Lasiopodomys mandarinus | lasMand1 | Eutheria |
| Lasiurus borealis | lasBor1 | Eutheria |
| Lasiurus cinereus | aeoCin1 | Eutheria |
| Lemmus lemmus | lemLemm1 | Eutheria |
| Leontopithecus chrysomelas | leoChr1 | Eutheria |
| Leontopithecus rosalia | leoRos1 | Eutheria |
| Leontopithecus rosalia | leoRosa2A | Eutheria |
| Leopardus tigrinus | leoTig1 | Eutheria |
| Leptailurus serval | lepServ1 | Eutheria |
| Leptonychotes weddellii | lepWed2 | Eutheria |
| Leptonycteris yerbabuenae | lepYer1 | Eutheria |
| Lepus americanus | lepAme1 | Eutheria |
| Lepus townsendii | lepTow1 | Eutheria |
| Leucopleurus acutus | lagAcu2A | Eutheria |
| Leucopleurus acutus | lagAcu1 | Eutheria |
| Leucopleurus acutus | lagAcu2B | Eutheria |
| Lipotes vexillifer | lipVex1 | Eutheria |
| Litocranius walleri | litWal2 | Eutheria |
| Lontra canadensis | lonCan1 | Eutheria |
| Lophiomys imhausi | lopImh1 | Eutheria |
| Lophocebus aterrimus | lopAte1 | Eutheria |
| Lophostoma evote | lopEvot1A | Eutheria |
| Lophostoma evote | lopEvot1B | Eutheria |
| Loris tardigradus | lorTar1 | Eutheria |

| | | |
|---|---|---|
| Loxodonta africana | loxAfr5A | Eutheria |
| Loxodonta africana | loxAfr5B | Eutheria |
| Lutra lutra | lutLut1 | Eutheria |
| Lycaon pictus | lycPic3 | Eutheria |
| Lycaon pictus | lycPict4A | Eutheria |
| Lycaon pictus | lycPict4B | Eutheria |
| Lynx canadensis | lynCan1 | Eutheria |
| Lynx canadensis | lynCana2 | Eutheria |
| Lynx pardinus | lynPar1 | Eutheria |
| Lynx rufus | lynRuf1 | Eutheria |
| Macaca arctoides | macArc1 | Eutheria |
| Macaca assamensis | macAss1 | Eutheria |
| Macaca cyclopis | macCyc1 | Eutheria |
| Macaca fascicularis | macFas7 | Eutheria |
| Macaca fascicularis | macFas8 | Eutheria |
| Macaca fuscata | macFus1 | Eutheria |
| Macaca mulatta | macMula11 | Eutheria |
| Macaca mulatta | rheMac10 | Eutheria |
| Macaca nemestrina | macNem1 | Eutheria |
| Macaca nemestrina | macNeme2A | Eutheria |
| Macaca nigra | macNir1 | Eutheria |
| Macaca silenus | macSil1 | Eutheria |
| Macaca thibetana thibetana | macThiThi1 | Eutheria |
| Macroglossus sobrinus | macSob1 | Eutheria |
| Madoqua kirkii | madKir1 | Eutheria |
| Mandrillus leucophaeus | manLeu2 | Eutheria |
| Mandrillus sphinx | manSph2 | Eutheria |
| Mandrillus sphinx | manSph3 | Eutheria |
| Manis javanica | manJav3 | Eutheria |
| Manis javanica | manJava4 | Eutheria |
| Manis pentadactyla | manPen4 | Eutheria |
| Marmota flaviventris | marFla1 | Eutheria |
| Marmota flaviventris | marFlav2A | Eutheria |
| Marmota flaviventris | marFlav2B | Eutheria |
| Marmota himalayana | marHima2 | Eutheria |
| Marmota marmota marmota | marMar1 | Eutheria |
| Marmota monax | marMon3 | Eutheria |
| Marmota vancouverensis | marVan1 | Eutheria |
| Marmota vancouverensis | marVanc2 | Eutheria |
| Martes flavigula | marFlav2 | Eutheria |
| Martes flavigula | marFlv1 | Eutheria |
| Martes foina | marFoi1 | Eutheria |
| Martes foina | marFoin2 | Eutheria |
| Martes martes | marMart2 | Eutheria |
| Martes martes | marMat1 | Eutheria |
| Martes zibellina | marZib1 | Eutheria |
| Mastacomys fuscus | masFus1 | Eutheria |
| Mastomys coucha | masCou1 | Eutheria |

| | | |
|---|---|---|
| Megaderma spasma | megSpa1 | Eutheria |
| Megaptera novaeangliae | megNov2 | Eutheria |
| Megaptera novaeangliae | megNova3 | Eutheria |
| Meles meles | meeMel1 | Eutheria |
| Mellivora capensis | melCap1 | Eutheria |
| Mephitis mephitis | mepMeph1 | Eutheria |
| Meriones psammophilus | merPsa1 | Eutheria |
| Meriones unguiculatus | merUng2 | Eutheria |
| Mesocricetus auratus | mesAur3 | Eutheria |
| Mesocricetus auratus | mesAura4 | Eutheria |
| Mesoplodon bidens | mesBid1 | Eutheria |
| Mesoplodon bidens | mesBid2A | Eutheria |
| Mesoplodon bidens | mesBid2B | Eutheria |
| Mesoplodon densirostris | mesDen2 | Eutheria |
| Mesoplodon europaeus | mesEur1 | Eutheria |
| Mesoplodon mirus | mesMir1A | Eutheria |
| Mesoplodon mirus | mesMir1B | Eutheria |
| Mesoplodon stejnegeri | mesSte1 | Eutheria |
| Microcebus griseorufus | micGri1 | Eutheria |
| Microcebus lehilahytsara | micMit1 | Eutheria |
| Microcebus murinus | micMur3 | Eutheria |
| Microcebus murinus | micMuri4A | Eutheria |
| Microcebus ravelobensis | micRav1 | Eutheria |
| Microcebus sp. 3 GT-2019 | micSpe31 | Eutheria |
| Microcebus tavaratra | micTav1 | Eutheria |
| Micromys minutus | micMin1 | Eutheria |
| Micronycteris hirsuta | micHir1 | Eutheria |
| Micronycteris microtis | micMicr1A | Eutheria |
| Micronycteris microtis | micMicr1B | Eutheria |
| Microtus agrestis | micAgr2 | Eutheria |
| Microtus arvalis | micArv1 | Eutheria |
| Microtus californicus | micCal1A | Eutheria |
| Microtus californicus | micCal1B | Eutheria |
| Microtus obscurus | micObs1 | Eutheria |
| Microtus ochrogaster | micOch1 | Eutheria |
| Microtus oregoni | micOre1 | Eutheria |
| Microtus pennsylvanicus | micPen1A | Eutheria |
| Microtus pennsylvanicus | micPen1B | Eutheria |
| Microtus richardsoni arvicoloides | micRicArv1 | Eutheria |
| Miniopterus natalensis | minNat1 | Eutheria |
| Miniopterus schreibersii | minSch1 | Eutheria |
| Miniopterus schreibersii | minSch2A | Eutheria |
| Miniopterus schreibersii | minSch2B | Eutheria |
| Miniopterus schreibersii | minSchr3A | Eutheria |
| Miniopterus schreibersii | minSchr3B | Eutheria |
| Miopithecus talapoin | mioTal1 | Eutheria |
| Mirounga angustirostris | mirAng2 | Eutheria |
| Mirounga leonina | mirLeo1 | Eutheria |

| | | |
|---|---|---|
| Mirza coquereli | mirCoq1 | Eutheria |
| Mirza zaza | mirZaz1 | Eutheria |
| Mogera wogura | mogWogu2 | Eutheria |
| Molossus alvarezi | molAlv2A | Eutheria |
| Molossus alvarezi | molAlv2B | Eutheria |
| Molossus molossus | molMol2 | Eutheria |
| Molossus nigricans | molNig1 | Eutheria |
| Molossus nigricans | molNig2A | Eutheria |
| Molossus nigricans | molNig2B | Eutheria |
| Monachus monachus | monMona1 | Eutheria |
| Monodon monoceros | monMon1 | Eutheria |
| Monodon monoceros | monMon2 | Eutheria |
| Montemys delectorum | praDel1 | Eutheria |
| Mops condylurus | mopCon1 | Eutheria |
| Mormoops blainvillei | morBla1 | Eutheria |
| Moschus berezovskii | mosBer3 | Eutheria |
| Moschus berezovskii | mosBere4 | Eutheria |
| Moschus berezovskii | mosBer2 | Eutheria |
| Moschus chrysogaster | mosChr1 | Eutheria |
| Moschus moschiferus | mosMos1 | Eutheria |
| Mungos mungo | munMug1 | Eutheria |
| Muntiacus crinifrons | munCri2 | Eutheria |
| Muntiacus gongshanensis | munGon1 | Eutheria |
| Muntiacus muntjak | munMun1 | Eutheria |
| Muntiacus reevesi | munRee1 | Eutheria |
| Muntiacus reevesi | munRee2 | Eutheria |
| Muntiacus reevesi | munRee3 | Eutheria |
| Muntiacus vaginalis | munVag1 | Eutheria |
| Murina feae | murAurFea1 | Eutheria |
| Mus caroli | musCar1 | Eutheria |
| Mus minutoides | musMin1 | Eutheria |
| Mus musculus | mm10 | Eutheria |
| Mus musculus | musMusc41 | Eutheria |
| Mus musculus molossinus | musMusMol40 | Eutheria |
| Mus pahari | musPah1 | Eutheria |
| Mus spicilegus | musSpi1 | Eutheria |
| Mus spretus | musSpr2 | Eutheria |
| Muscardinus avellanarius | musAve1 | Eutheria |
| Muscardinus avellanarius | musAvel2 | Eutheria |
| Mustela erminea | musErm1 | Eutheria |
| Mustela eversmannii | musEve1 | Eutheria |
| Mustela lutreola | musLut1 | Eutheria |
| Mustela nigripes | musNig1 | Eutheria |
| Mustela nivalis | musNiv1 | Eutheria |
| Mustela nivalis | musNiva2A | Eutheria |
| Mustela putorius furo | musFur2 | Eutheria |
| Mustela putorius furo | musPutFur2 | Eutheria |
| Mustela sibirica | musSibi1 | Eutheria |

| | | |
|---|---|---|
| Mustela strigidorsa | musStr1 | Eutheria |
| Myodes glareolus | myoGla2 | Eutheria |
| Myodes glareolus | myoGlar3 | Eutheria |
| Myospalax aspalax | myoAspa1 | Eutheria |
| Myospalax psilurus | myoPsil1 | Eutheria |
| Myotis brandtii | myoBra1 | Eutheria |
| Myotis daubentonii | myoDau2 | Eutheria |
| Myotis daubentonii | myoDaub3A | Eutheria |
| Myotis davidii | myoDav1 | Eutheria |
| Myotis emarginatus | myoEma1A | Eutheria |
| Myotis emarginatus | myoEma1B | Eutheria |
| Myotis emarginatus | myoEmar2A | Eutheria |
| Myotis findleyi | myoFin1 | Eutheria |
| Myotis lucifugus | myoLuc1 | Eutheria |
| Myotis myotis | myoMyo6 | Eutheria |
| Myotis mystacinus | myoMys2A | Eutheria |
| Myotis mystacinus | myoMys2B | Eutheria |
| Myotis mystacinus | myoMyst3A | Eutheria |
| Myotis nattereri | myoNat1B | Eutheria |
| Myotis nattereri | myoNatt2B | Eutheria |
| Myotis nattereri | myoNat1A | Eutheria |
| Myotis nattereri | myoNatt2A | Eutheria |
| Myotis nesopolus | myoNeso1A | Eutheria |
| Myotis pilosus | myoRic2 | Eutheria |
| Myotis planiceps | myoPla1 | Eutheria |
| Myotis septentrionalis | myoSep1 | Eutheria |
| Myotis vivesi | myoViv1 | Eutheria |
| Myotis yumanensis | myoYum1A | Eutheria |
| Myotis yumanensis | myoYum1B | Eutheria |
| Myrmecophaga tridactyla | myrTri2 | Eutheria |
| Nanger dama | nanDam2 | Eutheria |
| Nanger dama ruficollis | nanDamRuf3 | Eutheria |
| Nanger granti | nanGra1 | Eutheria |
| Nannospalax galili | nanGal1 | Eutheria |
| Nasalis larvatus | nasLar1 | Eutheria |
| Nasalis larvatus | nasLarv2 | Eutheria |
| Nasua narica | nasNar1 | Eutheria |
| Neodon fuscus | neoFus1 | Eutheria |
| Neodon shergylaensis | neoShe1 | Eutheria |
| Neoeptesicus chiriquinus | neoChir1A | Eutheria |
| Neoeptesicus chiriquinus | neoChir1B | Eutheria |
| Neoeptesicus furinalis | neoFuri1A | Eutheria |
| Neofelis diardi | neoDia1 | Eutheria |
| Neofelis nebulosa | neoNeb2 | Eutheria |
| Neogale vison | neoVis2 | Eutheria |
| Neogale vison | neoViso3A | Eutheria |
| Neomonachus schauinslandi | neoSch1 | Eutheria |
| Neomonachus schauinslandi | neoSch2 | Eutheria |

| | | |
| --- | --- | --- |
| Neophocaena sunameri | neoAsiSun2 | Eutheria |
| Neotoma floridana | neoFlor1A | Eutheria |
| Neotoma lepida | neoLep1 | Eutheria |
| Neotomodon alstoni | neoAls1 | Eutheria |
| Neotragus moschatus | neoMos1 | Eutheria |
| Neotragus pygmaeus | neoPyg1 | Eutheria |
| Nesogale talazaci | micTal1 | Eutheria |
| Nilgiritragus hylocrius | hemHyl1 | Eutheria |
| Noctilio leporinus | nocLep1 | Eutheria |
| Nomascus leucogenys | nomLeu4 | Eutheria |
| Nomascus leucogenys | nomLeuc5 | Eutheria |
| Nomascus siki | nomSik1 | Eutheria |
| Nyctalus aviator | nycAvi1 | Eutheria |
| Nyctalus leisleri | nycLei1A | Eutheria |
| Nyctalus leisleri | nycLei1B | Eutheria |
| Nyctalus leisleri | nycLeis2A | Eutheria |
| Nyctalus leisleri | nycLeis2B | Eutheria |
| Nyctereutes procyonoides | nycPro4 | Eutheria |
| Nycticebus bengalensis | nycBen1 | Eutheria |
| Nycticebus coucang | nycCou2 | Eutheria |
| Nycticeius humeralis | nycHum2 | Eutheria |
| Ochotona argentata | ochArge1 | Eutheria |
| Ochotona curzoniae | ochCur1 | Eutheria |
| Ochotona princeps | ochPri4 | Eutheria |
| Octodon degus | octDeg1 | Eutheria |
| Odobenus rosmarus | odoRos1 | Eutheria |
| Odobenus rosmarus divergens | odoRosDiv1 | Eutheria |
| Odocoileus hemionus | odoHem2 | Eutheria |
| Odocoileus hemionus hemionus | odoHem1 | Eutheria |
| Odocoileus virginianus | odoVir3 | Eutheria |
| Odocoileus virginianus | odoVir2 | Eutheria |
| Odocoileus virginianus | odoVirg4 | Eutheria |
| Okapia johnstoni | okaJoh2 | Eutheria |
| Okapia johnstoni | okaJoh3 | Eutheria |
| Ondatra zibethicus | ondZib1 | Eutheria |
| Onychomys arenicola | onyAre1A | Eutheria |
| Onychomys arenicola | onyAre1B | Eutheria |
| Onychomys leucogaster | onyLeu1 | Eutheria |
| Onychomys torridus | onyTor1 | Eutheria |
| Orcinus orca | orcOrc3 | Eutheria |
| Oreamnos americanus | oreAme1 | Eutheria |
| Oreotragus oreotragus | oreOre1 | Eutheria |
| Orientallactaga bullata | allBul1 | Eutheria |
| Orientallactaga sibirica | oriSib2 | Eutheria |
| Orycteropus afer | oryAfer3A | Eutheria |
| Orycteropus afer afer | oryAfeAfe2 | Eutheria |
| Oryctolagus cuniculus cuniculus | oryCunCun4 | Eutheria |
| Oryx dammah | oryDam1 | Eutheria |

| | | |
|---|---|---|
| Oryx gazella | oryGaz1 | Eutheria |
| Otaria byronia | otaByr1 | Eutheria |
| Otocolobus manul | otoMan1 | Eutheria |
| Otocolobus manul | otoManu2 | Eutheria |
| Otocyon megalotis | otoMeg2 | Eutheria |
| Otolemur crassicaudatus | otoCra1 | Eutheria |
| Otolemur garnettii | otoGar3 | Eutheria |
| Otospermophilus beecheyi | otoBeec1 | Eutheria |
| Ovibos moschatus | oviMos1 | Eutheria |
| Ovis ammon | oviAmm1 | Eutheria |
| Ovis ammon polii | oviAmmoPol2 | Eutheria |
| Ovis aries | oviAri6 | Eutheria |
| Ovis aries | oviArie7 | Eutheria |
| Ovis canadensis | oviCan2 | Eutheria |
| Ovis canadensis | oviCana3 | Eutheria |
| Ovis nivicola lydekkeri | oviNivLyd1 | Eutheria |
| Ovis orientalis | oviOri1 | Eutheria |
| Ovis vignei | oviVign1 | Eutheria |
| Pachyuromys duprasi | pacDup1 | Eutheria |
| Paguma larvata | pagLar1 | Eutheria |
| Pan paniscus | panPan4 | Eutheria |
| Pan troglodytes | panTro6 | Eutheria |
| Pan troglodytes | panTro7 | Eutheria |
| Panthera leo | panLeo2 | Eutheria |
| Panthera leo | panLeo3A | Eutheria |
| Panthera leo | panLeo3B | Eutheria |
| Panthera onca | panOnc2 | Eutheria |
| Panthera onca | panOnc1 | Eutheria |
| Panthera onca | panOnca3A | Eutheria |
| Panthera pardus | panPar2 | Eutheria |
| Panthera tigris | panTig3 | Eutheria |
| Panthera uncia | panUnc1 | Eutheria |
| Panthera uncia | panUnci2 | Eutheria |
| Pantholops hodgsonii | panHod1 | Eutheria |
| Pantholops hodgsonii | panHodg2 | Eutheria |
| Papio anubis | papAnu5 | Eutheria |
| Papio anubis | papAnu6 | Eutheria |
| Papio hamadryas | papHam2 | Eutheria |
| Papio papio | papPap1 | Eutheria |
| Paradoxurus hermaphroditus | parHer1 | Eutheria |
| Pedetes capensis | pedCap1 | Eutheria |
| Pekania pennanti | pekPenn1 | Eutheria |
| Peponocephala electra | pepEle1 | Eutheria |
| Peponocephala electra | pepElec2A | Eutheria |
| Perognathus longimembris pacific[illegible] | perLonPac2 | Eutheria |
| Peromyscus californicus insignis | perCal2 | Eutheria |
| Peromyscus californicus insignis | perCalIns3 | Eutheria |
| Peromyscus crinitus | perCri1 | Eutheria |

| | | |
| --- | --- | --- |
| Peromyscus eremicus | perEre1 | Eutheria |
| Peromyscus eremicus | perErem2 | Eutheria |
| Peromyscus leucopus | perLeu1 | Eutheria |
| Peromyscus maniculatus bairdii | perManBai2 | Eutheria |
| Peromyscus maniculatus bairdii | perManiBai4 | Eutheria |
| Peromyscus maniculatus sonorien[illegible] | perManSon3 | Eutheria |
| Peromyscus nasutus | perNas1 | Eutheria |
| Peromyscus polionotus subgriseu[illegible] | perPol1 | Eutheria |
| Phacochoerus africanus | phaAfr1 | Eutheria |
| Phataginus tricuspis | manTri1 | Eutheria |
| Phataginus tricuspis | phaTri2 | Eutheria |
| Philantomba maxwellii | phiMax1 | Eutheria |
| Phoca largha | phoLar1 | Eutheria |
| Phoca vitulina | phoVit1 | Eutheria |
| Phocoena phocoena | phoPho3 | Eutheria |
| Phocoena sinus | phoSin1 | Eutheria |
| Phodopus roborovskii | phoRob1 | Eutheria |
| Phodopus sungorus | phoSun2 | Eutheria |
| Phyllostomus discolor | phyDis3 | Eutheria |
| Phyllostomus discolor | phyDisc4 | Eutheria |
| Phyllostomus hastatus | phyHast2 | Eutheria |
| Phyllotis vaccarum | phyVac1 | Eutheria |
| Physeter macrocephalus | phyCat2 | Eutheria |
| Physeter macrocephalus | phyMacr3A | Eutheria |
| Piliocolobus tephrosceles | pilTep2 | Eutheria |
| Pipistrellus abramus | pipAbr1 | Eutheria |
| Pipistrellus hanaki | pipHan1 | Eutheria |
| Pipistrellus kuhlii | pipKuh2 | Eutheria |
| Pipistrellus nathusii | pipNat1B | Eutheria |
| Pipistrellus nathusii | pipNat1A | Eutheria |
| Pipistrellus nathusii | pipNath2A | Eutheria |
| Pipistrellus pipistrellus | pipPip1 | Eutheria |
| Pipistrellus pipistrellus | pipPip2 | Eutheria |
| Pipistrellus pipistrellus | pipPipi3A | Eutheria |
| Pipistrellus pipistrellus | pipPipi3B | Eutheria |
| Pipistrellus pygmaeus | pipPyg1 | Eutheria |
| Pithecia mittermeieri | pitMit1 | Eutheria |
| Pithecia pithecia | pitPit1 | Eutheria |
| Pithecia pithecia | pitPit2 | Eutheria |
| Pithecia vanzolinii | pitVan1 | Eutheria |
| Platanista gangetica | plaGan1 | Eutheria |
| Platanista gangetica | plaGang2 | Eutheria |
| Platanista minor | plaMin1 | Eutheria |
| Platyrrhinus helleri | plaHell1B | Eutheria |
| Platyrrhinus helleri | plaHell1A | Eutheria |
| Plecotus auritus | pleAur1 | Eutheria |
| Plecotus auritus | pleAur2 | Eutheria |
| Plecturocebus brunneus | pleBru1 | Eutheria |

| | | |
|---|---|---|
| Plecturocebus caligatus | pleCal1 | Eutheria |
| Pongo abelii | ponAbe3 | Eutheria |
| Pongo abelii | ponAbe4 | Eutheria |
| Pongo pygmaeus | ponPyg1 | Eutheria |
| Pongo pygmaeus | ponPyg2 | Eutheria |
| Pontoporia blainvillei | ponBla1 | Eutheria |
| Prionailurus bengalensis | priBen2 | Eutheria |
| Prionailurus iriomotensis | priIri1 | Eutheria |
| Prionailurus viverrinus | priViv3 | Eutheria |
| Procapra przewalskii | proPrz1 | Eutheria |
| Procavia capensis | proCap4 | Eutheria |
| Procyon lotor | proLot1 | Eutheria |
| Procyon lotor | proLoto2 | Eutheria |
| Propithecus coquereli | proCoq2 | Eutheria |
| Proteles cristata cristata | proCriCri1 | Eutheria |
| Psammomys obesus | psaObe1 | Eutheria |
| Pseudois nayaur | pseNaya1 | Eutheria |
| Pseudomys desertor | pseDes1 | Eutheria |
| Pseudomys fumeus | pseFum1 | Eutheria |
| Pseudorca crassidens | pseCra1 | Eutheria |
| Pseudorca crassidens | pseCra2A | Eutheria |
| Pseudoryx nghetinhensis | pseNghe1 | Eutheria |
| Pteromys volans | pteVola1 | Eutheria |
| Pteronotus mesoamericanus | pteMes1 | Eutheria |
| Pteronotus parnellii | ptePar2 | Eutheria |
| Pteronotus parnellii mexicanus | pteParMex3 | Eutheria |
| Pteronura brasiliensis | pteBra2 | Eutheria |
| Pteropus alecto | pteAle1 | Eutheria |
| Pteropus medius | pteGig1 | Eutheria |
| Pteropus pselaphon | ptePse1 | Eutheria |
| Pteropus rodricensis | pteRod1 | Eutheria |
| Pteropus rufus | pteRufu2A | Eutheria |
| Pteropus rufus | pteRuf1 | Eutheria |
| Pteropus vampyrus | pteVam3 | Eutheria |
| Puma concolor | pumCon1 | Eutheria |
| Puma concolor | pumConc2A | Eutheria |
| Pusa caspica | pusCasp1 | Eutheria |
| Pusa hispida botnica | pusHisBot1 | Eutheria |
| Pusa saimensis | pusHisSai1 | Eutheria |
| Pusa sibirica | pusSib1 | Eutheria |
| Pygathrix nemaeus | pygNem1 | Eutheria |
| Pygathrix nigripes | pygNig1 | Eutheria |
| Rangifer tarandus granti | ranTarGra2 | Eutheria |
| Rangifer tarandus platyrhynchus | ranTaraPla3 | Eutheria |
| Raphicerus campestris | rapCam1 | Eutheria |
| Rattus norvegicus | ratNor8 | Eutheria |
| Rattus rattus | ratRat7 | Eutheria |
| Redunca redunca | redRed1 | Eutheria |

| | | |
|---|---|---|
| Reithrodontomys megalotis longic | reiMegLon1 | Eutheria |
| Rhabdomys dilectus | rhaDil1 | Eutheria |
| Rhabdomys pumilio | rhaPum1 | Eutheria |
| Rhinoceros unicornis | rhiUni1 | Eutheria |
| Rhinolophus affinis | rhiAff2 | Eutheria |
| Rhinolophus affinis | rhiAff4 | Eutheria |
| Rhinolophus clivosus | rhiCliv1A | Eutheria |
| Rhinolophus ferrumequinum | rhiFer5 | Eutheria |
| Rhinolophus ferrumequinum | rhiFer6 | Eutheria |
| Rhinolophus hipposideros | rhiHip1A | Eutheria |
| Rhinolophus hipposideros | rhiHip1B | Eutheria |
| Rhinolophus hipposideros | rhiHipp2A | Eutheria |
| Rhinolophus perniger lanosus | rhiLuc4 | Eutheria |
| Rhinolophus rex | rhiRex1 | Eutheria |
| Rhinolophus sinicus | rhiSin1 | Eutheria |
| Rhinolophus sinicus | rhiSin4 | Eutheria |
| Rhinolophus trifoliatus | rhiTri2 | Eutheria |
| Rhinolophus yonghoiseni | rhiSed2 | Eutheria |
| Rhinopithecus bieti | rhiBie1 | Eutheria |
| Rhinopithecus bieti | rhiBiet3 | Eutheria |
| Rhinopithecus roxellana | rhiRox2 | Eutheria |
| Rhinopithecus strykeri | rhiStr1 | Eutheria |
| Rhinopoma cystops | rhiCyst1A | Eutheria |
| Rhinopoma cystops | rhiCyst1B | Eutheria |
| Rhinopoma microphyllum | rhiMic1 | Eutheria |
| Rhizomys pruinosus | rhiPru1 | Eutheria |
| Rhombomys opimus | rhoOpi1 | Eutheria |
| Rhynchocyon petersi | rhyPet1A | Eutheria |
| Rhynchocyon petersi | rhyPet1B | Eutheria |
| Rhynchomys soricoides | rhySor1 | Eutheria |
| Rhynchonycteris naso | rhyNas2A | Eutheria |
| Rhynchonycteris naso | rhyNas2B | Eutheria |
| Rousettus aegyptiacus | rouAeg4 | Eutheria |
| Rousettus leschenaultii | rouLes1 | Eutheria |
| Rousettus leschenaultii | rouLesc2A | Eutheria |
| Rousettus madagascariensis | rouMad1 | Eutheria |
| Rucervus eldii siamensis | rucEldSia1 | Eutheria |
| Rupicapra rupicapra | rupRup1 | Eutheria |
| Rusa alfredi | rusAlf1 | Eutheria |
| Saccopteryx bilineata | sacBil1 | Eutheria |
| Saccopteryx leptura | sacLep1 | Eutheria |
| Sagmatias australis | lagAus1 | Eutheria |
| Sagmatias obliquidens | lagObl2 | Eutheria |
| Saguinus imperator | sagImp1 | Eutheria |
| Saguinus midas | sagMid1 | Eutheria |
| Saguinus oedipus | sagOed1 | Eutheria |
| Saiga tatarica | saiTat1 | Eutheria |
| Salpingotus crassicauda | salCra1 | Eutheria |

| | | |
|---|---|---|
| Sapajus apella | sapApe3 | Eutheria |
| Sapajus apella | sapApe1 | Eutheria |
| Scalopus aquaticus | scaAqu1 | Eutheria |
| Scaptochirus moschatus | scaMos1 | Eutheria |
| Sciurus carolinensis | neoCar1 | Eutheria |
| Sciurus carolinensis | sciCar1 | Eutheria |
| Sciurus niger | sciNig1 | Eutheria |
| Sciurus vulgaris | sciVul1 | Eutheria |
| Scotinomys teguina | scoTegu1 | Eutheria |
| Scutisorex somereni | scuSome1 | Eutheria |
| Semnopithecus entellus | semEnt1 | Eutheria |
| Sicista trizona | sicTriz1A | Eutheria |
| Sigmodon hispidus | sigHis2 | Eutheria |
| Sigmodon hispidus | sigHisp3 | Eutheria |
| Smutsia gigantea | smuGig1 | Eutheria |
| Solenodon paradoxus | solPar1 | Eutheria |
| Sorex araneus | sorAra3 | Eutheria |
| Sorex cinereus | sorCin1 | Eutheria |
| Sorex fumeus | sorFum1 | Eutheria |
| Sorex hoyi | sorHoyi1 | Eutheria |
| Sorex maritimensis | sorMar1 | Eutheria |
| Sorex ornatus | sorOrn1A | Eutheria |
| Sorex ornatus | sorOrn1B | Eutheria |
| Sousa chinensis | souChi1 | Eutheria |
| Speothos venaticus | speVen1 | Eutheria |
| Spermophilus citellus | speCit1 | Eutheria |
| Spermophilus dauricus | speDau1 | Eutheria |
| Spilogale gracilis | spiGra1 | Eutheria |
| Spilogale interrupta | spiInt1 | Eutheria |
| Stenella attenuata | steAtt1 | Eutheria |
| Stenella clymene | steCly1 | Eutheria |
| Stenella coeruleoalba | steCoe1 | Eutheria |
| Stenella frontalis | steFro1 | Eutheria |
| Stenella longirostris orientalis | steLonOri1 | Eutheria |
| Steno bredanensis | steBre1 | Eutheria |
| Sturnira hondurensis | stuHon1 | Eutheria |
| Sturnira parvidens | stuParv1A | Eutheria |
| Sturnira parvidens | stuParv1B | Eutheria |
| Suncus etruscus | sunEtr1 | Eutheria |
| Suncus murinus | sunMuri1 | Eutheria |
| Suricata suricatta | surSur2 | Eutheria |
| Sus cebifrons | susCeb1 | Eutheria |
| Sus scrofa | susScr11 | Eutheria |
| Sus scrofa | susScro12 | Eutheria |
| Sylvicapra grimmia | sylGri1 | Eutheria |
| Sylvilagus bachmani | sylBac1 | Eutheria |
| Sylvilagus floridanus | sylFlo1 | Eutheria |
| Symphalangus syndactylus | symSyn3 | Eutheria |

| | | |
|---|---|---|
| Symphalangus syndactylus | symSyn4 | Eutheria |
| Syncerus caffer | synCaf1 | Eutheria |
| Tadarida brasiliensis | tadBra3 | Eutheria |
| Tadarida teniotis | tadTeni1A | Eutheria |
| Talpa europaea | talEur1A | Eutheria |
| Talpa europaea | talEur1B | Eutheria |
| Talpa occidentalis | talOcc1 | Eutheria |
| Tamandua tetradactyla | tamTet2 | Eutheria |
| Tamias sibiricus | tamSib1 | Eutheria |
| Tamias sibiricus | tamSibi2 | Eutheria |
| Tapirus indicus | tapInd1 | Eutheria |
| Tapirus indicus | tapInd2 | Eutheria |
| Tapirus indicus | tapIndi3A | Eutheria |
| Tapirus indicus | tapIndi3B | Eutheria |
| Tapirus terrestris | tapTer1 | Eutheria |
| Tapirus terrestris | tapTer2 | Eutheria |
| Taxidea taxus jeffersonii | taxTax1 | Eutheria |
| Tenrec ecaudatus | tenEca1A | Eutheria |
| Tenrec ecaudatus | tenEca1B | Eutheria |
| Tenrec ecaudatus | tenEcau2A | Eutheria |
| Tenrec ecaudatus | tenEcau2B | Eutheria |
| Theropithecus gelada | theGel1 | Eutheria |
| Thomomys bottae | thoBot2A | Eutheria |
| Thomomys bottae | thoBot2B | Eutheria |
| Tokudaia muenninki | tokMue1 | Eutheria |
| Tokudaia osimensis | tokOsi1 | Eutheria |
| Tokudaia tokunoshimensis | tokTok1 | Eutheria |
| Tolypeutes matacus | tolMata2 | Eutheria |
| Tonatia bakeri | tonSau1 | Eutheria |
| Trachops cirrhosus | traCir2 | Eutheria |
| Trachypithecus francoisi | traFra1 | Eutheria |
| Trachypithecus germaini | traGer1 | Eutheria |
| Trachypithecus phayrei crepuscul | traPhaCre1 | Eutheria |
| Trachypithecus shortridgei | traShor1 | Eutheria |
| Tragelaphus eurycerus isaaci | traEurIsa1 | Eutheria |
| Tragelaphus imberbis | traImb1 | Eutheria |
| Tragelaphus scriptus | traScr1 | Eutheria |
| Tragelaphus strepsiceros | traStr1 | Eutheria |
| Tragulus javanicus | traJav1 | Eutheria |
| Tragulus kanchil | traKan2 | Eutheria |
| Tremarctos ornatus | treOrn2 | Eutheria |
| Tremarctos ornatus | treOrna3 | Eutheria |
| Trichechus inunguis | triInu1A | Eutheria |
| Trichechus inunguis | triInu1B | Eutheria |
| Trichechus manatus | triManLat2 | Eutheria |
| Tupaia chinensis | tupChi2 | Eutheria |
| Tursiops aduncus | turAdu2 | Eutheria |
| Tursiops truncatus | turTru5 | Eutheria |

| | | |
| --- | --- | --- |
| Tylonycteris robustula | tylRobu1 | Eutheria |
| Typhlomys cinereus | typCin1 | Eutheria |
| Urocitellus parryii | uroPar2A | Eutheria |
| Urocitellus parryii | uroPar2B | Eutheria |
| Urocitellus parryii | uroPar1 | Eutheria |
| Urocyon cinereoargenteus | uroCin1 | Eutheria |
| Uromys caudimaculatus | uroCau1 | Eutheria |
| Uropsilus gracilis | uroGra1 | Eutheria |
| Ursus americanus | ursAme3 | Eutheria |
| Ursus americanus | ursAmer4 | Eutheria |
| Ursus arctos | ursArc2 | Eutheria |
| Ursus maritimus | ursMar2 | Eutheria |
| Ursus thibetanus thibetanus | ursThi1 | Eutheria |
| Urva auropunctata | urvAur1 | Eutheria |
| Vespertilio murinus | vesMur1 | Eutheria |
| Vespertilio murinus | vesMuri2A | Eutheria |
| Vespertilio murinus | vesMuri2B | Eutheria |
| Vicugna pacos | vicPac4 | Eutheria |
| Vicugna pacos | vicPaco5 | Eutheria |
| Vicugna pacos huacaya | vicPacHua3 | Eutheria |
| Vicugna vicugna mensalis | vicVicMen1 | Eutheria |
| Vulpes corsac | vulCor1 | Eutheria |
| Vulpes ferrilata | vulFer1 | Eutheria |
| Vulpes lagopus | vulLag2 | Eutheria |
| Vulpes vulpes | vulVul2 | Eutheria |
| Vulpes vulpes | vulVul3 | Eutheria |
| Xanthonycticebus pygmaeus | xanPyg1 | Eutheria |
| Xerus inauris | xerIna1 | Eutheria |
| Xerus rutilus | xerRut1 | Eutheria |
| Zalophus californianus | zalCal1 | Eutheria |
| Zalophus californianus | zalCali2 | Eutheria |
| Zapus hudsonius | zapHud1 | Eutheria |
| Ziphius cavirostris | zipCav1 | Eutheria |
| Bos gaurus | bosGau1 | Eutheria |
| Callithrix penicillata | calPen1 | Eutheria |
| Lepus americanus | lepAmer2 | Eutheria |
| Lepus capensis | lepCap1 | Eutheria |
| Lepus castroviejoi | lepCast1 | Eutheria |
| Lepus europaeus | lepEur1 | Eutheria |
| Lepus oiostolus | lepOio1 | Eutheria |
| Lepus timidus | lepTim1 | Eutheria |
| Lepus timidus | lepTimi2 | Eutheria |
| Lepus tolai | lepTola1 | Eutheria |
| Lepus yarkandensis | lepYar1 | Eutheria |
| Oryctolagus cuniculus | oryCuni5 | Eutheria |
| Oryctolagus cuniculus | oryCuni6 | Eutheria |
| Cryptotis parvus | cryPar1 | Eutheria |
| Ctenodactylus gundi | cteGun1 | Eutheria |

| | | |
| --- | --- | --- |
| Ctenodactylus gundi | cteGund2A | Eutheria |
| Delphinus delphis | delDel2 | Eutheria |
| Delphinus delphis | delDelp3 | Eutheria |
| Dinomys branickii | dinBra1 | Eutheria |
| Enhydra lutris nereis | enhLutNer1 | Eutheria |
| Eulemur coronatus | eulCoro1 | Eutheria |
| Eulemur flavifrons | eulFla1 | Eutheria |
| Eulemur fulvus | eulFul1 | Eutheria |
| Eulemur fulvus collaris | eulCol1 | Eutheria |
| Eulemur macaco | eulMac1 | Eutheria |
| Eulemur mongoz | eulMon1 | Eutheria |
| Eulemur rufifrons | eulRuf1 | Eutheria |
| Gardnerycteris keenani | garKeen1A | Eutheria |
| Gardnerycteris keenani | garKeen1B | Eutheria |
| Geomys bursarius | geoBur1 | Eutheria |
| Hapalemur alaotrensis | hapAlao1 | Eutheria |
| Lemur catta | lemCat1 | Eutheria |
| Lemur catta | lemCat2 | Eutheria |
| Lyroderma lyra | megLyr2 | Eutheria |
| Macroderma gigas | macGiga1 | Eutheria |
| Macrotus californicus | macCal1 | Eutheria |
| Marmota himalayana | marHim1 | Eutheria |
| Molossus alvarezi | molAlv1 | Eutheria |
| Myocastor coypus | myoCoy2 | Eutheria |
| Petromus typicus | petTyp1 | Eutheria |
| Plecturocebus bernhardi | pleBer1 | Eutheria |
| Plecturocebus cinerascens | pleCin1 | Eutheria |
| Plecturocebus cupreus | pleCup1 | Eutheria |
| Plecturocebus dubius | pleDub1 | Eutheria |
| Plecturocebus grovesi | pleGro1 | Eutheria |
| Plecturocebus hoffmannsi | pleHof1 | Eutheria |
| Plecturocebus miltoni | pleMil1 | Eutheria |
| Plecturocebus moloch | pleMol1 | Eutheria |
| Potos flavus | potFla1 | Eutheria |
| Procavia capensis | proCap3 | Eutheria |
| Prolemur simus | proSim1 | Eutheria |
| Saimiri boliviensis | saiBoli4 | Eutheria |
| Saimiri boliviensis boliviensis | saiBolBol2 | Eutheria |
| Saimiri boliviensis boliviensis | saiBolBol3 | Eutheria |
| Saimiri sciureus | saiSci1 | Eutheria |
| Thryonomys swinderianus | thrSwi1 | Eutheria |
| Tolypeutes matacus | tolMat1 | Eutheria |
| Urocyon littoralis catalinae | uroLitCat1 | Eutheria |
| Varecia variegata | varVar1 | Eutheria |
| Hexaprotodon liberiensis | hexLib1 | Eutheria |
| Chlorocebus sabaeus | chlSab3 | Eutheria |
| Elephantulus edwardii | eleEdw1 | Eutheria |
| Plecturocebus donacophilus | pleDon1 | Eutheria |

| | | |
| --- | --- | --- |
| Bettongia gaimardi | betGaim1A | Metatheria |
| Lestoros inca | lesInca1A | Metatheria |
| Trichosurus vulpecula | triVul1 | Metatheria |
| Vombatus ursinus | vomUrs1 | Metatheria |
| Antechinus flavipes | antFla1 | Metatheria |
| Antechinus stuartii | antStu1 | Metatheria |
| Dasyurus maculatus | dasMacu1 | Metatheria |
| Dasyurus viverrinus | dasViv1 | Metatheria |
| Sarcophilus harrisii | sarHarr3 | Metatheria |
| Sarcophilus harrisii | sarHarr4 | Metatheria |
| Sarcophilus harrisii | mSarHar1.11 | Metatheria |
| Sminthopsis crassicaudata | smiCra1 | Metatheria |
| Didelphis virginiana | didVir1 | Metatheria |
| Monodelphis domestica | monDom6 | Metatheria |
| Monodelphis domestica | mMonDom1 | Metatheria |
| Gymnobelideus leadbeateri | gymLea2 | Metatheria |
| Notamacropus eugenii | notEuge4 | Metatheria |
| Phascolarctos cinereus | phaCine3 | Metatheria |
| Phascolarctos cinereus | mPhaCin1 | Metatheria |
| Trichosurus vulpecula | triVul2 | Metatheria |
| Dromiciops gliroides | droGli1 | Metatheria |
| Macrotis lagotis | macLag1 | Metatheria |
| Bettongia penicillata ogilbyi | betPenOgi1 | Metatheria |
| Ornithorhynchus anatinus | ornAna4 | Prototheria |
| Ornithorhynchus anatinus | mOrnAna1 | Prototheria |
| Tachyglossus aculeatus | mTacAcu1 | Prototheria |
| Tachyglossus aculeatus | tacAcu2 | Prototheria |
