## Supplementary Table 2 for "Evolutionary Analysis of Interferon Epsilon Reveals Eutherian Origin, Pseudogenisation and Divergent Promoter Region Structure across Phylogeny"

| Taxonomic Name | NCBI GeneID | Description | Taxonomy |
| --- | --- | --- | --- |
| Homo sapiens | 338376 | interferon epsilon | Eutherian |
| Mus musculus | 230405 | interferon epsilon | Eutherian |
| Bos taurus | 101904725 | interferon epsilon | Eutherian |
| Equus caballus | 100065067 | interferon epsilon | Eutherian |
| Pan troglodytes | 473203 | interferon epsilon | Eutherian |
| Ovis aries | 101104211 | interferon epsilon | Eutherian |
| Sus scrofa | 100125969 | interferon epsilon | Eutherian |
| Rattus norvegicus | 108350996 | interferon, epsilon | Eutherian |
| Camelus ferus | 102514534 | interferon epsilon | Eutherian |
| Myotis davidii | 102760369 | interferon epsilon | Eutherian |
| Pteropus alecto | 102893643 | interferon epsilon | Eutherian |
| Callithrix jacchus | 100392730 | interferon epsilon | Eutherian |
| Oryctolagus cuniculu | 100341910 | interferon epsilon | Eutherian |
| Ailuropoda melanoleu | 100471673 | interferon epsilon | Eutherian |
| Nomascus leucogeny | 100594206 | interferon epsilon | Eutherian |
| Otolemur garnettii | 100944349 | interferon epsilon | Eutherian |
| Papio anubis | 101015788 | interferon epsilon | Eutherian |
| Felis catus | 101086758 | interferon epsilon | Eutherian |
| Ochotona princeps | 101532119 | interferon epsilon | Eutherian |
| Condylura cristata | 101622313 | interferon epsilon | Eutherian |
| Echinops telfairi | 101648172 | interferon epsilon | Eutherian |
| Ictidomys tridecemlin | 101976574 | interferon epsilon | Eutherian |
| Microtus ochrogaster | 101996778 | interferon epsilon | Eutherian |
| Chinchilla lanigera | 102006570 | interferon epsilon | Eutherian |
| Macaca fascicularis | 102139283 | interferon epsilon | Eutherian |
| Myotis brandtii | 102257918 | interferon epsilon | Eutherian |
| Bos mutus | 102284743 | interferon epsilon | Eutherian |
| Bubalus bubalis | 102411482 | interferon epsilon | Eutherian |
| Myotis lucifugus | 102441859 | interferon epsilon | Eutherian |
| Leptonychotes wedde | 102726941 | interferon epsilon | Eutherian |
| Chrysochloris asiatic | 102829326 | interferon epsilon | Eutherian |
| Elephantulus edward | 102843864 | interferon epsilon | Eutherian |
| Panthera tigris | 102959561 | interferon epsilon | Eutherian |
| Physeter macrocepha | 102979459 | interferon epsilon | Eutherian |
| Lipotes vexillifer | 103090134 | interferon epsilon | Eutherian |
| Erinaceus europaeus | 103122498 | interferon epsilon | Eutherian |
| Carlito syrichta | 103255404 | interferon epsilon | Eutherian |
| Equus przewalskii | 103558745 | interferon epsilon | Eutherian |
| Galeopterus variegatu | 103598042 | interferon epsilon | Eutherian |
| Ursus maritimus | 103666986 | interferon epsilon | Eutherian |
| Nannospalax galili | 103730661 | interferon epsilon | Eutherian |
| Rhinopithecus roxella | 104671750 | interferon epsilon | Eutherian |
| Camelus bactrianus | 105061874 | interferon epsilon | Eutherian |
| Camelus dromedariu | 105105542 | interferon epsilon | Eutherian |
| Pteropus vampyrus | 105298438 | interferon epsilon | Eutherian |
| Mandrillus leucophae | 105533797 | interferon epsilon | Eutherian |
| Cercocebus atys | 105591324 | interferon epsilon | Eutherian |

| | | | |
|---|---|---|---|
| Aotus nancymaae | 105715631 | interferon epsilon | Eutherian |
| Dasypus novemcinct | 105745915 | interferon epsilon | Eutherian |
| Propithecus coquerel | 105826991 | interferon epsilon | Eutherian |
| Dipodomys ordii | 105989013 | interferon epsilon | Eutherian |
| Cavia porcellus | 106025488 | interferon epsilon | Eutherian |
| Acinonyx jubatus | 106986384 | interferon epsilon | Eutherian |
| Macaca mulatta | 106993736 | interferon epsilon | Eutherian |
| Cebus imitator | 108316270 | interferon epsilon | Eutherian |
| Manis javanica | 108408540 | interferon epsilon | Eutherian |
| Rhinopithecus bieti | 108537089 | interferon epsilon | Eutherian |
| Panthera pardus | 109255831 | interferon epsilon | Eutherian |
| Hipposideros armiger | 109374662 | interferon epsilon | Eutherian |
| Tursiops truncatus | 109549917 | interferon epsilon | Eutherian |
| Bos indicus | 109562628 | interferon epsilon | Eutherian |
| Castor canadensis | 109678499 | interferon epsilon | Eutherian |
| Odocoileus virginianu | 110144821 | interferon epsilon | Eutherian |
| Mus pahari | 110323960 | interferon epsilon | Eutherian |
| Meriones unguiculatu | 110543506 | interferon epsilon | Eutherian |
| Neomonachus schau | 110582998 | interferon epsilon | Eutherian |
| Canis lupus familiaris | 111089992 | interferon epsilon | Eutherian |
| Delphinapterus leuca | 111163105 | interferon epsilon | Eutherian |
| Piliocolobus tephrosc | 111537200 | interferon epsilon | Eutherian |
| Desmodus rotundus | 112302731 | interferon epsilon | Eutherian |
| Pan paniscus | 112440856 | interferon epsilon | Eutherian |
| Theropithecus gelada | 112608331 | interferon epsilon | Eutherian |
| Callorhinus ursinus | 112809655 | interferon epsilon | Eutherian |
| Puma concolor | 112864603 | interferon epsilon | Eutherian |
| Vulpes vulpes | 112911634 | interferon epsilon | Eutherian |
| Urocitellus parryii | 113189638 | interferon epsilon | Eutherian |
| Bos indicus x Bos tau | 113897783 | interferon epsilon | Eutherian |
| Zalophus californianu | 113934677 | interferon epsilon | Eutherian |
| Marmota flaviventris | 114089151 | interferon epsilon | Eutherian |
| Phyllostomus discolo | 114491882 | interferon epsilon | Eutherian |
| Grammomys surdast | 114625954 | interferon epsilon | Eutherian |
| Peromyscus leucopu | 114698356 | interferon epsilon | Eutherian |
| Monodon monoceros | 114884785 | interferon epsilon | Eutherian |
| Suricata suricatta | 115275735 | interferon epsilon | Eutherian |
| Lynx canadensis | 115499854 | interferon epsilon | Eutherian |
| Globicephala melas | 115839006 | interferon epsilon | Eutherian |
| Gorilla gorilla gorilla | 115935800 | interferon epsilon | Eutherian |
| Mastomys coucha | 116095422 | interferon epsilon | Eutherian |
| Hylobates moloch | 116458609 | interferon epsilon | Eutherian |
| Mustela erminea | 116570217 | interferon epsilon | Eutherian |
| Phoca vitulina | 116625216 | interferon epsilon | Eutherian |
| Phocoena sinus | 116755013 | interferon epsilon | Eutherian |
| Lontra canadensis | 116869509 | interferon epsilon | Eutherian |
| Rattus rattus | 116887956 | interferon epsilon | Eutherian |
| Rhinolophus ferrume | 117032508 | interferon epsilon | Eutherian |

| | | | |
|---|---|---|---|
| Trachypithecus franc | 117098654 | interferon epsilon | Eutherian |
| Mirounga leonina | 118018236 | interferon epsilon | Eutherian |
| Halichoerus grypus | 118529714 | interferon epsilon | Eutherian |
| Onychomys torridus | 118577435 | interferon epsilon | Eutherian |
| Molossus molossus | 118629334 | interferon epsilon | Eutherian |
| Myotis myotis | 118666883 | interferon epsilon | Eutherian |
| Pipistrellus kuhlii | 118716771 | interferon epsilon | Eutherian |
| Manis pentadactyla | 118913619 | interferon epsilon | Eutherian |
| Sturnira hondurensis | 118984054 | interferon epsilon | Eutherian |
| Artibeus jamaicensis | 119058841 | interferon epsilon | Eutherian |
| Talpa occidentalis | 119232337 | interferon epsilon | Eutherian |
| Choloepus didactylus | 119505586 | interferon epsilon | Eutherian |
| Hyaena hyaena | 120223230 | interferon epsilon | Eutherian |
| Oryx dammah | 120862169 | interferon epsilon | Eutherian |
| Herpailurus yagouaro | 121034396 | interferon epsilon | Eutherian |
| Ochotona curzoniae | 121144965 | interferon epsilon | Eutherian |
| Microtus oregoni | 121447957 | interferon epsilon | Eutherian |
| Vulpes lagopus | 121495365 | interferon epsilon | Eutherian |
| Dipodomys spectabil | 122118955 | interferon epsilon | Eutherian |
| Panthera leo | 122205387 | interferon epsilon | Eutherian |
| Cervus canadensis | 122452958 | interferon epsilon | Eutherian |
| Prionailurus bengalen | 122474759 | interferon epsilon | Eutherian |
| Neogale vison | 122916732 | interferon epsilon | Eutherian |
| Leopardus geoffroyi | 123592619 | interferon epsilon | Eutherian |
| Phyllostomus hastatu | 123819641 | interferon epsilon | Eutherian |
| Mirounga angustirost | 123849682 | interferon epsilon | Eutherian |
| Meles meles | 123952835 | interferon epsilon | Eutherian |
| Marmota monax | 124108769 | interferon epsilon | Eutherian |
| Equus quagga | 124240866 | interferon epsilon | Eutherian |
| Lynx rufus | 124525751 | interferon epsilon | Eutherian |
| Sciurus carolinensis | 124963998 | interferon epsilon | Eutherian |
| Phacochoerus african | 125119948 | interferon epsilon | Eutherian |
| Prionailurus viverrinu | 125150646 | interferon epsilon | Eutherian |
| Perognathus longime | 125352716 | interferon epsilon | Eutherian |
| Suncus etruscus | 126002642 | interferon epsilon | Eutherian |
| Elephas maximus ind | 126083176 | interferon epsilon | Eutherian |
| Alexandromys fortis | 126510726 | interferon epsilon | Eutherian |
| Macaca thibetana thi | 126937599 | interferon epsilon | Eutherian |
| Acomys russatus | 127207321 | interferon epsilon | Eutherian |
| Phodopus roborovski | 127224850 | interferon epsilon | Eutherian |
| Apodemus sylvaticus | 127679979 | interferon epsilon | Eutherian |
| Budorcas taxicolor | 128052870 | interferon epsilon | Eutherian |
| Peromyscus californi | 128097224 | interferon epsilon | Eutherian |
| Nycticebus coucang | 128563694 | interferon epsilon | Eutherian |
| Pongo pygmaeus | 129044093 | interferon epsilon | Eutherian |
| Pteronotus mesoame | 129077626 | interferon epsilon | Eutherian |
| Symphalangus synda | 129490324 | interferon epsilon | Eutherian |
| Nyctereutes procyono | 129495278 | interferon epsilon | Eutherian |

| | | | |
|---|---|---|---|
| Psammomys obesus | 129685437 | interferon epsilon | Eutherian |
| Sorex fumeus | 130026544 | interferon epsilon | Eutherian |
| Chionomys nivalis | 130884039 | interferon epsilon | Eutherian |
| Diceros bicornis mino | 131420257 | interferon epsilon | Eutherian |
| Neofelis nebulosa | 131491835 | interferon epsilon | Eutherian |
| Kogia breviceps | 131761084 | interferon epsilon | Eutherian |
| Peromyscus eremicu | 131905019 | interferon epsilon | Eutherian |
| Mustela nigripes | 132025115 | interferon epsilon | Eutherian |
| Myotis daubentonii | 132212746 | interferon epsilon | Eutherian |
| Delphinus delphis | 132426681 | interferon epsilon | Eutherian |
| Mesoplodon densiros | 132492682 | interferon epsilon | Eutherian |
| Lagenorhynchus albir | 132523685 | interferon epsilon | Eutherian |
| Panthera onca | 132663446 | interferon epsilon | Eutherian |
| Dama dama | 133048711 | interferon epsilon | Eutherian |
| Eubalaena glacialis | 133097219 | interferon epsilon | Eutherian |
| Bos javanicus | 133252505 | interferon epsilon | Eutherian |
| Lepus europaeus | 133771814 | interferon epsilon | Eutherian |
| Cynocephalus volans | 134364392 | interferon epsilon | Eutherian |
| Pseudophryne corrob | 135055164 | interferon epsilon | Amphibian |
| Phocoena phocoena | 136125040 | interferon epsilon | Eutherian |
| Muntiacus reevesi | 136148289 | interferon epsilon | Eutherian |
| Saccopteryx bilineata | 136322254 | interferon epsilon | Eutherian |
| Saccopteryx leptura | 136391413 | interferon epsilon | Eutherian |
| Pseudorca crassiden | 137227899 | interferon epsilon | Eutherian |
| Eschrichtius robustus | 137770810 | interferon epsilon | Eutherian |
| Capricornis sumatrae | 138080648 | interferon epsilon | Eutherian |
| Ovis canadensis | 138434620 | interferon epsilon | Eutherian |
| Dipodomys merriami | 138817011 | interferon epsilon | Eutherian |
| Myotis yumanensis | 139020563 | interferon epsilon | Eutherian |
| Canis lupus baileyi | 140641525 | interferon epsilon | Eutherian |
| Chlorocebus sabaeus | 140712940 | interferon epsilon | Eutherian |
| Mixophyes fleayi | 142094361 | interferon epsilon | Amphibian |
| Tenrec ecaudatus | 142458950 | interferon epsilon | Eutherian |
| Microtus pennsylvani | 142834467 | interferon epsilon | Eutherian |
| Callospermophilus la | 143390899 | interferon epsilon | Eutherian |
| Tamandua tetradacty | 143660802 | interferon epsilon | Eutherian |
| Canis aureus | 144322282 | interferon epsilon | Eutherian |
| Giraffa tippelskirchi | 145516166 | interferon epsilon | Eutherian |
| Sciurus vulgaris | 306644732 | interferon epsilon | Eutherian |
| Hyperoodon ampullat | 307054587 | interferon epsilon | Eutherian |
| Stenella coeruleoalba | 307188967 | interferon epsilon | Eutherian |
| Plecotus auritus | 308249047 | interferon epsilon | Eutherian |
| Martes martes | 308353675 | interferon epsilon | Eutherian |
| Micromys minutus | 308424629 | interferon epsilon | Eutherian |
| Myotis nattereri | 308528239 | interferon epsilon | Eutherian |
| Miniopterus schreibe | 308563563 | interferon epsilon | Eutherian |
| Mesoplodon bidens | 308618762 | interferon epsilon | Eutherian |
| Spermophilus citellus | 308642345 | interferon epsilon | Eutherian |

| | | | |
|---|---|---|---|
| Marmota marmota m | 107147928 | interferon epsilon | Eutherian |
| Neophocaena asiaeo | 112395022 | interferon epsilon | Eutherian |
| Hippopotamus amph | 130844120 | interferon epsilon | Eutherian |
| Macaca nemestrina | 105498421 | interferon epsilon | Eutherian |
| Mus caroli | 110292076 | interferon epsilon | Eutherian |
| Mesoplodon mirus | 309802708 | interferon epsilon | Eutherian |
| Grampus griseus | 309824332 | interferon epsilon | Eutherian |
| Mustela nivalis | 309846471 | interferon epsilon | Eutherian |
| Talpa europaea | 311172611 | interferon epsilon | Eutherian |
| Pongo abelii | 100431405 | interferon epsilon | Eutherian |
| Loxodonta africana | 100659699 | interferon epsilon | Eutherian |
| Cricetulus griseus | 100761194 | interferon epsilon | Eutherian |
| Orcinus orca | 101275774 | interferon epsilon | Eutherian |
| Trichechus manatus l | 101350632 | interferon epsilon | Eutherian |
| Odobenus rosmarus [illegible] | 101379091 | interferon epsilon | Eutherian |
| Sorex araneus | 101550636 | interferon epsilon | Eutherian |
| Jaculus jaculus | 101603685 | interferon epsilon | Eutherian |
| Mustela putorius furo | 101674164 | interferon epsilon | Eutherian |
| Heterocephalus glabe | 101699626 | interferon epsilon | Eutherian |
| Mesocricetus auratus | 101835486 | interferon epsilon | Eutherian |
| Capra hircus | 102177059 | interferon epsilon | Eutherian |
| Tupaia belangeri chin | 102468310 | interferon epsilon | Eutherian |
| Vicugna pacos | 102543840 | interferon epsilon | Eutherian |
| Peromyscus manicul | 102922016 | interferon epsilon | Eutherian |
| Balaenoptera acutoro | 103011332 | interferon epsilon | Eutherian |
| Orycteropus afer afer | 103203421 | interferon epsilon | Eutherian |
| Eptesicus fuscus | 103297388 | interferon epsilon | Eutherian |
| Bison bison bison | 104998240 | interferon epsilon | Eutherian |
| Colobus angolensis p | 105503435 | interferon epsilon | Eutherian |
| Microcebus murinus | 105874191 | interferon epsilon | Eutherian |
| Equus asinus | 106824788 | interferon epsilon | Eutherian |
| Rousettus aegyptiacu | 107506704 | interferon epsilon | Eutherian |
| Miniopterus natalens | 107541202 | interferon epsilon | Eutherian |
| Rhinolophus sinicus | 109436477 | interferon epsilon | Eutherian |
| Ursus arctos | 113260289 | interferon epsilon | Eutherian |
| Aethalodelphis obliqu | 113610710 | interferon epsilon | Eutherian |
| Eumetopias jubatus | 114218268 | interferon epsilon | Eutherian |
| Arvicanthis niloticus | 117708150 | interferon epsilon | Eutherian |
| Balaenoptera muscul | 118897133 | interferon epsilon | Eutherian |
| Arvicola amphibius | 119816041 | interferon epsilon | Eutherian |
| Pteropus medius | 120617123 | interferon epsilon | Eutherian |
| Cervus elaphus | 122685781 | interferon epsilon | Eutherian |
| Ursus americanus | 123781019 | interferon epsilon | Eutherian |
| Myodes glareolus | 125412588 | interferon epsilon | Eutherian |
| Moschus berezovskii | 129557539 | interferon epsilon | Eutherian |
| Bubalus kerabau | 129650921 | interferon epsilon | Eutherian |
| Balaenoptera ricei | 132367795 | interferon epsilon | Eutherian |
| Crocuta crocuta | 144234301 | interferon epsilon | Eutherian |

| | | | |
|---|---|---|---|
| Cnephaeus nilssonii | 307111430 | interferon epsilon | Eutherian |
| Rhinolophus hipposi[illegible] | 308504995 | interferon epsilon | Eutherian |
| Balaenoptera boreali[illegible] | 309633863 | interferon epsilon | Eutherian |
| Balaenoptera physal[illegible] | 309664750 | interferon epsilon | Eutherian |
| Enhydra lutris kenyon[illegible] | 111159843 | interferon epsilon | Eutherian |
| Ceratotherium simu[illegible] | 101401322 | interferon epsilon | Eutherian |
| Coturnix japonica | 107306613 | interferon epsilon | Avian |
| Bos grunniens | 147366740 | interferon epsilon | Eutherian |
| Leucopleurus acutus | 309963684 | interferon epsilon | Eutherian |
| Acomys minous | 311593655 | interferon epsilon | Eutherian |
| Pipistrellus hanaki | 311630307 | interferon epsilon | Eutherian |
