## Supplementary Table 3 for "Evolutionary Analysis of Interferon Epsilon Reveals Eutherian Origin, Pseudogenisation and Divergent Promoter Region Structure across Phylogeny"

| Species | Interferon | Accession Number (NCBI GenBank / RefSeq) |
| --- | --- | --- |
| Homo Sapiens | IFNE | NP 795372.1 |
| | IFNA4 | NP 066546.1 |
| | IFNA7 | NP 66401.2 |
| | IFNA8 | NP 002161.2 |
| | IFNK | NP 064509.2 |
| | IFNA1 | NP 076918.1 |
| | IFNB | NP 002167.1 |
| | IFNW | NP 002168.1 |
| Pan Troglodytes | IFNE | XP 054513958.1 |
| | IFNB | XP 054513955.1 |
| | IFNA4 | PNI99221.1 |
| | IFNW | XP 016816170.1 |
| | IFNK | XP 016816192.3 |
| | IFNA8 | XP 528569.2 |
| | IFNA5 | XP 528565.2 |
| | IFNA1 | PNI99234.1 |
| Ovis Aries | IFNE | XP 060266985.1 |
| | IFNB | XP 004004448.2 |
| | IFNA1 | XP 004004453.3 |
| | IFNK | XP 042099440.1 |
| | IFNT11 | AAA31573.1 |
| | IFNT2 | CAA30753.1 |
| Mus Musculus | IFNE | NP 796322.1 |
| | IFNB | NP 034640.1 |
| | IFNA1 | NP 034632.2 |
| | IFNA4 | NP 034634.1 |
| | IFNK | NP 954608.1 |
| | IFNA2 | NP 034633.2 |
| | IFNA7 | NP 032360.2 |
| Dasypus Novemcinctus | IFNE | XP 023443887.1 |
| | IFNB | XP 004446807.1 |
| | IFNK | XP 004482063.1 |
| | IFNA2-like | XP 004456138.1 |
| Felis Catus | IFNE | NP 001265758.1 |
| | IFNB | NP 001009297.1 |
| | IFNA1 | NP 001231949.1 |
| | IFNA5 | QFR99225.1 |
| | IFNA7 | NP 001009197.3 |
| | IFNK | XP 019671621.1 |
| | IFNW4 | ABD78707.1 |
| | IFNA8 | NP 001009193.2 |
| Equus Caballus | IFNE | F6Z7A7 |
| | IFNA2 | AAA30950.1 |
| | IFNB1 | AAA30954.1 |
| Loxodonta Africana | IFNE | XP 010596201.1 |
| | IFNA5-like | XP 003407699.1 |
| | IFNB1 | XP 003407384.2 |

| | | |
| --- | --- | --- |
| Monodelphis Domestica | IFNB | XP 001373462.2 |
| | IFN4 | XP 001373523.2 |
| | IFN2 | XP 001373637.2 |
| Ornithorhynchus Anatinus | IFN5 | NP 001229647.1 |
| | IFNB | NP 001229650.1 |
| Gallus Gallus | IFNA3 | NP 990758.1 |
| Anas Platyrhynchos | IFN | CAA59235.1 |
| Alligator sinensis | IFNA2 | XP 025072365.1 |
| Mixophyes flaeyi | IFNE | XP 075032511.1 |
| Danio rerio | IFNP1 | NP 997523.3 |
| Tetraodon nigroviridis | IFN | CAD67762.1 |
