## Supplementary Table 4 for "Evolutionary Analysis of Interferon Epsilon Reveals Eutherian Origin, Pseudogenisation and Divergent Promoter Region Structure across Phylogeny"

| Species | Sequence Name | E-Value<br>(Full Sequence) | E-Value<br>(Best 1 Domain) |
|---|---|---|---|
| Short Tailed Opossum<br>[mMonDom1.pri] | IFNA16 | 1.60E-55 | 1.80E-55 |
| | IFNA16 | 8.00E-53 | 8.60E-53 |
| | IFNT2-Like | 1.50E-52 | 1.60E-52 |
| | IFNA2 | 1.10E-51 | 1.20E-51 |
| | IFNA16 | 4.20E-49 | 4.60E-49 |
| | IFNT2 | 6.10E-47 | 6.60E-47 |
| | IFNT2-Like | 1.30E-46 | 1.50E-56 |
| | IFNB | 1.50E-44 | 1.60E-44 |
| Tasmanian Devil<br>[mSarHar1.11] | IFNT2-Like | 1.10E-54 | 1.10E-54 |
| | IFNT-Like | 7.70E-53 | 9.10E-53 |
| | IFNW1-Like | 4.30E-49 | 5.10E-49 |
| | IFNW1-like | 4.30E-49 | 5.10E-49 |
| | IFNT2-Like | 5.10E-47 | 5.60E-47 |
| | IFNB | 1.20E-40 | 1.30E-40 |
| Koala [mPhaCin1.pri] | IFNT2-Like | 1.70E-53 | 2.00E-53 |
| | IFNT2-Like | 9.70E-53 | 1.10E-52 |
| | IFNA2-Like | 1.20E-52 | 1.30E-52 |
| | IFNT2-Like | 1.30E-52 | 1.40E-52 |
| | IFNT2-Like | 3.20E-52 | 3.50E-52 |
| | IFNT2-Like | 3.20E-52 | 3.50E-52 |
| | IFNT2-Like | 3.20E-52 | 3.50E-52 |
| | IFNT2-Like | 3.90E-52 | 4.30E-52 |
| | IFNT2-Like | 1.50E-51 | 1.60E-51 |
| | IFNT2-Like | 2.00E-50 | 2.10E-50 |
| | IFNB-Like | 4.50E-50 | 4.90E-50 |
| | IFNB-Like | 4.50E-50 | 4.90E-50 |
| | IFNT2-Like | 1.00E-49 | 1.20E-49 |
| | IFNB-Like | 1.80E-49 | 1.90E-49 |
| | IFNB-Like | 2.20E-49 | 2.40E-49 |
| | IFNW1-like | 7.40E-49 | 8.10E-49 |
| | IFNW1-like | 1.20E-48 | 1.30E-48 |
| | IFNB-Like | 1.10E-47 | 1.20E-47 |
| | IFNK | 5.90E-31 | 7.20E-31 |
| Duck-Billed Platypus<br>[mOrnAna1.pri.v4] | Type I IFN1 | 9.90E-53 | 1.10E-52 |
| | Type I IFN3 | 1.10E-52 | 1.20E-52 |
| | IFNT2-Like | 1.60E-52 | 1.70E-52 |
| | **IFNK** | 5.70E-52 | 6.10E-52 |
| | **IFNE-Like** | 5.70E-52 | 6.10E-52 |
| | Type I IFN4 Precursor | 2.60E-50 | 2.80E-50 |
| | IFNB | 2.90E-44 | 3.30E-44 |
| | Type I IFN5 Precursor | 1.30E-43 | 1.50E-43 |
| | IFNA12-Like | 1.40E-15 | 3.10E-15 |
| Short-Nosed Echidna<br>[mTacAcu1.pri] | IFNA13-Like | 6.50E-54 | 6.90E-54 |
| | IFNA13-Like | 6.50E-54 | 6.90E-54 |
| | IFN2-Like | 2.90E-49 | 3.40E-49 |

| | | | |
|---|---|---|---|
| [illegible] | IFNA2-Like | 2.90E-49 | 3.40E-49 |
| | IFNB | 1.10E-40 | 1.20E-40 |
| Bare-Nosed Wombat<br>[GCF_900497805.2] | IFNA2-Like | 6.00E-54 | 6.40E-54 |
| | IFNT2-Like | 7.60E-54 | 8.10E-55 |
| | IFNT2-Like | 2.10E-53 | 2.30E-53 |
| | IFNT2-Like | 8.30E-53 | 9.20E-53 |
| | IFNT2-Like | 8.10E-52 | 8.80E-52 |
| | IFNT2-Like | 9.40E-52 | 1.00E-51 |
| | IFNT2-Like | 3.20E-51 | 3.50E-51 |
| | IFNB | 4.40E-51 | 4.90E-51 |
| | IFNA16-Like | 9.20E-51 | 9.90E-51 |
| | IFNA16-Like | 4.10E-50 | 4.60E-50 |
| | IFNT2-Like | 9.50E-50 | 1.00E-49 |
| | IFNA16-Like | 1.00E-49 | 1.10E-49 |
| | IFNA1-Like | 2.70E-46 | 2.90E-46 |
| | IFNT2-Like | 6.30E-44 | 6.80E-44 |
| | IFNK | 7.20E-30 | 8.60E-30 |

| Protein Sequence |
| --- |
| XP_001373501.1 |
| XP_001373487.2 |
| XP_001373586.2 |
| XP_001373637.2 |
| XP_001373622.1 |
| XP_001373523.2 |
| XP_001373547.2 |
| XP_001373462.2 |
| XP_003761437.1 |
| XP_003761438.1 |
| XP_031805148.1 |
| XP_031805154.1 |
| XP_003763316.1 |
| XP_003761436.1 |
| XP_020829630.1 |
| XP_020829669.1 |
| XP_020832363.1 |
| XP_020832361.1 |
| XP_020829667.1 |
| XP_020829671.1 |
| XP_020829672.1 |
| XP_020829668.1 |
| XP_020829670.1 |
| XP_020832362.1 |
| XP_020829610.1 |
| XP_020829613.1 |
| XP_020832347.1 |
| XP_020829611.1 |
| XP_020829612.1 |
| XP_020829638.1 |
| XP_020829666.1 |
| XP_020829614.1 |
| XP_020828678.1 |
| NP_001229638.1 |
| NP_001229639.1 |
| XP_028910681.1 |
| NP_001229636.1 |
| XP_028910771.1 |
| NP_001229640.1 |
| NP_001229650.1 |
| NP_001229647.1 |
| XP_039767422.1 |
| XP_038625361.1 |
| XP_038626022.1 |
| XP_038625309.1 |

XP_038626042.1
XP_038626513.1
XP_027695399.1
XP_027695457.1
XP_027695428.1
XP_027725034.1
XP_027717025.1
XP_027712808.1
XP_027725035.1
XP_027714791.1
XP_027695477.1
XP_027712809.1
XP_027725023.1
XP_027725030.1
XP_027714918.1
XP_027724984.1
XP_027695547.1
