## Supplementary Table 5 for "Evolutionary Analysis of Interferon Epsilon Reveals Eutherian Origin, Pseudogenisation and Divergent Promoter Region Structure across Phylogeny"

| **Tree** | **logL** | **deltaL** | **bp-RELL** | **pKH** | **pSH** |
| --- | --- | --- | --- | --- | --- |
| Unconstrained | -9356.245773 | 0 | 0.69 | 0.693 | 1 |
| IFNE + IFNA | -9594.178681 | 237.93 | 0 | 0 | 0 |
| IFNE + IFNB | -9449.457867 | 93.212 | 0 | 0 | 0.0008 |
| IFNE + IFNK | -9360.559289 | 4.3135 | 0.307 | 0.307 | 0.754 |
| IFNE + IFNW | -9389.01148 | 32.766 | 0.0028 | 0.0073 | 0.186 |

| **c-ELW** | **p-AU** | **Rejection Status** |
| --- | --- | --- |
| 0.686 | 1 | N/A |
| 1.10E-61 | 4.72E-50 | Rejected |
| 1.07E-10 | 5.25E-06 | Rejected |
| 0.311 | 0.307 | Not Rejected |
| 0.00316 | 0.0053 | Rejected |
