## Supplementary Table 6 for "Evolutionary Analysis of Interferon Epsilon Reveals Eutherian Origin, Pseudogenisation and Divergent Promoter Region Structure across Phylogeny"

| Sample count | species_name | assembly | theria_label |
|---|---|---|---|
| 1 | Acinonyx jubatus | aciJub2 | Eutheria |
| 2 | Acinonyx jubatus | aciJub3 | Eutheria |
| 3 | Acomys cahirinus | acoCah1 | Eutheria |
| 4 | Acomys cahirinus | acoCah2 | Eutheria |
| 5 | Acomys dimidiatus | acoDim1 | Eutheria |
| 6 | Acomys kempi | acoKem1 | Eutheria |
| 7 | Acomys minous | acoMin1 | Eutheria |
| 8 | Acomys percivali | acoPer1 | Eutheria |
| 9 | Acomys russatus | acoRus1 | Eutheria |
| 10 | Addax nasomaculatus | addNas1 | Eutheria |
| 11 | Aepyceros melampus | aepMel1 | Eutheria |
| 12 | Ailuropoda melanoleuca | ailMel2 | Eutheria |
| 13 | Ailuropoda melanoleuca | ailMel3 | Eutheria |
| 14 | Ailurus fulgens | ailFul2 | Eutheria |
| 15 | Alces alces | alcAlc1 | Eutheria |
| 16 | Alexandromys fortis | aleFor1 | Eutheria |
| 17 | Alexandromys fortis | micFor1 | Eutheria |
| 18 | Alexandromys oeconomus | micOec1 | Eutheria |
| 19 | Alexandromys oeconomus | aleOec1 | Eutheria |
| 20 | Allenopithecus nigroviridis | allNig1 | Eutheria |
| 21 | Alouatta caraya | aloCara1 | Eutheria |
| 22 | Alouatta palliata | aloPal1 | Eutheria |
| 23 | Amblysomus hottentotus | ambHott1A | Eutheria |
| 24 | Ammotragus lervia | ammLer1 | Eutheria |
| 25 | Anoura caudifer | anoCau1 | Eutheria |
| 26 | Antidorcas marsupialis | antMar1 | Eutheria |
| 27 | Antilocapra americana | antAme1 | Eutheria |
| 28 | Antrozous pallidus | antPal2 | Eutheria |
| 29 | Aonyx cinereus | aonCin1 | Eutheria |
| 30 | Aotus nancymaae | aotNan1 | Eutheria |
| 31 | Aplodontia rufa | aplRuf1 | Eutheria |
| 32 | Apodemus agrarius | apoAgr1 | Eutheria |
| 33 | Apodemus speciosus | apoSpe1 | Eutheria |
| 34 | Apodemus sylvaticus | apoSyl2 | Eutheria |
| 35 | Arctocephalus australis | arcAus1 | Eutheria |
| 36 | Arctocephalus gazella | arcGaz2 | Eutheria |
| 37 | Arctocephalus gazella | arcGaze3A | Eutheria |
| 38 | Arctocephalus townsendi | arcTow1 | Eutheria |
| 39 | Artibeus jamaicensis | artJam2 | Eutheria |
| 40 | Artibeus jamaicensis | artJam3 | Eutheria |
| 41 | Artibeus lituratus | artLit1A | Eutheria |
| 42 | Artibeus lituratus | artLit1B | Eutheria |
| 43 | Artibeus lituratus | artLitu2A | Eutheria |
| 44 | Artibeus lituratus | artLitu2B | Eutheria |
| 45 | Arvicanthis niloticus | arvNil1 | Eutheria |
| 46 | Arvicanthis niloticus | arvNilo2 | Eutheria |
| 47 | Arvicola amphibius | arvAmp1 | Eutheria |

| | | | |
|---|---|---|---|
| 48 | Aselliscus stoliczkanus | aseSto2 | Eutheria |
| 49 | Aselliscus stoliczkanus | aseSto4 | Eutheria |
| 50 | Ateles belzebuth | ateBel1 | Eutheria |
| 51 | Ateles chamek | ateCha1 | Eutheria |
| 52 | Ateles fusciceps | ateFus1 | Eutheria |
| 53 | Ateles geoffroyi | ateGeo1 | Eutheria |
| 54 | Ateles geoffroyi | ateGeo2 | Eutheria |
| 55 | Ateles hybridus | ateHyb1 | Eutheria |
| 56 | Ateles marginatus | ateMar1 | Eutheria |
| 57 | Ateles paniscus | atePan1 | Eutheria |
| 58 | Axis porcinus | axiPorc2A | Eutheria |
| 59 | Axis porcinus | axiPor1 | Eutheria |
| 60 | Babyrousa celebensis | babCel1 | Eutheria |
| 61 | Balaena mysticetus | balMys1 | Eutheria |
| 62 | Balaenoptera acutorostrata | balAcu2 | Eutheria |
| 63 | Balaenoptera bonaerensis | balBon1 | Eutheria |
| 64 | Balaenoptera borealis | balBor1 | Eutheria |
| 65 | Balaenoptera borealis | balBore1A | Eutheria |
| 66 | Balaenoptera edeni | balEde1 | Eutheria |
| 67 | Balaenoptera edeni | balEden2 | Eutheria |
| 68 | Balaenoptera musculus | balMus2 | Eutheria |
| 69 | Balaenoptera physalus | balPhy2 | Eutheria |
| 70 | Balaenoptera physalus | balPhy3 | Eutheria |
| 71 | Balaenoptera physalus | balPhy4 | Eutheria |
| 72 | Balaenoptera physalus | balPhys5A | Eutheria |
| 73 | Balaenoptera ricei | balRic1 | Eutheria |
| 74 | Balaenoptera ricei | balRic2 | Eutheria |
| 75 | Bassariscus astutus | basAst1 | Eutheria |
| 76 | Bassariscus sumichrasti | basSum1 | Eutheria |
| 77 | Bathyergus suillus | batSui1 | Eutheria |
| 78 | Beatragus hunteri | beaHun1 | Eutheria |
| 79 | Bison bison bison | bisBisBis2 | Eutheria |
| 80 | Bison bonasus | bisBon1 | Eutheria |
| 81 | Blarina brevicauda | blaBrev1 | Eutheria |
| 82 | Bos frontalis | bosFro1 | Eutheria |
| 83 | Bos grunniens | bosGru1 | Eutheria |
| 84 | Bos grunniens | bosGrun2 | Eutheria |
| 85 | Bos indicus | bosIndi3 | Eutheria |
| 86 | Bos indicus | bosInd2 | Eutheria |
| 87 | Bos javanicus | bosJav1 | Eutheria |
| 88 | Bos mutus | bosMut2 | Eutheria |
| 89 | Bos taurus | bosTau10 | Eutheria |
| 90 | Bos taurus | bosTau9 | Eutheria |
| 91 | Brachyteles arachnoides | braAra1 | Eutheria |
| 92 | Brachyteles hypoxanthus | braHypo1 | Eutheria |
| 93 | Bradypus torquatus | braTor4 | Eutheria |
| 94 | Bramus lutescens | ellLut1 | Eutheria |
| 95 | Bubalus bubalis | bubBub2 | Eutheria |

| | | | |
|---|---|---|---|
| 96 | Bubalus depressicornis | bubDep1 | Eutheria |
| 97 | Bubalus kerabau | bubKer1 | Eutheria |
| 98 | Budorcas taxicolor | budTax1 | Eutheria |
| 99 | Cacajao ayresi | cacAyr1 | Eutheria |
| 100 | Cacajao calvus | cacCal1 | Eutheria |
| 101 | Cacajao hosomi | cacHos1 | Eutheria |
| 102 | Cacajao melanocephalus | cacMel1 | Eutheria |
| 103 | Callimico goeldii | calGoe1 | Eutheria |
| 104 | Callithrix jacchus | calJac4 | Eutheria |
| 105 | Callithrix jacchus | calJac5 | Eutheria |
| 106 | Callithrix jacchus | calJacc6 | Eutheria |
| 107 | Callorhinus ursinus | calUrs1 | Eutheria |
| 108 | Callospermophilus lateralis | calLat1A | Eutheria |
| 109 | Callospermophilus lateralis | calLat1B | Eutheria |
| 110 | Camelus bactrianus | camBac1 | Eutheria |
| 111 | Camelus dromedarius | camDro2 | Eutheria |
| 112 | Camelus dromedarius | camDro3A | Eutheria |
| 113 | Camelus ferus | camFer3 | Eutheria |
| 114 | Canis aureus | canAure1 | Eutheria |
| 115 | Canis latrans | canLat1 | Eutheria |
| 116 | Canis lupus | canLup8 | Eutheria |
| 117 | Canis lupus baileyi | canLupBai8A | Eutheria |
| 118 | Canis lupus dingo | canLupDin2 | Eutheria |
| 119 | Canis lupus familiaris | canFam4 | Eutheria |
| 120 | Canis lupus familiaris | canFam5 | Eutheria |
| 121 | Canis lupus familiaris | canFam3 | Eutheria |
| 122 | Canis lupus familiaris | canFam6 | Eutheria |
| 123 | Canis lupus familiaris | canLupFam7 | Eutheria |
| 124 | Caperea marginata | capMar3 | Eutheria |
| 125 | Capra aegagrus | capAeg1 | Eutheria |
| 126 | Capra hircus | capHir2 | Eutheria |
| 127 | Capra hircus | capHirc3 | Eutheria |
| 1 | Capra ibex | capIbe1 | Eutheria |
| 2 | Capra ibex | capIbex2 | Eutheria |
| 3 | Capra nubiana | capNubi1A | Eutheria |
| 4 | Capra sibirica | capSib1 | Eutheria |
| 5 | Capreolus capreolus | capCap1 | Eutheria |
| 6 | Capreolus pygargus | capPyg1 | Eutheria |
| 7 | Capricornis sumatraensis | capSum1 | Eutheria |
| 8 | Caracal caracal | carCaa1 | Eutheria |
| 9 | Carlito syrichta | tarSyr2 | Eutheria |
| 10 | Carollia perspicillata | carPer2 | Eutheria |
| 11 | Carollia perspicillata | carPer3 | Eutheria |
| 12 | Castor canadensis | casCan3 | Eutheria |
| 13 | Castor canadensis | casCana4A | Eutheria |
| 14 | Castor canadensis | casCana5 | Eutheria |
| 15 | Castor fiber | casFibe1 | Eutheria |
| 16 | Catagonus wagneri | catWag1 | Eutheria |

| | | | |
|---:|---|---|---|
| 17 | Cavia aperea | cavApe1 | Eutheria |
| 18 | Cavia porcellus | cavPor4 | Eutheria |
| 19 | Cavia tschudii | cavTsc1 | Eutheria |
| 20 | Cebuella pygmaea | calPym1 | Eutheria |
| 21 | Cebus albifrons | cebAlb2 | Eutheria |
| 22 | Cebus imitator | cebCap1 | Eutheria |
| 23 | Cephalopachus bancanus | cepBan1 | Eutheria |
| 24 | Cephalophula zebra | cepZebr1A | Eutheria |
| 25 | Cephalophus harveyi | cepHar1 | Eutheria |
| 26 | Cephalorhynchus commerso[illegible] | cepCom1 | Eutheria |
| 27 | Ceratotherium simum cottoni | cerSimCot2 | Eutheria |
| 28 | Ceratotherium simum simum | cerSimuSim3 | Eutheria |
| 29 | Cercocebus atys | cerAty1 | Eutheria |
| 30 | Cercopithecus albogularis | cerAlb1 | Eutheria |
| 31 | Cercopithecus mitis | cerMit1 | Eutheria |
| 32 | Cercopithecus mona | cerMon1 | Eutheria |
| 33 | Cercopithecus neglectus | cerNeg1 | Eutheria |
| 34 | Cercopithecus neglectus | cerNegl2 | Eutheria |
| 35 | Cervus albirostris | przAlb1 | Eutheria |
| 36 | Cervus albirostris | przAlb2 | Eutheria |
| 37 | Cervus canadensis | cerCan1 | Eutheria |
| 38 | Cervus elaphus | cerEla2 | Eutheria |
| 39 | Cervus elaphus hippelaphus | cerElapHip3 | Eutheria |
| 40 | Cervus hanglu yarkandensis | cerHanYar1 | Eutheria |
| 41 | Cervus nippon | cerNip1 | Eutheria |
| 42 | Cheirogaleus medius | cheMed1 | Eutheria |
| 43 | Cheracebus lucifer | cheLuc1 | Eutheria |
| 44 | Cheracebus lugens | cheLug1 | Eutheria |
| 45 | Cheracebus regulus | cheReg1 | Eutheria |
| 46 | Cheracebus torquatus | cheTor1 | Eutheria |
| 47 | Chinchilla lanigera | chiLan1 | Eutheria |
| 48 | Chionomys nivalis | chiNiv1 | Eutheria |
| 49 | Chiropotes israelita | chiIsr1 | Eutheria |
| 50 | Chiropotes sagulatus | chiSag1 | Eutheria |
| 51 | Chlorocebus aethiops | chlAet1 | Eutheria |
| 52 | Chlorocebus sabaeus | chlSaba4A | Eutheria |
| 53 | Choloepus didactylus | choDid2 | Eutheria |
| 54 | Choloepus hoffmanni | choHof3 | Eutheria |
| 55 | Chrysochloris asiatica | chrAsi1 | Eutheria |
| 56 | Chrysocyon brachyurus | chrBra1 | Eutheria |
| 57 | Clethrionomys rutilus | cleRut1 | Eutheria |
| 58 | Cnephaeus nilssonii | eptNil3 | Eutheria |
| 59 | Coendou prehensilis | coePre1 | Eutheria |
| 60 | Colobus angolensis palliatus | colAng1 | Eutheria |
| 61 | Colobus guereza | colGue1 | Eutheria |
| 62 | Colobus guereza | colGuer2 | Eutheria |
| 63 | Condylura cristata | conCri1 | Eutheria |
| 64 | Connochaetes taurinus | conTau2 | Eutheria |

| | | | |
|---|---|---|---|
| 65 | Corynorhinus rafinesquii | corRaf1 | Eutheria |
| 66 | Corynorhinus townsendii | corTow1A | Eutheria |
| 67 | Corynorhinus townsendii | corTow1B | Eutheria |
| 68 | Craseonycteris thonglongyai | craTho1 | Eutheria |
| 69 | Cricetomys ansorgei | criAns1 | Eutheria |
| 70 | Cricetomys gambianus | criGam1 | Eutheria |
| 71 | Cricetulus griseus | criGri3 | Eutheria |
| 72 | Cricetus cricetus | criCri1 | Eutheria |
| 73 | Crocidura gueldenstaedtii | croGuel1 | Eutheria |
| 74 | Crocidura zimmermanni | croZim1 | Eutheria |
| 75 | Crocuta crocuta | croCro2 | Eutheria |
| 76 | Cryptoprocta ferox | cryFer2 | Eutheria |
| 155 | Ctenomys sociabilis | cteSoc1 | Eutheria |
| 156 | Cynocephalus volans | cynVol1 | Eutheria |
| 157 | Cynomys gunnisoni | cynGun1 | Eutheria |
| 158 | Cynomys ludovicianus | cynLudo1 | Eutheria |
| 159 | Cynopterus brachyotis | cynBra1 | Eutheria |
| 160 | Cynopterus sphinx | cynSph1 | Eutheria |
| 161 | Dama dama | damDam1 | Eutheria |
| 162 | Dama dama | damDama2 | Eutheria |
| 163 | Damaliscus lunatus | damLun1 | Eutheria |
| 164 | Dasyprocta punctata | dasPun1 | Eutheria |
| 165 | Dasypus novemcinctus | dasNov4 | Eutheria |
| 166 | Dasypus novemcinctus | dasNove5A | Eutheria |
| 167 | Daubentonia madagascariens[illegible] | dauMad1 | Eutheria |
| 168 | Daubentonia madagascariens[illegible] | dauMad2 | Eutheria |
| 169 | Delphinapterus leucas | delLeu2 | Eutheria |
| 170 | Delphinapterus leucas | delLeu4 | Eutheria |
| 171 | Dermanura phaeotis | derPhae1A | Eutheria |
| 172 | Dermanura phaeotis | derPhae1B | Eutheria |
| 173 | Desmana moschata | desMos1 | Eutheria |
| 174 | Desmodus rotundus | desRot15A | Eutheria |
| 175 | Desmodus rotundus | desRot15B | Eutheria |
| 176 | Dicerorhinus sumatrensis har[illegible] | dicSumHar2 | Eutheria |
| 177 | Dicerorhinus sumatrensis su[illegible] | dicSum1 | Eutheria |
| 178 | Diceros bicornis minor | dicBicMin2 | Eutheria |
| 179 | Dicrostonyx torquatus | dicTor1 | Eutheria |
| 180 | Dipodomys merriami | dipMer1 | Eutheria |
| 181 | Dipodomys ordii | dipOrd2 | Eutheria |
| 182 | Dipodomys spectabilis | dipSpe1 | Eutheria |
| 183 | Dipodomys stephensi | dipSte1 | Eutheria |
| 184 | Dipus sagitta | dipSag1 | Eutheria |
| 185 | Dolichotis patagonum | dolPat1 | Eutheria |
| 186 | Doryrhina cyclops | hipCyc2 | Eutheria |
| 187 | Dugong dugon | dugDug1 | Eutheria |
| 188 | Dugong dugon | dugDugo3A | Eutheria |
| 189 | Dugong dugon | dugDug2 | Eutheria |
| 190 | Echinops telfairi | echTel2 | Eutheria |

| | | | |
|---|---|---|---|
| 191 | Eidolon dupreanum | eidDup1 | Eutheria |
| 192 | Eidolon helvum | eidHel2 | Eutheria |
| 193 | Eira barbara | eirBar1 | Eutheria |
| 194 | Elaphurus davidianus | elaDav1 | Eutheria |
| 195 | Elephas maximus indicus | eleMax2 | Eutheria |
| 196 | Elephas maximus indicus | eleMaxInd3A | Eutheria |
| 197 | Eliomys quercinus | eliQue1A | Eutheria |
| 198 | Eliomys quercinus | eliQue1B | Eutheria |
| 199 | Ellobius talpinus | ellTal1 | Eutheria |
| 200 | Enhydra lutris kenyoni | enhLutKen1 | Eutheria |
| 201 | Eospalax fontanierii | eosFon1 | Eutheria |
| 202 | Eptesicus fuscus | eptFus3 | Eutheria |
| 203 | Equus asinus | equAsi3 | Eutheria |
| 204 | Equus asinus | equAsin4 | Eutheria |
| 205 | Equus asinus | equAsin5 | Eutheria |
| 206 | Equus asinus asinus | equAsiAsi2 | Eutheria |
| 207 | Equus caballus | equCab3 | Eutheria |
| 208 | Equus caballus | equCaba4 | Eutheria |
| 209 | Equus caballus | equCaba5 | Eutheria |
| 210 | Equus kiang | equKian1 | Eutheria |
| 211 | Equus przewalskii | equPrz1 | Eutheria |
| 212 | Equus przewalskii | equPrze2 | Eutheria |
| 213 | Equus quagga | equQua2 | Eutheria |
| 214 | Equus quagga boehmi | equQuaBoe1 | Eutheria |
| 215 | Equus quagga quagga | equQua1 | Eutheria |
| 216 | Equus zebra | equZeb1 | Eutheria |
| 217 | Erethizon dorsatum | ereDor3 | Eutheria |
| 218 | Erignathus barbatus | eriBar1 | Eutheria |
| 219 | Erinaceus europaeus | eriEur3 | Eutheria |
| 220 | Erythrocebus patas | eryPat3 | Eutheria |
| 221 | Eschrichtius robustus | escRob3 | Eutheria |
| 222 | Eubalaena australis | eubAus1 | Eutheria |
| 223 | Eubalaena glacialis | eubGla2 | Eutheria |
| 224 | Eubalaena japonica | eubJap1 | Eutheria |
| 225 | Eudorcas thomsonii | eudTho1 | Eutheria |
| 226 | Eumetopias jubatus | eumJub1 | Eutheria |
| 227 | Eumetopias jubatus | eumJuba2 | Eutheria |
| 228 | Felis catus | felCat9 | Eutheria |
| 229 | Felis catus | felCatu10 | Eutheria |
| 230 | Felis chaus | felCha1 | Eutheria |
| 231 | Felis nigripes | felNig2 | Eutheria |
| 232 | Fukomys anselli | fukAnse1 | Eutheria |
| 233 | Fukomys damarensis | fukDam2 | Eutheria |
| 234 | Galago moholi | galMoh1 | Eutheria |
| 235 | Galago senegalensis | galSen1 | Eutheria |
| 236 | Galemys pyrenaicus | galPyr1 | Eutheria |
| 237 | Galeopterus variegatus | galVar2 | Eutheria |
| 238 | Giraffa camelopardalis | girCam2 | Eutheria |

| | | | |
|---|---|---|---|
| 239 | Giraffa camelopardalis antiqu | girCamAnt3 | Eutheria |
| 240 | Giraffa camelopardalis rothsc | girCamRot3 | Eutheria |
| 241 | Giraffa tippelskirchi | girTip1 | Eutheria |
| 242 | Giraffa tippelskirchi | girTip2 | Eutheria |
| 243 | Giraffa tippelskirchi | girTipp3 | Eutheria |
| 244 | Glaucomys volans | glaVol1 | Eutheria |
| 245 | Glis glis | gliGli1 | Eutheria |
| 246 | Globicephala melas | gloMel3 | Eutheria |
| 247 | Gorilla beringei | gorBer1 | Eutheria |
| 248 | Gorilla gorilla | gorGor7 | Eutheria |
| 249 | Gorilla gorilla gorilla | gorGor6 | Eutheria |
| 250 | Grammomys surdaster | graSur1 | Eutheria |
| 251 | Grampus griseus | graGri1 | Eutheria |
| 252 | Grampus griseus | graGris2A | Eutheria |
| 253 | Graphiurus murinus | graMur1 | Eutheria |
| 254 | Gulo gulo luscus | gulGulLus2 | Eutheria |
| 255 | Halichoerus grypus | halGry1 | Eutheria |
| 256 | Halichoerus grypus | halGry2 | Eutheria |
| 257 | Halichoerus grypus | halGryp3A | Eutheria |
| 258 | Helarctos malayanus | helMal1 | Eutheria |
| 259 | Helogale parvula | helPar1 | Eutheria |
| 260 | Herpailurus yagouaroundi | pumYag1 | Eutheria |
| 261 | Heterocephalus glaber | hetGla2 | Eutheria |
| 262 | Heterocephalus glaber | hetGla3 | Eutheria |
| 263 | Heterocephalus glaber | hetGla5 | Eutheria |
| 264 | Heterohyrax brucei | hetBru2 | Eutheria |
| 287 | Hippopotamus amphibius | hipAmp3 | Eutheria |
| 288 | Hippopotamus amphibius | hipAmp4 | Eutheria |
| 289 | Hippopotamus amphibius kib | hipAmphKib5A | Eutheria |
| 290 | Hipposideros armiger | hipArm1 | Eutheria |
| 291 | Hipposideros galeritus | hipGal1 | Eutheria |
| 292 | Hipposideros larvatus | hipLar2 | Eutheria |
| 293 | Hipposideros larvatus | hipLar3 | Eutheria |
| 294 | Hipposideros pendleburyi | hipPen1 | Eutheria |
| 295 | Hippotragus equinus | hipEqu1 | Eutheria |
| 296 | Hippotragus niger niger | hipNigNig2 | Eutheria |
| 297 | Holochilus nanus | holNanu1 | Eutheria |
| 298 | Homo sapiens | hg38 | Eutheria |
| 299 | Hoolock leuconedys | hooLeu1 | Eutheria |
| 300 | Hyaena hyaena | hyaHya1 | Eutheria |
| 301 | Hydrochoerus hydrochaeris | hydHyd1 | Eutheria |
| 302 | Hydrochoerus hydrochaeris | hydHyd2 | Eutheria |
| 303 | Hydrodamalis gigas | hydGig1 | Eutheria |
| 304 | Hydromys chrysogaster | hydChr1 | Eutheria |
| 305 | Hydropotes inermis | hydIne1 | Eutheria |
| 306 | Hydrurga leptonyx | hydLept1 | Eutheria |
| 307 | Hylobates agilis | hylAgi1 | Eutheria |
| 308 | Hylobates moloch | hylMol2 | Eutheria |

| | | | |
|---|---|---|---|
| 309 | Hylobates pileatus | hylPil1 | Eutheria |
| 310 | Hyperoodon ampullatus | hypAmp2 | Eutheria |
| 311 | Hystrix brachyura | hysBra1 | Eutheria |
| 312 | Hystrix cristata | hysCri1 | Eutheria |
| 313 | Ia io | iaxIox1 | Eutheria |
| 314 | Ia io | iaxIox2A | Eutheria |
| 315 | Ictidomys tridecemlineatus | ictTri2 | Eutheria |
| 316 | Ictidomys tridecemlineatus | ictTrid4A | Eutheria |
| 317 | Ictidomys tridecemlineatus | ictTrid4B | Eutheria |
| 318 | Indri indri | indInd1 | Eutheria |
| 319 | Inia geoffrensis | iniGeo2A | Eutheria |
| 320 | Inia geoffrensis | iniGeo2B | Eutheria |
| 321 | Jaculus jaculus | jacJac2 | Eutheria |
| 322 | Kobus ellipsiprymnus | kobEll1 | Eutheria |
| 323 | Kobus leche leche | kobLecLec1 | Eutheria |
| 324 | Kogia breviceps | kogBre3 | Eutheria |
| 325 | Kogia sima | kogSim1 | Eutheria |
| 326 | Lagenorhynchus albirostris | lagAlb1 | Eutheria |
| 327 | Lagostomus maximus | lagMax1 | Eutheria |
| 328 | Lagothrix lagotricha | lagLag1 | Eutheria |
| 329 | Lama glama | lamGla1 | Eutheria |
| 330 | Lama glama chaku | lamGlaCha1 | Eutheria |
| 331 | Lama guanicoe cacsilensis | lamGuaCac1 | Eutheria |
| 332 | Lasiopodomys brandtii | lasBran1 | Eutheria |
| 333 | Lasiopodomys mandarinus | lasMand1 | Eutheria |
| 334 | Lasiurus borealis | lasBor1 | Eutheria |
| 335 | Lasiurus cinereus | aeoCin1 | Eutheria |
| 336 | Lemmus lemmus | lemLemm1 | Eutheria |
| 337 | Leontopithecus chrysomelas | leoChr1 | Eutheria |
| 338 | Leontopithecus rosalia | leoRos1 | Eutheria |
| 339 | Leontopithecus rosalia | leoRosa2A | Eutheria |
| 340 | Leopardus tigrinus | leoTig1 | Eutheria |
| 341 | Leptailurus serval | lepServ1 | Eutheria |
| 342 | Leptonychotes weddellii | lepWed2 | Eutheria |
| 343 | Leptonycteris yerbabuenae | lepYer1 | Eutheria |
| 344 | Lepus americanus | lepAme1 | Eutheria |
| 345 | Lepus townsendii | lepTow1 | Eutheria |
| 346 | Leucopleurus acutus | lagAcu2A | Eutheria |
| 347 | Leucopleurus acutus | lagAcu1 | Eutheria |
| 348 | Leucopleurus acutus | lagAcu2B | Eutheria |
| 349 | Lipotes vexillifer | lipVex1 | Eutheria |
| 350 | Litocranius walleri | litWal2 | Eutheria |
| 351 | Lontra canadensis | lonCan1 | Eutheria |
| 352 | Lophiomys imhausi | lopImh1 | Eutheria |
| 353 | Lophocebus aterrimus | lopAte1 | Eutheria |
| 354 | Lophostoma evote | lopEvot1A | Eutheria |
| 355 | Lophostoma evote | lopEvot1B | Eutheria |
| 356 | Loris tardigradus | lorTar1 | Eutheria |

| | | | |
|---|---|---|---|
| 357 | Loxodonta africana | loxAfr5A | Eutheria |
| 358 | Loxodonta africana | loxAfr5B | Eutheria |
| 359 | Lutra lutra | lutLut1 | Eutheria |
| 360 | Lycaon pictus | lycPic3 | Eutheria |
| 361 | Lycaon pictus | lycPict4A | Eutheria |
| 362 | Lycaon pictus | lycPict4B | Eutheria |
| 363 | Lynx canadensis | lynCan1 | Eutheria |
| 364 | Lynx canadensis | lynCana2 | Eutheria |
| 365 | Lynx pardinus | lynPar1 | Eutheria |
| 366 | Lynx rufus | lynRuf1 | Eutheria |
| 367 | Macaca arctoides | macArc1 | Eutheria |
| 368 | Macaca assamensis | macAss1 | Eutheria |
| 369 | Macaca cyclopis | macCyc1 | Eutheria |
| 370 | Macaca fascicularis | macFas7 | Eutheria |
| 371 | Macaca fascicularis | macFas8 | Eutheria |
| 372 | Macaca fuscata | macFus1 | Eutheria |
| 373 | Macaca mulatta | macMula11 | Eutheria |
| 374 | Macaca mulatta | rheMac10 | Eutheria |
| 375 | Macaca nemestrina | macNem1 | Eutheria |
| 376 | Macaca nemestrina | macNeme2A | Eutheria |
| 377 | Macaca nigra | macNir1 | Eutheria |
| 378 | Macaca silenus | macSil1 | Eutheria |
| 379 | Macaca thibetana thibetana | macThiThi1 | Eutheria |
| 380 | Macroglossus sobrinus | macSob1 | Eutheria |
| 381 | Madoqua kirkii | madKir1 | Eutheria |
| 382 | Mandrillus leucophaeus | manLeu2 | Eutheria |
| 383 | Mandrillus sphinx | manSph2 | Eutheria |
| 384 | Mandrillus sphinx | manSph3 | Eutheria |
| 385 | Manis javanica | manJav3 | Eutheria |
| 386 | Manis javanica | manJava4 | Eutheria |
| 387 | Manis pentadactyla | manPen4 | Eutheria |
| 388 | Marmota flaviventris | marFla1 | Eutheria |
| 389 | Marmota flaviventris | marFlav2A | Eutheria |
| 390 | Marmota flaviventris | marFlav2B | Eutheria |
| 391 | Marmota himalayana | marHima2 | Eutheria |
| 392 | Marmota marmota marmota | marMar1 | Eutheria |
| 393 | Marmota monax | marMon3 | Eutheria |
| 394 | Marmota vancouverensis | marVan1 | Eutheria |
| 395 | Marmota vancouverensis | marVanc2 | Eutheria |
| 396 | Martes flavigula | marFlav2 | Eutheria |
| 397 | Martes flavigula | marFlv1 | Eutheria |
| 398 | Martes foina | marFoi1 | Eutheria |
| 399 | Martes foina | marFoin2 | Eutheria |
| 400 | Martes martes | marMart2 | Eutheria |
| 401 | Martes martes | marMat1 | Eutheria |
| 402 | Martes zibellina | marZib1 | Eutheria |
| 403 | Mastacomys fuscus | masFus1 | Eutheria |
| 404 | Mastomys coucha | masCou1 | Eutheria |

| | | | |
|---|---|---|---|
| 405 | Megaderma spasma | megSpa1 | Eutheria |
| 406 | Megaptera novaeangliae | megNov2 | Eutheria |
| 407 | Megaptera novaeangliae | megNova3 | Eutheria |
| 408 | Meles meles | meeMel1 | Eutheria |
| 409 | Mellivora capensis | melCap1 | Eutheria |
| 410 | Mephitis mephitis | mepMeph1 | Eutheria |
| 411 | Meriones psammophilus | merPsa1 | Eutheria |
| 412 | Meriones unguiculatus | merUng2 | Eutheria |
| 413 | Mesocricetus auratus | mesAur3 | Eutheria |
| 414 | Mesocricetus auratus | mesAura4 | Eutheria |
| 415 | Mesoplodon bidens | mesBid1 | Eutheria |
| 416 | Mesoplodon bidens | mesBid2A | Eutheria |
| 417 | Mesoplodon bidens | mesBid2B | Eutheria |
| 418 | Mesoplodon densirostris | mesDen2 | Eutheria |
| 419 | Mesoplodon europaeus | mesEur1 | Eutheria |
| 420 | Mesoplodon mirus | mesMir1A | Eutheria |
| 421 | Mesoplodon mirus | mesMir1B | Eutheria |
| 422 | Mesoplodon stejnegeri | mesSte1 | Eutheria |
| 423 | Microcebus griseorufus | micGri1 | Eutheria |
| 424 | Microcebus lehilahytsara | micMit1 | Eutheria |
| 425 | Microcebus murinus | micMur3 | Eutheria |
| 426 | Microcebus murinus | micMuri4A | Eutheria |
| 427 | Microcebus ravelobensis | micRav1 | Eutheria |
| 428 | Microcebus sp. 3 GT-2019 | micSpe31 | Eutheria |
| 429 | Microcebus tavaratra | micTav1 | Eutheria |
| 430 | Micromys minutus | micMin1 | Eutheria |
| 431 | Micronycteris hirsuta | micHir1 | Eutheria |
| 432 | Micronycteris microtis | micMicr1A | Eutheria |
| 433 | Micronycteris microtis | micMicr1B | Eutheria |
| 434 | Microtus agrestis | micAgr2 | Eutheria |
| 435 | Microtus arvalis | micArv1 | Eutheria |
| 436 | Microtus californicus | micCal1A | Eutheria |
| 437 | Microtus californicus | micCal1B | Eutheria |
| 438 | Microtus obscurus | micObs1 | Eutheria |
| 439 | Microtus ochrogaster | micOch1 | Eutheria |
| 440 | Microtus oregoni | micOre1 | Eutheria |
| 441 | Microtus pennsylvanicus | micPen1A | Eutheria |
| 442 | Microtus pennsylvanicus | micPen1B | Eutheria |
| 443 | Microtus richardsoni arvicoloi | micRicArv1 | Eutheria |
| 444 | Miniopterus natalensis | minNat1 | Eutheria |
| 445 | Miniopterus schreibersii | minSch1 | Eutheria |
| 446 | Miniopterus schreibersii | minSch2A | Eutheria |
| 447 | Miniopterus schreibersii | minSch2B | Eutheria |
| 448 | Miniopterus schreibersii | minSchr3A | Eutheria |
| 449 | Miniopterus schreibersii | minSchr3B | Eutheria |
| 450 | Miopithecus talapoin | mioTal1 | Eutheria |
| 451 | Mirounga angustirostris | mirAng2 | Eutheria |
| 452 | Mirounga leonina | mirLeo1 | Eutheria |

| | | | |
|---|---|---|---|
| 453 | Mirza coquereli | mirCoq1 | Eutheria |
| 454 | Mirza zaza | mirZaz1 | Eutheria |
| 455 | Mogera wogura | mogWogu2 | Eutheria |
| 456 | Molossus alvarezi | molAlv2A | Eutheria |
| 457 | Molossus alvarezi | molAlv2B | Eutheria |
| 458 | Molossus molossus | molMol2 | Eutheria |
| 459 | Molossus nigricans | molNig1 | Eutheria |
| 460 | Molossus nigricans | molNig2A | Eutheria |
| 461 | Molossus nigricans | molNig2B | Eutheria |
| 462 | Monachus monachus | monMona1 | Eutheria |
| 463 | Monodon monoceros | monMon1 | Eutheria |
| 464 | Monodon monoceros | monMon2 | Eutheria |
| 465 | Montemys delectorum | praDel1 | Eutheria |
| 466 | Mops condylurus | mopCon1 | Eutheria |
| 467 | Mormoops blainvillei | morBla1 | Eutheria |
| 468 | Moschus berezovskii | mosBer3 | Eutheria |
| 469 | Moschus berezovskii | mosBere4 | Eutheria |
| 470 | Moschus berezovskii | mosBer2 | Eutheria |
| 471 | Moschus chrysogaster | mosChr1 | Eutheria |
| 472 | Moschus moschiferus | mosMos1 | Eutheria |
| 473 | Mungos mungo | munMug1 | Eutheria |
| 474 | Muntiacus crinifrons | munCri2 | Eutheria |
| 475 | Muntiacus gongshanensis | munGon1 | Eutheria |
| 476 | Muntiacus muntjak | munMun1 | Eutheria |
| 477 | Muntiacus reevesi | munRee1 | Eutheria |
| 478 | Muntiacus reevesi | munRee2 | Eutheria |
| 479 | Muntiacus reevesi | munRee3 | Eutheria |
| 480 | Muntiacus vaginalis | munVag1 | Eutheria |
| 481 | Murina feae | murAurFea1 | Eutheria |
| 482 | Mus caroli | musCar1 | Eutheria |
| 483 | Mus minutoides | musMin1 | Eutheria |
| 484 | Mus musculus | mm10 | Eutheria |
| 485 | Mus musculus | musMusc41 | Eutheria |
| 486 | Mus musculus molossinus | musMusMol40 | Eutheria |
| 487 | Mus pahari | musPah1 | Eutheria |
| 488 | Mus spicilegus | musSpi1 | Eutheria |
| 489 | Mus spretus | musSpr2 | Eutheria |
| 490 | Muscardinus avellanarius | musAve1 | Eutheria |
| 491 | Muscardinus avellanarius | musAvel2 | Eutheria |
| 492 | Mustela erminea | musErm1 | Eutheria |
| 493 | Mustela eversmannii | musEve1 | Eutheria |
| 494 | Mustela lutreola | musLut1 | Eutheria |
| 495 | Mustela nigripes | musNig1 | Eutheria |
| 496 | Mustela nivalis | musNiv1 | Eutheria |
| 497 | Mustela nivalis | musNiva2A | Eutheria |
| 498 | Mustela putorius furo | musFur2 | Eutheria |
| 499 | Mustela putorius furo | musPutFur2 | Eutheria |
| 500 | Mustela sibirica | musSibi1 | Eutheria |

| | | | |
|---|---|---|---|
| 501 | Mustela strigidorsa | musStr1 | Eutheria |
| 502 | Myodes glareolus | myoGla2 | Eutheria |
| 503 | Myodes glareolus | myoGlar3 | Eutheria |
| 504 | Myospalax aspalax | myoAspa1 | Eutheria |
| 505 | Myospalax psilurus | myoPsil1 | Eutheria |
| 506 | Myotis brandtii | myoBra1 | Eutheria |
| 507 | Myotis daubentonii | myoDau2 | Eutheria |
| 508 | Myotis daubentonii | myoDaub3A | Eutheria |
| 509 | Myotis davidii | myoDav1 | Eutheria |
| 510 | Myotis emarginatus | myoEma1A | Eutheria |
| 511 | Myotis emarginatus | myoEma1B | Eutheria |
| 512 | Myotis emarginatus | myoEmar2A | Eutheria |
| 513 | Myotis findleyi | myoFin1 | Eutheria |
| 514 | Myotis lucifugus | myoLuc1 | Eutheria |
| 515 | Myotis myotis | myoMyo6 | Eutheria |
| 516 | Myotis mystacinus | myoMys2A | Eutheria |
| 517 | Myotis mystacinus | myoMys2B | Eutheria |
| 518 | Myotis mystacinus | myoMyst3A | Eutheria |
| 519 | Myotis nattereri | myoNat1B | Eutheria |
| 520 | Myotis nattereri | myoNatt2B | Eutheria |
| 521 | Myotis nattereri | myoNat1A | Eutheria |
| 522 | Myotis nattereri | myoNatt2A | Eutheria |
| 523 | Myotis nesopolus | myoNeso1A | Eutheria |
| 524 | Myotis pilosus | myoRic2 | Eutheria |
| 525 | Myotis planiceps | myoPla1 | Eutheria |
| 526 | Myotis septentrionalis | myoSep1 | Eutheria |
| 527 | Myotis vivesi | myoViv1 | Eutheria |
| 528 | Myotis yumanensis | myoYum1A | Eutheria |
| 529 | Myotis yumanensis | myoYum1B | Eutheria |
| 530 | Myrmecophaga tridactyla | myrTri2 | Eutheria |
| 531 | Nanger dama | nanDam2 | Eutheria |
| 532 | Nanger dama ruficollis | nanDamRuf3 | Eutheria |
| 533 | Nanger granti | nanGra1 | Eutheria |
| 534 | Nannospalax galili | nanGal1 | Eutheria |
| 535 | Nasalis larvatus | nasLar1 | Eutheria |
| 536 | Nasalis larvatus | nasLarv2 | Eutheria |
| 537 | Nasua narica | nasNar1 | Eutheria |
| 538 | Neodon fuscus | neoFus1 | Eutheria |
| 539 | Neodon shergylaensis | neoShe1 | Eutheria |
| 540 | Neoeptesicus chiriquinus | neoChir1A | Eutheria |
| 541 | Neoeptesicus chiriquinus | neoChir1B | Eutheria |
| 542 | Neoeptesicus furinalis | neoFuri1A | Eutheria |
| 543 | Neofelis diardi | neoDia1 | Eutheria |
| 544 | Neofelis nebulosa | neoNeb2 | Eutheria |
| 545 | Neogale vison | neoVis2 | Eutheria |
| 546 | Neogale vison | neoViso3A | Eutheria |
| 547 | Neomonachus schauinslandi | neoSch1 | Eutheria |
| 548 | Neomonachus schauinslandi | neoSch2 | Eutheria |

| | | | |
|---|---|---|---|
| 549 | Neophocaena sunameri | neoAsiSun2 | Eutheria |
| 550 | Neotoma floridana | neoFlor1A | Eutheria |
| 551 | Neotoma lepida | neoLep1 | Eutheria |
| 552 | Neotomodon alstoni | neoAls1 | Eutheria |
| 553 | Neotragus moschatus | neoMos1 | Eutheria |
| 554 | Neotragus pygmaeus | neoPyg1 | Eutheria |
| 555 | Nesogale talazaci | micTal1 | Eutheria |
| 556 | Nilgiritragus hylocrius | hemHyl1 | Eutheria |
| 557 | Noctilio leporinus | nocLep1 | Eutheria |
| 558 | Nomascus leucogenys | nomLeu4 | Eutheria |
| 559 | Nomascus leucogenys | nomLeuc5 | Eutheria |
| 560 | Nomascus siki | nomSik1 | Eutheria |
| 561 | Nyctalus aviator | nycAvi1 | Eutheria |
| 562 | Nyctalus leisleri | nycLei1A | Eutheria |
| 563 | Nyctalus leisleri | nycLei1B | Eutheria |
| 564 | Nyctalus leisleri | nycLeis2A | Eutheria |
| 565 | Nyctalus leisleri | nycLeis2B | Eutheria |
| 566 | Nyctereutes procyonoides | nycPro4 | Eutheria |
| 567 | Nycticebus bengalensis | nycBen1 | Eutheria |
| 568 | Nycticebus coucang | nycCou2 | Eutheria |
| 569 | Nycticeius humeralis | nycHum2 | Eutheria |
| 570 | Ochotona argentata | ochArge1 | Eutheria |
| 571 | Ochotona curzoniae | ochCur1 | Eutheria |
| 572 | Ochotona princeps | ochPri4 | Eutheria |
| 573 | Octodon degus | octDeg1 | Eutheria |
| 574 | Odobenus rosmarus | odoRos1 | Eutheria |
| 575 | Odobenus rosmarus diverger[illegible] | odoRosDiv1 | Eutheria |
| 576 | Odocoileus hemionus | odoHem2 | Eutheria |
| 577 | Odocoileus hemionus hemior[illegible] | odoHem1 | Eutheria |
| 578 | Odocoileus virginianus | odoVir3 | Eutheria |
| 579 | Odocoileus virginianus | odoVir2 | Eutheria |
| 580 | Odocoileus virginianus | odoVirg4 | Eutheria |
| 581 | Okapia johnstoni | okaJoh2 | Eutheria |
| 582 | Okapia johnstoni | okaJoh3 | Eutheria |
| 583 | Ondatra zibethicus | ondZib1 | Eutheria |
| 584 | Onychomys arenicola | onyAre1A | Eutheria |
| 585 | Onychomys arenicola | onyAre1B | Eutheria |
| 586 | Onychomys leucogaster | onyLeu1 | Eutheria |
| 587 | Onychomys torridus | onyTor1 | Eutheria |
| 588 | Orcinus orca | orcOrc3 | Eutheria |
| 589 | Oreamnos americanus | oreAme1 | Eutheria |
| 590 | Oreotragus oreotragus | oreOre1 | Eutheria |
| 591 | Orientallactaga bullata | allBul1 | Eutheria |
| 592 | Orientallactaga sibirica | oriSib2 | Eutheria |
| 593 | Orycteropus afer | oryAfer3A | Eutheria |
| 594 | Orycteropus afer afer | oryAfeAfe2 | Eutheria |
| 595 | Oryctolagus cuniculus cunicu[illegible] | oryCunCun4 | Eutheria |
| 596 | Oryx dammah | oryDam1 | Eutheria |

| | | | |
|---|---|---|---|
| 597 | Oryx gazella | oryGaz1 | Eutheria |
| 598 | Otaria byronia | otaByr1 | Eutheria |
| 599 | Otocolobus manul | otoMan1 | Eutheria |
| 600 | Otocolobus manul | otoManu2 | Eutheria |
| 601 | Otocyon megalotis | otoMeg2 | Eutheria |
| 602 | Otolemur crassicaudatus | otoCra1 | Eutheria |
| 603 | Otolemur garnettii | otoGar3 | Eutheria |
| 604 | Otospermophilus beecheyi | otoBeec1 | Eutheria |
| 605 | Ovibos moschatus | oviMos1 | Eutheria |
| 606 | Ovis ammon | oviAmm1 | Eutheria |
| 607 | Ovis ammon polii | oviAmmoPol2 | Eutheria |
| 608 | Ovis aries | oviAri6 | Eutheria |
| 609 | Ovis aries | oviArie7 | Eutheria |
| 610 | Ovis canadensis | oviCan2 | Eutheria |
| 611 | Ovis canadensis | oviCana3 | Eutheria |
| 612 | Ovis nivicola lydekkeri | oviNivLyd1 | Eutheria |
| 613 | Ovis orientalis | oviOri1 | Eutheria |
| 614 | Ovis vignei | oviVign1 | Eutheria |
| 615 | Pachyuromys duprasi | pacDup1 | Eutheria |
| 616 | Paguma larvata | pagLar1 | Eutheria |
| 617 | Pan paniscus | panPan4 | Eutheria |
| 618 | Pan troglodytes | panTro6 | Eutheria |
| 619 | Pan troglodytes | panTro7 | Eutheria |
| 620 | Panthera leo | panLeo2 | Eutheria |
| 621 | Panthera leo | panLeo3A | Eutheria |
| 622 | Panthera leo | panLeo3B | Eutheria |
| 623 | Panthera onca | panOnc2 | Eutheria |
| 624 | Panthera onca | panOnc1 | Eutheria |
| 625 | Panthera onca | panOnca3A | Eutheria |
| 626 | Panthera pardus | panPar2 | Eutheria |
| 627 | Panthera tigris | panTig3 | Eutheria |
| 628 | Panthera uncia | panUnc1 | Eutheria |
| 629 | Panthera uncia | panUnci2 | Eutheria |
| 630 | Pantholops hodgsonii | panHod1 | Eutheria |
| 631 | Pantholops hodgsonii | panHodg2 | Eutheria |
| 632 | Papio anubis | papAnu5 | Eutheria |
| 633 | Papio anubis | papAnu6 | Eutheria |
| 634 | Papio hamadryas | papHam2 | Eutheria |
| 635 | Papio papio | papPap1 | Eutheria |
| 636 | Paradoxurus hermaphroditus | parHer1 | Eutheria |
| 637 | Pedetes capensis | pedCap1 | Eutheria |
| 638 | Pekania pennanti | pekPenn1 | Eutheria |
| 639 | Peponocephala electra | pepEle1 | Eutheria |
| 640 | Peponocephala electra | pepElec2A | Eutheria |
| 641 | Perognathus longimembris pa[illegible] | perLonPac2 | Eutheria |
| 642 | Peromyscus californicus insig[illegible] | perCal2 | Eutheria |
| 643 | Peromyscus californicus insig[illegible] | perCalIns3 | Eutheria |
| 644 | Peromyscus crinitus | perCri1 | Eutheria |

| | | | |
|---|---|---|---|
| 645 | Peromyscus eremicus | perEre1 | Eutheria |
| 646 | Peromyscus eremicus | perErem2 | Eutheria |
| 647 | Peromyscus leucopus | perLeu1 | Eutheria |
| 648 | Peromyscus maniculatus bai[illegible] | perManBai2 | Eutheria |
| 649 | Peromyscus maniculatus bai[illegible] | perManiBai4 | Eutheria |
| 650 | Peromyscus maniculatus son[illegible] | perManSon3 | Eutheria |
| 651 | Peromyscus nasutus | perNas1 | Eutheria |
| 652 | Peromyscus polionotus subg[illegible] | perPol1 | Eutheria |
| 653 | Phacochoerus africanus | phaAfr1 | Eutheria |
| 654 | Phataginus tricuspis | manTri1 | Eutheria |
| 655 | Phataginus tricuspis | phaTri2 | Eutheria |
| 656 | Philantomba maxwellii | phiMax1 | Eutheria |
| 657 | Phoca largha | phoLar1 | Eutheria |
| 658 | Phoca vitulina | phoVit1 | Eutheria |
| 659 | Phocoena phocoena | phoPho3 | Eutheria |
| 660 | Phocoena sinus | phoSin1 | Eutheria |
| 661 | Phodopus roborovskii | phoRob1 | Eutheria |
| 662 | Phodopus sungorus | phoSun2 | Eutheria |
| 663 | Phyllostomus discolor | phyDis3 | Eutheria |
| 664 | Phyllostomus discolor | phyDisc4 | Eutheria |
| 665 | Phyllostomus hastatus | phyHast2 | Eutheria |
| 666 | Phyllotis vaccarum | phyVac1 | Eutheria |
| 667 | Physeter macrocephalus | phyCat2 | Eutheria |
| 668 | Physeter macrocephalus | phyMacr3A | Eutheria |
| 669 | Piliocolobus tephrosceles | pilTep2 | Eutheria |
| 670 | Pipistrellus abramus | pipAbr1 | Eutheria |
| 671 | Pipistrellus hanaki | pipHan1 | Eutheria |
| 672 | Pipistrellus kuhlii | pipKuh2 | Eutheria |
| 673 | Pipistrellus nathusii | pipNat1B | Eutheria |
| 674 | Pipistrellus nathusii | pipNat1A | Eutheria |
| 675 | Pipistrellus nathusii | pipNath2A | Eutheria |
| 676 | Pipistrellus pipistrellus | pipPip1 | Eutheria |
| 677 | Pipistrellus pipistrellus | pipPip2 | Eutheria |
| 678 | Pipistrellus pipistrellus | pipPipi3A | Eutheria |
| 679 | Pipistrellus pipistrellus | pipPipi3B | Eutheria |
| 680 | Pipistrellus pygmaeus | pipPyg1 | Eutheria |
| 681 | Pithecia mittermeieri | pitMit1 | Eutheria |
| 682 | Pithecia pithecia | pitPit1 | Eutheria |
| 683 | Pithecia pithecia | pitPit2 | Eutheria |
| 684 | Pithecia vanzolinii | pitVan1 | Eutheria |
| 685 | Platanista gangetica | plaGan1 | Eutheria |
| 686 | Platanista gangetica | plaGang2 | Eutheria |
| 687 | Platanista minor | plaMin1 | Eutheria |
| 688 | Platyrrhinus helleri | plaHell1B | Eutheria |
| 689 | Platyrrhinus helleri | plaHell1A | Eutheria |
| 690 | Plecotus auritus | pleAur1 | Eutheria |
| 691 | Plecotus auritus | pleAur2 | Eutheria |
| 692 | Plecturocebus brunneus | pleBru1 | Eutheria |

| | | | |
|---|---|---|---|
| 693 | Plecturocebus caligatus | pleCal1 | Eutheria |
| 694 | Pongo abelii | ponAbe3 | Eutheria |
| 695 | Pongo abelii | ponAbe4 | Eutheria |
| 696 | Pongo pygmaeus | ponPyg1 | Eutheria |
| 697 | Pongo pygmaeus | ponPyg2 | Eutheria |
| 698 | Pontoporia blainvillei | ponBla1 | Eutheria |
| 699 | Prionailurus bengalensis | priBen2 | Eutheria |
| 700 | Prionailurus iriomotensis | priIri1 | Eutheria |
| 701 | Prionailurus viverrinus | priViv3 | Eutheria |
| 702 | Procapra przewalskii | proPrz1 | Eutheria |
| 703 | Procavia capensis | proCap4 | Eutheria |
| 704 | Procyon lotor | proLot1 | Eutheria |
| 705 | Procyon lotor | proLoto2 | Eutheria |
| 706 | Propithecus coquereli | proCoq2 | Eutheria |
| 707 | Proteles cristata cristata | proCriCri1 | Eutheria |
| 708 | Psammomys obesus | psaObe1 | Eutheria |
| 709 | Pseudois nayaur | pseNaya1 | Eutheria |
| 710 | Pseudomys desertor | pseDes1 | Eutheria |
| 711 | Pseudomys fumeus | pseFum1 | Eutheria |
| 712 | Pseudorca crassidens | pseCra1 | Eutheria |
| 713 | Pseudorca crassidens | pseCra2A | Eutheria |
| 714 | Pseudoryx nghetinhensis | pseNghe1 | Eutheria |
| 715 | Pteromys volans | pteVola1 | Eutheria |
| 716 | Pteronotus mesoamericanus | pteMes1 | Eutheria |
| 717 | Pteronotus parnellii | ptePar2 | Eutheria |
| 718 | Pteronotus parnellii mexicanu[illegible] | pteParMex3 | Eutheria |
| 719 | Pteronura brasiliensis | pteBra2 | Eutheria |
| 720 | Pteropus alecto | pteAle1 | Eutheria |
| 721 | Pteropus medius | pteGig1 | Eutheria |
| 722 | Pteropus pselaphon | ptePse1 | Eutheria |
| 723 | Pteropus rodricensis | pteRod1 | Eutheria |
| 724 | Pteropus rufus | pteRufu2A | Eutheria |
| 725 | Pteropus rufus | pteRuf1 | Eutheria |
| 726 | Pteropus vampyrus | pteVam3 | Eutheria |
| 727 | Puma concolor | pumCon1 | Eutheria |
| 728 | Puma concolor | pumConc2A | Eutheria |
| 729 | Pusa caspica | pusCasp1 | Eutheria |
| 730 | Pusa hispida botnica | pusHisBot1 | Eutheria |
| 731 | Pusa saimensis | pusHisSai1 | Eutheria |
| 732 | Pusa sibirica | pusSib1 | Eutheria |
| 733 | Pygathrix nemaeus | pygNem1 | Eutheria |
| 734 | Pygathrix nigripes | pygNig1 | Eutheria |
| 735 | Rangifer tarandus granti | ranTarGra2 | Eutheria |
| 736 | Rangifer tarandus platyrhynch[illegible] | ranTaraPla3 | Eutheria |
| 737 | Raphicerus campestris | rapCam1 | Eutheria |
| 738 | Rattus norvegicus | ratNor8 | Eutheria |
| 739 | Rattus rattus | ratRat7 | Eutheria |
| 740 | Redunca redunca | redRed1 | Eutheria |

| | | | |
|---|---|---|---|
| 741 | Reithrodontomys megalotis l[illegible] | reiMegLon1 | Eutheria |
| 742 | Rhabdomys dilectus | rhaDil1 | Eutheria |
| 743 | Rhabdomys pumilio | rhaPum1 | Eutheria |
| 744 | Rhinoceros unicornis | rhiUni1 | Eutheria |
| 745 | Rhinolophus affinis | rhiAff2 | Eutheria |
| 746 | Rhinolophus affinis | rhiAff4 | Eutheria |
| 747 | Rhinolophus clivosus | rhiCliv1A | Eutheria |
| 748 | Rhinolophus ferrumequinum | rhiFer5 | Eutheria |
| 749 | Rhinolophus ferrumequinum | rhiFer6 | Eutheria |
| 750 | Rhinolophus hipposideros | rhiHip1A | Eutheria |
| 751 | Rhinolophus hipposideros | rhiHip1B | Eutheria |
| 752 | Rhinolophus hipposideros | rhiHipp2A | Eutheria |
| 753 | Rhinolophus perniger lanosus | rhiLuc4 | Eutheria |
| 754 | Rhinolophus rex | rhiRex1 | Eutheria |
| 755 | Rhinolophus sinicus | rhiSin1 | Eutheria |
| 756 | Rhinolophus sinicus | rhiSin4 | Eutheria |
| 757 | Rhinolophus trifoliatus | rhiTri2 | Eutheria |
| 758 | Rhinolophus yonghoiseni | rhiSed2 | Eutheria |
| 759 | Rhinopithecus bieti | rhiBie1 | Eutheria |
| 760 | Rhinopithecus bieti | rhiBiet3 | Eutheria |
| 761 | Rhinopithecus roxellana | rhiRox2 | Eutheria |
| 762 | Rhinopithecus strykeri | rhiStr1 | Eutheria |
| 763 | Rhinopoma cystops | rhiCyst1A | Eutheria |
| 764 | Rhinopoma cystops | rhiCyst1B | Eutheria |
| 765 | Rhinopoma microphyllum | rhiMic1 | Eutheria |
| 766 | Rhizomys pruinosus | rhiPru1 | Eutheria |
| 767 | Rhombomys opimus | rhoOpi1 | Eutheria |
| 768 | Rhynchocyon petersi | rhyPet1A | Eutheria |
| 769 | Rhynchocyon petersi | rhyPet1B | Eutheria |
| 770 | Rhynchomys soricoides | rhySor1 | Eutheria |
| 771 | Rhynchonycteris naso | rhyNas2A | Eutheria |
| 772 | Rhynchonycteris naso | rhyNas2B | Eutheria |
| 773 | Rousettus aegyptiacus | rouAeg4 | Eutheria |
| 774 | Rousettus leschenaultii | rouLes1 | Eutheria |
| 775 | Rousettus leschenaultii | rouLesc2A | Eutheria |
| 776 | Rousettus madagascariensis | rouMad1 | Eutheria |
| 777 | Rucervus eldii siamensis | rucEldSia1 | Eutheria |
| 778 | Rupicapra rupicapra | rupRup1 | Eutheria |
| 779 | Rusa alfredi | rusAlf1 | Eutheria |
| 780 | Saccopteryx bilineata | sacBil1 | Eutheria |
| 781 | Saccopteryx leptura | sacLep1 | Eutheria |
| 782 | Sagmatias australis | lagAus1 | Eutheria |
| 783 | Sagmatias obliquidens | lagObl2 | Eutheria |
| 784 | Saguinus imperator | sagImp1 | Eutheria |
| 785 | Saguinus midas | sagMid1 | Eutheria |
| 786 | Saguinus oedipus | sagOed1 | Eutheria |
| 787 | Saiga tatarica | saiTat1 | Eutheria |
| 788 | Salpingotus crassicauda | salCra1 | Eutheria |

| | | | |
|---|---|---|---|
| 789 | Sapajus apella | sapApe3 | Eutheria |
| 790 | Sapajus apella | sapApe1 | Eutheria |
| 791 | Scalopus aquaticus | scaAqu1 | Eutheria |
| 792 | Scaptochirus moschatus | scaMos1 | Eutheria |
| 793 | Sciurus carolinensis | neoCar1 | Eutheria |
| 794 | Sciurus carolinensis | sciCar1 | Eutheria |
| 795 | Sciurus niger | sciNig1 | Eutheria |
| 796 | Sciurus vulgaris | sciVul1 | Eutheria |
| 797 | Scotinomys teguina | scoTegu1 | Eutheria |
| 798 | Scutisorex somereni | scuSome1 | Eutheria |
| 799 | Semnopithecus entellus | semEnt1 | Eutheria |
| 800 | Sicista trizona | sicTriz1A | Eutheria |
| 801 | Sigmodon hispidus | sigHis2 | Eutheria |
| 802 | Sigmodon hispidus | sigHisp3 | Eutheria |
| 803 | Smutsia gigantea | smuGig1 | Eutheria |
| 804 | Solenodon paradoxus | solPar1 | Eutheria |
| 805 | Sorex araneus | sorAra3 | Eutheria |
| 806 | Sorex cinereus | sorCin1 | Eutheria |
| 807 | Sorex fumeus | sorFum1 | Eutheria |
| 808 | Sorex hoyi | sorHoyi1 | Eutheria |
| 809 | Sorex maritimensis | sorMar1 | Eutheria |
| 810 | Sorex ornatus | sorOrn1A | Eutheria |
| 811 | Sorex ornatus | sorOrn1B | Eutheria |
| 812 | Sousa chinensis | souChi1 | Eutheria |
| 813 | Speothos venaticus | speVen1 | Eutheria |
| 814 | Spermophilus citellus | speCit1 | Eutheria |
| 815 | Spermophilus dauricus | speDau1 | Eutheria |
| 816 | Spilogale gracilis | spiGra1 | Eutheria |
| 817 | Spilogale interrupta | spiInt1 | Eutheria |
| 818 | Stenella attenuata | steAtt1 | Eutheria |
| 819 | Stenella clymene | steCly1 | Eutheria |
| 820 | Stenella coeruleoalba | steCoe1 | Eutheria |
| 821 | Stenella frontalis | steFro1 | Eutheria |
| 822 | Stenella longirostris orientalis | steLonOri1 | Eutheria |
| 823 | Steno bredanensis | steBre1 | Eutheria |
| 824 | Sturnira hondurensis | stuHon1 | Eutheria |
| 825 | Sturnira parvidens | stuParv1A | Eutheria |
| 826 | Sturnira parvidens | stuParv1B | Eutheria |
| 827 | Suncus etruscus | sunEtr1 | Eutheria |
| 828 | Suncus murinus | sunMuri1 | Eutheria |
| 829 | Suricata suricatta | surSur2 | Eutheria |
| 830 | Sus cebifrons | susCeb1 | Eutheria |
| 831 | Sus scrofa | susScr11 | Eutheria |
| 832 | Sus scrofa | susScro12 | Eutheria |
| 833 | Sylvicapra grimmia | sylGri1 | Eutheria |
| 834 | Sylvilagus bachmani | sylBac1 | Eutheria |
| 835 | Sylvilagus floridanus | sylFlo1 | Eutheria |
| 836 | Symphalangus syndactylus | symSyn3 | Eutheria |

| | | | |
|---|---|---|---|
| 837 | Symphalangus syndactylus | symSyn4 | Eutheria |
| 838 | Syncerus caffer | synCaf1 | Eutheria |
| 839 | Tadarida brasiliensis | tadBra3 | Eutheria |
| 840 | Tadarida teniotis | tadTeni1A | Eutheria |
| 841 | Talpa europaea | talEur1A | Eutheria |
| 842 | Talpa europaea | talEur1B | Eutheria |
| 843 | Talpa occidentalis | talOcc1 | Eutheria |
| 844 | Tamandua tetradactyla | tamTet2 | Eutheria |
| 845 | Tamias sibiricus | tamSib1 | Eutheria |
| 846 | Tamias sibiricus | tamSibi2 | Eutheria |
| 847 | Tapirus indicus | tapInd1 | Eutheria |
| 848 | Tapirus indicus | tapInd2 | Eutheria |
| 849 | Tapirus indicus | tapIndi3A | Eutheria |
| 850 | Tapirus indicus | tapIndi3B | Eutheria |
| 851 | Tapirus terrestris | tapTer1 | Eutheria |
| 852 | Tapirus terrestris | tapTer2 | Eutheria |
| 853 | Taxidea taxus jeffersonii | taxTax1 | Eutheria |
| 854 | Tenrec ecaudatus | tenEca1A | Eutheria |
| 855 | Tenrec ecaudatus | tenEca1B | Eutheria |
| 856 | Tenrec ecaudatus | tenEcau2A | Eutheria |
| 857 | Tenrec ecaudatus | tenEcau2B | Eutheria |
| 858 | Theropithecus gelada | theGel1 | Eutheria |
| 859 | Thomomys bottae | thoBot2A | Eutheria |
| 860 | Thomomys bottae | thoBot2B | Eutheria |
| 861 | Tokudaia muenninki | tokMue1 | Eutheria |
| 862 | Tokudaia osimensis | tokOsi1 | Eutheria |
| 863 | Tokudaia tokunoshimensis | tokTok1 | Eutheria |
| 864 | Tolypeutes matacus | tolMata2 | Eutheria |
| 865 | Tonatia bakeri | tonSau1 | Eutheria |
| 866 | Trachops cirrhosus | traCir2 | Eutheria |
| 867 | Trachypithecus francoisi | traFra1 | Eutheria |
| 868 | Trachypithecus germaini | traGer1 | Eutheria |
| 869 | Trachypithecus phayrei crepu[illegible] | traPhaCre1 | Eutheria |
| 870 | Trachypithecus shortridgei | traShor1 | Eutheria |
| 871 | Tragelaphus eurycerus isaac[illegible] | traEurIsa1 | Eutheria |
| 872 | Tragelaphus imberbis | traImb1 | Eutheria |
| 873 | Tragelaphus scriptus | traScr1 | Eutheria |
| 874 | Tragelaphus strepsiceros | traStr1 | Eutheria |
| 875 | Tragulus javanicus | traJav1 | Eutheria |
| 876 | Tragulus kanchil | traKan2 | Eutheria |
| 877 | Tremarctos ornatus | treOrn2 | Eutheria |
| 878 | Tremarctos ornatus | treOrna3 | Eutheria |
| 879 | Trichechus inunguis | triInu1A | Eutheria |
| 880 | Trichechus inunguis | triInu1B | Eutheria |
| 881 | Trichechus manatus | triManLat2 | Eutheria |
| 882 | Tupaia chinensis | tupChi2 | Eutheria |
| 883 | Tursiops aduncus | turAdu2 | Eutheria |
| 884 | Tursiops truncatus | turTru5 | Eutheria |

| | | | |
|---:|---|---|---|
| 885 | Tylonycteris robustula | tylRobu1 | Eutheria |
| 886 | Typhlomys cinereus | typCin1 | Eutheria |
| 887 | Urocitellus parryii | uroPar2A | Eutheria |
| 888 | Urocitellus parryii | uroPar2B | Eutheria |
| 889 | Urocitellus parryii | uroPar1 | Eutheria |
| 890 | Urocyon cinereoargenteus | uroCin1 | Eutheria |
| 891 | Uromys caudimaculatus | uroCau1 | Eutheria |
| 892 | Uropsilus gracilis | uroGra1 | Eutheria |
| 893 | Ursus americanus | ursAme3 | Eutheria |
| 894 | Ursus americanus | ursAmer4 | Eutheria |
| 895 | Ursus arctos | ursArc2 | Eutheria |
| 896 | Ursus maritimus | ursMar2 | Eutheria |
| 897 | Ursus thibetanus thibetanus | ursThi1 | Eutheria |
| 898 | Urva auropunctata | urvAur1 | Eutheria |
| 899 | Vespertilio murinus | vesMur1 | Eutheria |
| 900 | Vespertilio murinus | vesMuri2A | Eutheria |
| 901 | Vespertilio murinus | vesMuri2B | Eutheria |
| 902 | Vicugna pacos | vicPac4 | Eutheria |
| 903 | Vicugna pacos | vicPaco5 | Eutheria |
| 904 | Vicugna pacos huacaya | vicPacHua3 | Eutheria |
| 905 | Vicugna vicugna mensalis | vicVicMen1 | Eutheria |
| 906 | Vulpes corsac | vulCor1 | Eutheria |
| 907 | Vulpes ferrilata | vulFer1 | Eutheria |
| 908 | Vulpes lagopus | vulLag2 | Eutheria |
| 909 | Vulpes vulpes | vulVul2 | Eutheria |
| 910 | Vulpes vulpes | vulVul3 | Eutheria |
| 911 | Xanthonycticebus pygmaeus | xanPyg1 | Eutheria |
| 912 | Xerus inauris | xerIna1 | Eutheria |
| 913 | Xerus rutilus | xerRut1 | Eutheria |
| 914 | Zalophus californianus | zalCal1 | Eutheria |
| 915 | Zalophus californianus | zalCali2 | Eutheria |
| 916 | Zapus hudsonius | zapHud1 | Eutheria |
| 917 | Ziphius cavirostris | zipCav1 | Eutheria |
| 918 | Bos gaurus | bosGau1 | Eutheria |
| 919 | Callithrix penicillata | calPen1 | Eutheria |
| 920 | Lepus americanus | lepAmer2 | Eutheria |
| 921 | Lepus capensis | lepCap1 | Eutheria |
| 922 | Lepus castroviejoi | lepCast1 | Eutheria |
| 923 | Lepus europaeus | lepEur1 | Eutheria |
| 924 | Lepus oiostolus | lepOio1 | Eutheria |
| 925 | Lepus timidus | lepTim1 | Eutheria |
| 926 | Lepus timidus | lepTimi2 | Eutheria |
| 927 | Lepus tolai | lepTola1 | Eutheria |
| 928 | Lepus yarkandensis | lepYar1 | Eutheria |
| 929 | Oryctolagus cuniculus | oryCuni5 | Eutheria |
| 930 | Oryctolagus cuniculus | oryCuni6 | Eutheria |
| 931 | Cryptotis parvus | cryPar1 | Eutheria |
| 932 | Ctenodactylus gundi | cteGun1 | Eutheria |

| | | | |
|---|---|---|---|
| 933 | Ctenodactylus gundi | cteGund2A | Eutheria |
| 934 | Delphinus delphis | delDel2 | Eutheria |
| 935 | Delphinus delphis | delDelp3 | Eutheria |
| 936 | Dinomys branickii | dinBra1 | Eutheria |
| 937 | Enhydra lutris nereis | enhLutNer1 | Eutheria |
| 938 | Eulemur coronatus | eulCoro1 | Eutheria |
| 939 | Eulemur flavifrons | eulFla1 | Eutheria |
| 940 | Eulemur fulvus | eulFul1 | Eutheria |
| 941 | Eulemur fulvus collaris | eulCol1 | Eutheria |
| 942 | Eulemur macaco | eulMac1 | Eutheria |
| 943 | Eulemur mongoz | eulMon1 | Eutheria |
| 944 | Eulemur rufifrons | eulRuf1 | Eutheria |
| 945 | Gardnerycteris keenani | garKeen1A | Eutheria |
| 946 | Gardnerycteris keenani | garKeen1B | Eutheria |
| 947 | Geomys bursarius | geoBur1 | Eutheria |
| 948 | Hapalemur alaotrensis | hapAlao1 | Eutheria |
| 949 | Lemur catta | lemCat1 | Eutheria |
| 950 | Lemur catta | lemCat2 | Eutheria |
| 951 | Lyroderma lyra | megLyr2 | Eutheria |
| 952 | Macroderma gigas | macGiga1 | Eutheria |
| 953 | Macrotus californicus | macCal1 | Eutheria |
| 954 | Marmota himalayana | marHim1 | Eutheria |
| 955 | Molossus alvarezi | molAlv1 | Eutheria |
| 956 | Myocastor coypus | myoCoy2 | Eutheria |
| 957 | Petromus typicus | petTyp1 | Eutheria |
| 958 | Plecturocebus bernhardi | pleBer1 | Eutheria |
| 959 | Plecturocebus cinerascens | pleCin1 | Eutheria |
| 960 | Plecturocebus cupreus | pleCup1 | Eutheria |
| 961 | Plecturocebus dubius | pleDub1 | Eutheria |
| 962 | Plecturocebus grovesi | pleGro1 | Eutheria |
| 963 | Plecturocebus hoffmannsi | pleHof1 | Eutheria |
| 964 | Plecturocebus miltoni | pleMil1 | Eutheria |
| 965 | Plecturocebus moloch | pleMol1 | Eutheria |
| 966 | Potos flavus | potFla1 | Eutheria |
| 967 | Procavia capensis | proCap3 | Eutheria |
| 968 | Prolemur simus | proSim1 | Eutheria |
| 969 | Saimiri boliviensis | saiBoli4 | Eutheria |
| 970 | Saimiri boliviensis boliviensis | saiBolBol2 | Eutheria |
| 971 | Saimiri boliviensis boliviensis | saiBolBol3 | Eutheria |
| 972 | Saimiri sciureus | saiSci1 | Eutheria |
| 973 | Thryonomys swinderianus | thrSwi1 | Eutheria |
| 974 | Tolypeutes matacus | tolMat1 | Eutheria |
| 975 | Urocyon littoralis catalinae | uroLitCat1 | Eutheria |
| 976 | Varecia variegata | varVar1 | Eutheria |
| 977 | Bettongia gaimardi | betGaim1A | Metatheria |
| 978 | Lestoros inca | lesInca1A | Metatheria |
| 979 | Trichosurus vulpecula | triVul1 | Metatheria |
| 980 | Vombatus ursinus | vomUrs1 | Metatheria |

| | | | |
|---:|---|---|---|
| 981 | Hexaprotodon liberiensis | hexLib1 | Eutheria |
| 982 | Chlorocebus sabaeus | chlSab3 | Eutheria |
| 983 | Antechinus flavipes | antFla1 | Metatheria |
| 984 | Antechinus stuartii | antStu1 | Metatheria |
| 985 | Dasyurus maculatus | dasMacu1 | Metatheria |
| 986 | Dasyurus viverrinus | dasViv1 | Metatheria |
| 987 | Sarcophilus harrisii | sarHarr3 | Metatheria |
| 988 | Sarcophilus harrisii | sarHarr4 | Metatheria |
| 989 | Sminthopsis crassicaudata | smiCra1 | Metatheria |
| 990 | Didelphis virginiana | didVir1 | Metatheria |
| 991 | Monodelphis domestica | monDom6 | Metatheria |
| 992 | Gymnobelideus leadbeateri | gymLea2 | Metatheria |
| 993 | Notamacropus eugenii | notEuge4 | Metatheria |
| 994 | Phascolarctos cinereus | phaCine3 | Metatheria |
| 995 | Trichosurus vulpecula | triVul2 | Metatheria |
| 996 | Elephantulus edwardii | eleEdw1 | Eutheria |
| 997 | Dromiciops gliroides | droGli1 | Metatheria |
| 998 | Ornithorhynchus anatinus | ornAna4 | Prototheria |
| 999 | Tachyglossus aculeatus | tacAcu2 | Prototheria |
| 1000 | Macrotis lagotis | macLag1 | Metatheria |
| 1001 | Plecturocebus donacophilus | pleDon1 | Eutheria |
| 1002 | Bettongia penicillata ogilbyi | betPenOgi1 | Metatheria |

| lineage_label_3_from_end | n_IFNE_records | n_lost |
| --- | ---: | ---: |
| Felidae | 3 | 1 |
| Felidae | 3 | 1 |
| Muridae | 3 | 1 |
| Muridae | 3 | 1 |
| Muridae | 3 | 1 |
| Muridae | 3 | 1 |
| Muridae | 3 | 1 |
| Muridae | 3 | 1 |
| Muridae | 3 | 1 |
| Bovidae | 3 | 1 |
| Bovidae | 3 | 1 |
| Caniformia | 3 | 3 |
| Caniformia | 3 | 3 |
| Musteloidea | 3 | 1 |
| Cervidae | 3 | 1 |
| Cricetidae | 2 | 2 |
| Cricetidae | 2 | 2 |
| Cricetidae | 2 | 1 |
| Cricetidae | 3 | 1 |
| Cercopithecidae | 3 | 2 |
| Atelidae | 3 | 1 |
| Atelidae | 3 | 1 |
| Chrysochloridae | 4 | 1 |
| Bovidae | 3 | 1 |
| Phyllostomidae | 3 | 3 |
| Bovidae | 3 | 1 |
| Pecora | 3 | 1 |
| Yangochiroptera | 3 | 1 |
| Mustelidae | 3 | 3 |
| Platyrrhini | 3 | 3 |
| Sciuromorpha | 3 | 1 |
| Muridae | 2 | 0 |
| Muridae | 3 | 1 |
| Murinae | 3 | 1 |
| Pinnipedia | 3 | 1 |
| Pinnipedia | 3 | 3 |
| Pinnipedia | 3 | 1 |
| Pinnipedia | 3 | 1 |
| Phyllostomidae | 3 | 3 |
| Phyllostomidae | 3 | 3 |
| Phyllostomidae | 3 | 3 |
| Phyllostomidae | 3 | 3 |
| Phyllostomidae | 3 | 3 |
| Phyllostomidae | 3 | 3 |
| Muridae | 3 | 1 |
| Muridae | 3 | 1 |
| Cricetidae | 3 | 1 |

| | | |
|---|---|---|
| Rhinolophoidea | 3 | 3 |
| Rhinolophoidea | 3 | 3 |
| Atelidae | 3 | 0 |
| Atelidae | 3 | 1 |
| Atelidae | 3 | 3 |
| Atelidae | 3 | 0 |
| Atelidae | 3 | 0 |
| Atelidae | 3 | 0 |
| Atelidae | 3 | 0 |
| Atelidae | 4 | 0 |
| Cervidae | 3 | 1 |
| Cervidae | 4 | 2 |
| Suina | 3 | 1 |
| Mysticeti | 3 | 1 |
| Mysticeti | 3 | 1 |
| Mysticeti | 3 | 1 |
| Mysticeti | 3 | 1 |
| Mysticeti | 3 | 1 |
| Mysticeti | 3 | 1 |
| Mysticeti | 3 | 1 |
| Mysticeti | 3 | 1 |
| Mysticeti | 3 | 1 |
| Mysticeti | 3 | 1 |
| Mysticeti | 3 | 1 |
| Mysticeti | 3 | 1 |
| Mysticeti | 3 | 1 |
| Mysticeti | 3 | 1 |
| Musteloidea | 2 | 1 |
| Musteloidea | 2 | 1 |
| Hystricomorpha | 3 | 3 |
| Bovidae | 3 | 1 |
| Bovinae | 3 | 1 |
| Bovidae | 3 | 1 |
| Soricidae | 2 | 1 |
| Bovidae | 3 | 0 |
| Bovidae | 3 | 1 |
| Bovidae | 3 | 1 |
| Bovidae | 2 | 0 |
| Bovidae | 3 | 0 |
| Bovidae | 3 | 0 |
| Bovidae | 3 | 1 |
| Bovidae | 2 | 0 |
| Bovidae | 2 | 0 |
| Atelidae | 3 | 2 |
| Atelidae | 3 | 1 |
| Folivora | 4 | 1 |
| Muroidea | 3 | 1 |
| Bovidae | 3 | 1 |

| | | |
| --- | --- | --- |
| Bovidae | 4 | 2 |
| Bovidae | 3 | 1 |
| Bovidae | 3 | 1 |
| Pitheciidae | 3 | 1 |
| Pitheciidae | 3 | 1 |
| Pitheciidae | 3 | 1 |
| Pitheciidae | 3 | 1 |
| Cebidae | 3 | 3 |
| Callitrichinae | 2 | 1 |
| Callitrichinae | 2 | 1 |
| Callitrichinae | 2 | 1 |
| Pinnipedia | 3 | 1 |
| Xerinae | 3 | 1 |
| Xerinae | 3 | 1 |
| Tylopoda | 3 | 1 |
| Tylopoda | 3 | 1 |
| Tylopoda | 3 | 1 |
| Tylopoda | 3 | 1 |
| Caniformia | 3 | 1 |
| Caniformia | 3 | 1 |
| Caniformia | 3 | 1 |
| Canidae | 3 | 3 |
| Canidae | 3 | 1 |
| Canidae | 3 | 3 |
| Canidae | 3 | 3 |
| Canidae | 3 | 1 |
| Canidae | 3 | 1 |
| Canidae | 3 | 1 |
| Mysticeti | 3 | 1 |
| Bovidae | 3 | 1 |
| Bovidae | 3 | 1 |
| Bovidae | 3 | 1 |
| Bovidae | 1 | 1 |
| Bovidae | 3 | 1 |
| Bovidae | 3 | 1 |
| Bovidae | 4 | 2 |
| Cervidae | 3 | 0 |
| Cervidae | 3 | 0 |
| Bovidae | 3 | 1 |
| Felidae | 3 | 1 |
| Tarsiiformes | 5 | 3 |
| Phyllostomidae | 2 | 2 |
| Phyllostomidae | 2 | 2 |
| Castorimorpha | 2 | 1 |
| Castorimorpha | 2 | 1 |
| Castorimorpha | 2 | 1 |
| Castorimorpha | 2 | 1 |
| Suina | 4 | 2 |

| | | |
|---|---|---|
| Hystricomorpha | 2 | 0 |
| Hystricomorpha | 3 | 3 |
| Hystricomorpha | 3 | 3 |
| Cebidae | 3 | 2 |
| Cebidae | 2 | 2 |
| Cebidae | 2 | 2 |
| Tarsiiformes | 4 | 4 |
| Bovidae | 3 | 1 |
| Bovidae | 3 | 1 |
| Odontoceti | 3 | 1 |
| Rhinocerotidae | 3 | 1 |
| Rhinocerotidae | 3 | 1 |
| Cercopithecidae | 3 | 1 |
| Cercopithecidae | 3 | 1 |
| Cercopithecidae | 3 | 1 |
| Cercopithecidae | 3 | 1 |
| Cercopithecidae | 3 | 1 |
| Cercopithecidae | 4 | 1 |
| Cervidae | 3 | 1 |
| Cervidae | 3 | 1 |
| Cervidae | 3 | 1 |
| Cervidae | 3 | 1 |
| Cervinae | 3 | 1 |
| Cervinae | 3 | 1 |
| Cervidae | 3 | 1 |
| Lemuriformes | 3 | 3 |
| Pitheciidae | 3 | 3 |
| Pitheciidae | 3 | 3 |
| Pitheciidae | 3 | 3 |
| Pitheciidae | 3 | 3 |
| Hystricomorpha | 3 | 2 |
| Cricetidae | 3 | 1 |
| Pitheciidae | 3 | 1 |
| Pitheciidae | 3 | 1 |
| Cercopithecidae | 3 | 1 |
| Cercopithecidae | 3 | 1 |
| Folivora | 4 | 2 |
| Folivora | 3 | 1 |
| Chrysochloridae | 3 | 1 |
| Caniformia | 3 | 1 |
| Cricetidae | 3 | 1 |
| Yangochiroptera | 3 | 1 |
| Hystricomorpha | 3 | 3 |
| Colobinae | 3 | 0 |
| Cercopithecidae | 3 | 1 |
| Cercopithecidae | 3 | 1 |
| Eulipotyphla | 3 | 3 |
| Bovidae | 3 | 1 |

| | | |
| --- | --- | --- |
| Yangochiroptera | 3 | 1 |
| Yangochiroptera | 3 | 1 |
| Yangochiroptera | 3 | 1 |
| Rhinolophoidea | 3 | 1 |
| Nesomyidae | 4 | 0 |
| Nesomyidae | 2 | 0 |
| Cricetidae | 3 | 1 |
| Cricetidae | 3 | 1 |
| Crocidurinae | 3 | 1 |
| Soricidae | 3 | 1 |
| Feliformia | 3 | 1 |
| Eupleridae | 3 | 1 |
| Hystricomorpha | 3 | 1 |
| Dermoptera | 3 | 1 |
| Xerinae | 3 | 1 |
| Xerinae | 3 | 1 |
| Pteropodidae | 2 | 0 |
| Pteropodidae | 3 | 1 |
| Cervidae | 3 | 1 |
| Cervidae | 3 | 1 |
| Bovidae | 3 | 1 |
| Hystricomorpha | 4 | 4 |
| Cingulata | 3 | 2 |
| Cingulata | 3 | 2 |
| Chiromyiformes | 3 | 1 |
| Chiromyiformes | 3 | 1 |
| Odontoceti | 3 | 1 |
| Odontoceti | 3 | 1 |
| Phyllostomidae | 3 | 3 |
| Phyllostomidae | 3 | 3 |
| Eulipotyphla | 3 | 1 |
| Phyllostomidae | 3 | 1 |
| Phyllostomidae | 3 | 1 |
| Rhinocerotidae | 3 | 1 |
| Rhinocerotidae | 3 | 1 |
| Rhinocerotidae | 3 | 1 |
| Cricetidae | 3 | 1 |
| Heteromyidae | 2 | 1 |
| Heteromyidae | 2 | 1 |
| Heteromyidae | 2 | 1 |
| Heteromyidae | 2 | 1 |
| Dipodidae | 3 | 1 |
| Hystricomorpha | 3 | 3 |
| Rhinolophoidea | 3 | 1 |
| Sirenia | 3 | 1 |
| Sirenia | 3 | 1 |
| Sirenia | 3 | 0 |
| Tenrecidae | 3 | 1 |

| | | |
|---|---|---|
| Pteropodidae | 4 | 2 |
| Pteropodidae | 3 | 0 |
| Mustelidae | 3 | 3 |
| Cervidae | 3 | 1 |
| Elephantidae | 3 | 0 |
| Elephantidae | 3 | 0 |
| Gliridae | 3 | 1 |
| Gliridae | 3 | 1 |
| Cricetidae | 3 | 1 |
| Lutrinae | 2 | 2 |
| Spalacidae | 3 | 1 |
| Yangochiroptera | 3 | 1 |
| Perissodactyla | 3 | 1 |
| Perissodactyla | 3 | 1 |
| Perissodactyla | 3 | 1 |
| Equidae | 3 | 1 |
| Perissodactyla | 3 | 1 |
| Perissodactyla | 3 | 1 |
| Perissodactyla | 3 | 1 |
| Perissodactyla | 3 | 1 |
| Perissodactyla | 3 | 1 |
| Perissodactyla | 3 | 1 |
| Perissodactyla | 3 | 1 |
| Equidae | 3 | 1 |
| Equidae | 3 | 1 |
| Perissodactyla | 3 | 1 |
| Hystricomorpha | 3 | 3 |
| Phocidae | 2 | 1 |
| Erinaceidae | 3 | 1 |
| Cercopithecidae | 3 | 1 |
| Mysticeti | 3 | 1 |
| Mysticeti | 3 | 1 |
| Mysticeti | 3 | 1 |
| Mysticeti | 3 | 1 |
| Bovidae | 3 | 1 |
| Pinnipedia | 3 | 1 |
| Pinnipedia | 3 | 1 |
| Felidae | 2 | 1 |
| Felidae | 2 | 1 |
| Felidae | 2 | 1 |
| Felidae | 2 | 1 |
| Hystricomorpha | 3 | 3 |
| Hystricomorpha | 3 | 3 |
| Lorisiformes | 3 | 1 |
| Lorisiformes | 3 | 1 |
| Eulipotyphla | 3 | 1 |
| Dermoptera | 2 | 2 |
| Pecora | 3 | 1 |

| | | |
|---|---|---|
| Giraffidae | 3 | 1 |
| Giraffidae | 4 | 1 |
| Pecora | 3 | 1 |
| Pecora | 3 | 1 |
| Pecora | 3 | 1 |
| Sciurinae | 4 | 2 |
| Gliridae | 3 | 1 |
| Odontoceti | 3 | 1 |
| Hominidae | 4 | 4 |
| Hominidae | 3 | 3 |
| Homininae | 3 | 1 |
| Muridae | 3 | 1 |
| Odontoceti | 3 | 1 |
| Odontoceti | 3 | 1 |
| Gliridae | 3 | 0 |
| Guloninae | 2 | 2 |
| Phocidae | 3 | 1 |
| Phocidae | 3 | 1 |
| Phocidae | 3 | 1 |
| Caniformia | 2 | 1 |
| Feliformia | 6 | 2 |
| Felidae | 3 | 1 |
| Hystricomorpha | 3 | 3 |
| Hystricomorpha | 3 | 3 |
| Hystricomorpha | 3 | 3 |
| Hyracoidea | 3 | 2 |
| Ancodonta | 3 | 1 |
| Ancodonta | 3 | 1 |
| Hippopotamidae | 3 | 1 |
| Rhinolophoidea | 3 | 1 |
| Rhinolophoidea | 3 | 1 |
| Hipposideridae | 3 | 1 |
| Hipposideridae | 3 | 1 |
| Rhinolophoidea | 3 | 1 |
| Bovidae | 3 | 1 |
| Hippotraginae | 3 | 1 |
| Cricetidae | 3 | 0 |
| Hominidae | 2 | 1 |
| Hominoidea | 3 | 2 |
| Feliformia | 3 | 1 |
| Hystricomorpha | 3 | 3 |
| Hystricomorpha | 3 | 3 |
| Sirenia | 2 | 0 |
| Muridae | 3 | 1 |
| Cervidae | 3 | 0 |
| Monachinae | 3 | 1 |
| Hominoidea | 3 | 1 |
| Hominoidea | 3 | 1 |

| | | |
|---|---:|---:|
| Hominoidea | 4 | 4 |
| Odontoceti | 2 | 1 |
| Hystricomorpha | 4 | 4 |
| Hystricomorpha | 5 | 5 |
| Yangochiroptera | 3 | 1 |
| Yangochiroptera | 3 | 1 |
| Xerinae | 3 | 1 |
| Xerinae | 3 | 1 |
| Xerinae | 3 | 1 |
| Lemuriformes | 3 | 3 |
| Odontoceti | 3 | 1 |
| Odontoceti | 3 | 1 |
| Dipodidae | 3 | 1 |
| Bovidae | 3 | 1 |
| Reduncinae | 3 | 1 |
| Odontoceti | 3 | 3 |
| Odontoceti | 3 | 3 |
| Odontoceti | 3 | 3 |
| Hystricomorpha | 2 | 2 |
| Atelidae | 3 | 0 |
| Tylopoda | 3 | 1 |
| Camelidae | 3 | 1 |
| Camelidae | 3 | 1 |
| Cricetidae | 3 | 1 |
| Cricetidae | 3 | 1 |
| Yangochiroptera | 3 | 3 |
| Yangochiroptera | 3 | 1 |
| Cricetidae | 3 | 1 |
| Cebidae | 3 | 2 |
| Cebidae | 3 | 2 |
| Cebidae | 3 | 2 |
| Felidae | 3 | 2 |
| Felidae | 2 | 1 |
| Monachinae | 3 | 1 |
| Phyllostomidae | 4 | 4 |
| Lagomorpha | 3 | 1 |
| Lagomorpha | 4 | 1 |
| Odontoceti | 2 | 2 |
| Odontoceti | 3 | 1 |
| Odontoceti | 3 | 1 |
| Odontoceti | 3 | 1 |
| Bovidae | 2 | 1 |
| Mustelidae | 2 | 2 |
| Muridae | 3 | 1 |
| Cercopithecidae | 3 | 1 |
| Phyllostomidae | 3 | 3 |
| Phyllostomidae | 3 | 3 |
| Lorisiformes | 4 | 4 |

| | | |
|---|---|---|
| Proboscidea | 3 | 0 |
| Proboscidea | 3 | 0 |
| Mustelidae | 2 | 2 |
| Caniformia | 3 | 1 |
| Caniformia | 3 | 1 |
| Caniformia | 3 | 1 |
| Felidae | 2 | 1 |
| Felidae | 2 | 1 |
| Felidae | 2 | 1 |
| Felidae | 3 | 1 |
| Cercopithecidae | 3 | 1 |
| Cercopithecidae | 3 | 1 |
| Cercopithecidae | 3 | 1 |
| Cercopithecidae | 3 | 1 |
| Cercopithecidae | 3 | 1 |
| Cercopithecidae | 3 | 1 |
| Cercopithecidae | 3 | 1 |
| Cercopithecidae | 3 | 1 |
| Cercopithecidae | 3 | 1 |
| Cercopithecidae | 3 | 1 |
| Cercopithecidae | 3 | 3 |
| Cercopithecidae | 3 | 1 |
| Cercopithecinae | 3 | 1 |
| Pteropodidae | 3 | 1 |
| Bovidae | 4 | 2 |
| Cercopithecidae | 3 | 1 |
| Cercopithecidae | 3 | 1 |
| Cercopithecidae | 3 | 1 |
| Pholidota | 3 | 3 |
| Pholidota | 3 | 3 |
| Pholidota | 3 | 3 |
| Xerinae | 3 | 1 |
| Xerinae | 3 | 1 |
| Xerinae | 3 | 1 |
| Xerinae | 2 | 1 |
| Marmotini | 3 | 1 |
| Xerinae | 3 | 1 |
| Xerinae | 3 | 1 |
| Xerinae | 3 | 1 |
| Mustelidae | 3 | 3 |
| Mustelidae | 3 | 3 |
| Mustelidae | 3 | 1 |
| Mustelidae | 3 | 1 |
| Mustelidae | 3 | 1 |
| Mustelidae | 3 | 1 |
| Mustelidae | 3 | 1 |
| Muridae | 3 | 1 |
| Muridae | 3 | 1 |

| | | |
| --- | --- | --- |
| Rhinolophoidea | 3 | 3 |
| Mysticeti | 3 | 1 |
| Mysticeti | 3 | 1 |
| Mustelidae | 3 | 1 |
| Mustelidae | 3 | 3 |
| Musteloidea | 3 | 3 |
| Muridae | 3 | 1 |
| Muridae | 3 | 1 |
| Cricetidae | 3 | 1 |
| Cricetidae | 3 | 1 |
| Odontoceti | 3 | 1 |
| Odontoceti | 3 | 1 |
| Odontoceti | 3 | 1 |
| Odontoceti | 3 | 1 |
| Odontoceti | 3 | 1 |
| Odontoceti | 3 | 1 |
| Odontoceti | 3 | 1 |
| Odontoceti | 3 | 1 |
| Lemuriformes | 3 | 3 |
| Lemuriformes | 5 | 5 |
| Lemuriformes | 3 | 3 |
| Lemuriformes | 3 | 3 |
| Lemuriformes | 5 | 5 |
| Lemuriformes | 3 | 3 |
| Lemuriformes | 3 | 3 |
| Muridae | 3 | 1 |
| Phyllostomidae | 3 | 1 |
| Phyllostomidae | 3 | 1 |
| Phyllostomidae | 3 | 1 |
| Cricetidae | 3 | 1 |
| Cricetidae | 3 | 1 |
| Cricetidae | 3 | 1 |
| Cricetidae | 3 | 1 |
| Cricetidae | 3 | 1 |
| Cricetidae | 3 | 1 |
| Cricetidae | 3 | 1 |
| Cricetidae | 3 | 1 |
| Cricetidae | 3 | 1 |
| Arvicolinae | 3 | 1 |
| Yangochiroptera | 3 | 1 |
| Yangochiroptera | 3 | 1 |
| Yangochiroptera | 3 | 1 |
| Yangochiroptera | 3 | 1 |
| Yangochiroptera | 3 | 1 |
| Yangochiroptera | 3 | 1 |
| Cercopithecidae | 3 | 1 |
| Monachinae | 3 | 1 |
| Monachinae | 3 | 1 |

| | | |
| --- | --- | --- |
| Lemuriformes | 3 | 3 |
| Lemuriformes | 3 | 3 |
| Eulipotyphla | 3 | 1 |
| Yangochiroptera | 3 | 3 |
| Yangochiroptera | 3 | 3 |
| Yangochiroptera | 3 | 3 |
| Yangochiroptera | 3 | 3 |
| Yangochiroptera | 3 | 3 |
| Yangochiroptera | 3 | 3 |
| Monachinae | 3 | 1 |
| Odontoceti | 3 | 1 |
| Odontoceti | 3 | 1 |
| Muroidea | 3 | 1 |
| Yangochiroptera | 3 | 3 |
| Yangochiroptera | 3 | 1 |
| Pecora | 3 | 1 |
| Pecora | 3 | 1 |
| Pecora | 4 | 1 |
| Pecora | 1 | 1 |
| Pecora | 3 | 1 |
| Feliformia | 3 | 1 |
| Cervidae | 3 | 1 |
| Cervidae | 2 | 1 |
| Cervidae | 3 | 1 |
| Cervidae | 3 | 1 |
| Cervidae | 3 | 1 |
| Cervidae | 3 | 1 |
| Cervidae | 3 | 1 |
| Yangochiroptera | 2 | 1 |
| Murinae | 3 | 1 |
| Murinae | 3 | 1 |
| Murinae | 3 | 1 |
| Murinae | 3 | 1 |
| Mus | 3 | 1 |
| Murinae | 3 | 1 |
| Murinae | 3 | 1 |
| Murinae | 3 | 1 |
| Sciuromorpha | 3 | 1 |
| Sciuromorpha | 3 | 1 |
| Mustelidae | 2 | 2 |
| Mustelidae | 3 | 3 |
| Mustelidae | 3 | 3 |
| Mustelidae | 3 | 3 |
| Mustelidae | 2 | 2 |
| Mustelidae | 2 | 2 |
| Mustelinae | 3 | 3 |
| Mustelinae | 3 | 3 |
| Mustelidae | 3 | 3 |

| | | |
|---|---|---|
| Mustelidae | 3 | 3 |
| Cricetidae | 3 | 1 |
| Cricetidae | 3 | 1 |
| Spalacidae | 3 | 0 |
| Spalacidae | 3 | 0 |
| Yangochiroptera | 3 | 1 |
| Yangochiroptera | 3 | 1 |
| Yangochiroptera | 3 | 1 |
| Yangochiroptera | 3 | 1 |
| Yangochiroptera | 3 | 1 |
| Yangochiroptera | 3 | 1 |
| Yangochiroptera | 3 | 1 |
| Yangochiroptera | 3 | 1 |
| Yangochiroptera | 3 | 0 |
| Yangochiroptera | 3 | 1 |
| Yangochiroptera | 2 | 1 |
| Yangochiroptera | 2 | 1 |
| Yangochiroptera | 2 | 1 |
| Yangochiroptera | 3 | 1 |
| Yangochiroptera | 3 | 1 |
| Yangochiroptera | 3 | 0 |
| Yangochiroptera | 3 | 0 |
| Yangochiroptera | 3 | 1 |
| Yangochiroptera | 3 | 1 |
| Yangochiroptera | 3 | 1 |
| Yangochiroptera | 3 | 1 |
| Yangochiroptera | 3 | 1 |
| Yangochiroptera | 3 | 1 |
| Yangochiroptera | 3 | 1 |
| Vermilingua | 4 | 1 |
| Bovidae | 3 | 0 |
| Antilopinae | 3 | 1 |
| Bovidae | 3 | 1 |
| Spalacidae | 3 | 1 |
| Cercopithecidae | 3 | 1 |
| Cercopithecidae | 3 | 1 |
| Musteloidea | 2 | 2 |
| Cricetidae | 3 | 1 |
| Cricetidae | 3 | 1 |
| Yangochiroptera | 3 | 1 |
| Yangochiroptera | 3 | 1 |
| Yangochiroptera | 3 | 1 |
| Felidae | 3 | 1 |
| Felidae | 3 | 1 |
| Mustelidae | 2 | 2 |
| Mustelidae | 2 | 2 |
| Monachinae | 3 | 1 |
| Monachinae | 3 | 1 |

| | | |
| --- | --- | --- |
| Odontoceti | 3 | 1 |
| Cricetidae | 3 | 0 |
| Cricetidae | 3 | 1 |
| Cricetidae | 2 | 0 |
| Bovidae | 3 | 1 |
| Bovidae | 3 | 1 |
| Tenrecidae | 3 | 1 |
| Bovidae | 3 | 1 |
| Yangochiroptera | 3 | 1 |
| Hominoidea | 3 | 3 |
| Hominoidea | 3 | 3 |
| Hominoidea | 3 | 3 |
| Yangochiroptera | 3 | 1 |
| Yangochiroptera | 3 | 1 |
| Yangochiroptera | 3 | 1 |
| Yangochiroptera | 3 | 1 |
| Yangochiroptera | 3 | 1 |
| Caniformia | 3 | 1 |
| Lorisiformes | 4 | 2 |
| Lorisiformes | 4 | 2 |
| Yangochiroptera | 3 | 1 |
| Lagomorpha | 4 | 4 |
| Lagomorpha | 4 | 0 |
| Lagomorpha | 2 | 1 |
| Hystricomorpha | 3 | 2 |
| Pinnipedia | 3 | 1 |
| Odobenidae | 3 | 1 |
| Cervidae | 3 | 1 |
| Odocoileinae | 3 | 1 |
| Cervidae | 3 | 3 |
| Cervidae | 3 | 1 |
| Cervidae | 3 | 1 |
| Pecora | 3 | 1 |
| Pecora | 3 | 1 |
| Cricetidae | 3 | 1 |
| Cricetidae | 3 | 1 |
| Cricetidae | 3 | 1 |
| Cricetidae | 3 | 1 |
| Cricetidae | 3 | 1 |
| Odontoceti | 3 | 1 |
| Bovidae | 2 | 1 |
| Bovidae | 3 | 1 |
| Dipodidae | 3 | 3 |
| Dipodidae | 3 | 3 |
| Tubulidentata | 3 | 1 |
| Orycteropodidae | 3 | 1 |
| Leporidae | 3 | 1 |
| Bovidae | 3 | 1 |

| | | |
|---|---|---|
| Bovidae | 3 | 1 |
| Pinnipedia | 3 | 1 |
| Felidae | 3 | 1 |
| Felidae | 3 | 1 |
| Caniformia | 3 | 0 |
| Lorisiformes | 3 | 1 |
| Lorisiformes | 3 | 1 |
| Xerinae | 3 | 1 |
| Bovidae | 3 | 1 |
| Bovidae | 3 | 1 |
| Caprinae | 3 | 1 |
| Bovidae | 3 | 1 |
| Bovidae | 3 | 1 |
| Bovidae | 3 | 1 |
| Bovidae | 3 | 1 |
| Caprinae | 3 | 1 |
| Bovidae | 3 | 1 |
| Bovidae | 3 | 1 |
| Muridae | 3 | 1 |
| Viverridae | 3 | 1 |
| Hominidae | 3 | 1 |
| Hominidae | 3 | 1 |
| Hominidae | 3 | 1 |
| Felidae | 3 | 1 |
| Felidae | 3 | 1 |
| Felidae | 3 | 1 |
| Felidae | 2 | 1 |
| Felidae | 3 | 1 |
| Felidae | 3 | 1 |
| Felidae | 3 | 1 |
| Felidae | 3 | 1 |
| Felidae | 3 | 1 |
| Felidae | 3 | 1 |
| Bovidae | 3 | 1 |
| Bovidae | 3 | 1 |
| Cercopithecidae | 3 | 1 |
| Cercopithecidae | 3 | 1 |
| Cercopithecidae | 3 | 1 |
| Cercopithecidae | 3 | 1 |
| Viverridae | 3 | 1 |
| Anomaluromorpha | 3 | 1 |
| Mustelidae | 2 | 2 |
| Odontoceti | 3 | 1 |
| Odontoceti | 3 | 1 |
| Perognathinae | 3 | 1 |
| Neotominae | 3 | 1 |
| Neotominae | 3 | 1 |
| Cricetidae | 3 | 1 |

| | | |
|---|---|---|
| Cricetidae | 2 | 0 |
| Cricetidae | 3 | 1 |
| Cricetidae | 3 | 1 |
| Neotominae | 3 | 1 |
| Neotominae | 3 | 1 |
| Neotominae | 3 | 1 |
| Cricetidae | 3 | 1 |
| Neotominae | 3 | 1 |
| Suina | 3 | 1 |
| Pholidota | 3 | 3 |
| Pholidota | 3 | 2 |
| Bovidae | 3 | 1 |
| Phocidae | 3 | 1 |
| Phocidae | 3 | 1 |
| Odontoceti | 3 | 1 |
| Odontoceti | 3 | 1 |
| Cricetidae | 5 | 1 |
| Cricetidae | 3 | 1 |
| Phyllostomidae | 2 | 2 |
| Phyllostomidae | 2 | 2 |
| Phyllostomidae | 3 | 1 |
| Cricetidae | 3 | 1 |
| Odontoceti | 3 | 1 |
| Odontoceti | 3 | 1 |
| Cercopithecidae | 3 | 1 |
| Yangochiroptera | 3 | 1 |
| Yangochiroptera | 3 | 1 |
| Yangochiroptera | 3 | 1 |
| Yangochiroptera | 3 | 1 |
| Yangochiroptera | 3 | 0 |
| Yangochiroptera | 3 | 0 |
| Yangochiroptera | 3 | 1 |
| Yangochiroptera | 3 | 1 |
| Yangochiroptera | 3 | 1 |
| Yangochiroptera | 3 | 1 |
| Yangochiroptera | 3 | 0 |
| Pitheciidae | 3 | 0 |
| Pitheciidae | 3 | 1 |
| Pitheciidae | 3 | 1 |
| Pitheciidae | 3 | 1 |
| Odontoceti | 3 | 0 |
| Odontoceti | 3 | 1 |
| Odontoceti | 3 | 1 |
| Phyllostomidae | 3 | 3 |
| Phyllostomidae | 5 | 5 |
| Yangochiroptera | 3 | 1 |
| Yangochiroptera | 3 | 1 |
| Pitheciidae | 2 | 1 |

| | | |
| --- | --- | --- |
| Pitheciidae | 2 | 1 |
| Hominidae | 3 | 1 |
| Hominidae | 3 | 1 |
| Hominidae | 3 | 1 |
| Hominidae | 3 | 1 |
| Odontoceti | 3 | 1 |
| Felidae | 3 | 1 |
| Felidae | 3 | 1 |
| Felidae | 2 | 1 |
| Bovidae | 4 | 1 |
| Hyracoidea | 2 | 2 |
| Musteloidea | 2 | 1 |
| Musteloidea | 2 | 1 |
| Lemuriformes | 3 | 3 |
| Hyaenidae | 3 | 1 |
| Muridae | 3 | 1 |
| Bovidae | 3 | 2 |
| Muridae | 3 | 1 |
| Muridae | 3 | 1 |
| Odontoceti | 3 | 1 |
| Odontoceti | 3 | 1 |
| Bovidae | 3 | 1 |
| Sciurinae | 3 | 1 |
| Yangochiroptera | 3 | 3 |
| Yangochiroptera | 3 | 3 |
| Mormoopidae | 3 | 3 |
| Mustelidae | 2 | 2 |
| Pteropodidae | 3 | 1 |
| Pteropodidae | 3 | 1 |
| Pteropodidae | 3 | 1 |
| Pteropodidae | 3 | 1 |
| Pteropodidae | 3 | 3 |
| Pteropodidae | 3 | 1 |
| Pteropodidae | 3 | 1 |
| Felidae | 3 | 1 |
| Felidae | 3 | 1 |
| Phocidae | 3 | 1 |
| Phocinae | 3 | 1 |
| Phocidae | 3 | 1 |
| Phocidae | 3 | 1 |
| Cercopithecidae | 3 | 1 |
| Cercopithecidae | 3 | 1 |
| Odocoileinae | 3 | 1 |
| Odocoileinae | 3 | 1 |
| Bovidae | 4 | 1 |
| Muridae | 3 | 1 |
| Muridae | 3 | 1 |
| Bovidae | 3 | 1 |

| | | |
|---|---|---|
| Neotominae | 3 | 1 |
| Muridae | 3 | 1 |
| Muridae | 3 | 1 |
| Perissodactyla | 6 | 2 |
| Rhinolophidae | 3 | 1 |
| Rhinolophidae | 3 | 1 |
| Rhinolophidae | 3 | 1 |
| Rhinolophidae | 3 | 1 |
| Rhinolophidae | 3 | 1 |
| Rhinolophidae | 3 | 1 |
| Rhinolophidae | 3 | 1 |
| Rhinolophidae | 3 | 1 |
| Rhinolophidae | 3 | 1 |
| Rhinolophidae | 3 | 1 |
| Rhinolophidae | 3 | 1 |
| Rhinolophidae | 3 | 1 |
| Rhinolophidae | 3 | 1 |
| Rhinolophidae | 3 | 0 |
| Cercopithecidae | 3 | 1 |
| Cercopithecidae | 3 | 1 |
| Cercopithecidae | 3 | 1 |
| Cercopithecidae | 3 | 1 |
| Rhinolophoidea | 3 | 1 |
| Rhinolophoidea | 3 | 1 |
| Rhinolophoidea | 3 | 1 |
| Spalacidae | 3 | 1 |
| Muridae | 3 | 1 |
| Macroscelidea | 3 | 1 |
| Macroscelidea | 3 | 1 |
| Muridae | 3 | 1 |
| Emballonuridae | 3 | 3 |
| Emballonuridae | 3 | 3 |
| Pteropodidae | 3 | 1 |
| Pteropodidae | 3 | 1 |
| Pteropodidae | 3 | 1 |
| Pteropodidae | 3 | 1 |
| Cervinae | 3 | 1 |
| Bovidae | 3 | 1 |
| Cervidae | 3 | 1 |
| Emballonuridae | 3 | 1 |
| Emballonuridae | 3 | 1 |
| Odontoceti | 3 | 1 |
| Odontoceti | 3 | 1 |
| Cebidae | 3 | 3 |
| Cebidae | 3 | 3 |
| Cebidae | 3 | 3 |
| Bovidae | 3 | 2 |
| Dipodidae | 3 | 2 |

| | | |
|---|---|---|
| Cebidae | 2 | 2 |
| Cebidae | 2 | 1 |
| Eulipotyphla | 3 | 1 |
| Eulipotyphla | 3 | 1 |
| Sciurinae | 3 | 1 |
| Sciurinae | 3 | 1 |
| Sciurinae | 3 | 0 |
| Sciurinae | 3 | 1 |
| Cricetidae | 3 | 1 |
| Soricidae | 3 | 1 |
| Cercopithecidae | 3 | 1 |
| Dipodidae | 2 | 1 |
| Cricetidae | 2 | 1 |
| Cricetidae | 2 | 1 |
| Pholidota | 3 | 3 |
| Eulipotyphla | 3 | 1 |
| Soricidae | 3 | 1 |
| Soricidae | 3 | 1 |
| Soricidae | 3 | 1 |
| Soricidae | 3 | 1 |
| Soricidae | 2 | 0 |
| Soricidae | 3 | 1 |
| Soricidae | 3 | 1 |
| Odontoceti | 2 | 2 |
| Caniformia | 3 | 1 |
| Xerinae | 3 | 1 |
| Xerinae | 3 | 0 |
| Musteloidea | 3 | 3 |
| Musteloidea | 3 | 3 |
| Odontoceti | 3 | 1 |
| Odontoceti | 2 | 1 |
| Odontoceti | 3 | 1 |
| Odontoceti | 3 | 1 |
| Delphinidae | 2 | 2 |
| Odontoceti | 3 | 1 |
| Phyllostomidae | 3 | 3 |
| Phyllostomidae | 3 | 3 |
| Phyllostomidae | 3 | 3 |
| Soricidae | 3 | 1 |
| Soricidae | 3 | 1 |
| Feliformia | 3 | 1 |
| Suina | 3 | 1 |
| Suina | 3 | 1 |
| Suina | 3 | 1 |
| Bovidae | 4 | 2 |
| Lagomorpha | 3 | 1 |
| Lagomorpha | 3 | 1 |
| Hominoidea | 3 | 3 |

| | | |
|---|---|---|
| Hominoidea | 3 | 3 |
| Bovidae | 3 | 1 |
| Yangochiroptera | 3 | 3 |
| Yangochiroptera | 3 | 3 |
| Eulipotyphla | 3 | 1 |
| Eulipotyphla | 3 | 1 |
| Eulipotyphla | 3 | 1 |
| Vermilingua | 4 | 2 |
| Xerinae | 3 | 3 |
| Xerinae | 3 | 1 |
| Perissodactyla | 3 | 1 |
| Perissodactyla | 3 | 1 |
| Perissodactyla | 3 | 1 |
| Perissodactyla | 3 | 1 |
| Perissodactyla | 3 | 1 |
| Perissodactyla | 3 | 1 |
| Taxidiinae | 3 | 1 |
| Tenrecidae | 3 | 1 |
| Tenrecidae | 3 | 1 |
| Tenrecidae | 3 | 1 |
| Tenrecidae | 3 | 1 |
| Cercopithecidae | 3 | 1 |
| Castorimorpha | 2 | 2 |
| Castorimorpha | 2 | 2 |
| Muridae | 3 | 1 |
| Muridae | 3 | 1 |
| Muridae | 3 | 1 |
| Cingulata | 3 | 1 |
| Phyllostomidae | 3 | 3 |
| Phyllostomidae | 3 | 3 |
| Cercopithecidae | 3 | 1 |
| Cercopithecidae | 3 | 1 |
| Colobinae | 3 | 1 |
| Cercopithecidae | 3 | 1 |
| Bovinae | 2 | 1 |
| Bovidae | 2 | 1 |
| Bovidae | 2 | 1 |
| Bovidae | 2 | 1 |
| Tragulina | 3 | 1 |
| Tragulina | 3 | 1 |
| Caniformia | 3 | 3 |
| Caniformia | 3 | 3 |
| Sirenia | 3 | 1 |
| Sirenia | 3 | 1 |
| Sirenia | 3 | 1 |
| Scandentia | 3 | 1 |
| Odontoceti | 3 | 1 |
| Odontoceti | 3 | 1 |

| | | |
|---|---|---|
| Yangochiroptera | 3 | 1 |
| Muroidea | 3 | 1 |
| Xerinae | 2 | 1 |
| Xerinae | 2 | 1 |
| Xerinae | 3 | 1 |
| Caniformia | 3 | 1 |
| Muridae | 3 | 1 |
| Eulipotyphla | 3 | 1 |
| Caniformia | 2 | 1 |
| Caniformia | 2 | 1 |
| Caniformia | 2 | 1 |
| Caniformia | 2 | 1 |
| Ursidae | 2 | 1 |
| Feliformia | 3 | 1 |
| Yangochiroptera | 3 | 1 |
| Yangochiroptera | 3 | 1 |
| Yangochiroptera | 3 | 1 |
| Tylopoda | 3 | 1 |
| Tylopoda | 3 | 1 |
| Camelidae | 3 | 1 |
| Camelidae | 3 | 1 |
| Caniformia | 3 | 2 |
| Caniformia | 3 | 2 |
| Caniformia | 3 | 1 |
| Caniformia | 3 | 1 |
| Caniformia | 3 | 1 |
| Lorisiformes | 4 | 2 |
| Xerinae | 3 | 1 |
| Xerinae | 3 | 1 |
| Pinnipedia | 3 | 1 |
| Pinnipedia | 3 | 1 |
| Dipodidae | 3 | 0 |
| Odontoceti | 2 | 0 |
| Bovidae | 2 | 1 |
| Callitrichinae | 2 | 1 |
| Lagomorpha | 4 | 1 |
| Lagomorpha | 4 | 1 |
| Lagomorpha | 4 | 1 |
| Lagomorpha | 4 | 1 |
| Lagomorpha | 4 | 1 |
| Lagomorpha | 4 | 1 |
| Lagomorpha | 4 | 1 |
| Lagomorpha | 4 | 1 |
| Lagomorpha | 4 | 1 |
| Lagomorpha | 4 | 1 |
| Lagomorpha | 4 | 1 |
| Soricidae | 1 | 1 |
| Hystricomorpha | 1 | 1 |

| | | |
| --- | --- | --- |
| Hystricomorpha | 1 | 1 |
| Odontoceti | 2 | 2 |
| Odontoceti | 2 | 2 |
| Hystricomorpha | 1 | 1 |
| Lutrinae | 1 | 1 |
| Lemuriformes | 1 | 1 |
| Lemuriformes | 1 | 1 |
| Lemuriformes | 1 | 1 |
| Lemuridae | 1 | 1 |
| Lemuriformes | 1 | 1 |
| Lemuriformes | 1 | 1 |
| Lemuriformes | 1 | 1 |
| Phyllostomidae | 1 | 1 |
| Phyllostomidae | 1 | 1 |
| Castorimorpha | 1 | 1 |
| Lemuriformes | 1 | 1 |
| Lemuriformes | 1 | 1 |
| Lemuriformes | 1 | 1 |
| Rhinolophoidea | 1 | 1 |
| Rhinolophoidea | 1 | 1 |
| Phyllostomidae | 1 | 1 |
| Xerinae | 1 | 1 |
| Yangochiroptera | 1 | 1 |
| Hystricomorpha | 1 | 1 |
| Hystricomorpha | 1 | 1 |
| Pitheciidae | 1 | 1 |
| Pitheciidae | 1 | 1 |
| Pitheciidae | 2 | 1 |
| Pitheciidae | 1 | 1 |
| Pitheciidae | 1 | 1 |
| Pitheciidae | 1 | 1 |
| Pitheciidae | 1 | 1 |
| Pitheciidae | 1 | 1 |
| Musteloidea | 1 | 1 |
| Hyracoidea | 1 | 1 |
| Lemuriformes | 1 | 1 |
| Cebidae | 1 | 1 |
| Saimiriinae | 1 | 1 |
| Saimiriinae | 1 | 1 |
| Cebidae | 1 | 1 |
| Hystricomorpha | 1 | 1 |
| Cingulata | 1 | 1 |
| Canidae | 1 | 1 |
| Lemuriformes | 1 | 1 |
| Diprotodontia | 1 | 0 |
| Paucituberculata | 1 | 0 |
| Diprotodontia | 1 | 0 |
| Diprotodontia | 1 | 0 |

| | | |
| --- | --- | --- |
| Ancodonta | 0 | 0 |
| Cercopithecidae | 0 | 0 |
| Dasyuromorphia | 0 | 0 |
| Dasyuromorphia | 0 | 0 |
| Dasyuromorphia | 0 | 0 |
| Dasyuromorphia | 0 | 0 |
| Dasyuromorphia | 0 | 0 |
| Dasyuromorphia | 0 | 0 |
| Dasyuromorphia | 0 | 0 |
| Didelphidae | 0 | 0 |
| Didelphidae | 0 | 0 |
| Diprotodontia | 0 | 0 |
| Diprotodontia | 0 | 0 |
| Diprotodontia | 0 | 0 |
| Diprotodontia | 0 | 0 |
| Macroscelidea | 3 | 1 |
| Microbiotheria | 0 | 0 |
| Monotremata | 0 | 0 |
| Monotremata | 0 | 0 |
| Peramelemorphia | 0 | 0 |
| Pitheciidae | 0 | 0 |
| Potoroidae | 0 | 0 |

| pseudogene | n_fully_intact | all_lost | all_not_fully_intact |
| --- | ---: | --- | --- |
| INTACT | 2 | NO | NO |
| INTACT | 2 | NO | NO |
| INTACT | 2 | NO | NO |
| INTACT | 2 | NO | NO |
| INTACT | 2 | NO | NO |
| INTACT | 2 | NO | NO |
| INTACT | 2 | NO | NO |
| INTACT | 2 | NO | NO |
| INTACT | 2 | NO | NO |
| INTACT | 2 | NO | NO |
| INTACT | 2 | NO | NO |
| PSEUDOGENE | 0 | YES | YES |
| PSEUDOGENE | 0 | YES | YES |
| INTACT | 2 | NO | NO |
| INTACT | 2 | NO | NO |
| PSEUDOGENE | 0 | YES | YES |
| PSEUDOGENE | 0 | YES | YES |
| INTACT | 1 | NO | NO |
| INTACT | 2 | NO | NO |
| INTACT | 1 | NO | NO |
| INTACT | 2 | NO | NO |
| INTACT | 2 | NO | NO |
| INTACT | 3 | NO | NO |
| INTACT | 2 | NO | NO |
| PSEUDOGENE | 0 | YES | YES |
| INTACT | 2 | NO | NO |
| INTACT | 2 | NO | NO |
| INTACT | 2 | NO | NO |
| PSEUDOGENE | 0 | YES | YES |
| PSEUDOGENE | 0 | YES | YES |
| INTACT | 2 | NO | NO |
| INTACT | 2 | NO | NO |
| INTACT | 2 | NO | NO |
| INTACT | 2 | NO | NO |
| INTACT | 2 | NO | NO |
| PSEUDOGENE | 0 | YES | YES |
| INTACT | 2 | NO | NO |
| INTACT | 2 | NO | NO |
| PSEUDOGENE | 0 | YES | YES |
| PSEUDOGENE | 0 | YES | YES |
| PSEUDOGENE | 0 | YES | YES |
| PSEUDOGENE | 0 | YES | YES |
| PSEUDOGENE | 0 | YES | YES |
| PSEUDOGENE | 0 | YES | YES |
| INTACT | 2 | NO | NO |
| INTACT | 2 | NO | NO |
| INTACT | 2 | NO | NO |

| | | | |
|---|---|---|---|
| PSEUDOGENE | 0 | YES | YES |
| PSEUDOGENE | 0 | YES | YES |
| INTACT | 3 | NO | NO |
| INTACT | 2 | NO | NO |
| PSEUDOGENE | 0 | YES | YES |
| INTACT | 3 | NO | NO |
| INTACT | 3 | NO | NO |
| INTACT | 3 | NO | NO |
| INTACT | 3 | NO | NO |
| INTACT | 3 | NO | NO |
| INTACT | 2 | NO | NO |
| INTACT | 2 | NO | NO |
| INTACT | 2 | NO | NO |
| INTACT | 2 | NO | NO |
| INTACT | 2 | NO | NO |
| INTACT | 2 | NO | NO |
| INTACT | 2 | NO | NO |
| INTACT | 2 | NO | NO |
| INTACT | 2 | NO | NO |
| INTACT | 2 | NO | NO |
| INTACT | 2 | NO | NO |
| INTACT | 2 | NO | NO |
| INTACT | 2 | NO | NO |
| INTACT | 2 | NO | NO |
| INTACT | 2 | NO | NO |
| INTACT | 2 | NO | NO |
| INTACT | 2 | NO | NO |
| INTACT | 1 | NO | NO |
| INTACT | 1 | NO | NO |
| PSEUDOGENE | 0 | YES | YES |
| INTACT | 2 | NO | NO |
| INTACT | 2 | NO | NO |
| INTACT | 2 | NO | NO |
| INTACT | 1 | NO | NO |
| INTACT | 3 | NO | NO |
| INTACT | 2 | NO | NO |
| INTACT | 2 | NO | NO |
| INTACT | 2 | NO | NO |
| INTACT | 3 | NO | NO |
| INTACT | 3 | NO | NO |
| INTACT | 2 | NO | NO |
| INTACT | 2 | NO | NO |
| INTACT | 2 | NO | NO |
| INTACT | 1 | NO | NO |
| INTACT | 2 | NO | NO |
| INTACT | 3 | NO | NO |
| INTACT | 2 | NO | NO |
| INTACT | 2 | NO | NO |

| | | | |
|---|---|---|---|
| INTACT | 2 | NO | NO |
| INTACT | 2 | NO | NO |
| INTACT | 2 | NO | NO |
| INTACT | 2 | NO | NO |
| INTACT | 2 | NO | NO |
| INTACT | 2 | NO | NO |
| INTACT | 2 | NO | NO |
| PSEUDOGENE | 0 | YES | YES |
| PSEUDOGENE | 1 | NO | NO |
| PSEUDOGENE | 1 | NO | NO |
| PSEUDOGENE | 1 | NO | NO |
| INTACT | 2 | NO | NO |
| INTACT | 2 | NO | NO |
| INTACT | 2 | NO | NO |
| INTACT | 2 | NO | NO |
| INTACT | 2 | NO | NO |
| INTACT | 2 | NO | NO |
| INTACT | 2 | NO | NO |
| INTACT | 2 | NO | NO |
| INTACT | 2 | NO | NO |
| INTACT | 2 | NO | NO |
| PSEUDOGENE | 0 | YES | YES |
| INTACT | 2 | NO | NO |
| PSEUDOGENE | 0 | YES | YES |
| PSEUDOGENE | 0 | YES | YES |
| INTACT | 2 | NO | NO |
| INTACT | 2 | NO | NO |
| INTACT | 2 | NO | NO |
| INTACT | 2 | NO | NO |
| INTACT | 2 | NO | NO |
| INTACT | 2 | NO | NO |
| INTACT | 2 | NO | NO |
| PSEUDOGENE | 0 | YES | YES |
| INTACT | 2 | NO | NO |
| INTACT | 2 | NO | NO |
| INTACT | 2 | NO | NO |
| INTACT | 3 | NO | NO |
| INTACT | 3 | NO | NO |
| INTACT | 2 | NO | NO |
| INTACT | 2 | NO | NO |
| INTACT | 2 | NO | NO |
| PSEUDOGENE | 0 | YES | YES |
| PSEUDOGENE | 0 | YES | YES |
| INTACT | 1 | NO | NO |
| INTACT | 1 | NO | NO |
| INTACT | 1 | NO | NO |
| INTACT | 1 | NO | NO |
| INTACT | 2 | NO | NO |

| | | | |
| --- | --- | --- | --- |
| INTACT | 2 | NO | NO |
| PSEUDOGENE | 0 | YES | YES |
| PSEUDOGENE | 0 | YES | YES |
| PSEUDOGENE | 1 | NO | NO |
| PSEUDOGENE | 0 | YES | YES |
| PSEUDOGENE | 0 | YES | YES |
| PSEUDOGENE | 0 | YES | YES |
| INTACT | 2 | NO | NO |
| INTACT | 2 | NO | NO |
| INTACT | 2 | NO | NO |
| INTACT | 2 | NO | NO |
| INTACT | 2 | NO | NO |
| INTACT | 2 | NO | NO |
| INTACT | 2 | NO | NO |
| INTACT | 2 | NO | NO |
| INTACT | 2 | NO | NO |
| INTACT | 2 | NO | NO |
| INTACT | 3 | NO | NO |
| INTACT | 2 | NO | NO |
| INTACT | 2 | NO | NO |
| INTACT | 2 | NO | NO |
| INTACT | 2 | NO | NO |
| INTACT | 2 | NO | NO |
| INTACT | 2 | NO | NO |
| INTACT | 2 | NO | NO |
| PSEUDOGENE | 0 | YES | YES |
| PSEUDOGENE | 0 | YES | YES |
| PSEUDOGENE | 0 | YES | YES |
| PSEUDOGENE | 0 | YES | YES |
| PSEUDOGENE | 0 | YES | YES |
| PSEUDOGENE | 1 | NO | NO |
| INTACT | 2 | NO | NO |
| INTACT | 2 | NO | NO |
| INTACT | 2 | NO | NO |
| INTACT | 2 | NO | NO |
| INTACT | 2 | NO | NO |
| INTACT | 2 | NO | NO |
| INTACT | 2 | NO | NO |
| INTACT | 2 | NO | NO |
| INTACT | 2 | NO | NO |
| INTACT | 2 | NO | NO |
| INTACT | 2 | NO | NO |
| PSEUDOGENE | 0 | YES | YES |
| INTACT | 3 | NO | NO |
| INTACT | 2 | NO | NO |
| INTACT | 2 | NO | NO |
| PSEUDOGENE | 0 | YES | YES |
| INTACT | 2 | NO | NO |

| | | | |
| --- | ---: | --- | --- |
| INTACT | 2 | NO | NO |
| INTACT | 2 | NO | NO |
| INTACT | 2 | NO | NO |
| INTACT | 2 | NO | NO |
| INTACT | 4 | NO | NO |
| INTACT | 2 | NO | NO |
| INTACT | 2 | NO | NO |
| INTACT | 2 | NO | NO |
| INTACT | 2 | NO | NO |
| INTACT | 2 | NO | NO |
| INTACT | 2 | NO | NO |
| INTACT | 2 | NO | NO |
| INTACT | 0 | NO | YES |
| INTACT | 2 | NO | NO |
| INTACT | 2 | NO | NO |
| INTACT | 2 | NO | NO |
| INTACT | 2 | NO | NO |
| INTACT | 2 | NO | NO |
| INTACT | 2 | NO | NO |
| INTACT | 2 | NO | NO |
| INTACT | 2 | NO | NO |
| PSEUDOGENE | 0 | YES | YES |
| INTACT | 1 | NO | NO |
| INTACT | 1 | NO | NO |
| INTACT | 2 | NO | NO |
| INTACT | 2 | NO | NO |
| INTACT | 2 | NO | NO |
| INTACT | 2 | NO | NO |
| PSEUDOGENE | 0 | YES | YES |
| PSEUDOGENE | 0 | YES | YES |
| INTACT | 2 | NO | NO |
| INTACT | 2 | NO | NO |
| INTACT | 2 | NO | NO |
| INTACT | 2 | NO | NO |
| INTACT | 2 | NO | NO |
| INTACT | 2 | NO | NO |
| INTACT | 2 | NO | NO |
| INTACT | 1 | NO | NO |
| INTACT | 1 | NO | NO |
| INTACT | 1 | NO | NO |
| INTACT | 1 | NO | NO |
| INTACT | 2 | NO | NO |
| PSEUDOGENE | 0 | YES | YES |
| INTACT | 2 | NO | NO |
| INTACT | 2 | NO | NO |
| INTACT | 2 | NO | NO |
| INTACT | 3 | NO | NO |
| INTACT | 2 | NO | NO |

| | | | |
|---|---|---|---|
| INTACT | 2 | NO | NO |
| INTACT | 3 | NO | NO |
| PSEUDOGENE | 0 | YES | YES |
| INTACT | 2 | NO | NO |
| INTACT | 3 | NO | NO |
| INTACT | 3 | NO | NO |
| INTACT | 2 | NO | NO |
| INTACT | 2 | NO | NO |
| INTACT | 2 | NO | NO |
| PSEUDOGENE | 0 | YES | YES |
| INTACT | 2 | NO | NO |
| INTACT | 2 | NO | NO |
| INTACT | 2 | NO | NO |
| INTACT | 2 | NO | NO |
| INTACT | 2 | NO | NO |
| INTACT | 2 | NO | NO |
| INTACT | 2 | NO | NO |
| INTACT | 2 | NO | NO |
| INTACT | 2 | NO | NO |
| INTACT | 2 | NO | NO |
| INTACT | 2 | NO | NO |
| INTACT | 2 | NO | NO |
| INTACT | 2 | NO | NO |
| INTACT | 2 | NO | NO |
| INTACT | 2 | NO | NO |
| INTACT | 2 | NO | NO |
| PSEUDOGENE | 0 | YES | YES |
| INTACT | 1 | NO | NO |
| INTACT | 2 | NO | NO |
| INTACT | 2 | NO | NO |
| INTACT | 2 | NO | NO |
| INTACT | 2 | NO | NO |
| INTACT | 2 | NO | NO |
| INTACT | 2 | NO | NO |
| INTACT | 2 | NO | NO |
| INTACT | 2 | NO | NO |
| INTACT | 2 | NO | NO |
| INTACT | 1 | NO | NO |
| INTACT | 1 | NO | NO |
| INTACT | 1 | NO | NO |
| INTACT | 1 | NO | NO |
| PSEUDOGENE | 0 | YES | YES |
| PSEUDOGENE | 0 | YES | YES |
| INTACT | 2 | NO | NO |
| INTACT | 2 | NO | NO |
| INTACT | 2 | NO | NO |
| PSEUDOGENE | 0 | YES | YES |
| INTACT | 2 | NO | NO |

| | | | |
| --- | --- | --- | --- |
| INTACT | 2 | NO | NO |
| INTACT | 3 | NO | NO |
| INTACT | 2 | NO | NO |
| INTACT | 2 | NO | NO |
| INTACT | 2 | NO | NO |
| INTACT | 2 | NO | NO |
| INTACT | 2 | NO | NO |
| INTACT | 2 | NO | NO |
| PSEUDOGENE | 0 | YES | YES |
| PSEUDOGENE | 0 | YES | YES |
| INTACT | 2 | NO | NO |
| INTACT | 2 | NO | NO |
| INTACT | 2 | NO | NO |
| INTACT | 2 | NO | NO |
| INTACT | 3 | NO | NO |
| PSEUDOGENE | 0 | YES | YES |
| INTACT | 2 | NO | NO |
| INTACT | 2 | NO | NO |
| INTACT | 2 | NO | NO |
| INTACT | 1 | NO | NO |
| INTACT | 4 | NO | NO |
| INTACT | 2 | NO | NO |
| PSEUDOGENE | 0 | YES | YES |
| PSEUDOGENE | 0 | YES | YES |
| PSEUDOGENE | 0 | YES | YES |
| INTACT | 1 | NO | NO |
| INTACT | 2 | NO | NO |
| INTACT | 2 | NO | NO |
| INTACT | 2 | NO | NO |
| INTACT | 2 | NO | NO |
| INTACT | 2 | NO | NO |
| INTACT | 2 | NO | NO |
| INTACT | 2 | NO | NO |
| INTACT | 2 | NO | NO |
| INTACT | 2 | NO | NO |
| INTACT | 2 | NO | NO |
| INTACT | 3 | NO | NO |
| INTACT | 1 | NO | NO |
| INTACT | 1 | NO | NO |
| INTACT | 2 | NO | NO |
| PSEUDOGENE | 0 | YES | YES |
| PSEUDOGENE | 0 | YES | YES |
| INTACT | 2 | NO | NO |
| INTACT | 2 | NO | NO |
| INTACT | 3 | NO | NO |
| INTACT | 2 | NO | NO |
| INTACT | 2 | NO | NO |
| INTACT | 2 | NO | NO |

| | | | |
| --- | --- | --- | --- |
| PSEUDOGENE | 0 | YES | YES |
| INTACT | 1 | NO | NO |
| PSEUDOGENE | 0 | YES | YES |
| PSEUDOGENE | 0 | YES | YES |
| INTACT | 2 | NO | NO |
| INTACT | 2 | NO | NO |
| INTACT | 2 | NO | NO |
| INTACT | 2 | NO | NO |
| INTACT | 2 | NO | NO |
| PSEUDOGENE | 0 | YES | YES |
| INTACT | 2 | NO | NO |
| INTACT | 2 | NO | NO |
| INTACT | 2 | NO | NO |
| INTACT | 2 | NO | NO |
| INTACT | 2 | NO | NO |
| PSEUDOGENE | 0 | YES | YES |
| PSEUDOGENE | 0 | YES | YES |
| PSEUDOGENE | 0 | YES | YES |
| PSEUDOGENE | 0 | YES | YES |
| INTACT | 3 | NO | NO |
| INTACT | 2 | NO | NO |
| INTACT | 2 | NO | NO |
| INTACT | 2 | NO | NO |
| INTACT | 2 | NO | NO |
| INTACT | 2 | NO | NO |
| PSEUDOGENE | 0 | YES | YES |
| INTACT | 2 | NO | NO |
| INTACT | 2 | NO | NO |
| PSEUDOGENE | 1 | NO | NO |
| PSEUDOGENE | 1 | NO | NO |
| PSEUDOGENE | 1 | NO | NO |
| INTACT | 1 | NO | NO |
| INTACT | 1 | NO | NO |
| INTACT | 2 | NO | NO |
| PSEUDOGENE | 0 | YES | YES |
| INTACT | 2 | NO | NO |
| INTACT | 3 | NO | NO |
| PSEUDOGENE | 0 | YES | YES |
| INTACT | 2 | NO | NO |
| INTACT | 2 | NO | NO |
| INTACT | 2 | NO | NO |
| INTACT | 1 | NO | NO |
| PSEUDOGENE | 0 | YES | YES |
| INTACT | 2 | NO | NO |
| INTACT | 2 | NO | NO |
| PSEUDOGENE | 0 | YES | YES |
| PSEUDOGENE | 0 | YES | YES |
| PSEUDOGENE | 0 | YES | YES |

| | | | |
|---|---|---|---|
| INTACT | 3 | NO | NO |
| INTACT | 3 | NO | NO |
| PSEUDOGENE | 0 | YES | YES |
| INTACT | 2 | NO | NO |
| INTACT | 2 | NO | NO |
| INTACT | 2 | NO | NO |
| INTACT | 1 | NO | NO |
| INTACT | 1 | NO | NO |
| INTACT | 1 | NO | NO |
| INTACT | 2 | NO | NO |
| INTACT | 2 | NO | NO |
| INTACT | 2 | NO | NO |
| INTACT | 2 | NO | NO |
| INTACT | 2 | NO | NO |
| INTACT | 2 | NO | NO |
| INTACT | 2 | NO | NO |
| INTACT | 2 | NO | NO |
| INTACT | 2 | NO | NO |
| INTACT | 2 | NO | NO |
| INTACT | 2 | NO | NO |
| PSEUDOGENE | 0 | YES | YES |
| INTACT | 2 | NO | NO |
| INTACT | 2 | NO | NO |
| INTACT | 2 | NO | NO |
| INTACT | 2 | NO | NO |
| INTACT | 2 | NO | NO |
| INTACT | 2 | NO | NO |
| INTACT | 2 | NO | NO |
| PSEUDOGENE | 0 | YES | YES |
| PSEUDOGENE | 0 | YES | YES |
| PSEUDOGENE | 0 | YES | YES |
| INTACT | 2 | NO | NO |
| INTACT | 2 | NO | NO |
| INTACT | 2 | NO | NO |
| INTACT | 1 | NO | NO |
| INTACT | 2 | NO | NO |
| INTACT | 2 | NO | NO |
| INTACT | 2 | NO | NO |
| INTACT | 2 | NO | NO |
| PSEUDOGENE | 0 | YES | YES |
| PSEUDOGENE | 0 | YES | YES |
| INTACT | 2 | NO | NO |
| INTACT | 2 | NO | NO |
| INTACT | 2 | NO | NO |
| INTACT | 2 | NO | NO |
| INTACT | 2 | NO | NO |
| INTACT | 2 | NO | NO |
| INTACT | 2 | NO | NO |

| | | | |
| --- | ---: | --- | --- |
| PSEUDOGENE | 0 | YES | YES |
| INTACT | 2 | NO | NO |
| INTACT | 2 | NO | NO |
| INTACT | 2 | NO | NO |
| PSEUDOGENE | 0 | YES | YES |
| PSEUDOGENE | 0 | YES | YES |
| INTACT | 2 | NO | NO |
| INTACT | 2 | NO | NO |
| INTACT | 2 | NO | NO |
| INTACT | 2 | NO | NO |
| INTACT | 2 | NO | NO |
| INTACT | 2 | NO | NO |
| INTACT | 2 | NO | NO |
| INTACT | 2 | NO | NO |
| INTACT | 2 | NO | NO |
| INTACT | 2 | NO | NO |
| INTACT | 2 | NO | NO |
| INTACT | 2 | NO | NO |
| PSEUDOGENE | 0 | YES | YES |
| PSEUDOGENE | 0 | YES | YES |
| PSEUDOGENE | 0 | YES | YES |
| PSEUDOGENE | 0 | YES | YES |
| PSEUDOGENE | 0 | YES | YES |
| PSEUDOGENE | 0 | YES | YES |
| PSEUDOGENE | 0 | YES | YES |
| INTACT | 2 | NO | NO |
| INTACT | 2 | NO | NO |
| INTACT | 2 | NO | NO |
| INTACT | 2 | NO | NO |
| INTACT | 2 | NO | NO |
| INTACT | 2 | NO | NO |
| INTACT | 2 | NO | NO |
| INTACT | 2 | NO | NO |
| INTACT | 2 | NO | NO |
| INTACT | 2 | NO | NO |
| INTACT | 2 | NO | NO |
| INTACT | 2 | NO | NO |
| INTACT | 2 | NO | NO |
| INTACT | 2 | NO | NO |
| INTACT | 2 | NO | NO |
| INTACT | 2 | NO | NO |
| INTACT | 2 | NO | NO |
| INTACT | 2 | NO | NO |
| INTACT | 2 | NO | NO |
| INTACT | 2 | NO | NO |
| INTACT | 2 | NO | NO |
| INTACT | 2 | NO | NO |
| INTACT | 2 | NO | NO |

| | | | |
|---|---|---|---|
| PSEUDOGENE | 0 | YES | YES |
| PSEUDOGENE | 0 | YES | YES |
| INTACT | 2 | NO | NO |
| PSEUDOGENE | 0 | YES | YES |
| PSEUDOGENE | 0 | YES | YES |
| PSEUDOGENE | 0 | YES | YES |
| PSEUDOGENE | 0 | YES | YES |
| PSEUDOGENE | 0 | YES | YES |
| PSEUDOGENE | 0 | YES | YES |
| INTACT | 2 | NO | NO |
| INTACT | 2 | NO | NO |
| INTACT | 2 | NO | NO |
| INTACT | 2 | NO | NO |
| PSEUDOGENE | 0 | YES | YES |
| INTACT | 2 | NO | NO |
| INTACT | 2 | NO | NO |
| INTACT | 2 | NO | NO |
| INTACT | 3 | NO | NO |
| PSEUDOGENE | 0 | YES | YES |
| INTACT | 2 | NO | NO |
| INTACT | 2 | NO | NO |
| INTACT | 2 | NO | NO |
| INTACT | 1 | NO | NO |
| INTACT | 2 | NO | NO |
| INTACT | 2 | NO | NO |
| INTACT | 2 | NO | NO |
| INTACT | 2 | NO | NO |
| INTACT | 2 | NO | NO |
| INTACT | 1 | NO | NO |
| INTACT | 2 | NO | NO |
| INTACT | 2 | NO | NO |
| INTACT | 2 | NO | NO |
| INTACT | 2 | NO | NO |
| INTACT | 2 | NO | NO |
| INTACT | 2 | NO | NO |
| INTACT | 2 | NO | NO |
| INTACT | 2 | NO | NO |
| INTACT | 2 | NO | NO |
| INTACT | 2 | NO | NO |
| PSEUDOGENE | 0 | YES | YES |
| PSEUDOGENE | 0 | YES | YES |
| PSEUDOGENE | 0 | YES | YES |
| PSEUDOGENE | 0 | YES | YES |
| PSEUDOGENE | 0 | YES | YES |
| PSEUDOGENE | 0 | YES | YES |
| PSEUDOGENE | 0 | YES | YES |
| PSEUDOGENE | 0 | YES | YES |
| PSEUDOGENE | 0 | YES | YES |

| | | | |
|---|---|---|---|
| PSEUDOGENE | 0 | YES | YES |
| INTACT | 2 | NO | NO |
| INTACT | 2 | NO | NO |
| INTACT | 3 | NO | NO |
| INTACT | 3 | NO | NO |
| INTACT | 2 | NO | NO |
| INTACT | 2 | NO | NO |
| INTACT | 2 | NO | NO |
| INTACT | 2 | NO | NO |
| INTACT | 2 | NO | NO |
| INTACT | 2 | NO | NO |
| INTACT | 2 | NO | NO |
| INTACT | 2 | NO | NO |
| INTACT | 3 | NO | NO |
| INTACT | 2 | NO | NO |
| INTACT | 1 | NO | NO |
| INTACT | 1 | NO | NO |
| INTACT | 1 | NO | NO |
| INTACT | 2 | NO | NO |
| INTACT | 2 | NO | NO |
| INTACT | 3 | NO | NO |
| INTACT | 3 | NO | NO |
| INTACT | 2 | NO | NO |
| INTACT | 2 | NO | NO |
| INTACT | 2 | NO | NO |
| INTACT | 2 | NO | NO |
| INTACT | 2 | NO | NO |
| INTACT | 2 | NO | NO |
| INTACT | 2 | NO | NO |
| INTACT | 3 | NO | NO |
| INTACT | 3 | NO | NO |
| INTACT | 2 | NO | NO |
| INTACT | 2 | NO | NO |
| INTACT | 2 | NO | NO |
| INTACT | 2 | NO | NO |
| INTACT | 2 | NO | NO |
| PSEUDOGENE | 0 | YES | YES |
| INTACT | 2 | NO | NO |
| INTACT | 2 | NO | NO |
| INTACT | 2 | NO | NO |
| INTACT | 2 | NO | NO |
| INTACT | 2 | NO | NO |
| INTACT | 2 | NO | NO |
| INTACT | 2 | NO | NO |
| PSEUDOGENE | 0 | YES | YES |
| PSEUDOGENE | 0 | YES | YES |
| INTACT | 2 | NO | NO |
| INTACT | 2 | NO | NO |

| | | | |
|---|---|---|---|
| INTACT | 2 | NO | NO |
| INTACT | 3 | NO | NO |
| INTACT | 2 | NO | NO |
| INTACT | 2 | NO | NO |
| INTACT | 2 | NO | NO |
| INTACT | 2 | NO | NO |
| INTACT | 2 | NO | NO |
| INTACT | 2 | NO | NO |
| INTACT | 2 | NO | NO |
| PSEUDOGENE | 0 | YES | YES |
| PSEUDOGENE | 0 | YES | YES |
| PSEUDOGENE | 0 | YES | YES |
| INTACT | 2 | NO | NO |
| INTACT | 2 | NO | NO |
| INTACT | 2 | NO | NO |
| INTACT | 2 | NO | NO |
| INTACT | 2 | NO | NO |
| INTACT | 2 | NO | NO |
| INTACT | 2 | NO | NO |
| INTACT | 2 | NO | NO |
| INTACT | 2 | NO | NO |
| PSEUDOGENE | 0 | YES | YES |
| INTACT | 4 | NO | NO |
| INTACT | 1 | NO | NO |
| PSEUDOGENE | 1 | NO | NO |
| INTACT | 2 | NO | NO |
| INTACT | 2 | NO | NO |
| INTACT | 2 | NO | NO |
| INTACT | 2 | NO | NO |
| PSEUDOGENE | 0 | YES | YES |
| INTACT | 2 | NO | NO |
| INTACT | 2 | NO | NO |
| INTACT | 2 | NO | NO |
| INTACT | 2 | NO | NO |
| INTACT | 2 | NO | NO |
| INTACT | 2 | NO | NO |
| INTACT | 2 | NO | NO |
| INTACT | 2 | NO | NO |
| INTACT | 2 | NO | NO |
| INTACT | 2 | NO | NO |
| INTACT | 1 | NO | NO |
| INTACT | 2 | NO | NO |
| PSEUDOGENE | 0 | YES | YES |
| PSEUDOGENE | 0 | YES | YES |
| INTACT | 2 | NO | NO |
| INTACT | 2 | NO | NO |
| INTACT | 2 | NO | NO |
| INTACT | 2 | NO | NO |

| | | | |
|---|---|---|---|
| INTACT | 2 | NO | NO |
| INTACT | 2 | NO | NO |
| INTACT | 2 | NO | NO |
| INTACT | 2 | NO | NO |
| INTACT | 3 | NO | NO |
| INTACT | 2 | NO | NO |
| INTACT | 2 | NO | NO |
| INTACT | 2 | NO | NO |
| INTACT | 2 | NO | NO |
| INTACT | 2 | NO | NO |
| INTACT | 2 | NO | NO |
| INTACT | 2 | NO | NO |
| INTACT | 2 | NO | NO |
| INTACT | 2 | NO | NO |
| INTACT | 2 | NO | NO |
| INTACT | 2 | NO | NO |
| INTACT | 2 | NO | NO |
| INTACT | 2 | NO | NO |
| INTACT | 2 | NO | NO |
| INTACT | 2 | NO | NO |
| INTACT | 2 | NO | NO |
| INTACT | 2 | NO | NO |
| INTACT | 2 | NO | NO |
| INTACT | 2 | NO | NO |
| INTACT | 2 | NO | NO |
| INTACT | 2 | NO | NO |
| INTACT | 1 | NO | NO |
| INTACT | 2 | NO | NO |
| INTACT | 2 | NO | NO |
| INTACT | 2 | NO | NO |
| INTACT | 2 | NO | NO |
| INTACT | 2 | NO | NO |
| INTACT | 2 | NO | NO |
| INTACT | 2 | NO | NO |
| INTACT | 2 | NO | NO |
| INTACT | 2 | NO | NO |
| INTACT | 2 | NO | NO |
| INTACT | 2 | NO | NO |
| INTACT | 2 | NO | NO |
| INTACT | 2 | NO | NO |
| INTACT | 2 | NO | NO |
| PSEUDOGENE | 0 | YES | YES |
| INTACT | 2 | NO | NO |
| INTACT | 2 | NO | NO |
| INTACT | 2 | NO | NO |
| INTACT | 2 | NO | NO |
| INTACT | 2 | NO | NO |
| INTACT | 2 | NO | NO |

| | | | |
|---|---|---|---|
| INTACT | 2 | NO | NO |
| INTACT | 2 | NO | NO |
| INTACT | 2 | NO | NO |
| INTACT | 2 | NO | NO |
| INTACT | 2 | NO | NO |
| INTACT | 2 | NO | NO |
| INTACT | 2 | NO | NO |
| INTACT | 2 | NO | NO |
| INTACT | 2 | NO | NO |
| PSEUDOGENE | 0 | YES | YES |
| PSEUDOGENE | 1 | NO | NO |
| INTACT | 2 | NO | NO |
| INTACT | 2 | NO | NO |
| INTACT | 2 | NO | NO |
| INTACT | 2 | NO | NO |
| INTACT | 2 | NO | NO |
| INTACT | 4 | NO | NO |
| INTACT | 2 | NO | NO |
| PSEUDOGENE | 0 | YES | YES |
| PSEUDOGENE | 0 | YES | YES |
| INTACT | 2 | NO | NO |
| INTACT | 2 | NO | NO |
| INTACT | 2 | NO | NO |
| INTACT | 2 | NO | NO |
| INTACT | 2 | NO | NO |
| INTACT | 2 | NO | NO |
| INTACT | 2 | NO | NO |
| INTACT | 2 | NO | NO |
| INTACT | 2 | NO | NO |
| INTACT | 3 | NO | NO |
| INTACT | 3 | NO | NO |
| INTACT | 2 | NO | NO |
| INTACT | 2 | NO | NO |
| INTACT | 2 | NO | NO |
| INTACT | 2 | NO | NO |
| INTACT | 3 | NO | NO |
| INTACT | 3 | NO | NO |
| INTACT | 2 | NO | NO |
| INTACT | 2 | NO | NO |
| INTACT | 2 | NO | NO |
| INTACT | 2 | NO | NO |
| INTACT | 2 | NO | NO |
| INTACT | 2 | NO | NO |
| PSEUDOGENE | 0 | YES | YES |
| PSEUDOGENE | 0 | YES | YES |
| INTACT | 2 | NO | NO |
| INTACT | 2 | NO | NO |
| INTACT | 0 | NO | YES |

| | | | |
|---|---|---|---|
| INTACT | 0 | NO | YES |
| INTACT | 2 | NO | NO |
| INTACT | 2 | NO | NO |
| INTACT | 2 | NO | NO |
| INTACT | 2 | NO | NO |
| INTACT | 2 | NO | NO |
| INTACT | 2 | NO | NO |
| INTACT | 2 | NO | NO |
| INTACT | 1 | NO | NO |
| INTACT | 3 | NO | NO |
| PSEUDOGENE | 0 | YES | YES |
| INTACT | 1 | NO | NO |
| INTACT | 1 | NO | NO |
| PSEUDOGENE | 0 | YES | YES |
| INTACT | 2 | NO | NO |
| INTACT | 2 | NO | NO |
| INTACT | 1 | NO | NO |
| INTACT | 2 | NO | NO |
| INTACT | 2 | NO | NO |
| INTACT | 2 | NO | NO |
| INTACT | 2 | NO | NO |
| INTACT | 2 | NO | NO |
| INTACT | 2 | NO | NO |
| PSEUDOGENE | 0 | YES | YES |
| PSEUDOGENE | 0 | YES | YES |
| PSEUDOGENE | 0 | YES | YES |
| PSEUDOGENE | 0 | YES | YES |
| INTACT | 2 | NO | NO |
| INTACT | 2 | NO | NO |
| INTACT | 2 | NO | NO |
| INTACT | 2 | NO | NO |
| PSEUDOGENE | 0 | YES | YES |
| INTACT | 2 | NO | NO |
| INTACT | 2 | NO | NO |
| INTACT | 2 | NO | NO |
| INTACT | 2 | NO | NO |
| INTACT | 2 | NO | NO |
| INTACT | 2 | NO | NO |
| INTACT | 2 | NO | NO |
| INTACT | 2 | NO | NO |
| INTACT | 2 | NO | NO |
| INTACT | 2 | NO | NO |
| INTACT | 2 | NO | NO |
| INTACT | 2 | NO | NO |
| INTACT | 3 | NO | NO |
| INTACT | 2 | NO | NO |
| INTACT | 2 | NO | NO |
| INTACT | 2 | NO | NO |

| | | | |
| --- | --- | --- | --- |
| INTACT | 2 | NO | NO |
| INTACT | 2 | NO | NO |
| INTACT | 2 | NO | NO |
| INTACT | 4 | NO | NO |
| INTACT | 2 | NO | NO |
| INTACT | 2 | NO | NO |
| INTACT | 2 | NO | NO |
| INTACT | 2 | NO | NO |
| INTACT | 2 | NO | NO |
| INTACT | 2 | NO | NO |
| INTACT | 2 | NO | NO |
| INTACT | 2 | NO | NO |
| INTACT | 2 | NO | NO |
| INTACT | 2 | NO | NO |
| INTACT | 2 | NO | NO |
| INTACT | 2 | NO | NO |
| INTACT | 2 | NO | NO |
| INTACT | 3 | NO | NO |
| INTACT | 2 | NO | NO |
| INTACT | 2 | NO | NO |
| INTACT | 2 | NO | NO |
| INTACT | 2 | NO | NO |
| INTACT | 2 | NO | NO |
| INTACT | 2 | NO | NO |
| INTACT | 2 | NO | NO |
| INTACT | 2 | NO | NO |
| INTACT | 2 | NO | NO |
| INTACT | 2 | NO | NO |
| INTACT | 2 | NO | NO |
| INTACT | 2 | NO | NO |
| PSEUDOGENE | 0 | YES | YES |
| PSEUDOGENE | 0 | YES | YES |
| INTACT | 2 | NO | NO |
| INTACT | 2 | NO | NO |
| INTACT | 2 | NO | NO |
| INTACT | 2 | NO | NO |
| INTACT | 2 | NO | NO |
| INTACT | 2 | NO | NO |
| INTACT | 2 | NO | NO |
| INTACT | 2 | NO | NO |
| INTACT | 2 | NO | NO |
| INTACT | 2 | NO | NO |
| INTACT | 2 | NO | NO |
| PSEUDOGENE | 0 | YES | YES |
| PSEUDOGENE | 0 | YES | YES |
| PSEUDOGENE | 0 | YES | YES |
| INTACT | 1 | NO | NO |
| PSEUDOGENE | 1 | NO | NO |

| | | | |
|---|---|---|---|
| PSEUDOGENE | 0 | YES | YES |
| PSEUDOGENE | 1 | NO | NO |
| INTACT | 2 | NO | NO |
| INTACT | 2 | NO | NO |
| INTACT | 2 | NO | NO |
| INTACT | 2 | NO | NO |
| INTACT | 3 | NO | NO |
| INTACT | 2 | NO | NO |
| INTACT | 2 | NO | NO |
| INTACT | 2 | NO | NO |
| INTACT | 2 | NO | NO |
| INTACT | 1 | NO | NO |
| INTACT | 1 | NO | NO |
| INTACT | 1 | NO | NO |
| PSEUDOGENE | 0 | YES | YES |
| INTACT | 2 | NO | NO |
| INTACT | 2 | NO | NO |
| INTACT | 2 | NO | NO |
| INTACT | 2 | NO | NO |
| INTACT | 2 | NO | NO |
| INTACT | 2 | NO | NO |
| INTACT | 2 | NO | NO |
| INTACT | 2 | NO | NO |
| PSEUDOGENE | 0 | YES | YES |
| INTACT | 2 | NO | NO |
| INTACT | 2 | NO | NO |
| INTACT | 3 | NO | NO |
| PSEUDOGENE | 0 | YES | YES |
| PSEUDOGENE | 0 | YES | YES |
| INTACT | 2 | NO | NO |
| INTACT | 1 | NO | NO |
| INTACT | 2 | NO | NO |
| INTACT | 2 | NO | NO |
| PSEUDOGENE | 0 | YES | YES |
| INTACT | 2 | NO | NO |
| PSEUDOGENE | 0 | YES | YES |
| PSEUDOGENE | 0 | YES | YES |
| PSEUDOGENE | 0 | YES | YES |
| INTACT | 2 | NO | NO |
| INTACT | 2 | NO | NO |
| INTACT | 2 | NO | NO |
| INTACT | 2 | NO | NO |
| INTACT | 2 | NO | NO |
| INTACT | 2 | NO | NO |
| INTACT | 2 | NO | NO |
| INTACT | 2 | NO | NO |
| INTACT | 2 | NO | NO |
| PSEUDOGENE | 0 | YES | YES |

| | | | |
|---|---|---|---|
| PSEUDOGENE | 0 | YES | YES |
| INTACT | 2 | NO | NO |
| PSEUDOGENE | 0 | YES | YES |
| PSEUDOGENE | 0 | YES | YES |
| INTACT | 2 | NO | NO |
| INTACT | 2 | NO | NO |
| INTACT | 2 | NO | NO |
| INTACT | 2 | NO | NO |
| PSEUDOGENE | 0 | YES | YES |
| INTACT | 2 | NO | NO |
| INTACT | 2 | NO | NO |
| INTACT | 2 | NO | NO |
| INTACT | 2 | NO | NO |
| INTACT | 2 | NO | NO |
| INTACT | 2 | NO | NO |
| INTACT | 2 | NO | NO |
| INTACT | 2 | NO | NO |
| INTACT | 2 | NO | NO |
| INTACT | 2 | NO | NO |
| INTACT | 2 | NO | NO |
| INTACT | 2 | NO | NO |
| INTACT | 2 | NO | NO |
| PSEUDOGENE | 0 | YES | YES |
| PSEUDOGENE | 0 | YES | YES |
| INTACT | 2 | NO | NO |
| INTACT | 2 | NO | NO |
| INTACT | 2 | NO | NO |
| INTACT | 2 | NO | NO |
| PSEUDOGENE | 0 | YES | YES |
| PSEUDOGENE | 0 | YES | YES |
| INTACT | 2 | NO | NO |
| INTACT | 2 | NO | NO |
| INTACT | 2 | NO | NO |
| INTACT | 2 | NO | NO |
| INTACT | 1 | NO | NO |
| INTACT | 1 | NO | NO |
| INTACT | 1 | NO | NO |
| INTACT | 1 | NO | NO |
| INTACT | 2 | NO | NO |
| INTACT | 2 | NO | NO |
| PSEUDOGENE | 0 | YES | YES |
| PSEUDOGENE | 0 | YES | YES |
| INTACT | 2 | NO | NO |
| INTACT | 2 | NO | NO |
| INTACT | 2 | NO | NO |
| INTACT | 2 | NO | NO |
| INTACT | 2 | NO | NO |
| INTACT | 2 | NO | NO |

| | | | |
|---|---|---|---|
| INTACT | 2 | NO | NO |
| INTACT | 2 | NO | NO |
| INTACT | 1 | NO | NO |
| INTACT | 1 | NO | NO |
| INTACT | 2 | NO | NO |
| INTACT | 2 | NO | NO |
| INTACT | 2 | NO | NO |
| INTACT | 2 | NO | NO |
| INTACT | 1 | NO | NO |
| INTACT | 1 | NO | NO |
| INTACT | 1 | NO | NO |
| INTACT | 1 | NO | NO |
| INTACT | 1 | NO | NO |
| INTACT | 2 | NO | NO |
| INTACT | 2 | NO | NO |
| INTACT | 2 | NO | NO |
| INTACT | 2 | NO | NO |
| INTACT | 2 | NO | NO |
| INTACT | 2 | NO | NO |
| INTACT | 2 | NO | NO |
| INTACT | 2 | NO | NO |
| INTACT | 1 | NO | NO |
| INTACT | 1 | NO | NO |
| INTACT | 2 | NO | NO |
| INTACT | 2 | NO | NO |
| INTACT | 2 | NO | NO |
| INTACT | 2 | NO | NO |
| INTACT | 2 | NO | NO |
| INTACT | 2 | NO | NO |
| INTACT | 2 | NO | NO |
| INTACT | 2 | NO | NO |
| INTACT | 3 | NO | NO |
| INTACT | 2 | NO | NO |
| PSEUDOGENE | 1 | NO | NO |
| PSEUDOGENE | 1 | NO | NO |
| INTACT | 3 | NO | NO |
| INTACT | 3 | NO | NO |
| INTACT | 3 | NO | NO |
| INTACT | 3 | NO | NO |
| INTACT | 3 | NO | NO |
| INTACT | 3 | NO | NO |
| INTACT | 3 | NO | NO |
| INTACT | 3 | NO | NO |
| INTACT | 3 | NO | NO |
| INTACT | 3 | NO | NO |
| INTACT | 3 | NO | NO |
| PSEUDOGENE | 0 | YES | YES |
| PSEUDOGENE | 0 | YES | YES |

| | | | |
|---|---|---|---|
| PSEUDOGENE | 0 | YES | YES |
| PSEUDOGENE | 0 | YES | YES |
| PSEUDOGENE | 0 | YES | YES |
| PSEUDOGENE | 0 | YES | YES |
| PSEUDOGENE | 0 | YES | YES |
| PSEUDOGENE | 0 | YES | YES |
| PSEUDOGENE | 0 | YES | YES |
| PSEUDOGENE | 0 | YES | YES |
| PSEUDOGENE | 0 | YES | YES |
| PSEUDOGENE | 0 | YES | YES |
| PSEUDOGENE | 0 | YES | YES |
| PSEUDOGENE | 0 | YES | YES |
| PSEUDOGENE | 0 | YES | YES |
| PSEUDOGENE | 0 | YES | YES |
| PSEUDOGENE | 0 | YES | YES |
| PSEUDOGENE | 0 | YES | YES |
| PSEUDOGENE | 0 | YES | YES |
| PSEUDOGENE | 0 | YES | YES |
| PSEUDOGENE | 0 | YES | YES |
| PSEUDOGENE | 0 | YES | YES |
| PSEUDOGENE | 0 | YES | YES |
| PSEUDOGENE | 0 | YES | YES |
| PSEUDOGENE | 0 | YES | YES |
| PSEUDOGENE | 0 | YES | YES |
| PSEUDOGENE | 0 | YES | YES |
| PSEUDOGENE | 0 | YES | YES |
| PSEUDOGENE | 0 | YES | YES |
| INTACT | 1 | NO | NO |
| PSEUDOGENE | 0 | YES | YES |
| PSEUDOGENE | 0 | YES | YES |
| PSEUDOGENE | 0 | YES | YES |
| PSEUDOGENE | 0 | YES | YES |
| PSEUDOGENE | 0 | YES | YES |
| PSEUDOGENE | 0 | YES | YES |
| PSEUDOGENE | 0 | YES | YES |
| PSEUDOGENE | 0 | YES | YES |
| PSEUDOGENE | 0 | YES | YES |
| PSEUDOGENE | 0 | YES | YES |
| PSEUDOGENE | 0 | YES | YES |
| PSEUDOGENE | 0 | YES | YES |
| PSEUDOGENE | 0 | YES | YES |
| PSEUDOGENE | 0 | YES | YES |
| PSEUDOGENE | 0 | YES | YES |
| PSEUDOGENE | 0 | YES | YES |
| PSEUDOGENE | 1 | NO | NO |
| PSEUDOGENE | 1 | NO | NO |
| PSEUDOGENE | 1 | NO | NO |
| PSEUDOGENE | 1 | NO | NO |

| | | | |
|---|---|---|---|
| NO DATA | 0 | | |
| NO DATA | 0 | | |
| NO DATA | 0 | | |
| NO DATA | 0 | | |
| NO DATA | 0 | | |
| NO DATA | 0 | | |
| NO DATA | 0 | | |
| NO DATA | 0 | | |
| NO DATA | 0 | | |
| NO DATA | 0 | | |
| NO DATA | 0 | | |
| NO DATA | 0 | | |
| NO DATA | 0 | | |
| NO DATA | 0 | | |
| NO DATA | 0 | | |
| INTACT | 2 | NO | NO |
| NO DATA | 0 | | |
| NO DATA | 0 | | |
| NO DATA | 0 | | |
| NO DATA | 0 | | |
| NO DATA | 0 | | |
| NO DATA | 0 | | |

| protein_lengths | max_exons_detected | more_than_one_exon_detected |
| ---: | ---: | :--- |
| 193,209,277 | 2 | YES |
| 193,209,281 | 2 | YES |
| 142,197,216 | 1 | NO |
| 123,197,216 | 2 | YES |
| 123,197,216 | 2 | YES |
| 156,197,205 | 2 | YES |
| 148,197,216 | 2 | YES |
| 162,197,244 | 1 | NO |
| 142,197,245 | 1 | NO |
| 194,211,317 | 2 | YES |
| 194,208,273 | 2 | YES |
| 189,204,285 | 2 | YES |
| 189,204,285 | 2 | YES |
| 193,206,280 | 2 | YES |
| 194,209,422 | 2 | YES |
| 116,177 | 2 | YES |
| 116,177 | 2 | YES |
| 160,193 | 2 | YES |
| 160,193,215 | 2 | YES |
| 194,209,286 | 2 | YES |
| 193,204,294 | 1 | NO |
| 193,204,427 | 2 | YES |
| 188,193,199,242 | 2 | YES |
| 194,208,273 | 2 | YES |
| 194,209,280 | 2 | YES |
| 194,207,275 | 2 | YES |
| 194,211,313 | 1 | NO |
| 194,209,285 | 1 | NO |
| 50,67,105 | 1 | NO |
| 193,208,249 | 1 | NO |
| 191,195,317 | 2 | YES |
| 193,204 | 1 | NO |
| 146,193,206 | 1 | NO |
| 138,193,207 | 1 | NO |
| 191,193,209 | 2 | YES |
| 193,209,282 | 2 | YES |
| 193,209,291 | 2 | YES |
| 193,209,286 | 2 | YES |
| 194,209,281 | 1 | NO |
| 194,209,287 | 2 | YES |
| 194,209,282 | 1 | NO |
| 194,209,274 | 2 | YES |
| 194,209,282 | 1 | NO |
| 194,209,274 | 2 | YES |
| 149,193,206 | 1 | NO |
| 149,193,206 | 1 | NO |
| 151,193,202 | 1 | NO |

| | | |
|---:|---:|---|
| 189,203,285 | 2 | YES |
| 189,203,285 | 2 | YES |
| 171,193,208 | 1 | NO |
| 193,208,287 | 2 | YES |
| 179,193,208 | 2 | YES |
| 175,193,208 | 1 | NO |
| 175,193,208 | 1 | NO |
| 180,193,208 | 1 | NO |
| 170,193,208 | 1 | NO |
| 170,191,193,208 | 1 | NO |
| 194,208,422 | 2 | YES |
| 180,194,208,422 | 2 | YES |
| 194,207,294 | 2 | YES |
| 194,209,274 | 2 | YES |
| 194,209,285 | 2 | YES |
| 128,194,209 | 2 | YES |
| 194,209,281 | 2 | YES |
| 194,209,281 | 2 | YES |
| 194,209,280 | 2 | YES |
| 194,209,280 | 2 | YES |
| 194,209,291 | 2 | YES |
| 194,209,292 | 2 | YES |
| 194,209,272 | 2 | YES |
| 194,209,291 | 2 | YES |
| 194,209,292 | 2 | YES |
| 194,209,280 | 2 | YES |
| 194,209,280 | 2 | YES |
| 202,290 | 2 | YES |
| 202,284 | 2 | YES |
| 13,178,202 | 2 | YES |
| 194,208,273 | 1 | NO |
| 194,208,312 | 1 | NO |
| 194,208,286 | 1 | NO |
| 195,279 | 1 | NO |
| 194,208,282 | 1 | NO |
| 194,208,283 | 1 | NO |
| 194,208,283 | 1 | NO |
| 194,280 | 0 | NO |
| 194,208,281 | 1 | NO |
| 194,208,285 | 1 | NO |
| 194,208,283 | 1 | NO |
| 194,208 | 1 | NO |
| 194,208 | 1 | NO |
| 194,209,268 | 2 | YES |
| 194,209,245 | 2 | YES |
| 81,184,194,213 | 1 | NO |
| 165,193,215 | 1 | NO |
| 194,208,286 | 1 | NO |

| | | |
|---:|---:|:---|
| 194,208,283 | 1 | NO |
| 194,208,288 | 1 | NO |
| 194,208,273 | 2 | YES |
| 193,208,294 | 2 | YES |
| 193,208,282 | 2 | YES |
| 193,208,294 | 2 | YES |
| 193,208,284 | 2 | YES |
| 191,206,295 | 2 | YES |
| 171,193 | 2 | YES |
| 171,193 | 2 | YES |
| 171,193 | 2 | YES |
| 193,209,291 | 2 | YES |
| 185,198,299 | 2 | YES |
| 185,198,298 | 2 | YES |
| 194,209,242 | 2 | YES |
| 194,209,282 | 2 | YES |
| 194,209,283 | 2 | YES |
| 194,209,276 | 2 | YES |
| 188,208,290 | 2 | YES |
| 188,208,294 | 2 | YES |
| 188,208,292 | 2 | YES |
| 188,200,208 | 2 | YES |
| 188,208,292 | 2 | YES |
| 188,208,293 | 2 | YES |
| 188,208,292 | 2 | YES |
| 188,192,208 | 2 | YES |
| 188,208,292 | 2 | YES |
| 188,208,293 | 2 | YES |
| 104,194,209 | 2 | YES |
| 194,208,288 | 1 | NO |
| 194,208,274 | 1 | NO |
| 194,208,274 | 1 | NO |
| 177 | 1 | NO |
| 194,208,288 | 1 | NO |
| 194,208,278 | 1 | NO |
| 180,194,208,288 | 1 | NO |
| 194,207,424 | 1 | NO |
| 194,207,422 | 2 | YES |
| 194,208,272 | 2 | YES |
| 186,209,293 | 1 | NO |
| 152,185,188,203,279 | 2 | YES |
| 195,281 | 1 | NO |
| 195,287 | 2 | YES |
| 193,279 | 1 | NO |
| 193,275 | 1 | NO |
| 193,276 | 1 | NO |
| 193,266 | 1 | NO |
| 188,194,207,294 | 2 | YES |

| | | |
|---|---|---|
| 179,196 | 1 | NO |
| 181,197,269 | 1 | NO |
| 181,197,268 | 2 | YES |
| 189,192,207 | 2 | YES |
| 129,285 | 1 | NO |
| 129,300 | 2 | YES |
| 158,183,188,284 | 1 | NO |
| 194,208,272 | 2 | YES |
| 194,208,273 | 2 | YES |
| 194,209,280 | 2 | YES |
| 194,209,297 | 1 | NO |
| 194,209,295 | 1 | NO |
| 194,209,291 | 2 | YES |
| 194,209,294 | 2 | YES |
| 194,209,294 | 2 | YES |
| 194,209,296 | 2 | YES |
| 194,209,289 | 2 | YES |
| 194,209,289 | 2 | YES |
| 194,208,478 | 2 | YES |
| 194,208,421 | 2 | YES |
| 194,208,334 | 2 | YES |
| 194,208,421 | 2 | YES |
| 194,208,276 | 2 | YES |
| 194,208,334 | 2 | YES |
| 194,208,421 | 2 | YES |
| 188,208,296 | 2 | YES |
| 188,208,285 | 2 | YES |
| 188,208,285 | 2 | YES |
| 188,208,293 | 2 | YES |
| 188,208,291 | 2 | YES |
| 184,201,252 | 2 | YES |
| 170,194,213 | 1 | NO |
| 193,208,282 | 2 | YES |
| 193,208,282 | 2 | YES |
| 194,209,291 | 2 | YES |
| 194,209,291 | 2 | YES |
| 132,194,208,272 | 1 | NO |
| 194,208,236 | 1 | NO |
| 188,199,253 | 2 | YES |
| 185,188,209 | 2 | YES |
| 187,194,216 | 2 | YES |
| 194,216,287 | 1 | NO |
| 183,201,269 | 2 | YES |
| 175,194,209 | 2 | YES |
| 181,194,209 | 2 | YES |
| 181,194,209 | 2 | YES |
| 195,209,286 | 2 | YES |
| 194,208,267 | 2 | YES |

| | | |
| ---: | ---: | :--- |
| 194,217,277 | 1 | NO |
| 194,217,273 | 1 | NO |
| 194,217,276 | 1 | NO |
| 194,209,272 | 2 | YES |
| 193,207 | 1 | NO |
| 193,207 | 1 | NO |
| 155,193,212 | 1 | NO |
| 166,193,206 | 1 | NO |
| 194,199,281 | 2 | YES |
| 194,199,281 | 2 | YES |
| 193,209,297 | 2 | YES |
| 193,209,273 | 2 | YES |
| 164,182,189 | 2 | YES |
| 194,209,295 | 2 | YES |
| 185,198,295 | 2 | YES |
| 185,198,295 | 2 | YES |
| 194,209 | 1 | NO |
| 194,209,263 | 1 | NO |
| 194,211,416 | 2 | YES |
| 194,211,416 | 2 | YES |
| 194,208,276 | 1 | NO |
| 182,185,199,234 | 2 | YES |
| 193,204,285 | 2 | YES |
| 193,204,285 | 2 | YES |
| 194,208,293 | 1 | NO |
| 194,208,293 | 1 | NO |
| 194,209,280 | 2 | YES |
| 194,209,280 | 2 | YES |
| 194,209,283 | 2 | YES |
| 194,209,282 | 2 | YES |
| 147,194,209 | 2 | YES |
| 194,209,290 | 2 | YES |
| 194,209,290 | 2 | YES |
| 194,209,322 | 1 | NO |
| 194,209,298 | 2 | YES |
| 194,209,292 | 1 | NO |
| 169,193,207 | 1 | NO |
| 65,187 | 2 | YES |
| 186,322 | 2 | YES |
| 109,187 | 1 | NO |
| 64,187 | 2 | YES |
| 191,204,226 | 2 | YES |
| 183,199,261 | 2 | YES |
| 194,209,271 | 2 | YES |
| 188,204,274 | 2 | YES |
| 188,204,275 | 2 | YES |
| 188,204,269 | 2 | YES |
| 189,209,245 | 2 | YES |

| | | |
|---|---|---|
| 180,194,209,275 | 2 | YES |
| 194,209,270 | 2 | YES |
| 187,202,209 | 1 | NO |
| 194,208,421 | 2 | YES |
| 194,209,312 | 1 | NO |
| 194,209,312 | 1 | NO |
| 193,206,298 | 1 | NO |
| 193,206,298 | 1 | NO |
| 65,193,215 | 2 | YES |
| 208,261 | 2 | YES |
| 193,207,231 | 1 | NO |
| 194,209,283 | 1 | NO |
| 194,209,275 | 2 | YES |
| 194,209,275 | 2 | YES |
| 194,209,275 | 2 | YES |
| 194,209,275 | 2 | YES |
| 194,209,276 | 2 | YES |
| 194,209,276 | 2 | YES |
| 194,209,276 | 2 | YES |
| 194,209,275 | 2 | YES |
| 194,209,282 | 2 | YES |
| 194,209,276 | 2 | YES |
| 194,209,275 | 2 | YES |
| 194,209,275 | 2 | YES |
| 194,209,275 | 2 | YES |
| 194,209,275 | 2 | YES |
| 183,201,269 | 2 | YES |
| 209,263 | 2 | YES |
| 192,199,275 | 2 | YES |
| 194,209,290 | 2 | YES |
| 194,209,281 | 2 | YES |
| 194,209,284 | 2 | YES |
| 194,209,284 | 2 | YES |
| 194,209,284 | 2 | YES |
| 194,207,266 | 1 | NO |
| 193,209,260 | 2 | YES |
| 193,209,261 | 2 | YES |
| 209,299 | 1 | NO |
| 209,299 | 1 | NO |
| 209,300 | 1 | NO |
| 209,282 | 2 | YES |
| 13,180,202 | 2 | YES |
| 180,202,276 | 2 | YES |
| 194,214,279 | 1 | NO |
| 194,214,286 | 1 | NO |
| 194,210,287 | 2 | YES |
| 194,277 | 2 | YES |
| 197,208,333 | 1 | NO |

| | | |
| ---: | ---: | --- |
| 197,211,402 | 2 | YES |
| 144,158,209,400 | 2 | YES |
| 197,208,333 | 1 | NO |
| 197,208,348 | 2 | YES |
| 197,208,406 | 2 | YES |
| 163,189,212,293 | 2 | YES |
| 168,193,207 | 2 | YES |
| 194,209,284 | 2 | YES |
| 194,209,212 | 2 | YES |
| 194,206,209 | 2 | YES |
| 194,208,209 | 2 | YES |
| 147,193,207 | 1 | NO |
| 194,209,280 | 2 | YES |
| 194,209,277 | 2 | YES |
| 193,222,278 | 2 | YES |
| 71,202 | 1 | NO |
| 178,193,209 | 2 | YES |
| 185,193,209 | 2 | YES |
| 185,193,209 | 2 | YES |
| 205,278 | 2 | YES |
| 188,209,275 | 1 | NO |
| 193,209,290 | 2 | YES |
| 179,198,298 | 2 | YES |
| 179,198,298 | 2 | YES |
| 179,198,290 | 2 | YES |
| 180,189,256 | 2 | YES |
| 194,209,292 | 2 | YES |
| 194,209,292 | 2 | YES |
| 194,209,292 | 2 | YES |
| 194,209,259 | 2 | YES |
| 194,209,269 | 2 | YES |
| 194,209,260 | 2 | YES |
| 194,209,271 | 1 | NO |
| 194,209,260 | 2 | YES |
| 194,208,272 | 2 | YES |
| 194,208,275 | 2 | YES |
| 164,192,200 | 1 | NO |
| 194,290 | 2 | YES |
| 64,194,209 | 1 | NO |
| 193,209,292 | 2 | YES |
| 170,187,267 | 2 | YES |
| 170,187,270 | 2 | YES |
| 188,204 | 1 | NO |
| 168,193,207 | 2 | YES |
| 194,207,423 | 2 | YES |
| 193,209,284 | 2 | YES |
| 185,186,201 | 2 | YES |
| 182,194,209 | 2 | YES |

| | | |
|---|---|---|
| 58,194,195,209 | 2 | YES |
| 194,286 | 2 | YES |
| 94,126,137,264 | 2 | YES |
| 94,136,139,150,272 | 2 | YES |
| 194,216,259 | 1 | NO |
| 194,216,259 | 1 | NO |
| 185,198,303 | 2 | YES |
| 185,198,293 | 1 | NO |
| 185,198,293 | 1 | NO |
| 170,184,199 | 2 | YES |
| 194,209,284 | 2 | YES |
| 194,209,284 | 2 | YES |
| 182,195,198 | 2 | YES |
| 194,208,323 | 2 | YES |
| 194,208,266 | 2 | YES |
| 194,209,284 | 2 | YES |
| 194,209,215 | 2 | YES |
| 194,209,283 | 2 | YES |
| 181,257 | 2 | YES |
| 174,193,208 | 1 | NO |
| 194,209,278 | 2 | YES |
| 194,209,277 | 2 | YES |
| 194,209,277 | 2 | YES |
| 158,192,214 | 2 | YES |
| 136,192,214 | 2 | YES |
| 194,209,267 | 1 | NO |
| 194,209,271 | 1 | NO |
| 179,193,207 | 1 | NO |
| 161,192,207 | 2 | YES |
| 166,192,207 | 1 | NO |
| 161,192,207 | 2 | YES |
| 146,193,303 | 2 | YES |
| 209,295 | 1 | NO |
| 193,209,286 | 2 | YES |
| 180,191,219,292 | 1 | NO |
| 195,206,274 | 1 | NO |
| 192,195,206,263 | 1 | NO |
| 194,277 | 2 | YES |
| 194,209,277 | 2 | YES |
| 194,209,277 | 2 | YES |
| 194,209,283 | 2 | YES |
| 207,273 | 2 | YES |
| 195,207 | 1 | NO |
| 166,193,207 | 2 | YES |
| 194,209,291 | 2 | YES |
| 194,209,277 | 2 | YES |
| 194,209,277 | 2 | YES |
| 194,195,208,274 | 2 | YES |

| | | |
|---:|---:|:---|
| 194,209,287 | 2 | YES |
| 194,209,287 | 2 | YES |
| 53,261 | 2 | YES |
| 188,208,250 | 2 | YES |
| 188,208,292 | 2 | YES |
| 188,208,294 | 2 | YES |
| 209,282 | 2 | YES |
| 209,282 | 2 | YES |
| 209,277 | 2 | YES |
| 193,209,286 | 1 | NO |
| 194,209,291 | 2 | YES |
| 194,209,291 | 2 | YES |
| 194,209,291 | 2 | YES |
| 194,209,300 | 2 | YES |
| 194,209,291 | 2 | YES |
| 194,209,291 | 2 | YES |
| 194,209,291 | 2 | YES |
| 194,209,291 | 2 | YES |
| 194,209,291 | 2 | YES |
| 194,209,291 | 2 | YES |
| 195,209,291 | 2 | YES |
| 194,209,291 | 2 | YES |
| 194,209,291 | 2 | YES |
| 194,209,290 | 2 | YES |
| 194,207,273 | 1 | NO |
| 194,209,289 | 2 | YES |
| 194,209,290 | 2 | YES |
| 194,209,290 | 2 | YES |
| 212,213,276 | 2 | YES |
| 212,213,276 | 2 | YES |
| 212,213,275 | 2 | YES |
| 185,198,293 | 1 | NO |
| 185,198,297 | 2 | YES |
| 185,198,297 | 2 | YES |
| 198,299 | 2 | YES |
| 185,187,198 | 2 | YES |
| 185,198,301 | 2 | YES |
| 185,198,302 | 2 | YES |
| 185,198,302 | 2 | YES |
| 187,202,265 | 2 | YES |
| 71,187,202 | 1 | NO |
| 187,202,204 | 2 | YES |
| 187,194,202 | 2 | YES |
| 187,202,265 | 2 | YES |
| 187,202,274 | 2 | YES |
| 187,202,270 | 2 | YES |
| 132,193,207 | 1 | NO |
| 146,189,202 | 2 | YES |

| | | |
| --- | --- | --- |
| 188,203,268 | 2 | YES |
| 194,209,287 | 2 | YES |
| 194,209,286 | 2 | YES |
| 76,188,208 | 1 | NO |
| 193,208,256 | 1 | NO |
| 193,209,282 | 2 | YES |
| 171,193,209 | 1 | NO |
| 163,193,209 | 2 | YES |
| 159,193,212 | 2 | YES |
| 159,193,212 | 2 | YES |
| 194,204,293 | 2 | YES |
| 194,204,286 | 2 | YES |
| 194,204,289 | 2 | YES |
| 194,204,292 | 2 | YES |
| 194,204,294 | 1 | NO |
| 194,204,287 | 2 | YES |
| 194,204,286 | 2 | YES |
| 194,204,292 | 2 | YES |
| 191,211,296 | 2 | YES |
| 189,191,210,211,268 | 1 | NO |
| 187,190,210 | 2 | YES |
| 187,190,210 | 2 | YES |
| 190,210,290 | 2 | YES |
| 191,211,255 | 2 | YES |
| 191,211,271 | 2 | YES |
| 145,193,204 | 2 | YES |
| 197,209,289 | 2 | YES |
| 197,209,296 | 1 | NO |
| 197,209,297 | 1 | NO |
| 142,193,215 | 2 | YES |
| 121,193,208 | 2 | YES |
| 192,195,214 | 1 | NO |
| 135,192,214 | 2 | YES |
| 134,193,208 | 2 | YES |
| 139,193,208 | 1 | NO |
| 177,192,207 | 2 | YES |
| 143,193,208 | 2 | YES |
| 143,193,208 | 2 | YES |
| 147,192,207 | 2 | YES |
| 193,208,280 | 2 | YES |
| 193,208,279 | 2 | YES |
| 193,208,281 | 2 | YES |
| 193,208,283 | 2 | YES |
| 193,208,281 | 2 | YES |
| 193,208,282 | 2 | YES |
| 194,209,291 | 2 | YES |
| 67,193,209 | 2 | YES |
| 186,193,209 | 1 | NO |

| | | |
|---|---|---|
| 180,188,210 | 2 | YES |
| 180,188,210 | 2 | YES |
| 194,209,291 | 1 | NO |
| 186,206,284 | 2 | YES |
| 186,206,284 | 2 | YES |
| 186,206,285 | 2 | YES |
| 191,206,283 | 2 | YES |
| 191,206,283 | 2 | YES |
| 191,206,283 | 2 | YES |
| 193,209,264 | 2 | YES |
| 194,209,281 | 2 | YES |
| 194,209,281 | 2 | YES |
| 99,193,206 | 2 | YES |
| 189,209,278 | 1 | NO |
| 194,209,281 | 2 | YES |
| 194,222,256 | 2 | YES |
| 194,222,256 | 2 | YES |
| 182,194,222,255 | 2 | YES |
| 212 | 1 | NO |
| 194,208,253 | 2 | YES |
| 188,209,280 | 2 | YES |
| 194,208,277 | 1 | NO |
| 194,277 | 1 | NO |
| 194,208,423 | 2 | YES |
| 194,208,421 | 2 | YES |
| 194,208,423 | 2 | YES |
| 194,208,421 | 2 | YES |
| 194,208,423 | 2 | YES |
| 203,289 | 1 | NO |
| 144,193,206 | 1 | NO |
| 171,193,206 | 1 | NO |
| 169,193,206 | 1 | NO |
| 169,193,206 | 1 | NO |
| 169,187,200 | 1 | NO |
| 84,193,217 | 1 | NO |
| 145,193,206 | 1 | NO |
| 143,193,206 | 1 | NO |
| 193,206,319 | 2 | YES |
| 193,206,319 | 2 | YES |
| 208,250 | 2 | YES |
| 195,208,214 | 2 | YES |
| 195,208,251 | 2 | YES |
| 63,195,208 | 1 | NO |
| 193,208 | 2 | YES |
| 189,208 | 2 | YES |
| 188,208,246 | 2 | YES |
| 188,208,246 | 2 | YES |
| 77,195,207 | 1 | NO |

| | | |
|---|---|---|
| 207,225,253 | 2 | YES |
| 193,215,237 | 1 | NO |
| 142,193,215 | 1 | NO |
| 193,196,209 | 2 | YES |
| 193,197,215 | 2 | YES |
| 194,211,276 | 1 | NO |
| 194,209,269 | 1 | NO |
| 194,209,269 | 1 | NO |
| 194,210,256 | 1 | NO |
| 194,209,264 | 1 | NO |
| 194,209,264 | 1 | NO |
| 194,209,264 | 1 | NO |
| 194,209,275 | 1 | NO |
| 194,209,257 | 1 | NO |
| 194,209,276 | 1 | NO |
| 194,280 | 2 | YES |
| 194,274 | 1 | NO |
| 194,280 | 2 | YES |
| 194,209,271 | 1 | NO |
| 194,209,271 | 1 | NO |
| 194,209,272 | 1 | NO |
| 194,209,272 | 1 | NO |
| 194,209,275 | 1 | NO |
| 194,209,263 | 1 | NO |
| 194,210,266 | 1 | NO |
| 194,209,279 | 1 | NO |
| 194,209,275 | 1 | NO |
| 194,209,269 | 1 | NO |
| 194,209,275 | 1 | NO |
| 188,194,209,287 | 2 | YES |
| 194,207,273 | 2 | YES |
| 194,207,273 | 2 | YES |
| 194,207,271 | 2 | YES |
| 176,193,215 | 2 | YES |
| 194,209,285 | 2 | YES |
| 194,209,297 | 2 | YES |
| 79,204 | 1 | NO |
| 166,193,215 | 1 | NO |
| 164,193,215 | 1 | NO |
| 194,221,261 | 1 | NO |
| 194,239,282 | 1 | NO |
| 194,241,260 | 1 | NO |
| 183,209,296 | 2 | YES |
| 183,209,279 | 2 | YES |
| 178,208 | 2 | YES |
| 178,208 | 2 | YES |
| 137,193,209 | 2 | YES |
| 144,193,209 | 2 | YES |

| | | |
|---|---|---|
| 194,209,280 | 2 | YES |
| 174,193,212 | 1 | NO |
| 139,193,212 | 1 | NO |
| 193,204 | 1 | NO |
| 181,194,208 | 2 | YES |
| 194,213,391 | 1 | NO |
| 189,210,216 | 2 | YES |
| 194,208,263 | 2 | YES |
| 113,194,209 | 2 | YES |
| 169,194,209 | 2 | YES |
| 58,194,209 | 2 | YES |
| 168,194,209 | 2 | YES |
| 194,203,271 | 1 | NO |
| 194,203,250 | 1 | NO |
| 194,203,263 | 1 | NO |
| 194,203,250 | 1 | NO |
| 194,203,263 | 1 | NO |
| 188,209,275 | 2 | YES |
| 175,194,214,277 | 2 | YES |
| 175,194,214,277 | 2 | YES |
| 194,209,299 | 1 | NO |
| 194,195,208,291 | 1 | NO |
| 194,195,208,262 | 2 | YES |
| 195,262 | 2 | YES |
| 163,183,276 | 2 | YES |
| 193,209,276 | 2 | YES |
| 193,209,276 | 2 | YES |
| 194,208,423 | 2 | YES |
| 194,208,337 | 2 | YES |
| 194,208,276 | 1 | NO |
| 194,208,337 | 2 | YES |
| 194,208,416 | 2 | YES |
| 194,208,332 | 1 | NO |
| 194,208,332 | 1 | NO |
| 179,196,207 | 2 | YES |
| 142,193,216 | 1 | NO |
| 133,193,216 | 1 | NO |
| 144,193,212 | 2 | YES |
| 160,193,216 | 1 | NO |
| 194,209,279 | 2 | YES |
| 208,260 | 2 | YES |
| 166,194,208 | 2 | YES |
| 59,194,206 | 1 | NO |
| 194,207,234 | 2 | YES |
| 189,209,248 | 2 | YES |
| 189,209,248 | 2 | YES |
| 194,208,283 | 1 | NO |
| 194,208,280 | 2 | YES |

| | | |
|---|---|---|
| 193,207,213 | 2 | YES |
| 193,209,277 | 2 | YES |
| 183,209,288 | 2 | YES |
| 183,209,276 | 2 | YES |
| 188,190,208 | 1 | NO |
| 194,211,285 | 2 | YES |
| 194,211,294 | 2 | YES |
| 185,198,293 | 1 | NO |
| 194,208,272 | 2 | YES |
| 194,208,266 | 1 | NO |
| 194,208,288 | 1 | NO |
| 194,208,288 | 1 | NO |
| 194,208,266 | 1 | NO |
| 194,208,274 | 1 | NO |
| 194,208,288 | 1 | NO |
| 194,208,288 | 1 | NO |
| 194,208,288 | 1 | NO |
| 194,208,267 | 1 | NO |
| 142,193,208 | 2 | YES |
| 188,209,282 | 2 | YES |
| 194,209,291 | 2 | YES |
| 194,209,291 | 2 | YES |
| 194,209,291 | 2 | YES |
| 183,209,281 | 2 | YES |
| 183,209,277 | 2 | YES |
| 183,209,281 | 2 | YES |
| 183,281 | 2 | YES |
| 183,209,284 | 2 | YES |
| 183,209,281 | 2 | YES |
| 183,209,281 | 2 | YES |
| 195,209,288 | 2 | YES |
| 183,209,281 | 2 | YES |
| 183,209,281 | 2 | YES |
| 194,208,324 | 2 | YES |
| 194,208,274 | 2 | YES |
| 194,209,291 | 2 | YES |
| 194,209,291 | 2 | YES |
| 194,209,291 | 2 | YES |
| 194,209,291 | 2 | YES |
| 188,209,281 | 2 | YES |
| 193,212,303 | 1 | NO |
| 199,202 | 2 | YES |
| 194,209,291 | 2 | YES |
| 194,209,277 | 2 | YES |
| 189,205,311 | 2 | YES |
| 135,193,212 | 2 | YES |
| 55,193,212 | 2 | YES |
| 151,193,212 | 1 | NO |

| | | |
|---:|---:|:---|
| 193,212 | 1 | NO |
| 134,193,212 | 2 | YES |
| 152,193,212 | 1 | NO |
| 148,193,212 | 1 | NO |
| 148,193,212 | 1 | NO |
| 137,193,212 | 1 | NO |
| 145,193,212 | 2 | YES |
| 137,193,208 | 2 | YES |
| 194,207,293 | 2 | YES |
| 193,213,283 | 2 | YES |
| 193,213,292 | 2 | YES |
| 194,208,325 | 1 | NO |
| 193,209,259 | 2 | YES |
| 193,209,295 | 2 | YES |
| 194,209,278 | 2 | YES |
| 194,209,280 | 2 | YES |
| 157,193,212 | 2 | YES |
| 171,193,212 | 1 | NO |
| 192,310 | 2 | YES |
| 192,310 | 2 | YES |
| 195,210,285 | 2 | YES |
| 159,188,201 | 1 | NO |
| 194,209,287 | 2 | YES |
| 194,209,287 | 2 | YES |
| 194,209,294 | 2 | YES |
| 194,203,260 | 1 | NO |
| 194,203,263 | 2 | YES |
| 194,203,260 | 1 | NO |
| 194,203,258 | 2 | YES |
| 194,203,256 | 2 | YES |
| 194,203,256 | 1 | NO |
| 194,203,257 | 2 | YES |
| 194,203,252 | 1 | NO |
| 194,203,252 | 2 | YES |
| 194,203,252 | 1 | NO |
| 194,203,273 | 1 | NO |
| 177,193,208 | 1 | NO |
| 193,208,261 | 2 | YES |
| 193,208,288 | 2 | YES |
| 193,208,287 | 2 | YES |
| 150,194,209 | 1 | NO |
| 194,209,273 | 2 | YES |
| 194,209,296 | 2 | YES |
| 194,209,284 | 2 | YES |
| 194,209,271 | 2 | YES |
| 194,209,279 | 1 | NO |
| 194,209,279 | 1 | NO |
| 151,256 | 2 | YES |

| | | |
| ---: | ---: | :--- |
| 151,256 | 2 | YES |
| 194,209 | 2 | YES |
| 194,209 | 2 | YES |
| 194,209,291 | 2 | YES |
| 194,209,299 | 2 | YES |
| 194,209,289 | 2 | YES |
| 183,209,297 | 2 | YES |
| 183,209,299 | 1 | NO |
| 209,297 | 2 | YES |
| 188,190,204,274 | 1 | NO |
| 189,319 | 2 | YES |
| 204,279 | 2 | YES |
| 204,279 | 2 | YES |
| 187,192,207 | 1 | NO |
| 193,209,298 | 2 | YES |
| 176,193,209 | 1 | NO |
| 194,273 | 0 | NO |
| 155,193,203 | 1 | NO |
| 156,193,207 | 2 | YES |
| 194,209,278 | 2 | YES |
| 194,209,278 | 2 | YES |
| 194,208,278 | 1 | NO |
| 189,199,279 | 2 | YES |
| 194,209,281 | 2 | YES |
| 194,209,289 | 2 | YES |
| 194,209,264 | 2 | YES |
| 83,208 | 1 | NO |
| 194,209,295 | 2 | YES |
| 194,209,288 | 2 | YES |
| 194,209,287 | 2 | YES |
| 194,209,287 | 2 | YES |
| 194,209,288 | 2 | YES |
| 194,209,288 | 2 | YES |
| 194,209,287 | 2 | YES |
| 193,209,284 | 1 | NO |
| 193,209,290 | 2 | YES |
| 185,193,209 | 2 | YES |
| 77,193,209 | 1 | NO |
| 193,209,286 | 2 | YES |
| 193,209,243 | 2 | YES |
| 194,209,297 | 2 | YES |
| 194,209,297 | 2 | YES |
| 194,208,421 | 2 | YES |
| 194,208,421 | 2 | YES |
| 194,207,274 | 1 | NO |
| 164,192,206 | 2 | YES |
| 162,193,207 | 2 | YES |
| 194,211,269 | 2 | YES |

| | | |
|---|---|---|
| 144,193,212 | 2 | YES |
| 147,193,206 | 1 | NO |
| 146,193,206 | 1 | NO |
| 194,209,290,294 | 2 | YES |
| 194,209,282 | 2 | YES |
| 194,209,282 | 2 | YES |
| 193,208,267 | 2 | YES |
| 194,209,266 | 2 | YES |
| 194,209,266 | 2 | YES |
| 193,208,283 | 2 | YES |
| 193,208,283 | 2 | YES |
| 193,208,283 | 2 | YES |
| 194,209,249 | 2 | YES |
| 194,209,265 | 2 | YES |
| 194,209,291 | 2 | YES |
| 194,209,281 | 2 | YES |
| 194,209,257 | 1 | NO |
| 194,209,268 | 2 | YES |
| 194,209,300 | 2 | YES |
| 194,209,298 | 2 | YES |
| 194,209,297 | 2 | YES |
| 194,209,298 | 2 | YES |
| 194,209,315 | 1 | NO |
| 194,209,311 | 1 | NO |
| 194,209,299 | 2 | YES |
| 193,208,253 | 1 | NO |
| 166,193,199 | 1 | NO |
| 187,207,246 | 2 | YES |
| 187,207,246 | 2 | YES |
| 189,193,207 | 1 | NO |
| 197,202,283 | 2 | YES |
| 197,202,284 | 2 | YES |
| 194,209,276 | 2 | YES |
| 194,209,276 | 2 | YES |
| 194,209,276 | 2 | YES |
| 194,209,276 | 2 | YES |
| 194,208,277 | 1 | NO |
| 194,208,273 | 2 | YES |
| 194,208,421 | 2 | YES |
| 198,203,286 | 2 | YES |
| 198,203,289 | 2 | YES |
| 194,209,226 | 2 | YES |
| 194,209,284 | 2 | YES |
| 192,207,296 | 2 | YES |
| 192,207,291 | 2 | YES |
| 192,207,296 | 2 | YES |
| 194,259 | 0 | NO |
| 175,188,201 | 2 | YES |

| | | |
| ---: | ---: | :--- |
| 129,300 | 2 | YES |
| 129,169 | 1 | NO |
| 195,210,272 | 2 | YES |
| 194,209,283 | 2 | YES |
| 181,189,202 | 2 | YES |
| 180,189,202 | 2 | YES |
| 189,195,202 | 2 | YES |
| 177,189,202 | 1 | NO |
| 154,193,212 | 1 | NO |
| 194,199,274 | 2 | YES |
| 194,209,293 | 1 | NO |
| 193,246 | 2 | YES |
| 149,193 | 1 | NO |
| 149,193 | 1 | NO |
| 192,213,280 | 2 | YES |
| 195,210,291 | 2 | YES |
| 194,209,300 | 2 | YES |
| 194,209,280 | 2 | YES |
| 194,209,280 | 2 | YES |
| 194,209,229 | 2 | YES |
| 194,209 | 1 | NO |
| 194,209,297 | 1 | NO |
| 194,209,298 | 1 | NO |
| 194,286 | 2 | YES |
| 188,209,292 | 2 | YES |
| 185,198,300 | 1 | NO |
| 185,198,267 | 2 | YES |
| 193,203,280 | 2 | YES |
| 193,203,298 | 2 | YES |
| 194,209,276 | 2 | YES |
| 112,292 | 2 | YES |
| 194,209,276 | 2 | YES |
| 194,209,281 | 2 | YES |
| 77,292 | 2 | YES |
| 194,209,291 | 2 | YES |
| 200,215,278 | 2 | YES |
| 194,209,273 | 2 | YES |
| 194,209,269 | 2 | YES |
| 194,199,266 | 2 | YES |
| 194,199,300 | 2 | YES |
| 188,209,284 | 2 | YES |
| 194,207,289 | 2 | YES |
| 194,207,290 | 2 | YES |
| 194,207,290 | 2 | YES |
| 194,208,282 | 1 | NO |
| 194,208,278 | 1 | NO |
| 191,219,254 | 1 | NO |
| 174,194,209 | 2 | YES |

| | | |
|---:|---:|:---|
| 174,194,209 | 2 | YES |
| 194,209,288 | 1 | NO |
| 190,210,283 | 2 | YES |
| 183,203,292 | 1 | NO |
| 194,209,283 | 2 | YES |
| 194,209,283 | 2 | YES |
| 194,209,283 | 2 | YES |
| 194,195,209,288 | 2 | YES |
| 189,202,293 | 2 | YES |
| 189,202,299 | 1 | NO |
| 192,207,297 | 1 | NO |
| 192,207,297 | 1 | NO |
| 192,207,297 | 1 | NO |
| 192,207,297 | 1 | NO |
| 192,207,301 | 2 | YES |
| 192,207,301 | 1 | NO |
| 193,194,208 | 1 | NO |
| 189,198,200 | 2 | YES |
| 189,200,229 | 2 | YES |
| 189,200,229 | 2 | YES |
| 189,200,229 | 2 | YES |
| 194,209,299 | 2 | YES |
| 191,200 | 1 | NO |
| 191,200 | 1 | NO |
| 170,193,206 | 2 | YES |
| 162,193,210 | 2 | YES |
| 156,193,210 | 1 | NO |
| 194,204,268 | 2 | YES |
| 190,205,286 | 2 | YES |
| 194,209,287 | 2 | YES |
| 194,209,297 | 2 | YES |
| 194,209,290 | 2 | YES |
| 194,209,292 | 2 | YES |
| 194,209,297 | 2 | YES |
| 194,279 | 2 | YES |
| 194,285 | 2 | YES |
| 194,293 | 1 | NO |
| 194,270 | 2 | YES |
| 194,209,296 | 2 | YES |
| 194,209,301 | 1 | NO |
| 189,205,282 | 1 | NO |
| 189,205,334 | 1 | NO |
| 59,188,204 | 1 | NO |
| 59,188,204 | 1 | NO |
| 64,188,204 | 1 | NO |
| 194,210,283 | 2 | YES |
| 194,209,276 | 2 | YES |
| 194,209,276 | 2 | YES |

| | | |
| --- | --- | --- |
| 194,209,266 | 1 | NO |
| 62,192,220 | 2 | YES |
| 198,297 | 2 | YES |
| 198,297 | 2 | YES |
| 185,198,300 | 2 | YES |
| 188,204,209 | 2 | YES |
| 168,193,207 | 1 | NO |
| 194,210,274 | 2 | YES |
| 205,281 | 2 | YES |
| 205,281 | 2 | YES |
| 205,281 | 2 | YES |
| 205,301 | 2 | YES |
| 205,281 | 2 | YES |
| 63,188,209 | 2 | YES |
| 194,209,270 | 2 | YES |
| 194,209,270 | 2 | YES |
| 194,209,271 | 1 | NO |
| 194,209,280 | 2 | YES |
| 194,209,282 | 2 | YES |
| 194,209,261 | 2 | YES |
| 194,209,277 | 2 | YES |
| 76,188,209 | 1 | NO |
| 188,209,287 | 2 | YES |
| 188,209,261 | 2 | YES |
| 74,188,209 | 1 | NO |
| 188,209,297 | 2 | YES |
| 175,194,208,277 | 2 | YES |
| 189,216,293 | 2 | YES |
| 189,204,294 | 2 | YES |
| 193,209,287 | 2 | YES |
| 193,209,287 | 2 | YES |
| 192,205,221 | 1 | NO |
| 194,204 | 1 | NO |
| 194,285 | 1 | NO |
| 181,193 | 1 | NO |
| 192,195,206,263 | 1 | NO |
| 193,196,207,264 | 1 | NO |
| 192,195,206,263 | 1 | NO |
| 192,195,206,266 | 1 | NO |
| 192,195,206,266 | 1 | NO |
| 192,195,206,275 | 1 | NO |
| 192,195,206,266 | 1 | NO |
| 192,195,206,264 | 1 | NO |
| 192,195,206,265 | 1 | NO |
| 191,194,208,269 | 1 | NO |
| 191,194,208,269 | 1 | NO |
| 194 | 1 | NO |
| 279 | 2 | YES |

| | | |
|---:|---:|---|
| 279 | 2 | YES |
| 194,296 | 1 | NO |
| 194,296 | 1 | NO |
| 246 | 1 | NO |
| 74 | 2 | YES |
| 186 | 2 | YES |
| 299 | 2 | YES |
| 298 | 2 | YES |
| 294 | 2 | YES |
| 294 | 2 | YES |
| 295 | 2 | YES |
| 294 | 2 | YES |
| 273 | 2 | YES |
| 273 | 2 | YES |
| 316 | 2 | YES |
| 298 | 2 | YES |
| 292 | 2 | YES |
| 295 | 2 | YES |
| 270 | 2 | YES |
| 277 | 1 | NO |
| 284 | 2 | YES |
| 290 | 2 | YES |
| 213 | 2 | YES |
| 176 | 2 | YES |
| 296 | 2 | YES |
| 256 | 2 | YES |
| 256 | 2 | YES |
| 188,255 | 2 | YES |
| 256 | 2 | YES |
| 255 | 2 | YES |
| 256 | 2 | YES |
| 284 | 2 | YES |
| 256 | 2 | YES |
| 296 | 1 | NO |
| 254 | 2 | YES |
| 295 | 1 | NO |
| 181 | 2 | YES |
| 181 | 2 | YES |
| 181 | 2 | YES |
| 182 | 2 | YES |
| 278 | 2 | YES |
| 270 | 2 | YES |
| 291 | 1 | NO |
| 281 | 2 | YES |
| 184 | 0 | NO |
| 181 | 0 | NO |
| 184 | 0 | NO |
| 184 | 0 | NO |

| | | |
| --- | --- | --- |
| 279,206,186 | 2 | YES |

| n_HLbos_records | HLbos_status_summary | HLbos_only_annotation |
|---:|---|---|
| 1 | Lost:1 | NO |
| 1 | Lost:1 | NO |
| 1 | Lost:1 | NO |
| 1 | Lost:1 | NO |
| 1 | Lost:1 | NO |
| 1 | Lost:1 | NO |
| 1 | Lost:1 | NO |
| 1 | Lost:1 | NO |
| 1 | Lost:1 | NO |
| 1 | Lost:1 | NO |
| 1 | Lost:1 | NO |
| 1 | Lost:1 | NO |
| 1 | Lost:1 | NO |
| 1 | Lost:1 | NO |
| 1 | Lost:1 | NO |
| 1 | Lost:1 | NO |
| 1 | Lost:1 | NO |
| 1 | Lost:1 | NO |
| 1 | Uncertain Loss:1 | NO |
| 1 | Lost:1 | NO |
| 1 | Lost:1 | NO |
| 1 | Lost:1 | NO |
| 1 | Lost:1 | NO |
| 1 | Lost:1 | NO |
| 1 | Lost:1 | NO |
| 1 | Lost:1 | NO |
| 1 | Lost:1 | NO |
| 1 | Lost:1 | NO |
| 1 | Lost:1 | NO |
| 1 | Lost:1 | NO |
| 1 | Lost:1 | NO |
| 0 | NONE | NO |
| 1 | Lost:1 | NO |
| 1 | Lost:1 | NO |
| 1 | Lost:1 | NO |
| 1 | Lost:1 | NO |
| 1 | Lost:1 | NO |
| 1 | Lost:1 | NO |
| 1 | Lost:1 | NO |
| 1 | Lost:1 | NO |
| 1 | Lost:1 | NO |
| 1 | Lost:1 | NO |
| 1 | Lost:1 | NO |
| 1 | Lost:1 | NO |
| 1 | Lost:1 | NO |
| 1 | Lost:1 | NO |
| 1 | Lost:1 | NO |

| | | |
|---:|---|---|
| 1 | Lost:1 | NO |
| 1 | Lost:1 | NO |
| 1 | Intact:1 | NO |
| 1 | Lost:1 | NO |
| 1 | Lost:1 | NO |
| 1 | Intact:1 | NO |
| 1 | Intact:1 | NO |
| 1 | Intact:1 | NO |
| 1 | Intact:1 | NO |
| 2 | Intact:1;Paralogous Projection:1 | NO |
| 1 | Lost:1 | NO |
| 2 | Lost:1;Uncertain Loss:1 | NO |
| 1 | Lost:1 | NO |
| 1 | Lost:1 | NO |
| 1 | Lost:1 | NO |
| 1 | Lost:1 | NO |
| 1 | Lost:1 | NO |
| 1 | Lost:1 | NO |
| 1 | Lost:1 | NO |
| 1 | Lost:1 | NO |
| 1 | Lost:1 | NO |
| 1 | Lost:1 | NO |
| 1 | Uncertain Loss:1 | NO |
| 1 | Lost:1 | NO |
| 1 | Lost:1 | NO |
| 1 | Lost:1 | NO |
| 1 | Lost:1 | NO |
| 1 | Lost:1 | NO |
| 1 | Lost:1 | NO |
| 1 | Lost:1 | NO |
| 1 | Lost:1 | NO |
| 1 | Lost:1 | NO |
| 1 | Uncertain Loss:1 | NO |
| 1 | Lost:1 | NO |
| 1 | Fully Intact:1 | NO |
| 1 | Uncertain Loss:1 | NO |
| 1 | Uncertain Loss:1 | NO |
| 1 | Fully Intact:1 | NO |
| 1 | Fully Intact:1 | NO |
| 1 | Fully Intact:1 | NO |
| 1 | Uncertain Loss:1 | NO |
| 0 | NONE | NO |
| 0 | NONE | NO |
| 1 | Lost:1 | NO |
| 1 | Lost:1 | NO |
| 1 | Lost:1 | NO |
| 1 | Lost:1 | NO |
| 1 | Uncertain Loss:1 | NO |

| | | |
|---:|---|---|
| 2 | Uncertain Loss:2 | NO |
| 1 | Uncertain Loss:1 | NO |
| 1 | Lost:1 | NO |
| 1 | Lost:1 | NO |
| 1 | Lost:1 | NO |
| 1 | Lost:1 | NO |
| 1 | Lost:1 | NO |
| 1 | Lost:1 | NO |
| 1 | Intact:1 | NO |
| 1 | Intact:1 | NO |
| 1 | Intact:1 | NO |
| 1 | Lost:1 | NO |
| 1 | Lost:1 | NO |
| 1 | Lost:1 | NO |
| 1 | Lost:1 | NO |
| 1 | Lost:1 | NO |
| 1 | Lost:1 | NO |
| 1 | Lost:1 | NO |
| 1 | Lost:1 | NO |
| 1 | Lost:1 | NO |
| 1 | Lost:1 | NO |
| 1 | Lost:1 | NO |
| 1 | Lost:1 | NO |
| 1 | Lost:1 | NO |
| 1 | Lost:1 | NO |
| 1 | Lost:1 | NO |
| 1 | Lost:1 | NO |
| 1 | Lost:1 | NO |
| 1 | Lost:1 | NO |
| 1 | Lost:1 | NO |
| 1 | Lost:1 | NO |
| 1 | Lost:1 | NO |
| 0 | NONE | NO |
| 1 | Lost:1 | NO |
| 1 | Lost:1 | NO |
| 2 | Lost:1;Uncertain Loss:1 | NO |
| 1 | Intact:1 | NO |
| 1 | Intact:1 | NO |
| 1 | Lost:1 | NO |
| 1 | Lost:1 | NO |
| 1 | Lost:1 | NO |
| 1 | Lost:1 | NO |
| 1 | Lost:1 | NO |
| 1 | Uncertain Loss:1 | NO |
| 1 | Lost:1 | NO |
| 1 | Lost:1 | NO |
| 1 | Lost:1 | NO |
| 2 | Intact:1;Lost:1 | NO |

| | | |
| --- | --- | --- |
| 0 | NONE | NO |
| 1 | Lost:1 | NO |
| 1 | Lost:1 | NO |
| 1 | Intact:1 | NO |
| 1 | Lost:1 | NO |
| 1 | Lost:1 | NO |
| 1 | Lost:1 | NO |
| 1 | Lost:1 | NO |
| 1 | Lost:1 | NO |
| 1 | Lost:1 | NO |
| 1 | Lost:1 | NO |
| 1 | Lost:1 | NO |
| 1 | Lost:1 | NO |
| 1 | Lost:1 | NO |
| 1 | Lost:1 | NO |
| 1 | Lost:1 | NO |
| 1 | Lost:1 | NO |
| 2 | Fully Intact:1;Lost:1 | NO |
| 1 | Lost:1 | NO |
| 1 | Lost:1 | NO |
| 1 | Lost:1 | NO |
| 1 | Lost:1 | NO |
| 1 | Lost:1 | NO |
| 1 | Lost:1 | NO |
| 1 | Lost:1 | NO |
| 1 | Lost:1 | NO |
| 1 | Lost:1 | NO |
| 1 | Lost:1 | NO |
| 1 | Lost:1 | NO |
| 1 | Lost:1 | NO |
| 1 | Intact:1 | NO |
| 1 | Lost:1 | NO |
| 1 | Lost:1 | NO |
| 1 | Lost:1 | NO |
| 1 | Lost:1 | NO |
| 1 | Lost:1 | NO |
| 1 | Lost:1 | NO |
| 1 | Lost:1 | NO |
| 1 | Lost:1 | NO |
| 1 | Lost:1 | NO |
| 1 | Lost:1 | NO |
| 1 | Lost:1 | NO |
| 1 | Lost:1 | NO |
| 1 | Intact:1 | NO |
| 1 | Lost:1 | NO |
| 1 | Lost:1 | NO |
| 1 | Lost:1 | NO |
| 1 | Lost:1 | NO |

| | | |
|---:|---|---|
| 1 | Lost:1 | NO |
| 1 | Lost:1 | NO |
| 1 | Lost:1 | NO |
| 1 | Lost:1 | NO |
| 0 | NONE | NO |
| 0 | NONE | NO |
| 1 | Uncertain Loss:1 | NO |
| 1 | Lost:1 | NO |
| 1 | Lost:1 | NO |
| 1 | Lost:1 | NO |
| 1 | Lost:1 | NO |
| 1 | Lost:1 | NO |
| 1 | Lost:1 | NO |
| 1 | Lost:1 | NO |
| 1 | Lost:1 | NO |
| 1 | Lost:1 | NO |
| 0 | NONE | NO |
| 1 | Lost:1 | NO |
| 1 | Lost:1 | NO |
| 1 | Lost:1 | NO |
| 1 | Lost:1 | NO |
| 1 | Lost:1 | NO |
| 1 | Lost:1 | NO |
| 1 | Lost:1 | NO |
| 1 | Lost:1 | NO |
| 1 | Lost:1 | NO |
| 1 | Lost:1 | NO |
| 1 | Lost:1 | NO |
| 1 | Lost:1 | NO |
| 1 | Lost:1 | NO |
| 1 | Lost:1 | NO |
| 1 | Lost:1 | NO |
| 1 | Lost:1 | NO |
| 1 | Lost:1 | NO |
| 1 | Lost:1 | NO |
| 1 | Lost:1 | NO |
| 1 | Lost:1 | NO |
| 1 | Lost:1 | NO |
| 1 | Lost:1 | NO |
| 1 | Lost:1 | NO |
| 1 | Lost:1 | NO |
| 1 | Lost:1 | NO |
| 1 | Lost:1 | NO |
| 1 | Lost:1 | NO |
| 1 | Lost:1 | NO |
| 1 | Lost:1 | NO |
| 1 | Intact:1 | NO |
| 1 | Uncertain Loss:1 | NO |

| | | |
|---:|---|---|
| 2 | Lost:2 | NO |
| 1 | Intact:1 | NO |
| 1 | Lost:1 | NO |
| 1 | Lost:1 | NO |
| 1 | Intact:1 | NO |
| 1 | Intact:1 | NO |
| 1 | Lost:1 | NO |
| 1 | Lost:1 | NO |
| 1 | Lost:1 | NO |
| 1 | Lost:1 | NO |
| 1 | Lost:1 | NO |
| 1 | Lost:1 | NO |
| 1 | Lost:1 | NO |
| 1 | Lost:1 | NO |
| 1 | Lost:1 | NO |
| 1 | Lost:1 | NO |
| 1 | Lost:1 | NO |
| 1 | Lost:1 | NO |
| 1 | Lost:1 | NO |
| 1 | Lost:1 | NO |
| 1 | Lost:1 | NO |
| 1 | Lost:1 | NO |
| 1 | Lost:1 | NO |
| 1 | Lost:1 | NO |
| 1 | Lost:1 | NO |
| 1 | Lost:1 | NO |
| 1 | Lost:1 | NO |
| 1 | Lost:1 | NO |
| 1 | Lost:1 | NO |
| 1 | Lost:1 | NO |
| 1 | Lost:1 | NO |
| 1 | Lost:1 | NO |
| 1 | Lost:1 | NO |
| 1 | Lost:1 | NO |
| 1 | Lost:1 | NO |
| 1 | Lost:1 | NO |
| 1 | Lost:1 | NO |
| 1 | Lost:1 | NO |
| 1 | Lost:1 | NO |
| 1 | Lost:1 | NO |
| 1 | Lost:1 | NO |
| 1 | Lost:1 | NO |
| 1 | Uncertain Loss:1 | NO |
| 1 | Lost:1 | NO |
| 1 | Lost:1 | NO |
| 1 | Lost:1 | NO |
| 1 | Lost:1 | NO |
| 1 | Lost:1 | NO |

| | | |
|---:|---|---|
| 1 | Lost:1 | NO |
| 2 | Intact:1;Lost:1 | NO |
| 1 | Lost:1 | NO |
| 1 | Lost:1 | NO |
| 1 | Lost:1 | NO |
| 1 | Lost:1 | NO |
| 1 | Lost:1 | NO |
| 1 | Lost:1 | NO |
| 2 | Lost:1;Uncertain Loss:1 | NO |
| 1 | Lost:1 | NO |
| 1 | Lost:1 | NO |
| 1 | Lost:1 | NO |
| 1 | Lost:1 | NO |
| 1 | Lost:1 | NO |
| 1 | Intact:1 | NO |
| 1 | Lost:1 | NO |
| 1 | Lost:1 | NO |
| 1 | Lost:1 | NO |
| 1 | Lost:1 | NO |
| 1 | Lost:1 | NO |
| 2 | Lost:2 | NO |
| 1 | Lost:1 | NO |
| 1 | Lost:1 | NO |
| 1 | Lost:1 | NO |
| 1 | Lost:1 | NO |
| 1 | Lost:1 | NO |
| 1 | Lost:1 | NO |
| 1 | Lost:1 | NO |
| 1 | Lost:1 | NO |
| 1 | Lost:1 | NO |
| 1 | Lost:1 | NO |
| 1 | Lost:1 | NO |
| 1 | Lost:1 | NO |
| 1 | Lost:1 | NO |
| 1 | Lost:1 | NO |
| 1 | Lost:1 | NO |
| 1 | Intact:1 | NO |
| 1 | Lost:1 | NO |
| 1 | Lost:1 | NO |
| 1 | Lost:1 | NO |
| 1 | Lost:1 | NO |
| 1 | Lost:1 | NO |
| 0 | NONE | NO |
| 1 | Lost:1 | NO |
| 1 | Intact:1 | NO |
| 1 | Lost:1 | NO |
| 1 | Lost:1 | NO |
| 1 | Lost:1 | NO |

| | | |
| --- | --- | --- |
| 2 | Lost:2 | NO |
| 1 | Lost:1 | NO |
| 1 | Lost:1 | NO |
| 2 | Lost:2 | NO |
| 1 | Lost:1 | NO |
| 1 | Lost:1 | NO |
| 1 | Lost:1 | NO |
| 1 | Lost:1 | NO |
| 1 | Lost:1 | NO |
| 1 | Lost:1 | NO |
| 1 | Lost:1 | NO |
| 1 | Lost:1 | NO |
| 1 | Lost:1 | NO |
| 1 | Lost:1 | NO |
| 1 | Lost:1 | NO |
| 1 | Lost:1 | NO |
| 1 | Lost:1 | NO |
| 1 | Lost:1 | NO |
| 1 | Lost:1 | NO |
| 1 | Intact:1 | NO |
| 1 | Lost:1 | NO |
| 1 | Lost:1 | NO |
| 1 | Lost:1 | NO |
| 1 | Lost:1 | NO |
| 1 | Uncertain Loss:1 | NO |
| 1 | Lost:1 | NO |
| 1 | Lost:1 | NO |
| 1 | Lost:1 | NO |
| 1 | Intact:1 | NO |
| 1 | Intact:1 | NO |
| 1 | Intact:1 | NO |
| 1 | Lost:1 | NO |
| 1 | Lost:1 | NO |
| 1 | Lost:1 | NO |
| 1 | Lost:1 | NO |
| 1 | Lost:1 | NO |
| 2 | Intact:1;Lost:1 | NO |
| 1 | Lost:1 | NO |
| 1 | Lost:1 | NO |
| 1 | Lost:1 | NO |
| 1 | Lost:1 | NO |
| 1 | Lost:1 | NO |
| 1 | Lost:1 | NO |
| 1 | Lost:1 | NO |
| 1 | Lost:1 | NO |
| 1 | Lost:1 | NO |
| 1 | Lost:1 | NO |
| 2 | Lost:1;Uncertain Loss:1 | NO |

| | | |
|---|---|---|
| 1 | Intact:1 | NO |
| 1 | Intact:1 | NO |
| 1 | Lost:1 | NO |
| 1 | Lost:1 | NO |
| 1 | Lost:1 | NO |
| 1 | Lost:1 | NO |
| 1 | Lost:1 | NO |
| 1 | Lost:1 | NO |
| 1 | Lost:1 | NO |
| 1 | Lost:1 | NO |
| 1 | Lost:1 | NO |
| 1 | Lost:1 | NO |
| 1 | Lost:1 | NO |
| 1 | Lost:1 | NO |
| 1 | Lost:1 | NO |
| 1 | Lost:1 | NO |
| 1 | Lost:1 | NO |
| 1 | Lost:1 | NO |
| 1 | Lost:1 | NO |
| 1 | Lost:1 | NO |
| 1 | Lost:1 | NO |
| 1 | Lost:1 | NO |
| 1 | Lost:1 | NO |
| 1 | Lost:1 | NO |
| 2 | Lost:2 | NO |
| 1 | Lost:1 | NO |
| 1 | Lost:1 | NO |
| 1 | Lost:1 | NO |
| 1 | Lost:1 | NO |
| 1 | Lost:1 | NO |
| 1 | Lost:1 | NO |
| 1 | Lost:1 | NO |
| 1 | Lost:1 | NO |
| 1 | Lost:1 | NO |
| 1 | Lost:1 | NO |
| 1 | Lost:1 | NO |
| 1 | Lost:1 | NO |
| 1 | Lost:1 | NO |
| 1 | Lost:1 | NO |
| 1 | Lost:1 | NO |
| 1 | Lost:1 | NO |
| 1 | Lost:1 | NO |
| 1 | Lost:1 | NO |
| 1 | Lost:1 | NO |
| 1 | Lost:1 | NO |
| 1 | Lost:1 | NO |
| 1 | Lost:1 | NO |
| 1 | Lost:1 | NO |

| | | |
|---:|---|---|
| 1 | Lost:1 | NO |
| 1 | Lost:1 | NO |
| 1 | Lost:1 | NO |
| 1 | Lost:1 | NO |
| 1 | Lost:1 | NO |
| 1 | Lost:1 | NO |
| 1 | Lost:1 | NO |
| 1 | Lost:1 | NO |
| 1 | Lost:1 | NO |
| 1 | Lost:1 | NO |
| 1 | Uncertain Loss:1 | NO |
| 1 | Lost:1 | NO |
| 1 | Lost:1 | NO |
| 1 | Lost:1 | NO |
| 1 | Lost:1 | NO |
| 1 | Lost:1 | NO |
| 1 | Lost:1 | NO |
| 1 | Lost:1 | NO |
| 1 | Lost:1 | NO |
| 1 | Lost:1 | NO |
| 1 | Lost:1 | NO |
| 1 | Lost:1 | NO |
| 1 | Lost:1 | NO |
| 1 | Lost:1 | NO |
| 1 | Lost:1 | NO |
| 1 | Lost:1 | NO |
| 1 | Lost:1 | NO |
| 1 | Lost:1 | NO |
| 1 | Lost:1 | NO |
| 1 | Uncertain Loss:1 | NO |
| 1 | Uncertain Loss:1 | NO |
| 1 | Uncertain Loss:1 | NO |
| 1 | Uncertain Loss:1 | NO |
| 1 | Uncertain Loss:1 | NO |
| 1 | Uncertain Loss:1 | NO |
| 1 | Lost:1 | NO |
| 1 | Uncertain Loss:1 | NO |
| 1 | Uncertain Loss:1 | NO |
| 1 | Uncertain Loss:1 | NO |
| 1 | Uncertain Loss:1 | NO |
| 1 | Lost:1 | NO |
| 1 | Lost:1 | NO |
| 1 | Lost:1 | NO |
| 1 | Lost:1 | NO |
| 1 | Lost:1 | NO |
| 1 | Lost:1 | NO |
| 1 | Lost:1 | NO |
| 1 | Lost:1 | NO |

| | | |
| --- | --- | --- |
| 1 | Lost:1 | NO |
| 1 | Lost:1 | NO |
| 1 | Lost:1 | NO |
| 1 | Lost:1 | NO |
| 1 | Lost:1 | NO |
| 1 | Lost:1 | NO |
| 1 | Lost:1 | NO |
| 1 | Lost:1 | NO |
| 1 | Lost:1 | NO |
| 1 | Lost:1 | NO |
| 1 | Lost:1 | NO |
| 1 | Lost:1 | NO |
| 1 | Lost:1 | NO |
| 1 | Lost:1 | NO |
| 1 | Lost:1 | NO |
| 1 | Lost:1 | NO |
| 1 | Lost:1 | NO |
| 2 | Intact:1;Lost:1 | NO |
| 0 | NONE | NO |
| 1 | Lost:1 | NO |
| 1 | Lost:1 | NO |
| 1 | Lost:1 | NO |
| 1 | Lost:1 | NO |
| 1 | Lost:1 | NO |
| 1 | Lost:1 | NO |
| 1 | Lost:1 | NO |
| 1 | Lost:1 | NO |
| 1 | Lost:1 | NO |
| 1 | Lost:1 | NO |
| 1 | Lost:1 | NO |
| 1 | Lost:1 | NO |
| 1 | Lost:1 | NO |
| 2 | Fully Intact:1;Lost:1 | NO |
| 1 | Lost:1 | NO |
| 1 | Lost:1 | NO |
| 1 | Lost:1 | NO |
| 1 | Lost:1 | NO |
| 1 | Lost:1 | NO |
| 1 | Lost:1 | NO |
| 1 | Lost:1 | NO |
| 1 | Lost:1 | NO |
| 1 | Lost:1 | NO |
| 1 | Lost:1 | NO |
| 1 | Lost:1 | NO |
| 1 | Lost:1 | NO |
| 1 | Lost:1 | NO |
| 1 | Lost:1 | NO |
| 1 | Lost:1 | NO |

| | | |
|---|---|---|
| 1 | Lost:1 | NO |
| 1 | Uncertain Loss:1 | NO |
| 1 | Lost:1 | NO |
| 1 | Intact:1 | NO |
| 1 | Intact:1 | NO |
| 1 | Uncertain Loss:1 | NO |
| 1 | Lost:1 | NO |
| 1 | Lost:1 | NO |
| 1 | Uncertain Loss:1 | NO |
| 1 | Lost:1 | NO |
| 1 | Lost:1 | NO |
| 1 | Lost:1 | NO |
| 1 | Uncertain Loss:1 | NO |
| 1 | Intact:1 | NO |
| 1 | Lost:1 | NO |
| 1 | Lost:1 | NO |
| 1 | Lost:1 | NO |
| 1 | Lost:1 | NO |
| 1 | Lost:1 | NO |
| 1 | Lost:1 | NO |
| 1 | Intact:1 | NO |
| 1 | Intact:1 | NO |
| 1 | Lost:1 | NO |
| 1 | Lost:1 | NO |
| 1 | Lost:1 | NO |
| 1 | Lost:1 | NO |
| 1 | Lost:1 | NO |
| 1 | Lost:1 | NO |
| 1 | Lost:1 | NO |
| 1 | Lost:1 | NO |
| 1 | Intact:1 | NO |
| 1 | Lost:1 | NO |
| 1 | Lost:1 | NO |
| 1 | Lost:1 | NO |
| 1 | Uncertain Loss:1 | NO |
| 1 | Lost:1 | NO |
| 1 | Lost:1 | NO |
| 1 | Lost:1 | NO |
| 1 | Lost:1 | NO |
| 1 | Lost:1 | NO |
| 1 | Lost:1 | NO |
| 1 | Lost:1 | NO |
| 1 | Lost:1 | NO |
| 1 | Lost:1 | NO |
| 1 | Lost:1 | NO |
| 1 | Lost:1 | NO |
| 1 | Lost:1 | NO |
| 1 | Lost:1 | NO |

| | | |
|---|---|---|
| 1 | Lost:1 | NO |
| 1 | Intact:1 | NO |
| 1 | Lost:1 | NO |
| 0 | NONE | NO |
| 1 | Lost:1 | NO |
| 1 | Lost:1 | NO |
| 1 | Lost:1 | NO |
| 1 | Lost:1 | NO |
| 1 | Lost:1 | NO |
| 1 | Lost:1 | NO |
| 1 | Lost:1 | NO |
| 1 | Lost:1 | NO |
| 1 | Lost:1 | NO |
| 1 | Lost:1 | NO |
| 1 | Lost:1 | NO |
| 1 | Lost:1 | NO |
| 1 | Lost:1 | NO |
| 1 | Lost:1 | NO |
| 2 | Lost:2 | NO |
| 2 | Lost:2 | NO |
| 1 | Lost:1 | NO |
| 1 | Lost:1 | NO |
| 1 | Intact:1 | NO |
| 1 | Lost:1 | NO |
| 1 | Intact:1 | NO |
| 1 | Lost:1 | NO |
| 1 | Lost:1 | NO |
| 1 | Lost:1 | NO |
| 1 | Lost:1 | NO |
| 1 | Lost:1 | NO |
| 1 | Lost:1 | NO |
| 1 | Lost:1 | NO |
| 1 | Lost:1 | NO |
| 1 | Lost:1 | NO |
| 1 | Lost:1 | NO |
| 1 | Lost:1 | NO |
| 1 | Lost:1 | NO |
| 1 | Lost:1 | NO |
| 1 | Lost:1 | NO |
| 1 | Lost:1 | NO |
| 1 | Lost:1 | NO |
| 1 | Lost:1 | NO |
| 1 | Lost:1 | NO |
| 1 | Lost:1 | NO |
| 1 | Lost:1 | NO |
| 1 | Lost:1 | NO |
| 1 | Lost:1 | NO |
| 1 | Lost:1 | NO |

| | | |
| ---: | --- | --- |
| 1 | Lost:1 | NO |
| 1 | Lost:1 | NO |
| 1 | Lost:1 | NO |
| 1 | Lost:1 | NO |
| 1 | Intact:1 | NO |
| 1 | Lost:1 | NO |
| 1 | Lost:1 | NO |
| 1 | Lost:1 | NO |
| 1 | Lost:1 | NO |
| 1 | Lost:1 | NO |
| 1 | Lost:1 | NO |
| 1 | Lost:1 | NO |
| 1 | Lost:1 | NO |
| 1 | Lost:1 | NO |
| 1 | Lost:1 | NO |
| 1 | Lost:1 | NO |
| 1 | Lost:1 | NO |
| 1 | Lost:1 | NO |
| 1 | Lost:1 | NO |
| 1 | Lost:1 | NO |
| 1 | Lost:1 | NO |
| 1 | Lost:1 | NO |
| 1 | Lost:1 | NO |
| 1 | Lost:1 | NO |
| 1 | Lost:1 | NO |
| 1 | Lost:1 | NO |
| 1 | Lost:1 | NO |
| 1 | Lost:1 | NO |
| 1 | Lost:1 | NO |
| 1 | Lost:1 | NO |
| 1 | Lost:1 | NO |
| 1 | Lost:1 | NO |
| 1 | Lost:1 | NO |
| 1 | Lost:1 | NO |
| 1 | Lost:1 | NO |
| 1 | Lost:1 | NO |
| 1 | Lost:1 | NO |
| 1 | Lost:1 | NO |
| 1 | Lost:1 | NO |
| 1 | Lost:1 | NO |
| 1 | Lost:1 | NO |
| 1 | Lost:1 | NO |
| 1 | Lost:1 | NO |
| 1 | Lost:1 | NO |
| 1 | Lost:1 | NO |
| 1 | Lost:1 | NO |
| 1 | Lost:1 | NO |
| 1 | Lost:1 | NO |

| | | |
|---:|---|---|
| 0 | NONE | NO |
| 1 | Lost:1 | NO |
| 1 | Lost:1 | NO |
| 1 | Lost:1 | NO |
| 1 | Lost:1 | NO |
| 1 | Lost:1 | NO |
| 1 | Lost:1 | NO |
| 1 | Lost:1 | NO |
| 1 | Lost:1 | NO |
| 1 | Lost:1 | NO |
| 1 | Intact:1 | NO |
| 1 | Lost:1 | NO |
| 1 | Lost:1 | NO |
| 1 | Lost:1 | NO |
| 1 | Lost:1 | NO |
| 1 | Lost:1 | NO |
| 1 | Lost:1 | NO |
| 1 | Uncertain Loss:1 | NO |
| 1 | Lost:1 | NO |
| 1 | Lost:1 | NO |
| 1 | Lost:1 | NO |
| 1 | Lost:1 | NO |
| 1 | Lost:1 | NO |
| 1 | Lost:1 | NO |
| 1 | Lost:1 | NO |
| 1 | Lost:1 | NO |
| 1 | Lost:1 | NO |
| 1 | Lost:1 | NO |
| 1 | Lost:1 | NO |
| 1 | Intact:1 | NO |
| 1 | Intact:1 | NO |
| 1 | Lost:1 | NO |
| 1 | Lost:1 | NO |
| 1 | Lost:1 | NO |
| 1 | Lost:1 | NO |
| 1 | Intact:1 | NO |
| 1 | Intact:1 | NO |
| 1 | Lost:1 | NO |
| 1 | Lost:1 | NO |
| 1 | Lost:1 | NO |
| 1 | Paralogous Projection:1 | NO |
| 1 | Lost:1 | NO |
| 1 | Lost:1 | NO |
| 1 | Lost:1 | NO |
| 1 | Lost:1 | NO |
| 1 | Lost:1 | NO |
| 1 | Lost:1 | NO |
| 1 | Lost:1 | NO |

| | | |
| --- | --- | --- |
| 1 | Lost:1 | NO |
| 1 | Lost:1 | NO |
| 1 | Lost:1 | NO |
| 1 | Lost:1 | NO |
| 1 | Lost:1 | NO |
| 1 | Lost:1 | NO |
| 1 | Lost:1 | NO |
| 1 | Lost:1 | NO |
| 1 | Lost:1 | NO |
| 1 | Lost:1 | NO |
| 1 | Lost:1 | NO |
| 1 | Lost:1 | NO |
| 1 | Lost:1 | NO |
| 1 | Lost:1 | NO |
| 1 | Lost:1 | NO |
| 1 | Lost:1 | NO |
| 2 | Lost:2 | NO |
| 1 | Lost:1 | NO |
| 1 | Lost:1 | NO |
| 1 | Lost:1 | NO |
| 1 | Lost:1 | NO |
| 1 | Uncertain Loss:1 | NO |
| 1 | Lost:1 | NO |
| 1 | Lost:1 | NO |
| 1 | Lost:1 | NO |
| 1 | Lost:1 | NO |
| 1 | Lost:1 | NO |
| 1 | Lost:1 | NO |
| 1 | Lost:1 | NO |
| 1 | Lost:1 | NO |
| 1 | Lost:1 | NO |
| 1 | Lost:1 | NO |
| 1 | Lost:1 | NO |
| 1 | Lost:1 | NO |
| 1 | Lost:1 | NO |
| 1 | Lost:1 | NO |
| 1 | Lost:1 | NO |
| 1 | Lost:1 | NO |
| 1 | Lost:1 | NO |
| 1 | Lost:1 | NO |
| 1 | Lost:1 | NO |
| 1 | Lost:1 | NO |
| 1 | Lost:1 | NO |
| 1 | Lost:1 | NO |
| 1 | Lost:1 | NO |
| 1 | Lost:1 | NO |
| 1 | Lost:1 | NO |
| 1 | Lost:1 | NO |

| | | |
|---:|---|---|
| 1 | Lost:1 | NO |
| 1 | Uncertain Loss:1 | NO |
| 1 | Lost:1 | NO |
| 2 | Lost:2 | NO |
| 1 | Lost:1 | NO |
| 1 | Lost:1 | NO |
| 1 | Lost:1 | NO |
| 1 | Lost:1 | NO |
| 1 | Lost:1 | NO |
| 1 | Lost:1 | NO |
| 1 | Lost:1 | NO |
| 1 | Lost:1 | NO |
| 1 | Lost:1 | NO |
| 1 | Lost:1 | NO |
| 1 | Lost:1 | NO |
| 1 | Lost:1 | NO |
| 1 | Lost:1 | NO |
| 1 | Intact:1 | NO |
| 1 | Lost:1 | NO |
| 1 | Lost:1 | NO |
| 1 | Lost:1 | NO |
| 1 | Lost:1 | NO |
| 1 | Lost:1 | NO |
| 1 | Lost:1 | NO |
| 1 | Lost:1 | NO |
| 1 | Lost:1 | NO |
| 1 | Lost:1 | NO |
| 1 | Lost:1 | NO |
| 1 | Lost:1 | NO |
| 1 | Lost:1 | NO |
| 1 | Lost:1 | NO |
| 1 | Lost:1 | NO |
| 1 | Lost:1 | NO |
| 1 | Lost:1 | NO |
| 1 | Lost:1 | NO |
| 1 | Lost:1 | NO |
| 1 | Lost:1 | NO |
| 1 | Lost:1 | NO |
| 1 | Lost:1 | NO |
| 1 | Lost:1 | NO |
| 1 | Lost:1 | NO |
| 1 | Lost:1 | NO |
| 1 | Lost:1 | NO |
| 1 | Lost:1 | NO |
| 1 | Lost:1 | NO |
| 1 | Lost:1 | NO |
| 2 | Lost:2 | NO |
| 1 | Intact:1 | NO |

| | | |
|---:|---|---|
| 1 | Lost:1 | NO |
| 1 | Intact:1 | NO |
| 1 | Lost:1 | NO |
| 1 | Lost:1 | NO |
| 1 | Lost:1 | NO |
| 1 | Lost:1 | NO |
| 1 | Intact:1 | NO |
| 1 | Lost:1 | NO |
| 1 | Uncertain Loss:1 | NO |
| 1 | Lost:1 | NO |
| 1 | Lost:1 | NO |
| 1 | Lost:1 | NO |
| 1 | Lost:1 | NO |
| 1 | Lost:1 | NO |
| 1 | Lost:1 | NO |
| 1 | Lost:1 | NO |
| 1 | Lost:1 | NO |
| 1 | Lost:1 | NO |
| 1 | Lost:1 | NO |
| 1 | Uncertain Loss:1 | NO |
| 0 | NONE | NO |
| 1 | Lost:1 | NO |
| 1 | Lost:1 | NO |
| 1 | Lost:1 | NO |
| 1 | Lost:1 | NO |
| 1 | Lost:1 | NO |
| 1 | Intact:1 | NO |
| 1 | Lost:1 | NO |
| 1 | Lost:1 | NO |
| 1 | Lost:1 | NO |
| 1 | Lost:1 | NO |
| 1 | Lost:1 | NO |
| 1 | Lost:1 | NO |
| 1 | Lost:1 | NO |
| 1 | Lost:1 | NO |
| 1 | Lost:1 | NO |
| 1 | Lost:1 | NO |
| 1 | Lost:1 | NO |
| 1 | Lost:1 | NO |
| 1 | Lost:1 | NO |
| 1 | Lost:1 | NO |
| 1 | Lost:1 | NO |
| 1 | Lost:1 | NO |
| 1 | Lost:1 | NO |
| 2 | Lost:2 | NO |
| 1 | Lost:1 | NO |
| 1 | Lost:1 | NO |
| 1 | Lost:1 | NO |

| | | |
|---:|---|---|
| 1 | Lost:1 | NO |
| 1 | Lost:1 | NO |
| 1 | Lost:1 | NO |
| 1 | Lost:1 | NO |
| 1 | Lost:1 | NO |
| 1 | Lost:1 | NO |
| 1 | Lost:1 | NO |
| 1 | Lost:1 | NO |
| 1 | Lost:1 | NO |
| 1 | Lost:1 | NO |
| 1 | Lost:1 | NO |
| 1 | Lost:1 | NO |
| 1 | Lost:1 | NO |
| 1 | Lost:1 | NO |
| 1 | Lost:1 | NO |
| 1 | Lost:1 | NO |
| 1 | Lost:1 | NO |
| 1 | Lost:1 | NO |
| 1 | Lost:1 | NO |
| 1 | Lost:1 | NO |
| 1 | Lost:1 | NO |
| 1 | Lost:1 | NO |
| 1 | Lost:1 | NO |
| 1 | Lost:1 | NO |
| 1 | Lost:1 | NO |
| 1 | Lost:1 | NO |
| 1 | Lost:1 | NO |
| 1 | Intact:1 | NO |
| 1 | Lost:1 | NO |
| 1 | Lost:1 | NO |
| 1 | Lost:1 | NO |
| 1 | Lost:1 | NO |
| 1 | Lost:1 | NO |
| 1 | Lost:1 | NO |
| 1 | Lost:1 | NO |
| 1 | Lost:1 | NO |
| 1 | Lost:1 | NO |
| 1 | Lost:1 | NO |
| 1 | Lost:1 | NO |
| 1 | Lost:1 | NO |
| 1 | Lost:1 | NO |
| 1 | Lost:1 | NO |
| 1 | Lost:1 | NO |
| 1 | Lost:1 | NO |
| 1 | Lost:1 | NO |
| 1 | Lost:1 | NO |
| 1 | Lost:1 | NO |
| 1 | Lost:1 | NO |

| | | |
|---:|---|---|
| 1 | Lost:1 | NO |
| 1 | Lost:1 | NO |
| 1 | Lost:1 | NO |
| 1 | Lost:1 | NO |
| 1 | Lost:1 | NO |
| 1 | Lost:1 | NO |
| 1 | Lost:1 | NO |
| 1 | Lost:1 | NO |
| 1 | Lost:1 | NO |
| 1 | Lost:1 | NO |
| 1 | Lost:1 | NO |
| 1 | Lost:1 | NO |
| 1 | Lost:1 | NO |
| 1 | Lost:1 | NO |
| 1 | Lost:1 | NO |
| 1 | Lost:1 | NO |
| 1 | Lost:1 | NO |
| 1 | Uncertain Loss:1 | NO |
| 1 | Lost:1 | NO |
| 1 | Lost:1 | NO |
| 1 | Lost:1 | NO |
| 1 | Lost:1 | NO |
| 1 | Lost:1 | NO |
| 1 | Lost:1 | NO |
| 1 | Lost:1 | NO |
| 1 | Lost:1 | NO |
| 2 | Lost:2 | NO |
| 1 | Lost:1 | NO |
| 1 | Lost:1 | NO |
| 1 | Lost:1 | NO |
| 1 | Lost:1 | NO |
| 1 | Intact:1 | NO |
| 0 | NONE | NO |
| 1 | Fully Intact:1 | NO |
| 1 | Fully Intact:1 | NO |
| 2 | Fully Intact:1;Lost:1 | NO |
| 2 | Fully Intact:1;Lost:1 | NO |
| 2 | Fully Intact:1;Lost:1 | NO |
| 2 | Fully Intact:1;Lost:1 | NO |
| 2 | Fully Intact:1;Lost:1 | NO |
| 2 | Fully Intact:1;Lost:1 | NO |
| 2 | Fully Intact:1;Lost:1 | NO |
| 2 | Fully Intact:1;Lost:1 | NO |
| 2 | Fully Intact:1;Lost:1 | NO |
| 2 | Fully Intact:1;Lost:1 | NO |
| 2 | Fully Intact:1;Lost:1 | NO |
| 1 | Lost:1 | YES |
| 1 | Lost:1 | YES |

| | | |
|---:|---|---|
| 1 | Lost:1 | YES |
| 2 | Lost:1;Uncertain Loss:1 | YES |
| 2 | Lost:1;Uncertain Loss:1 | YES |
| 1 | Lost:1 | YES |
| 1 | Lost:1 | YES |
| 1 | Lost:1 | YES |
| 1 | Lost:1 | YES |
| 1 | Lost:1 | YES |
| 1 | Lost:1 | YES |
| 1 | Lost:1 | YES |
| 1 | Lost:1 | YES |
| 1 | Lost:1 | YES |
| 1 | Lost:1 | YES |
| 1 | Lost:1 | YES |
| 1 | Lost:1 | YES |
| 1 | Lost:1 | YES |
| 1 | Lost:1 | YES |
| 1 | Lost:1 | YES |
| 1 | Lost:1 | YES |
| 1 | Lost:1 | YES |
| 1 | Lost:1 | YES |
| 1 | Lost:1 | YES |
| 1 | Lost:1 | YES |
| 1 | Lost:1 | YES |
| 1 | Lost:1 | YES |
| 1 | Lost:1 | YES |
| 1 | Lost:1 | YES |
| 2 | Intact:1;Lost:1 | YES |
| 1 | Lost:1 | YES |
| 1 | Lost:1 | YES |
| 1 | Lost:1 | YES |
| 1 | Lost:1 | YES |
| 1 | Lost:1 | YES |
| 1 | Lost:1 | YES |
| 1 | Lost:1 | YES |
| 1 | Lost:1 | YES |
| 1 | Lost:1 | YES |
| 1 | Lost:1 | YES |
| 1 | Lost:1 | YES |
| 1 | Lost:1 | YES |
| 1 | Lost:1 | YES |
| 1 | Lost:1 | YES |
| 1 | Lost:1 | YES |
| 1 | Lost:1 | YES |
| 1 | Fully Intact:1 | YES |
| 1 | Fully Intact:1 | YES |
| 1 | Fully Intact:1 | YES |
| 1 | Fully Intact:1 | YES |

| | | |
|---|---|---|
| 1 | Uncertain Loss:1 | NO |

| HLbos_disagrees_with_other_annotations | HLbos_only_fully_intact_annotation |
| --- | --- |
| YES | NO |
| YES | NO |
| YES | NO |
| YES | NO |
| YES | NO |
| YES | NO |
| YES | NO |
| YES | NO |
| YES | NO |
| YES | NO |
| YES | NO |
| NO | NO |
| NO | NO |
| YES | NO |
| YES | NO |
| YES | NO |
| YES | NO |
| YES | NO |
| YES | NO |
| YES | NO |
| YES | NO |
| YES | NO |
| YES | NO |
| YES | NO |
| NO | NO |
| YES | NO |
| YES | NO |
| YES | NO |
| NO | NO |
| YES | NO |
| YES | NO |
| NO | NO |
| YES | NO |
| YES | NO |
| YES | NO |
| NO | NO |
| YES | NO |
| YES | NO |
| NO | NO |
| NO | NO |
| NO | NO |
| NO | NO |
| NO | NO |
| NO | NO |
| YES | NO |
| YES | NO |
| YES | NO |

| | |
| --- | --- |
| YES | NO |
| YES | NO |
| NO | NO |
| YES | NO |
| YES | NO |
| NO | NO |
| NO | NO |
| NO | NO |
| NO | NO |
| NO | NO |
| YES | NO |
| YES | NO |
| YES | NO |
| YES | NO |
| YES | NO |
| YES | NO |
| YES | NO |
| YES | NO |
| YES | NO |
| YES | NO |
| YES | NO |
| YES | NO |
| YES | NO |
| YES | NO |
| YES | NO |
| YES | NO |
| YES | NO |
| YES | NO |
| YES | NO |
| NO | NO |
| YES | NO |
| YES | NO |
| YES | NO |
| YES | NO |
| NO | NO |
| YES | NO |
| YES | NO |
| NO | NO |
| NO | NO |
| NO | NO |
| YES | NO |
| NO | NO |
| NO | NO |
| YES | NO |
| YES | NO |
| YES | NO |
| YES | NO |
| YES | NO |

| | |
| --- | --- |
| YES | NO |
| YES | NO |
| YES | NO |
| YES | NO |
| YES | NO |
| YES | NO |
| YES | NO |
| YES | NO |
| YES | NO |
| YES | NO |
| YES | NO |
| YES | NO |
| YES | NO |
| YES | NO |
| YES | NO |
| YES | NO |
| YES | NO |
| YES | NO |
| YES | NO |
| YES | NO |
| YES | NO |
| YES | NO |
| YES | NO |
| YES | NO |
| YES | NO |
| YES | NO |
| YES | NO |
| YES | NO |
| YES | NO |
| YES | NO |
| YES | NO |
| YES | NO |
| NO | NO |
| YES | NO |
| YES | NO |
| YES | NO |
| NO | NO |
| NO | NO |
| YES | NO |
| YES | NO |
| NO | NO |
| YES | NO |
| YES | NO |
| YES | NO |
| YES | NO |
| YES | NO |
| YES | NO |
| YES | NO |

| | |
|---|---|
| NO | NO |
| NO | NO |
| NO | NO |
| YES | NO |
| NO | NO |
| NO | NO |
| NO | NO |
| YES | NO |
| YES | NO |
| YES | NO |
| YES | NO |
| YES | NO |
| YES | NO |
| YES | NO |
| YES | NO |
| YES | NO |
| YES | NO |
| NO | NO |
| YES | NO |
| YES | NO |
| YES | NO |
| YES | NO |
| YES | NO |
| YES | NO |
| YES | NO |
| NO | NO |
| NO | NO |
| NO | NO |
| NO | NO |
| NO | NO |
| YES | NO |
| YES | NO |
| YES | NO |
| YES | NO |
| YES | NO |
| YES | NO |
| NO | NO |
| YES | NO |
| YES | NO |
| YES | NO |
| YES | NO |
| YES | NO |
| NO | NO |
| NO | NO |
| YES | NO |
| YES | NO |
| NO | NO |
| YES | NO |

| | |
| --- | --- |
| YES | NO |
| YES | NO |
| YES | NO |
| YES | NO |
| NO | NO |
| NO | NO |
| YES | NO |
| YES | NO |
| YES | NO |
| YES | NO |
| YES | NO |
| YES | NO |
| YES | NO |
| YES | NO |
| YES | NO |
| YES | NO |
| NO | NO |
| YES | NO |
| YES | NO |
| YES | NO |
| YES | NO |
| NO | NO |
| YES | NO |
| YES | NO |
| YES | NO |
| YES | NO |
| YES | NO |
| YES | NO |
| NO | NO |
| NO | NO |
| YES | NO |
| YES | NO |
| YES | NO |
| YES | NO |
| YES | NO |
| YES | NO |
| YES | NO |
| YES | NO |
| YES | NO |
| YES | NO |
| YES | NO |
| YES | NO |
| NO | NO |
| YES | NO |
| YES | NO |
| YES | NO |
| NO | NO |
| YES | NO |

| | |
| --- | --- |
| YES | NO |
| NO | NO |
| YES | NO |
| YES | NO |
| NO | NO |
| NO | NO |
| YES | NO |
| YES | NO |
| YES | NO |
| NO | NO |
| YES | NO |
| YES | NO |
| YES | NO |
| YES | NO |
| YES | NO |
| YES | NO |
| YES | NO |
| YES | NO |
| YES | NO |
| YES | NO |
| YES | NO |
| YES | NO |
| YES | NO |
| YES | NO |
| YES | NO |
| YES | NO |
| NO | NO |
| YES | NO |
| YES | NO |
| YES | NO |
| YES | NO |
| YES | NO |
| YES | NO |
| YES | NO |
| YES | NO |
| YES | NO |
| YES | NO |
| YES | NO |
| YES | NO |
| YES | NO |
| YES | NO |
| NO | NO |
| YES | NO |
| YES | NO |
| YES | NO |
| YES | NO |
| YES | NO |
| YES | NO |

| | |
|---|---|
| YES | NO |
| NO | NO |
| YES | NO |
| YES | NO |
| YES | NO |
| NO | NO |
| YES | NO |
| YES | NO |
| NO | NO |
| YES | NO |
| YES | NO |
| YES | NO |
| YES | NO |
| YES | NO |
| NO | NO |
| YES | NO |
| YES | NO |
| YES | NO |
| YES | NO |
| YES | NO |
| YES | NO |
| YES | NO |
| NO | NO |
| NO | NO |
| NO | NO |
| YES | NO |
| YES | NO |
| YES | NO |
| YES | NO |
| YES | NO |
| YES | NO |
| YES | NO |
| YES | NO |
| YES | NO |
| YES | NO |
| YES | NO |
| NO | NO |
| YES | NO |
| YES | NO |
| YES | NO |
| NO | NO |
| NO | NO |
| NO | NO |
| YES | NO |
| NO | NO |
| YES | NO |
| YES | NO |
| YES | NO |

| | |
| --- | --- |
| NO | NO |
| YES | NO |
| NO | NO |
| NO | NO |
| YES | NO |
| YES | NO |
| YES | NO |
| YES | NO |
| YES | NO |
| NO | NO |
| YES | NO |
| YES | NO |
| YES | NO |
| YES | NO |
| YES | NO |
| YES | NO |
| YES | NO |
| NO | NO |
| NO | NO |
| NO | NO |
| YES | NO |
| YES | NO |
| YES | NO |
| YES | NO |
| YES | NO |
| YES | NO |
| YES | NO |
| YES | NO |
| YES | NO |
| YES | NO |
| YES | NO |
| NO | NO |
| YES | NO |
| YES | NO |
| NO | NO |
| YES | NO |
| NO | NO |
| YES | NO |
| YES | NO |
| YES | NO |
| YES | NO |
| YES | NO |
| YES | NO |
| YES | NO |
| YES | NO |
| NO | NO |
| NO | NO |
| NO | NO |

| | |
|---|---|
| NO | NO |
| NO | NO |
| NO | NO |
| YES | NO |
| YES | NO |
| YES | NO |
| YES | NO |
| YES | NO |
| YES | NO |
| YES | NO |
| YES | NO |
| YES | NO |
| YES | NO |
| YES | NO |
| YES | NO |
| YES | NO |
| YES | NO |
| YES | NO |
| YES | NO |
| YES | NO |
| YES | NO |
| YES | NO |
| YES | NO |
| YES | NO |
| YES | NO |
| YES | NO |
| YES | NO |
| YES | NO |
| NO | NO |
| NO | NO |
| NO | NO |
| YES | NO |
| YES | NO |
| YES | NO |
| YES | NO |
| YES | NO |
| YES | NO |
| YES | NO |
| YES | NO |
| YES | NO |
| YES | NO |
| YES | NO |
| YES | NO |
| YES | NO |
| YES | NO |
| YES | NO |
| YES | NO |
| YES | NO |

| | |
| --- | --- |
| NO | NO |
| YES | NO |
| YES | NO |
| YES | NO |
| YES | NO |
| YES | NO |
| YES | NO |
| YES | NO |
| YES | NO |
| YES | NO |
| YES | NO |
| YES | NO |
| YES | NO |
| YES | NO |
| YES | NO |
| YES | NO |
| YES | NO |
| YES | NO |
| NO | NO |
| NO | NO |
| NO | NO |
| NO | NO |
| NO | NO |
| NO | NO |
| NO | NO |
| YES | NO |
| YES | NO |
| YES | NO |
| YES | NO |
| YES | NO |
| YES | NO |
| YES | NO |
| YES | NO |
| YES | NO |
| YES | NO |
| YES | NO |
| YES | NO |
| YES | NO |
| YES | NO |
| YES | NO |
| YES | NO |
| YES | NO |
| YES | NO |
| YES | NO |
| YES | NO |
| YES | NO |
| YES | NO |
| YES | NO |

| | |
|---|---|
| NO | NO |
| NO | NO |
| YES | NO |
| NO | NO |
| NO | NO |
| NO | NO |
| NO | NO |
| NO | NO |
| NO | NO |
| YES | NO |
| YES | NO |
| YES | NO |
| YES | NO |
| YES | NO |
| YES | NO |
| YES | NO |
| YES | NO |
| NO | NO |
| NO | NO |
| YES | NO |
| YES | NO |
| YES | NO |
| YES | NO |
| YES | NO |
| YES | NO |
| YES | NO |
| YES | NO |
| YES | NO |
| YES | NO |
| YES | NO |
| YES | NO |
| YES | NO |
| YES | NO |
| YES | NO |
| YES | NO |
| YES | NO |
| YES | NO |
| YES | NO |
| YES | NO |
| YES | NO |
| NO | NO |
| NO | NO |
| NO | NO |
| NO | NO |
| NO | NO |
| NO | NO |
| NO | NO |
| NO | NO |

| | |
|---|---|
| NO | NO |
| YES | NO |
| YES | NO |
| NO | NO |
| NO | NO |
| YES | NO |
| YES | NO |
| YES | NO |
| YES | NO |
| YES | NO |
| YES | NO |
| YES | NO |
| YES | NO |
| NO | NO |
| YES | NO |
| YES | NO |
| YES | NO |
| YES | NO |
| YES | NO |
| YES | NO |
| NO | NO |
| NO | NO |
| YES | NO |
| YES | NO |
| YES | NO |
| YES | NO |
| YES | NO |
| YES | NO |
| YES | NO |
| YES | NO |
| NO | NO |
| YES | NO |
| YES | NO |
| YES | NO |
| YES | NO |
| YES | NO |
| YES | NO |
| YES | NO |
| YES | NO |
| YES | NO |
| YES | NO |
| YES | NO |
| YES | NO |
| YES | NO |
| NO | NO |
| NO | NO |
| YES | NO |
| YES | NO |

| | |
| --- | --- |
| YES | NO |
| NO | NO |
| YES | NO |
| NO | NO |
| YES | NO |
| YES | NO |
| YES | NO |
| YES | NO |
| YES | NO |
| YES | NO |
| YES | NO |
| YES | NO |
| YES | NO |
| YES | NO |
| YES | NO |
| YES | NO |
| YES | NO |
| YES | NO |
| YES | NO |
| YES | NO |
| YES | NO |
| YES | NO |
| NO | NO |
| YES | NO |
| YES | NO |
| YES | NO |
| YES | NO |
| YES | NO |
| YES | NO |
| YES | NO |
| YES | NO |
| YES | NO |
| YES | NO |
| YES | NO |
| YES | NO |
| YES | NO |
| YES | NO |
| YES | NO |
| YES | NO |
| YES | NO |
| YES | NO |
| YES | NO |
| NO | NO |
| NO | NO |
| YES | NO |
| YES | NO |
| YES | NO |
| YES | NO |

| | |
|---|---|
| YES | NO |
| YES | NO |
| YES | NO |
| YES | NO |
| NO | NO |
| YES | NO |
| YES | NO |
| YES | NO |
| YES | NO |
| YES | NO |
| YES | NO |
| YES | NO |
| YES | NO |
| YES | NO |
| YES | NO |
| YES | NO |
| YES | NO |
| YES | NO |
| YES | NO |
| YES | NO |
| YES | NO |
| YES | NO |
| YES | NO |
| YES | NO |
| YES | NO |
| YES | NO |
| YES | NO |
| YES | NO |
| YES | NO |
| YES | NO |
| YES | NO |
| YES | NO |
| YES | NO |
| YES | NO |
| YES | NO |
| YES | NO |
| YES | NO |
| YES | NO |
| YES | NO |
| YES | NO |
| YES | NO |
| YES | NO |
| YES | NO |
| YES | NO |
| YES | NO |
| YES | NO |
| YES | NO |
| YES | NO |

| | |
|---|---|
| NO | NO |
| YES | NO |
| YES | NO |
| YES | NO |
| YES | NO |
| YES | NO |
| YES | NO |
| YES | NO |
| YES | NO |
| NO | NO |
| YES | NO |
| YES | NO |
| YES | NO |
| YES | NO |
| YES | NO |
| YES | NO |
| YES | NO |
| YES | NO |
| YES | NO |
| YES | NO |
| YES | NO |
| YES | NO |
| YES | NO |
| YES | NO |
| YES | NO |
| YES | NO |
| YES | NO |
| YES | NO |
| YES | NO |
| NO | NO |
| NO | NO |
| YES | NO |
| YES | NO |
| YES | NO |
| YES | NO |
| NO | NO |
| NO | NO |
| YES | NO |
| YES | NO |
| YES | NO |
| YES | NO |
| YES | NO |
| YES | NO |
| NO | NO |
| NO | NO |
| YES | NO |
| YES | NO |
| YES | NO |

| | |
|---|---|
| YES | NO |
| YES | NO |
| YES | NO |
| YES | NO |
| YES | NO |
| YES | NO |
| YES | NO |
| YES | NO |
| YES | NO |
| YES | NO |
| YES | NO |
| YES | NO |
| YES | NO |
| YES | NO |
| YES | NO |
| YES | NO |
| YES | NO |
| YES | NO |
| YES | NO |
| YES | NO |
| YES | NO |
| YES | NO |
| YES | NO |
| YES | NO |
| YES | NO |
| YES | NO |
| YES | NO |
| YES | NO |
| YES | NO |
| YES | NO |
| YES | NO |
| YES | NO |
| YES | NO |
| YES | NO |
| YES | NO |
| YES | NO |
| YES | NO |
| YES | NO |
| YES | NO |
| YES | NO |
| YES | NO |
| YES | NO |
| YES | NO |
| YES | NO |
| YES | NO |
| YES | NO |
| YES | NO |
| YES | NO |

| | |
| --- | --- |
| YES | NO |
| YES | NO |
| YES | NO |
| YES | NO |
| YES | NO |
| YES | NO |
| YES | NO |
| YES | NO |
| YES | NO |
| YES | NO |
| YES | NO |
| YES | NO |
| YES | NO |
| YES | NO |
| YES | NO |
| YES | NO |
| YES | NO |
| NO | NO |
| YES | NO |
| YES | NO |
| YES | NO |
| YES | NO |
| YES | NO |
| YES | NO |
| YES | NO |
| YES | NO |
| YES | NO |
| YES | NO |
| YES | NO |
| YES | NO |
| YES | NO |
| YES | NO |
| YES | NO |
| YES | NO |
| YES | NO |
| YES | NO |
| YES | NO |
| YES | NO |
| YES | NO |
| YES | NO |
| YES | NO |
| YES | NO |
| YES | NO |
| NO | NO |
| NO | NO |
| NO | NO |
| YES | NO |
| YES | NO |

| | |
|---|---|
| NO | NO |
| YES | NO |
| YES | NO |
| YES | NO |
| YES | NO |
| YES | NO |
| NO | NO |
| YES | NO |
| YES | NO |
| YES | NO |
| YES | NO |
| YES | NO |
| YES | NO |
| YES | NO |
| NO | NO |
| YES | NO |
| YES | NO |
| YES | NO |
| YES | NO |
| YES | NO |
| NO | NO |
| YES | NO |
| YES | NO |
| YES | NO |
| YES | NO |
| YES | NO |
| NO | NO |
| NO | NO |
| NO | NO |
| YES | NO |
| YES | NO |
| YES | NO |
| YES | NO |
| YES | NO |
| YES | NO |
| YES | NO |
| NO | NO |
| NO | NO |
| YES | NO |
| YES | NO |
| YES | NO |
| YES | NO |
| YES | NO |
| YES | NO |
| YES | NO |
| YES | NO |
| YES | NO |
| YES | NO |

| | |
| --- | --- |
| YES | NO |
| YES | NO |
| NO | NO |
| NO | NO |
| YES | NO |
| YES | NO |
| YES | NO |
| YES | NO |
| YES | NO |
| YES | NO |
| YES | NO |
| YES | NO |
| YES | NO |
| YES | NO |
| YES | NO |
| YES | NO |
| YES | NO |
| YES | NO |
| YES | NO |
| YES | NO |
| YES | NO |
| YES | NO |
| YES | NO |
| YES | NO |
| YES | NO |
| YES | NO |
| YES | NO |
| NO | NO |
| NO | NO |
| YES | NO |
| YES | NO |
| YES | NO |
| YES | NO |
| YES | NO |
| YES | NO |
| YES | NO |
| YES | NO |
| YES | NO |
| YES | NO |
| YES | NO |
| YES | NO |
| YES | NO |
| YES | NO |
| YES | NO |
| YES | NO |
| YES | NO |
| YES | NO |
| YES | NO |

| | |
| --- | --- |
| YES | NO |
| YES | NO |
| YES | NO |
| YES | NO |
| YES | NO |
| YES | NO |
| YES | NO |
| YES | NO |
| YES | NO |
| YES | NO |
| YES | NO |
| YES | NO |
| YES | NO |
| YES | NO |
| YES | NO |
| YES | NO |
| YES | NO |
| YES | NO |
| YES | NO |
| YES | NO |
| YES | NO |
| YES | NO |
| YES | NO |
| YES | NO |
| YES | NO |
| YES | NO |
| YES | NO |
| YES | NO |
| YES | NO |
| YES | NO |
| YES | NO |
| NO | NO |
| NO | NO |
| YES | YES |
| YES | YES |
| YES | YES |
| YES | YES |
| YES | YES |
| YES | YES |
| YES | YES |
| YES | YES |
| YES | YES |
| YES | YES |
| YES | YES |
| YES | YES |
| YES | YES |
| NO | NO |
| NO | NO |

| | |
|---|---|
| NO | NO |
| NO | NO |
| NO | NO |
| NO | NO |
| NO | NO |
| NO | NO |
| NO | NO |
| NO | NO |
| NO | NO |
| NO | NO |
| NO | NO |
| NO | NO |
| NO | NO |
| NO | NO |
| NO | NO |
| NO | NO |
| NO | NO |
| NO | NO |
| NO | NO |
| NO | NO |
| NO | NO |
| NO | NO |
| NO | NO |
| NO | NO |
| NO | NO |
| NO | NO |
| NO | NO |
| NO | NO |
| NO | NO |
| NO | NO |
| NO | NO |
| NO | NO |
| NO | NO |
| NO | NO |
| NO | NO |
| NO | NO |
| NO | NO |
| NO | NO |
| NO | NO |
| NO | NO |
| NO | NO |
| NO | NO |
| NO | NO |
| NO | NO |
| NO | YES |
| NO | YES |
| NO | YES |
| NO | YES |

| | |
| --- | --- |
| YES | NO |

| note | n_nonHLbos_lost | n_nonHLbos_uncertain_loss |
|---|---|---|
| | 0 | 0 |
| | 0 | 0 |
| | 0 | 0 |
| | 0 | 0 |
| | 0 | 0 |
| | 0 | 0 |
| | 0 | 0 |
| | 0 | 0 |
| | 0 | 0 |
| | 0 | 0 |
| | 0 | 0 |
| | 2 | 0 |
| | 2 | 0 |
| | 0 | 0 |
| | 0 | 0 |
| | 0 | 1 |
| | 0 | 1 |
| | 0 | 0 |
| | 0 | 0 |
| | 0 | 1 |
| | 0 | 0 |
| | 0 | 0 |
| | 0 | 0 |
| | 0 | 0 |
| | 2 | 0 |
| | 0 | 0 |
| | 0 | 0 |
| | 0 | 0 |
| | 2 | 0 |
| | 0 | 2 |
| | 0 | 0 |
| | 0 | 0 |
| | 0 | 0 |
| | 0 | 0 |
| | 0 | 0 |
| | 2 | 0 |
| | 0 | 0 |
| | 0 | 0 |
| | 2 | 0 |
| | 2 | 0 |
| | 2 | 0 |
| | 2 | 0 |
| | 2 | 0 |
| | 2 | 0 |
| | 0 | 0 |
| | 0 | 0 |
| | 0 | 0 |

| | | |
|---|---|---|
| | 0 | 2 |
| | 0 | 2 |
| | 0 | 0 |
| | 0 | 0 |
| | 0 | 2 |
| | 0 | 0 |
| | 0 | 0 |
| | 0 | 0 |
| | 0 | 0 |
| | 0 | 0 |
| | 0 | 0 |
| | 0 | 0 |
| | 0 | 0 |
| | 0 | 0 |
| | 0 | 0 |
| | 0 | 0 |
| | 0 | 0 |
| | 0 | 0 |
| | 0 | 0 |
| | 0 | 0 |
| | 0 | 0 |
| | 0 | 0 |
| | 0 | 0 |
| | 0 | 0 |
| | 0 | 0 |
| | 0 | 0 |
| | 0 | 0 |
| | 0 | 0 |
| | 0 | 0 |
| | 2 | 0 |
| | 0 | 0 |
| | 0 | 0 |
| | 0 | 0 |
| | 0 | 0 |
| | 0 | 0 |
| | 0 | 0 |
| | 0 | 0 |
| | 0 | 0 |
| | 0 | 0 |
| | 0 | 0 |
| | 0 | 0 |
| | 0 | 0 |
| | 0 | 0 |
| | 0 | 1 |
| | 0 | 0 |
| | 0 | 0 |
| | 0 | 0 |
| | 0 | 0 |

| | | |
|---|---|---|
| | 0 | 0 |
| | 0 | 0 |
| | 0 | 0 |
| | 0 | 0 |
| | 0 | 0 |
| | 0 | 0 |
| | 0 | 0 |
| | 0 | 2 |
| | 0 | 1 |
| | 0 | 1 |
| | 0 | 1 |
| | 0 | 0 |
| | 0 | 0 |
| | 0 | 0 |
| | 0 | 0 |
| | 0 | 0 |
| | 0 | 0 |
| | 0 | 0 |
| | 0 | 0 |
| | 0 | 0 |
| | 0 | 0 |
| | 0 | 2 |
| | 0 | 0 |
| | 0 | 2 |
| | 0 | 2 |
| | 0 | 0 |
| | 0 | 0 |
| | 0 | 0 |
| | 0 | 0 |
| | 0 | 0 |
| | 0 | 0 |
| | 0 | 0 |
| | 0 | 1 |
| | 0 | 0 |
| | 0 | 0 |
| | 0 | 0 |
| | 0 | 0 |
| | 0 | 0 |
| | 0 | 0 |
| | 0 | 0 |
| | 2 | 0 |
| | 0 | 1 |
| | 0 | 1 |
| | 0 | 0 |
| | 0 | 0 |
| | 0 | 0 |
| | 0 | 0 |
| | 0 | 1 |

| | | |
|---|---|---|
| | 0 | 0 |
| | 2 | 0 |
| | 2 | 0 |
| | 0 | 2 |
| | 1 | 0 |
| | 1 | 0 |
| | 2 | 1 |
| | 0 | 0 |
| | 0 | 0 |
| | 0 | 0 |
| | 0 | 0 |
| | 0 | 0 |
| | 0 | 0 |
| | 0 | 0 |
| | 0 | 0 |
| | 0 | 0 |
| | 0 | 0 |
| | 0 | 0 |
| | 0 | 0 |
| | 0 | 0 |
| | 0 | 0 |
| | 0 | 0 |
| | 0 | 0 |
| | 0 | 0 |
| | 0 | 0 |
| | 2 | 0 |
| | 2 | 0 |
| | 2 | 0 |
| | 2 | 0 |
| | 2 | 0 |
| | 2 | 0 |
| | 0 | 0 |
| | 0 | 0 |
| | 0 | 0 |
| | 0 | 0 |
| | 0 | 0 |
| | 1 | 0 |
| | 0 | 0 |
| | 0 | 0 |
| | 0 | 0 |
| | 0 | 0 |
| | 0 | 0 |
| | 2 | 0 |
| | 0 | 0 |
| | 0 | 0 |
| | 0 | 0 |
| | 2 | 0 |
| | 0 | 0 |

| | | |
|---|---:|---:|
| | 0 | 0 |
| | 0 | 0 |
| | 0 | 0 |
| | 0 | 0 |
| | 0 | 0 |
| | 0 | 0 |
| | 0 | 0 |
| | 0 | 0 |
| | 0 | 0 |
| | 0 | 0 |
| | 0 | 0 |
| | 0 | 0 |
| | 0 | 0 |
| | 0 | 0 |
| | 0 | 0 |
| | 0 | 0 |
| | 0 | 0 |
| | 0 | 0 |
| | 0 | 0 |
| | 0 | 0 |
| | 0 | 0 |
| | 3 | 0 |
| | 0 | 1 |
| | 0 | 1 |
| | 0 | 0 |
| | 0 | 0 |
| | 0 | 0 |
| | 0 | 0 |
| | 2 | 0 |
| | 2 | 0 |
| | 0 | 0 |
| | 0 | 0 |
| | 0 | 0 |
| | 0 | 0 |
| | 0 | 0 |
| | 0 | 0 |
| | 0 | 0 |
| | 0 | 0 |
| | 0 | 0 |
| | 0 | 0 |
| | 0 | 0 |
| | 0 | 0 |
| | 2 | 0 |
| | 0 | 0 |
| | 0 | 0 |
| | 0 | 0 |
| | 0 | 0 |
| | 0 | 0 |

| | | |
|---|---:|---:|
| | 0 | 0 |
| | 0 | 0 |
| | 0 | 2 |
| | 0 | 0 |
| | 0 | 0 |
| | 0 | 0 |
| | 0 | 0 |
| | 0 | 0 |
| | 0 | 0 |
| | 1 | 0 |
| | 0 | 0 |
| | 0 | 0 |
| | 0 | 0 |
| | 0 | 0 |
| | 0 | 0 |
| | 0 | 0 |
| | 0 | 0 |
| | 0 | 0 |
| | 0 | 0 |
| | 0 | 0 |
| | 0 | 0 |
| | 0 | 0 |
| | 0 | 0 |
| | 0 | 0 |
| | 0 | 0 |
| | 0 | 0 |
| | 2 | 0 |
| | 0 | 0 |
| | 0 | 0 |
| | 0 | 0 |
| | 0 | 0 |
| | 0 | 0 |
| | 0 | 0 |
| | 0 | 0 |
| | 0 | 0 |
| | 0 | 0 |
| | 0 | 0 |
| | 0 | 0 |
| | 0 | 0 |
| | 0 | 0 |
| | 0 | 0 |
| | 2 | 0 |
| | 2 | 0 |
| | 0 | 0 |
| | 0 | 0 |
| | 0 | 0 |
| | 0 | 1 |
| | 0 | 0 |

| | | |
|---|---|---|
| | 0 | 0 |
| | 0 | 0 |
| | 0 | 0 |
| | 0 | 0 |
| | 0 | 0 |
| | 1 | 0 |
| | 0 | 0 |
| | 0 | 0 |
| | 0 | 2 |
| | 0 | 2 |
| | 0 | 0 |
| | 0 | 0 |
| | 0 | 0 |
| | 0 | 0 |
| | 0 | 0 |
| | 0 | 1 |
| | 0 | 0 |
| | 0 | 0 |
| | 0 | 0 |
| | 0 | 0 |
| | 0 | 0 |
| | 0 | 0 |
| | 2 | 0 |
| | 2 | 0 |
| | 2 | 0 |
| | 0 | 1 |
| | 0 | 0 |
| | 0 | 0 |
| | 0 | 0 |
| | 0 | 0 |
| | 0 | 0 |
| | 0 | 0 |
| | 0 | 0 |
| | 0 | 0 |
| | 0 | 0 |
| | 0 | 0 |
| | 0 | 0 |
| | 0 | 0 |
| | 0 | 1 |
| | 0 | 0 |
| | 2 | 0 |
| | 2 | 0 |
| | 0 | 0 |
| | 0 | 0 |
| | 0 | 0 |
| | 0 | 0 |
| | 0 | 0 |
| | 0 | 0 |

| | | |
|---|---|---|
| | 2 | 0 |
| | 0 | 0 |
| | 3 | 0 |
| | 3 | 0 |
| | 0 | 0 |
| | 0 | 0 |
| | 0 | 0 |
| | 0 | 0 |
| | 0 | 0 |
| | 2 | 0 |
| | 0 | 0 |
| | 0 | 0 |
| | 0 | 0 |
| | 0 | 0 |
| | 0 | 0 |
| | 0 | 2 |
| | 0 | 2 |
| | 2 | 0 |
| | 1 | 0 |
| | 0 | 0 |
| | 0 | 0 |
| | 0 | 0 |
| | 0 | 0 |
| | 0 | 0 |
| | 0 | 0 |
| | 0 | 2 |
| | 0 | 0 |
| | 0 | 0 |
| | 0 | 2 |
| | 0 | 2 |
| | 0 | 2 |
| | 1 | 0 |
| | 0 | 0 |
| | 0 | 0 |
| | 3 | 0 |
| | 0 | 0 |
| | 0 | 0 |
| | 0 | 1 |
| | 0 | 0 |
| | 0 | 0 |
| | 0 | 0 |
| | 0 | 0 |
| | 0 | 1 |
| | 0 | 0 |
| | 0 | 0 |
| | 2 | 0 |
| | 2 | 0 |
| | 0 | 2 |

| | | |
|---|---|---|
| | 0 | 0 |
| | 0 | 0 |
| | 1 | 0 |
| | 0 | 0 |
| | 0 | 0 |
| | 0 | 0 |
| | 0 | 0 |
| | 0 | 0 |
| | 0 | 0 |
| | 0 | 0 |
| | 0 | 0 |
| | 0 | 0 |
| | 0 | 0 |
| | 0 | 0 |
| | 0 | 0 |
| | 0 | 0 |
| | 0 | 0 |
| | 0 | 0 |
| | 0 | 0 |
| | 0 | 0 |
| | 0 | 2 |
| | 0 | 0 |
| | 0 | 0 |
| | 0 | 0 |
| | 0 | 0 |
| | 0 | 0 |
| | 0 | 0 |
| | 0 | 0 |
| | 2 | 0 |
| | 2 | 0 |
| | 2 | 0 |
| | 0 | 0 |
| | 0 | 0 |
| | 0 | 0 |
| | 0 | 0 |
| | 0 | 0 |
| | 0 | 0 |
| | 0 | 0 |
| | 0 | 0 |
| | 0 | 2 |
| | 0 | 2 |
| | 0 | 0 |
| | 0 | 0 |
| | 0 | 0 |
| | 0 | 0 |
| | 0 | 0 |
| | 0 | 0 |
| | 0 | 0 |

| | | |
|---|---|---|
| | 2 | 0 |
| | 0 | 0 |
| | 0 | 0 |
| | 0 | 0 |
| | 0 | 2 |
| | 0 | 2 |
| | 0 | 0 |
| | 0 | 0 |
| | 0 | 0 |
| | 0 | 0 |
| | 0 | 0 |
| | 0 | 0 |
| | 0 | 0 |
| | 0 | 0 |
| | 0 | 0 |
| | 0 | 0 |
| | 0 | 0 |
| | 0 | 0 |
| | 2 | 0 |
| | 4 | 0 |
| | 2 | 0 |
| | 2 | 0 |
| | 4 | 0 |
| | 2 | 0 |
| | 2 | 0 |
| | 0 | 0 |
| | 0 | 0 |
| | 0 | 0 |
| | 0 | 0 |
| | 0 | 0 |
| | 0 | 0 |
| | 0 | 0 |
| | 0 | 0 |
| | 0 | 0 |
| | 0 | 0 |
| | 0 | 0 |
| | 0 | 0 |
| | 0 | 0 |
| | 0 | 0 |
| | 0 | 0 |
| | 0 | 0 |
| | 0 | 0 |
| | 0 | 0 |
| | 0 | 0 |
| | 0 | 0 |
| | 0 | 0 |
| | 0 | 0 |
| | 0 | 0 |

| | | |
|---|---|---|
| | 2 | 0 |
| | 2 | 0 |
| | 0 | 0 |
| | 2 | 0 |
| | 2 | 0 |
| | 2 | 0 |
| | 2 | 0 |
| | 2 | 0 |
| | 2 | 0 |
| | 0 | 0 |
| | 0 | 0 |
| | 0 | 0 |
| | 0 | 0 |
| | 0 | 2 |
| | 0 | 0 |
| | 0 | 0 |
| | 0 | 0 |
| | 0 | 0 |
| | 0 | 1 |
| | 0 | 0 |
| | 0 | 0 |
| | 0 | 0 |
| | 0 | 0 |
| | 0 | 0 |
| | 0 | 0 |
| | 0 | 0 |
| | 0 | 0 |
| | 0 | 0 |
| | 0 | 0 |
| | 0 | 0 |
| | 0 | 0 |
| | 0 | 0 |
| | 0 | 0 |
| | 0 | 0 |
| | 0 | 0 |
| | 0 | 0 |
| | 0 | 0 |
| | 0 | 0 |
| | 0 | 0 |
| | 0 | 1 |
| | 2 | 0 |
| | 2 | 0 |
| | 2 | 0 |
| | 1 | 0 |
| | 1 | 0 |
| | 2 | 0 |
| | 2 | 0 |
| | 2 | 0 |

| | | |
|---|---|---|
| | 2 | 0 |
| | 0 | 0 |
| | 0 | 0 |
| | 0 | 0 |
| | 0 | 0 |
| | 0 | 0 |
| | 0 | 0 |
| | 0 | 0 |
| | 0 | 0 |
| | 0 | 0 |
| | 0 | 0 |
| | 0 | 0 |
| | 0 | 0 |
| | 0 | 0 |
| | 0 | 0 |
| | 0 | 0 |
| | 0 | 0 |
| | 0 | 0 |
| | 0 | 0 |
| | 0 | 0 |
| | 0 | 0 |
| | 0 | 0 |
| | 0 | 0 |
| | 0 | 0 |
| | 0 | 0 |
| | 0 | 0 |
| | 0 | 0 |
| | 0 | 0 |
| | 0 | 0 |
| | 0 | 0 |
| | 0 | 0 |
| | 0 | 0 |
| | 0 | 0 |
| | 0 | 0 |
| | 0 | 0 |
| | 0 | 0 |
| | 0 | 1 |
| | 0 | 0 |
| | 0 | 0 |
| | 0 | 0 |
| | 0 | 0 |
| | 0 | 0 |
| | 0 | 0 |
| | 0 | 0 |
| | 1 | 0 |
| | 1 | 0 |
| | 0 | 0 |
| | 0 | 0 |

| | | |
|---|---|---|
| | 0 | 0 |
| | 0 | 0 |
| | 0 | 0 |
| | 0 | 0 |
| | 0 | 0 |
| | 0 | 0 |
| | 0 | 0 |
| | 0 | 0 |
| | 0 | 0 |
| | 0 | 2 |
| | 0 | 2 |
| | 0 | 2 |
| | 0 | 0 |
| | 0 | 0 |
| | 0 | 0 |
| | 0 | 0 |
| | 0 | 0 |
| | 0 | 0 |
| | 0 | 0 |
| | 0 | 0 |
| | 0 | 0 |
| | 0 | 3 |
| | 0 | 0 |
| | 0 | 0 |
| | 2 | 0 |
| | 0 | 0 |
| | 0 | 0 |
| | 0 | 0 |
| | 0 | 0 |
| | 0 | 2 |
| | 0 | 0 |
| | 0 | 0 |
| | 0 | 0 |
| | 0 | 0 |
| | 0 | 0 |
| | 0 | 0 |
| | 0 | 0 |
| | 0 | 0 |
| | 0 | 0 |
| | 0 | 0 |
| | 0 | 0 |
| | 0 | 0 |
| | 2 | 0 |
| | 2 | 0 |
| | 0 | 0 |
| | 0 | 0 |
| | 0 | 0 |
| | 0 | 0 |

| | | |
|---|---:|---:|
| | 0 | 0 |
| | 0 | 0 |
| | 0 | 0 |
| | 0 | 0 |
| | 0 | 0 |
| | 0 | 0 |
| | 0 | 0 |
| | 0 | 0 |
| | 0 | 0 |
| | 0 | 0 |
| | 0 | 0 |
| | 0 | 0 |
| | 0 | 0 |
| | 0 | 0 |
| | 0 | 0 |
| | 0 | 0 |
| | 0 | 0 |
| | 0 | 0 |
| | 0 | 0 |
| | 0 | 0 |
| | 0 | 0 |
| | 0 | 0 |
| | 0 | 0 |
| | 0 | 0 |
| | 0 | 0 |
| | 0 | 0 |
| | 0 | 0 |
| | 0 | 0 |
| | 0 | 0 |
| | 0 | 0 |
| | 0 | 0 |
| | 0 | 0 |
| | 0 | 0 |
| | 0 | 0 |
| | 0 | 0 |
| | 0 | 0 |
| | 0 | 0 |
| | 0 | 0 |
| | 0 | 0 |
| | 0 | 0 |
| | 0 | 0 |
| | 0 | 1 |
| | 0 | 0 |
| | 0 | 0 |
| | 0 | 0 |
| | 0 | 0 |
| | 0 | 0 |
| | 0 | 0 |

| | | |
|---|---|---|
| | 0 | 0 |
| | 0 | 0 |
| | 0 | 0 |
| | 0 | 0 |
| | 0 | 0 |
| | 0 | 0 |
| | 0 | 0 |
| | 0 | 0 |
| | 0 | 0 |
| | 2 | 0 |
| | 2 | 0 |
| | 0 | 0 |
| | 0 | 0 |
| | 0 | 0 |
| | 0 | 0 |
| | 0 | 0 |
| | 0 | 0 |
| | 0 | 0 |
| | 0 | 1 |
| | 0 | 1 |
| | 0 | 0 |
| | 0 | 0 |
| | 0 | 0 |
| | 0 | 0 |
| | 0 | 0 |
| | 0 | 0 |
| | 0 | 0 |
| | 0 | 0 |
| | 0 | 0 |
| | 0 | 0 |
| | 0 | 0 |
| | 0 | 0 |
| | 0 | 0 |
| | 0 | 0 |
| | 0 | 0 |
| | 0 | 0 |
| | 0 | 0 |
| | 0 | 0 |
| | 0 | 0 |
| | 0 | 0 |
| | 0 | 0 |
| | 0 | 0 |
| | 0 | 0 |
| | 2 | 0 |
| | 4 | 0 |
| | 0 | 0 |
| | 0 | 0 |
| | 0 | 0 |

| | | |
|---|---|---|
| | 0 | 0 |
| | 0 | 0 |
| | 0 | 0 |
| | 0 | 0 |
| | 0 | 0 |
| | 0 | 0 |
| | 0 | 0 |
| | 0 | 0 |
| | 0 | 0 |
| | 0 | 0 |
| | 0 | 1 |
| | 0 | 0 |
| | 0 | 0 |
| | 0 | 2 |
| | 0 | 0 |
| | 0 | 0 |
| | 0 | 0 |
| | 0 | 0 |
| | 0 | 0 |
| | 0 | 0 |
| | 0 | 0 |
| | 0 | 0 |
| | 0 | 0 |
| | 0 | 2 |
| | 0 | 2 |
| | 0 | 2 |
| | 0 | 1 |
| | 0 | 0 |
| | 0 | 0 |
| | 0 | 0 |
| | 0 | 0 |
| | 0 | 2 |
| | 0 | 0 |
| | 0 | 0 |
| | 0 | 0 |
| | 0 | 0 |
| | 0 | 0 |
| | 0 | 0 |
| | 0 | 0 |
| | 0 | 0 |
| | 0 | 0 |
| | 0 | 0 |
| | 0 | 0 |
| | 0 | 0 |
| | 0 | 0 |
| | 0 | 0 |
| | 0 | 0 |
| | 0 | 0 |

| | | |
|---|---|---|
| | 0 | 0 |
| | 0 | 0 |
| | 0 | 0 |
| | 0 | 0 |
| | 0 | 0 |
| | 0 | 0 |
| | 0 | 0 |
| | 0 | 0 |
| | 0 | 0 |
| | 0 | 0 |
| | 0 | 0 |
| | 0 | 0 |
| | 0 | 0 |
| | 0 | 0 |
| | 0 | 0 |
| | 0 | 0 |
| | 0 | 0 |
| | 0 | 0 |
| | 0 | 0 |
| | 0 | 0 |
| | 0 | 0 |
| | 0 | 0 |
| | 0 | 0 |
| | 0 | 0 |
| | 0 | 0 |
| | 0 | 0 |
| | 0 | 0 |
| | 0 | 0 |
| | 0 | 0 |
| | 0 | 0 |
| | 0 | 2 |
| | 0 | 2 |
| | 0 | 0 |
| | 0 | 0 |
| | 0 | 0 |
| | 0 | 0 |
| | 0 | 0 |
| | 0 | 0 |
| | 0 | 0 |
| | 0 | 0 |
| | 0 | 0 |
| | 0 | 0 |
| | 0 | 0 |
| | 2 | 0 |
| | 2 | 0 |
| | 2 | 0 |
| | 0 | 0 |
| | 2 | 0 |

| | | |
|---|---|---|
| | 1 | 0 |
| | 1 | 0 |
| | 0 | 0 |
| | 0 | 0 |
| | 0 | 0 |
| | 0 | 0 |
| | 0 | 0 |
| | 0 | 0 |
| | 0 | 0 |
| | 0 | 0 |
| | 0 | 0 |
| | 0 | 0 |
| | 0 | 0 |
| | 0 | 0 |
| | 2 | 0 |
| | 0 | 0 |
| | 0 | 0 |
| | 0 | 0 |
| | 0 | 0 |
| | 0 | 0 |
| *Rescued [illegible] | 0 | 0 |
| | 0 | 0 |
| | 0 | 0 |
| | 0 | 1 |
| | 0 | 0 |
| | 0 | 0 |
| | 0 | 0 |
| | 2 | 0 |
| | 2 | 0 |
| | 0 | 0 |
| | 0 | 0 |
| | 0 | 0 |
| | 0 | 0 |
| | 0 | 1 |
| | 0 | 0 |
| | 0 | 2 |
| | 2 | 0 |
| | 2 | 0 |
| | 0 | 0 |
| | 0 | 0 |
| | 0 | 0 |
| | 0 | 0 |
| | 0 | 0 |
| | 0 | 0 |
| | 0 | 0 |
| | 0 | 0 |
| | 0 | 0 |
| | 0 | 2 |

| | | |
|---|---|---|
| | 0 | 2 |
| | 0 | 0 |
| | 2 | 0 |
| | 2 | 0 |
| | 0 | 0 |
| | 0 | 0 |
| | 0 | 0 |
| | 0 | 1 |
| | 0 | 2 |
| | 0 | 0 |
| | 0 | 0 |
| | 0 | 0 |
| | 0 | 0 |
| | 0 | 0 |
| | 0 | 0 |
| | 0 | 0 |
| | 0 | 0 |
| | 0 | 0 |
| | 0 | 0 |
| | 0 | 0 |
| | 0 | 0 |
| | 0 | 0 |
| | 0 | 1 |
| | 0 | 1 |
| | 0 | 0 |
| | 0 | 0 |
| | 0 | 0 |
| | 0 | 1 |
| | 2 | 0 |
| | 0 | 2 |
| | 0 | 0 |
| | 0 | 0 |
| | 0 | 0 |
| | 0 | 0 |
| | 0 | 0 |
| | 0 | 0 |
| | 0 | 0 |
| | 0 | 0 |
| | 0 | 0 |
| | 0 | 0 |
| | 0 | 2 |
| | 0 | 2 |
| | 0 | 0 |
| | 0 | 0 |
| | 0 | 0 |
| | 0 | 0 |
| | 0 | 0 |
| | 0 | 0 |

| | | |
|---|---|---|
| | 0 | 0 |
| | 0 | 0 |
| | 0 | 0 |
| | 0 | 0 |
| | 0 | 0 |
| | 0 | 0 |
| | 0 | 0 |
| | 0 | 0 |
| | 0 | 0 |
| | 0 | 0 |
| | 0 | 0 |
| | 0 | 0 |
| | 0 | 0 |
| | 0 | 0 |
| | 0 | 0 |
| | 0 | 0 |
| | 0 | 0 |
| | 0 | 0 |
| | 0 | 0 |
| | 0 | 0 |
| | 0 | 0 |
| | 0 | 1 |
| | 0 | 1 |
| | 0 | 0 |
| | 0 | 0 |
| | 0 | 0 |
| | 0 | 0 |
| | 0 | 0 |
| | 0 | 0 |
| | 0 | 0 |
| | 0 | 0 |
| | 0 | 0 |
| | 0 | 0 |
| | 0 | 1 |
| | 0 | 1 |
| | 0 | 0 |
| | 0 | 0 |
| | 0 | 0 |
| | 0 | 0 |
| | 0 | 0 |
| | 0 | 0 |
| | 0 | 0 |
| | 0 | 0 |
| | 0 | 0 |
| | 0 | 0 |
| | 0 | 0 |
| | 0 | 0 |
| | 0 | 0 |

| | | |
|---|---|---|
| | 0 | 0 |
| | 0 | 0 |
| | 0 | 0 |
| | 0 | 0 |
| | 0 | 0 |
| | 0 | 0 |
| | 0 | 0 |
| | 0 | 0 |
| | 0 | 0 |
| | 0 | 0 |
| | 0 | 0 |
| | 0 | 0 |
| | 0 | 0 |
| | 0 | 0 |
| | 0 | 0 |
| | 0 | 0 |
| | 0 | 0 |
| | 0 | 0 |
| | 0 | 0 |
| | 0 | 0 |
| | 0 | 0 |
| | 0 | 0 |
| | 0 | 0 |
| | 0 | 0 |
| | 0 | 0 |
| | 0 | 0 |
| | 0 | 0 |
| | 0 | 0 |
| | 0 | 0 |
| | 0 | 0 |
| | 0 | 0 |
| | 0 | 0 |
| | 0 | 0 |
| | 0 | 0 |
| | 0 | 0 |
| | 0 | 0 |
| | 0 | 0 |
| | 0 | 0 |
| | 0 | 0 |
| | 0 | 0 |
| | 0 | 0 |
| | 0 | 0 |
| | 0 | 0 |
| | 0 | 0 |
| | 0 | 0 |
| | 0 | 0 |
| | 0 | 0 |
| | 0 | 0 |

| | | |
|---|---|---|
| No IFNE a | 0 | 0 |
| No IFNE a | 0 | 0 |
| No IFNE a | 0 | 0 |
| No IFNE a | 0 | 0 |
| No IFNE a | 0 | 0 |
| No IFNE a | 0 | 0 |
| No IFNE a | 0 | 0 |
| No IFNE a | 0 | 0 |
| No IFNE a | 0 | 0 |
| No IFNE a | 0 | 0 |
| No IFNE a | 0 | 0 |
| No IFNE a | 0 | 0 |
| No IFNE a | 0 | 0 |
| No IFNE a | 0 | 0 |
| No IFNE a | 0 | 0 |
| | 0 | 0 |
| No IFNE a | 0 | 0 |
| No IFNE a | 0 | 0 |
| No IFNE a | 0 | 0 |
| No IFNE a | 0 | 0 |
| No IFNE a | 0 | 0 |
| No IFNE a | 0 | 0 |

| n_nonHLbos_intact | nonHLbos_records | species_tier |
| --- | --- | --- |
| 2 | 2 | INTACT |
| 2 | 2 | INTACT |
| 2 | 2 | INTACT |
| 2 | 2 | INTACT |
| 2 | 2 | INTACT |
| 2 | 2 | INTACT |
| 2 | 2 | INTACT |
| 2 | 2 | INTACT |
| 2 | 2 | INTACT |
| 2 | 2 | INTACT |
| 2 | 2 | INTACT |
| 0 | 2 | ROBUST PSEUDOGENE |
| 0 | 2 | ROBUST PSEUDOGENE |
| 2 | 2 | INTACT |
| 2 | 2 | INTACT |
| 0 | 1 | WEAK PSEUDOGENE |
| 0 | 1 | WEAK PSEUDOGENE |
| 1 | 1 | INTACT |
| 2 | 2 | INTACT |
| 1 | 2 | INTACT |
| 2 | 2 | INTACT |
| 2 | 2 | INTACT |
| 3 | 3 | INTACT |
| 2 | 2 | INTACT |
| 0 | 2 | ROBUST PSEUDOGENE |
| 2 | 2 | INTACT |
| 2 | 2 | INTACT |
| 2 | 2 | INTACT |
| 0 | 2 | ROBUST PSEUDOGENE |
| 0 | 2 | WEAK PSEUDOGENE |
| 2 | 2 | INTACT |
| 2 | 2 | INTACT |
| 2 | 2 | INTACT |
| 2 | 2 | INTACT |
| 2 | 2 | INTACT |
| 0 | 2 | ROBUST PSEUDOGENE |
| 2 | 2 | INTACT |
| 2 | 2 | INTACT |
| 0 | 2 | ROBUST PSEUDOGENE |
| 0 | 2 | ROBUST PSEUDOGENE |
| 0 | 2 | ROBUST PSEUDOGENE |
| 0 | 2 | ROBUST PSEUDOGENE |
| 0 | 2 | ROBUST PSEUDOGENE |
| 0 | 2 | ROBUST PSEUDOGENE |
| 2 | 2 | INTACT |
| 2 | 2 | INTACT |
| 2 | 2 | INTACT |

| | | |
|---|---|---|
| 0 | 2 | WEAK PSEUDOGENE |
| 0 | 2 | WEAK PSEUDOGENE |
| 2 | 2 | INTACT |
| 2 | 2 | INTACT |
| 0 | 2 | WEAK PSEUDOGENE |
| 2 | 2 | INTACT |
| 2 | 2 | INTACT |
| 2 | 2 | INTACT |
| 2 | 2 | INTACT |
| 2 | 2 | INTACT |
| 2 | 2 | INTACT |
| 2 | 2 | INTACT |
| 2 | 2 | INTACT |
| 2 | 2 | INTACT |
| 2 | 2 | INTACT |
| 2 | 2 | INTACT |
| 2 | 2 | INTACT |
| 2 | 2 | INTACT |
| 2 | 2 | INTACT |
| 2 | 2 | INTACT |
| 2 | 2 | INTACT |
| 2 | 2 | INTACT |
| 2 | 2 | INTACT |
| 2 | 2 | INTACT |
| 2 | 2 | INTACT |
| 2 | 2 | INTACT |
| 2 | 2 | INTACT |
| 1 | 1 | INTACT |
| 1 | 1 | INTACT |
| 0 | 2 | ROBUST PSEUDOGENE |
| 2 | 2 | INTACT |
| 2 | 2 | INTACT |
| 2 | 2 | INTACT |
| 1 | 1 | INTACT |
| 2 | 2 | INTACT |
| 2 | 2 | INTACT |
| 2 | 2 | INTACT |
| 1 | 1 | INTACT |
| 2 | 2 | INTACT |
| 2 | 2 | INTACT |
| 2 | 2 | INTACT |
| 2 | 2 | INTACT |
| 2 | 2 | INTACT |
| 1 | 2 | INTACT |
| 2 | 2 | INTACT |
| 3 | 3 | INTACT |
| 2 | 2 | INTACT |
| 2 | 2 | INTACT |

| | | |
| --- | --- | --- |
| 2 | 2 | INTACT |
| 2 | 2 | INTACT |
| 2 | 2 | INTACT |
| 2 | 2 | INTACT |
| 2 | 2 | INTACT |
| 2 | 2 | INTACT |
| 2 | 2 | INTACT |
| 0 | 2 | WEAK PSEUDOGENE |
| 0 | 1 | WEAK PSEUDOGENE |
| 0 | 1 | WEAK PSEUDOGENE |
| 0 | 1 | WEAK PSEUDOGENE |
| 2 | 2 | INTACT |
| 2 | 2 | INTACT |
| 2 | 2 | INTACT |
| 2 | 2 | INTACT |
| 2 | 2 | INTACT |
| 2 | 2 | INTACT |
| 2 | 2 | INTACT |
| 2 | 2 | INTACT |
| 2 | 2 | INTACT |
| 2 | 2 | INTACT |
| 0 | 2 | WEAK PSEUDOGENE |
| 2 | 2 | INTACT |
| 0 | 2 | WEAK PSEUDOGENE |
| 0 | 2 | WEAK PSEUDOGENE |
| 2 | 2 | INTACT |
| 2 | 2 | INTACT |
| 2 | 2 | INTACT |
| 2 | 2 | INTACT |
| 2 | 2 | INTACT |
| 2 | 2 | INTACT |
| 2 | 2 | INTACT |
| 0 | 1 | WEAK PSEUDOGENE |
| 2 | 2 | INTACT |
| 2 | 2 | INTACT |
| 2 | 2 | INTACT |
| 2 | 2 | INTACT |
| 2 | 2 | INTACT |
| 2 | 2 | INTACT |
| 2 | 2 | INTACT |
| 2 | 4 | INTACT |
| 0 | 1 | WEAK PSEUDOGENE |
| 0 | 1 | WEAK PSEUDOGENE |
| 1 | 1 | INTACT |
| 1 | 1 | INTACT |
| 1 | 1 | INTACT |
| 1 | 1 | INTACT |
| 1 | 2 | INTACT |

| | | |
| --- | --- | --- |
| 2 | 2 | INTACT |
| 0 | 2 | ROBUST PSEUDOGENE |
| 0 | 2 | ROBUST PSEUDOGENE |
| 0 | 2 | WEAK PSEUDOGENE |
| 0 | 1 | ROBUST PSEUDOGENE |
| 0 | 1 | ROBUST PSEUDOGENE |
| 0 | 3 | ROBUST PSEUDOGENE |
| 2 | 2 | INTACT |
| 2 | 2 | INTACT |
| 2 | 2 | INTACT |
| 2 | 2 | INTACT |
| 2 | 2 | INTACT |
| 2 | 2 | INTACT |
| 2 | 2 | INTACT |
| 2 | 2 | INTACT |
| 2 | 2 | INTACT |
| 2 | 2 | INTACT |
| 2 | 2 | INTACT |
| 2 | 2 | INTACT |
| 2 | 2 | INTACT |
| 2 | 2 | INTACT |
| 2 | 2 | INTACT |
| 2 | 2 | INTACT |
| 2 | 2 | INTACT |
| 2 | 2 | INTACT |
| 0 | 2 | ROBUST PSEUDOGENE |
| 0 | 2 | ROBUST PSEUDOGENE |
| 0 | 2 | ROBUST PSEUDOGENE |
| 0 | 2 | ROBUST PSEUDOGENE |
| 0 | 2 | ROBUST PSEUDOGENE |
| 0 | 2 | ROBUST PSEUDOGENE |
| 2 | 2 | INTACT |
| 2 | 2 | INTACT |
| 2 | 2 | INTACT |
| 2 | 2 | INTACT |
| 2 | 2 | INTACT |
| 2 | 3 | INTACT |
| 2 | 2 | INTACT |
| 2 | 2 | INTACT |
| 2 | 2 | INTACT |
| 2 | 2 | INTACT |
| 2 | 2 | INTACT |
| 0 | 2 | ROBUST PSEUDOGENE |
| 2 | 2 | INTACT |
| 2 | 2 | INTACT |
| 2 | 2 | INTACT |
| 0 | 2 | ROBUST PSEUDOGENE |
| 2 | 2 | INTACT |

| | | |
|---|---|---|
| 2 | 2 | INTACT |
| 2 | 2 | INTACT |
| 2 | 2 | INTACT |
| 2 | 2 | INTACT |
| 4 | 4 | INTACT |
| 2 | 2 | INTACT |
| 2 | 2 | INTACT |
| 2 | 2 | INTACT |
| 2 | 2 | INTACT |
| 2 | 2 | INTACT |
| 2 | 2 | INTACT |
| 2 | 2 | INTACT |
| 0 | 0 | HLBOS-ONLY (NO CALL) |
| 2 | 2 | INTACT |
| 2 | 2 | INTACT |
| 2 | 2 | INTACT |
| 2 | 2 | INTACT |
| 2 | 2 | INTACT |
| 2 | 2 | INTACT |
| 2 | 2 | INTACT |
| 2 | 2 | INTACT |
| 0 | 3 | ROBUST PSEUDOGENE |
| 1 | 2 | INTACT |
| 1 | 2 | INTACT |
| 2 | 2 | INTACT |
| 2 | 2 | INTACT |
| 2 | 2 | INTACT |
| 2 | 2 | INTACT |
| 0 | 2 | ROBUST PSEUDOGENE |
| 0 | 2 | ROBUST PSEUDOGENE |
| 2 | 2 | INTACT |
| 2 | 2 | INTACT |
| 2 | 2 | INTACT |
| 2 | 2 | INTACT |
| 2 | 2 | INTACT |
| 2 | 2 | INTACT |
| 2 | 2 | INTACT |
| 1 | 1 | INTACT |
| 1 | 1 | INTACT |
| 1 | 1 | INTACT |
| 1 | 1 | INTACT |
| 2 | 2 | INTACT |
| 0 | 2 | ROBUST PSEUDOGENE |
| 2 | 2 | INTACT |
| 2 | 2 | INTACT |
| 2 | 2 | INTACT |
| 2 | 2 | INTACT |
| 2 | 2 | INTACT |

| | | |
| --- | --- | --- |
| 2 | 2 | INTACT |
| 2 | 2 | INTACT |
| 0 | 2 | WEAK PSEUDOGENE |
| 2 | 2 | INTACT |
| 2 | 2 | INTACT |
| 2 | 2 | INTACT |
| 2 | 2 | INTACT |
| 2 | 2 | INTACT |
| 2 | 2 | INTACT |
| 0 | 1 | ROBUST PSEUDOGENE |
| 2 | 2 | INTACT |
| 2 | 2 | INTACT |
| 2 | 2 | INTACT |
| 2 | 2 | INTACT |
| 2 | 2 | INTACT |
| 2 | 2 | INTACT |
| 2 | 2 | INTACT |
| 2 | 2 | INTACT |
| 2 | 2 | INTACT |
| 2 | 2 | INTACT |
| 2 | 2 | INTACT |
| 2 | 2 | INTACT |
| 2 | 2 | INTACT |
| 2 | 2 | INTACT |
| 2 | 2 | INTACT |
| 2 | 2 | INTACT |
| 0 | 2 | ROBUST PSEUDOGENE |
| 1 | 1 | INTACT |
| 2 | 2 | INTACT |
| 2 | 2 | INTACT |
| 2 | 2 | INTACT |
| 2 | 2 | INTACT |
| 2 | 2 | INTACT |
| 2 | 2 | INTACT |
| 2 | 2 | INTACT |
| 2 | 2 | INTACT |
| 2 | 2 | INTACT |
| 1 | 1 | INTACT |
| 1 | 1 | INTACT |
| 1 | 1 | INTACT |
| 1 | 1 | INTACT |
| 0 | 2 | ROBUST PSEUDOGENE |
| 0 | 2 | ROBUST PSEUDOGENE |
| 2 | 2 | INTACT |
| 2 | 2 | INTACT |
| 2 | 2 | INTACT |
| 0 | 1 | WEAK PSEUDOGENE |
| 2 | 2 | INTACT |

| | | |
|---|---|---|
| 2 | 2 | INTACT |
| 2 | 2 | INTACT |
| 2 | 2 | INTACT |
| 2 | 2 | INTACT |
| 2 | 2 | INTACT |
| 2 | 3 | INTACT |
| 2 | 2 | INTACT |
| 2 | 2 | INTACT |
| 0 | 2 | WEAK PSEUDOGENE |
| 0 | 2 | WEAK PSEUDOGENE |
| 2 | 2 | INTACT |
| 2 | 2 | INTACT |
| 2 | 2 | INTACT |
| 2 | 2 | INTACT |
| 2 | 2 | INTACT |
| 0 | 1 | WEAK PSEUDOGENE |
| 2 | 2 | INTACT |
| 2 | 2 | INTACT |
| 2 | 2 | INTACT |
| 1 | 1 | INTACT |
| 4 | 4 | INTACT |
| 2 | 2 | INTACT |
| 0 | 2 | ROBUST PSEUDOGENE |
| 0 | 2 | ROBUST PSEUDOGENE |
| 0 | 2 | ROBUST PSEUDOGENE |
| 1 | 2 | INTACT |
| 2 | 2 | INTACT |
| 2 | 2 | INTACT |
| 2 | 2 | INTACT |
| 2 | 2 | INTACT |
| 2 | 2 | INTACT |
| 2 | 2 | INTACT |
| 2 | 2 | INTACT |
| 2 | 2 | INTACT |
| 2 | 2 | INTACT |
| 2 | 2 | INTACT |
| 2 | 2 | INTACT |
| 1 | 1 | INTACT |
| 1 | 2 | INTACT |
| 2 | 2 | INTACT |
| 0 | 2 | ROBUST PSEUDOGENE |
| 0 | 2 | ROBUST PSEUDOGENE |
| 2 | 2 | INTACT |
| 2 | 2 | INTACT |
| 2 | 2 | INTACT |
| 2 | 2 | INTACT |
| 2 | 2 | INTACT |
| 2 | 2 | INTACT |

| | | |
|---|---|---|
| 0 | 2 | ROBUST PSEUDOGENE |
| 1 | 1 | INTACT |
| 0 | 3 | ROBUST PSEUDOGENE |
| 0 | 3 | ROBUST PSEUDOGENE |
| 2 | 2 | INTACT |
| 2 | 2 | INTACT |
| 2 | 2 | INTACT |
| 2 | 2 | INTACT |
| 2 | 2 | INTACT |
| 0 | 2 | ROBUST PSEUDOGENE |
| 2 | 2 | INTACT |
| 2 | 2 | INTACT |
| 2 | 2 | INTACT |
| 2 | 2 | INTACT |
| 2 | 2 | INTACT |
| 0 | 2 | WEAK PSEUDOGENE |
| 0 | 2 | WEAK PSEUDOGENE |
| 0 | 2 | ROBUST PSEUDOGENE |
| 0 | 1 | ROBUST PSEUDOGENE |
| 2 | 2 | INTACT |
| 2 | 2 | INTACT |
| 2 | 2 | INTACT |
| 2 | 2 | INTACT |
| 2 | 2 | INTACT |
| 2 | 2 | INTACT |
| 0 | 2 | WEAK PSEUDOGENE |
| 2 | 2 | INTACT |
| 2 | 2 | INTACT |
| 0 | 2 | WEAK PSEUDOGENE |
| 0 | 2 | WEAK PSEUDOGENE |
| 0 | 2 | WEAK PSEUDOGENE |
| 1 | 2 | INTACT |
| 1 | 1 | INTACT |
| 2 | 2 | INTACT |
| 0 | 3 | ROBUST PSEUDOGENE |
| 2 | 2 | INTACT |
| 2 | 2 | INTACT |
| 0 | 1 | WEAK PSEUDOGENE |
| 2 | 2 | INTACT |
| 2 | 2 | INTACT |
| 2 | 2 | INTACT |
| 1 | 1 | INTACT |
| 0 | 1 | WEAK PSEUDOGENE |
| 2 | 2 | INTACT |
| 2 | 2 | INTACT |
| 0 | 2 | ROBUST PSEUDOGENE |
| 0 | 2 | ROBUST PSEUDOGENE |
| 0 | 2 | WEAK PSEUDOGENE |

| | | |
|---|---|---|
| 2 | 2 | INTACT |
| 2 | 2 | INTACT |
| 0 | 1 | ROBUST PSEUDOGENE |
| 2 | 2 | INTACT |
| 2 | 2 | INTACT |
| 2 | 2 | INTACT |
| 1 | 1 | INTACT |
| 1 | 1 | INTACT |
| 1 | 1 | INTACT |
| 2 | 2 | INTACT |
| 2 | 2 | INTACT |
| 2 | 2 | INTACT |
| 2 | 2 | INTACT |
| 2 | 2 | INTACT |
| 2 | 2 | INTACT |
| 2 | 2 | INTACT |
| 2 | 2 | INTACT |
| 2 | 2 | INTACT |
| 2 | 2 | INTACT |
| 2 | 2 | INTACT |
| 0 | 2 | WEAK PSEUDOGENE |
| 2 | 2 | INTACT |
| 2 | 2 | INTACT |
| 2 | 2 | INTACT |
| 2 | 2 | INTACT |
| 2 | 2 | INTACT |
| 2 | 2 | INTACT |
| 2 | 2 | INTACT |
| 0 | 2 | ROBUST PSEUDOGENE |
| 0 | 2 | ROBUST PSEUDOGENE |
| 0 | 2 | ROBUST PSEUDOGENE |
| 2 | 2 | INTACT |
| 2 | 2 | INTACT |
| 2 | 2 | INTACT |
| 1 | 1 | INTACT |
| 2 | 2 | INTACT |
| 2 | 2 | INTACT |
| 2 | 2 | INTACT |
| 2 | 2 | INTACT |
| 0 | 2 | WEAK PSEUDOGENE |
| 0 | 2 | WEAK PSEUDOGENE |
| 2 | 2 | INTACT |
| 2 | 2 | INTACT |
| 2 | 2 | INTACT |
| 2 | 2 | INTACT |
| 2 | 2 | INTACT |
| 2 | 2 | INTACT |
| 2 | 2 | INTACT |

| | | |
|---:|---:|---|
| 0 | 2 | ROBUST PSEUDOGENE |
| 2 | 2 | INTACT |
| 2 | 2 | INTACT |
| 2 | 2 | INTACT |
| 0 | 2 | WEAK PSEUDOGENE |
| 0 | 2 | WEAK PSEUDOGENE |
| 2 | 2 | INTACT |
| 2 | 2 | INTACT |
| 2 | 2 | INTACT |
| 2 | 2 | INTACT |
| 2 | 2 | INTACT |
| 2 | 2 | INTACT |
| 2 | 2 | INTACT |
| 2 | 2 | INTACT |
| 2 | 2 | INTACT |
| 2 | 2 | INTACT |
| 2 | 2 | INTACT |
| 2 | 2 | INTACT |
| 0 | 2 | ROBUST PSEUDOGENE |
| 0 | 4 | ROBUST PSEUDOGENE |
| 0 | 2 | ROBUST PSEUDOGENE |
| 0 | 2 | ROBUST PSEUDOGENE |
| 0 | 4 | ROBUST PSEUDOGENE |
| 0 | 2 | ROBUST PSEUDOGENE |
| 0 | 2 | ROBUST PSEUDOGENE |
| 2 | 2 | INTACT |
| 2 | 2 | INTACT |
| 2 | 2 | INTACT |
| 2 | 2 | INTACT |
| 2 | 2 | INTACT |
| 2 | 2 | INTACT |
| 2 | 2 | INTACT |
| 2 | 2 | INTACT |
| 2 | 2 | INTACT |
| 2 | 2 | INTACT |
| 2 | 2 | INTACT |
| 2 | 2 | INTACT |
| 2 | 2 | INTACT |
| 2 | 2 | INTACT |
| 2 | 2 | INTACT |
| 2 | 2 | INTACT |
| 2 | 2 | INTACT |
| 2 | 2 | INTACT |
| 2 | 2 | INTACT |
| 2 | 2 | INTACT |
| 2 | 2 | INTACT |
| 2 | 2 | INTACT |
| 2 | 2 | INTACT |

| | | |
|---|---|---|
| 0 | 2 | ROBUST PSEUDOGENE |
| 0 | 2 | ROBUST PSEUDOGENE |
| 2 | 2 | INTACT |
| 0 | 2 | ROBUST PSEUDOGENE |
| 0 | 2 | ROBUST PSEUDOGENE |
| 0 | 2 | ROBUST PSEUDOGENE |
| 0 | 2 | ROBUST PSEUDOGENE |
| 0 | 2 | ROBUST PSEUDOGENE |
| 0 | 2 | ROBUST PSEUDOGENE |
| 2 | 2 | INTACT |
| 2 | 2 | INTACT |
| 2 | 2 | INTACT |
| 2 | 2 | INTACT |
| 0 | 2 | WEAK PSEUDOGENE |
| 2 | 2 | INTACT |
| 2 | 2 | INTACT |
| 2 | 2 | INTACT |
| 2 | 2 | INTACT |
| 0 | 1 | WEAK PSEUDOGENE |
| 2 | 2 | INTACT |
| 2 | 2 | INTACT |
| 2 | 2 | INTACT |
| 1 | 1 | INTACT |
| 2 | 2 | INTACT |
| 2 | 2 | INTACT |
| 2 | 2 | INTACT |
| 2 | 2 | INTACT |
| 2 | 2 | INTACT |
| 1 | 1 | INTACT |
| 2 | 2 | INTACT |
| 2 | 2 | INTACT |
| 2 | 2 | INTACT |
| 1 | 1 | INTACT |
| 2 | 2 | INTACT |
| 2 | 2 | INTACT |
| 2 | 2 | INTACT |
| 2 | 2 | INTACT |
| 2 | 2 | INTACT |
| 2 | 2 | INTACT |
| 0 | 1 | WEAK PSEUDOGENE |
| 0 | 2 | ROBUST PSEUDOGENE |
| 0 | 2 | ROBUST PSEUDOGENE |
| 0 | 2 | ROBUST PSEUDOGENE |
| 0 | 1 | ROBUST PSEUDOGENE |
| 0 | 1 | ROBUST PSEUDOGENE |
| 0 | 2 | ROBUST PSEUDOGENE |
| 0 | 2 | ROBUST PSEUDOGENE |
| 0 | 2 | ROBUST PSEUDOGENE |

| | | |
|---:|---:|---|
| 0 | 2 | ROBUST PSEUDOGENE |
| 2 | 2 | INTACT |
| 2 | 2 | INTACT |
| 2 | 2 | INTACT |
| 2 | 2 | INTACT |
| 2 | 2 | INTACT |
| 2 | 2 | INTACT |
| 2 | 2 | INTACT |
| 2 | 2 | INTACT |
| 2 | 2 | INTACT |
| 2 | 2 | INTACT |
| 2 | 2 | INTACT |
| 2 | 2 | INTACT |
| 2 | 2 | INTACT |
| 2 | 2 | INTACT |
| 1 | 1 | INTACT |
| 1 | 1 | INTACT |
| 1 | 1 | INTACT |
| 2 | 2 | INTACT |
| 2 | 2 | INTACT |
| 2 | 2 | INTACT |
| 2 | 2 | INTACT |
| 2 | 2 | INTACT |
| 2 | 2 | INTACT |
| 2 | 2 | INTACT |
| 2 | 2 | INTACT |
| 2 | 2 | INTACT |
| 2 | 2 | INTACT |
| 2 | 2 | INTACT |
| 3 | 3 | INTACT |
| 2 | 2 | INTACT |
| 2 | 2 | INTACT |
| 2 | 2 | INTACT |
| 2 | 2 | INTACT |
| 2 | 2 | INTACT |
| 2 | 2 | INTACT |
| 0 | 1 | WEAK PSEUDOGENE |
| 2 | 2 | INTACT |
| 2 | 2 | INTACT |
| 2 | 2 | INTACT |
| 2 | 2 | INTACT |
| 2 | 2 | INTACT |
| 2 | 2 | INTACT |
| 2 | 2 | INTACT |
| 0 | 1 | ROBUST PSEUDOGENE |
| 0 | 1 | ROBUST PSEUDOGENE |
| 2 | 2 | INTACT |
| 2 | 2 | INTACT |

| | | |
|---|---|---|
| 2 | 2 | INTACT |
| 2 | 2 | INTACT |
| 2 | 2 | INTACT |
| 2 | 2 | INTACT |
| 2 | 2 | INTACT |
| 2 | 2 | INTACT |
| 2 | 2 | INTACT |
| 2 | 2 | INTACT |
| 2 | 2 | INTACT |
| 0 | 2 | WEAK PSEUDOGENE |
| 0 | 2 | WEAK PSEUDOGENE |
| 0 | 2 | WEAK PSEUDOGENE |
| 2 | 2 | INTACT |
| 2 | 2 | INTACT |
| 2 | 2 | INTACT |
| 2 | 2 | INTACT |
| 2 | 2 | INTACT |
| 2 | 2 | INTACT |
| 2 | 2 | INTACT |
| 2 | 2 | INTACT |
| 2 | 2 | INTACT |
| 0 | 3 | WEAK PSEUDOGENE |
| 3 | 3 | INTACT |
| 1 | 1 | INTACT |
| 0 | 2 | ROBUST PSEUDOGENE |
| 2 | 2 | INTACT |
| 2 | 2 | INTACT |
| 2 | 2 | INTACT |
| 2 | 2 | INTACT |
| 0 | 2 | WEAK PSEUDOGENE |
| 2 | 2 | INTACT |
| 2 | 2 | INTACT |
| 2 | 2 | INTACT |
| 2 | 2 | INTACT |
| 2 | 2 | INTACT |
| 2 | 2 | INTACT |
| 2 | 2 | INTACT |
| 2 | 2 | INTACT |
| 2 | 2 | INTACT |
| 2 | 2 | INTACT |
| 1 | 1 | INTACT |
| 2 | 2 | INTACT |
| 0 | 2 | ROBUST PSEUDOGENE |
| 0 | 2 | ROBUST PSEUDOGENE |
| 2 | 2 | INTACT |
| 2 | 2 | INTACT |
| 2 | 2 | INTACT |
| 2 | 2 | INTACT |

| | | |
| --- | --- | --- |
| 2 | 2 | INTACT |
| 2 | 2 | INTACT |
| 2 | 2 | INTACT |
| 2 | 2 | INTACT |
| 2 | 2 | INTACT |
| 2 | 2 | INTACT |
| 2 | 2 | INTACT |
| 2 | 2 | INTACT |
| 2 | 2 | INTACT |
| 2 | 2 | INTACT |
| 2 | 2 | INTACT |
| 2 | 2 | INTACT |
| 2 | 2 | INTACT |
| 2 | 2 | INTACT |
| 2 | 2 | INTACT |
| 2 | 2 | INTACT |
| 2 | 2 | INTACT |
| 2 | 2 | INTACT |
| 2 | 2 | INTACT |
| 2 | 2 | INTACT |
| 2 | 2 | INTACT |
| 2 | 2 | INTACT |
| 2 | 2 | INTACT |
| 2 | 2 | INTACT |
| 2 | 2 | INTACT |
| 2 | 2 | INTACT |
| 1 | 1 | INTACT |
| 2 | 2 | INTACT |
| 2 | 2 | INTACT |
| 2 | 2 | INTACT |
| 2 | 2 | INTACT |
| 2 | 2 | INTACT |
| 2 | 2 | INTACT |
| 2 | 2 | INTACT |
| 2 | 2 | INTACT |
| 2 | 2 | INTACT |
| 2 | 2 | INTACT |
| 2 | 2 | INTACT |
| 2 | 2 | INTACT |
| 2 | 2 | INTACT |
| 2 | 2 | INTACT |
| 0 | 1 | WEAK PSEUDOGENE |
| 2 | 2 | INTACT |
| 2 | 2 | INTACT |
| 2 | 2 | INTACT |
| 2 | 2 | INTACT |
| 2 | 2 | INTACT |
| 2 | 2 | INTACT |

| | | |
|---:|---:|---|
| 2 | 2 | INTACT |
| 2 | 2 | INTACT |
| 2 | 2 | INTACT |
| 2 | 2 | INTACT |
| 2 | 2 | INTACT |
| 2 | 2 | INTACT |
| 2 | 2 | INTACT |
| 2 | 2 | INTACT |
| 2 | 2 | INTACT |
| 0 | 2 | ROBUST PSEUDOGENE |
| 0 | 2 | ROBUST PSEUDOGENE |
| 2 | 2 | INTACT |
| 2 | 2 | INTACT |
| 2 | 2 | INTACT |
| 2 | 2 | INTACT |
| 2 | 2 | INTACT |
| 4 | 4 | INTACT |
| 2 | 2 | INTACT |
| 0 | 1 | WEAK PSEUDOGENE |
| 0 | 1 | WEAK PSEUDOGENE |
| 2 | 2 | INTACT |
| 2 | 2 | INTACT |
| 2 | 2 | INTACT |
| 2 | 2 | INTACT |
| 2 | 2 | INTACT |
| 2 | 2 | INTACT |
| 2 | 2 | INTACT |
| 2 | 2 | INTACT |
| 2 | 2 | INTACT |
| 2 | 2 | INTACT |
| 2 | 2 | INTACT |
| 2 | 2 | INTACT |
| 2 | 2 | INTACT |
| 2 | 2 | INTACT |
| 2 | 2 | INTACT |
| 2 | 2 | INTACT |
| 2 | 2 | INTACT |
| 2 | 2 | INTACT |
| 2 | 2 | INTACT |
| 2 | 2 | INTACT |
| 2 | 2 | INTACT |
| 2 | 2 | INTACT |
| 2 | 2 | INTACT |
| 0 | 2 | ROBUST PSEUDOGENE |
| 0 | 4 | ROBUST PSEUDOGENE |
| 2 | 2 | INTACT |
| 2 | 2 | INTACT |
| 0 | 0 | HLBOS-ONLY (NO CALL) |

| | | |
|---|---|---|
| 0 | 0 | HLBOS-ONLY (NO CALL) |
| 2 | 2 | INTACT |
| 2 | 2 | INTACT |
| 2 | 2 | INTACT |
| 2 | 2 | INTACT |
| 2 | 2 | INTACT |
| 2 | 2 | INTACT |
| 2 | 2 | INTACT |
| 1 | 1 | INTACT |
| 3 | 3 | INTACT |
| 0 | 1 | WEAK PSEUDOGENE |
| 1 | 1 | INTACT |
| 1 | 1 | INTACT |
| 0 | 2 | WEAK PSEUDOGENE |
| 2 | 2 | INTACT |
| 2 | 2 | INTACT |
| 1 | 1 | INTACT |
| 2 | 2 | INTACT |
| 2 | 2 | INTACT |
| 2 | 2 | INTACT |
| 2 | 2 | INTACT |
| 2 | 2 | INTACT |
| 2 | 2 | INTACT |
| 0 | 2 | WEAK PSEUDOGENE |
| 0 | 2 | WEAK PSEUDOGENE |
| 0 | 2 | WEAK PSEUDOGENE |
| 0 | 1 | WEAK PSEUDOGENE |
| 2 | 2 | INTACT |
| 2 | 2 | INTACT |
| 2 | 2 | INTACT |
| 2 | 2 | INTACT |
| 0 | 2 | WEAK PSEUDOGENE |
| 2 | 2 | INTACT |
| 2 | 2 | INTACT |
| 2 | 2 | INTACT |
| 2 | 2 | INTACT |
| 2 | 2 | INTACT |
| 2 | 2 | INTACT |
| 2 | 2 | INTACT |
| 2 | 2 | INTACT |
| 2 | 2 | INTACT |
| 2 | 2 | INTACT |
| 2 | 2 | INTACT |
| 2 | 2 | INTACT |
| 3 | 3 | INTACT |
| 2 | 2 | INTACT |
| 2 | 2 | INTACT |
| 2 | 2 | INTACT |

| | | |
|---|---|---|
| 2 | 2 | INTACT |
| 2 | 2 | INTACT |
| 2 | 2 | INTACT |
| 4 | 4 | INTACT |
| 2 | 2 | INTACT |
| 2 | 2 | INTACT |
| 2 | 2 | INTACT |
| 2 | 2 | INTACT |
| 2 | 2 | INTACT |
| 2 | 2 | INTACT |
| 2 | 2 | INTACT |
| 2 | 2 | INTACT |
| 2 | 2 | INTACT |
| 2 | 2 | INTACT |
| 2 | 2 | INTACT |
| 2 | 2 | INTACT |
| 2 | 2 | INTACT |
| 2 | 2 | INTACT |
| 2 | 2 | INTACT |
| 2 | 2 | INTACT |
| 2 | 2 | INTACT |
| 2 | 2 | INTACT |
| 2 | 2 | INTACT |
| 2 | 2 | INTACT |
| 2 | 2 | INTACT |
| 2 | 2 | INTACT |
| 2 | 2 | INTACT |
| 2 | 2 | INTACT |
| 2 | 2 | INTACT |
| 2 | 2 | INTACT |
| 0 | 2 | WEAK PSEUDOGENE |
| 0 | 2 | WEAK PSEUDOGENE |
| 2 | 2 | INTACT |
| 2 | 2 | INTACT |
| 2 | 2 | INTACT |
| 2 | 2 | INTACT |
| 2 | 2 | INTACT |
| 2 | 2 | INTACT |
| 2 | 2 | INTACT |
| 2 | 2 | INTACT |
| 2 | 2 | INTACT |
| 2 | 2 | INTACT |
| 2 | 2 | INTACT |
| 0 | 2 | ROBUST PSEUDOGENE |
| 0 | 2 | ROBUST PSEUDOGENE |
| 0 | 2 | ROBUST PSEUDOGENE |
| 1 | 1 | INTACT |
| 0 | 2 | ROBUST PSEUDOGENE |

| | | |
|---|---|---|
| 0 | 1 | ROBUST PSEUDOGENE |
| 0 | 1 | ROBUST PSEUDOGENE |
| 2 | 2 | INTACT |
| 2 | 2 | INTACT |
| 2 | 2 | INTACT |
| 2 | 2 | INTACT |
| 2 | 2 | INTACT |
| 2 | 2 | INTACT |
| 2 | 2 | INTACT |
| 2 | 2 | INTACT |
| 2 | 2 | INTACT |
| 1 | 1 | INTACT |
| 1 | 1 | INTACT |
| 1 | 1 | INTACT |
| 0 | 2 | ROBUST PSEUDOGENE |
| 2 | 2 | INTACT |
| 2 | 2 | INTACT |
| 2 | 2 | INTACT |
| 2 | 2 | INTACT |
| 2 | 2 | INTACT |
| 2 | 2 | INTACT |
| 2 | 2 | INTACT |
| 2 | 2 | INTACT |
| 0 | 1 | WEAK PSEUDOGENE |
| 2 | 2 | INTACT |
| 2 | 2 | INTACT |
| 2 | 2 | INTACT |
| 0 | 2 | ROBUST PSEUDOGENE |
| 0 | 2 | ROBUST PSEUDOGENE |
| 2 | 2 | INTACT |
| 1 | 1 | INTACT |
| 2 | 2 | INTACT |
| 2 | 2 | INTACT |
| 0 | 1 | WEAK PSEUDOGENE |
| 2 | 2 | INTACT |
| 0 | 2 | WEAK PSEUDOGENE |
| 0 | 2 | ROBUST PSEUDOGENE |
| 0 | 2 | ROBUST PSEUDOGENE |
| 2 | 2 | INTACT |
| 2 | 2 | INTACT |
| 2 | 2 | INTACT |
| 2 | 2 | INTACT |
| 2 | 2 | INTACT |
| 2 | 2 | INTACT |
| 2 | 2 | INTACT |
| 2 | 2 | INTACT |
| 2 | 2 | INTACT |
| 0 | 2 | WEAK PSEUDOGENE |

| | | |
|---|---|---|
| 0 | 2 | WEAK PSEUDOGENE |
| 2 | 2 | INTACT |
| 0 | 2 | ROBUST PSEUDOGENE |
| 0 | 2 | ROBUST PSEUDOGENE |
| 2 | 2 | INTACT |
| 2 | 2 | INTACT |
| 2 | 2 | INTACT |
| 2 | 3 | INTACT |
| 0 | 2 | WEAK PSEUDOGENE |
| 2 | 2 | INTACT |
| 2 | 2 | INTACT |
| 2 | 2 | INTACT |
| 2 | 2 | INTACT |
| 2 | 2 | INTACT |
| 2 | 2 | INTACT |
| 2 | 2 | INTACT |
| 2 | 2 | INTACT |
| 2 | 2 | INTACT |
| 2 | 2 | INTACT |
| 2 | 2 | INTACT |
| 2 | 2 | INTACT |
| 2 | 2 | INTACT |
| 0 | 1 | WEAK PSEUDOGENE |
| 0 | 1 | WEAK PSEUDOGENE |
| 2 | 2 | INTACT |
| 2 | 2 | INTACT |
| 2 | 2 | INTACT |
| 1 | 2 | INTACT |
| 0 | 2 | ROBUST PSEUDOGENE |
| 0 | 2 | WEAK PSEUDOGENE |
| 2 | 2 | INTACT |
| 2 | 2 | INTACT |
| 2 | 2 | INTACT |
| 2 | 2 | INTACT |
| 1 | 1 | INTACT |
| 1 | 1 | INTACT |
| 1 | 1 | INTACT |
| 1 | 1 | INTACT |
| 2 | 2 | INTACT |
| 2 | 2 | INTACT |
| 0 | 2 | WEAK PSEUDOGENE |
| 0 | 2 | WEAK PSEUDOGENE |
| 2 | 2 | INTACT |
| 2 | 2 | INTACT |
| 2 | 2 | INTACT |
| 2 | 2 | INTACT |
| 2 | 2 | INTACT |
| 2 | 2 | INTACT |

| | | |
|---|---|---|
| 2 | 2 | INTACT |
| 2 | 2 | INTACT |
| 1 | 1 | INTACT |
| 1 | 1 | INTACT |
| 2 | 2 | INTACT |
| 2 | 2 | INTACT |
| 2 | 2 | INTACT |
| 2 | 2 | INTACT |
| 1 | 1 | INTACT |
| 1 | 1 | INTACT |
| 1 | 1 | INTACT |
| 1 | 1 | INTACT |
| 1 | 1 | INTACT |
| 2 | 2 | INTACT |
| 2 | 2 | INTACT |
| 2 | 2 | INTACT |
| 2 | 2 | INTACT |
| 2 | 2 | INTACT |
| 2 | 2 | INTACT |
| 2 | 2 | INTACT |
| 2 | 2 | INTACT |
| 1 | 2 | INTACT |
| 1 | 2 | INTACT |
| 2 | 2 | INTACT |
| 2 | 2 | INTACT |
| 2 | 2 | INTACT |
| 2 | 2 | INTACT |
| 2 | 2 | INTACT |
| 2 | 2 | INTACT |
| 2 | 2 | INTACT |
| 2 | 2 | INTACT |
| 2 | 2 | INTACT |
| 2 | 2 | INTACT |
| 0 | 1 | WEAK PSEUDOGENE |
| 0 | 1 | WEAK PSEUDOGENE |
| 2 | 2 | INTACT |
| 2 | 2 | INTACT |
| 2 | 2 | INTACT |
| 2 | 2 | INTACT |
| 2 | 2 | INTACT |
| 2 | 2 | INTACT |
| 2 | 2 | INTACT |
| 2 | 2 | INTACT |
| 2 | 2 | INTACT |
| 2 | 2 | INTACT |
| 2 | 2 | INTACT |
| 0 | 0 | HLBOS-ONLY (NO CALL) |
| 0 | 0 | HLBOS-ONLY (NO CALL) |

| | | |
| --- | --- | --- |
| 0 | 0 | HLBOS-ONLY (NO CALL) |
| 0 | 0 | HLBOS-ONLY (NO CALL) |
| 0 | 0 | HLBOS-ONLY (NO CALL) |
| 0 | 0 | HLBOS-ONLY (NO CALL) |
| 0 | 0 | HLBOS-ONLY (NO CALL) |
| 0 | 0 | HLBOS-ONLY (NO CALL) |
| 0 | 0 | HLBOS-ONLY (NO CALL) |
| 0 | 0 | HLBOS-ONLY (NO CALL) |
| 0 | 0 | HLBOS-ONLY (NO CALL) |
| 0 | 0 | HLBOS-ONLY (NO CALL) |
| 0 | 0 | HLBOS-ONLY (NO CALL) |
| 0 | 0 | HLBOS-ONLY (NO CALL) |
| 0 | 0 | HLBOS-ONLY (NO CALL) |
| 0 | 0 | HLBOS-ONLY (NO CALL) |
| 0 | 0 | HLBOS-ONLY (NO CALL) |
| 0 | 0 | HLBOS-ONLY (NO CALL) |
| 0 | 0 | HLBOS-ONLY (NO CALL) |
| 0 | 0 | HLBOS-ONLY (NO CALL) |
| 0 | 0 | HLBOS-ONLY (NO CALL) |
| 0 | 0 | HLBOS-ONLY (NO CALL) |
| 0 | 0 | HLBOS-ONLY (NO CALL) |
| 0 | 0 | HLBOS-ONLY (NO CALL) |
| 0 | 0 | HLBOS-ONLY (NO CALL) |
| 0 | 0 | HLBOS-ONLY (NO CALL) |
| 0 | 0 | HLBOS-ONLY (NO CALL) |
| 0 | 0 | HLBOS-ONLY (NO CALL) |
| 0 | 0 | HLBOS-ONLY (NO CALL) |
| 0 | 0 | HLBOS-ONLY (NO CALL) |
| 0 | 0 | HLBOS-ONLY (NO CALL) |
| 0 | 0 | HLBOS-ONLY (NO CALL) |
| 0 | 0 | HLBOS-ONLY (NO CALL) |
| 0 | 0 | HLBOS-ONLY (NO CALL) |
| 0 | 0 | HLBOS-ONLY (NO CALL) |
| 0 | 0 | HLBOS-ONLY (NO CALL) |
| 0 | 0 | HLBOS-ONLY (NO CALL) |
| 0 | 0 | HLBOS-ONLY (NO CALL) |
| 0 | 0 | HLBOS-ONLY (NO CALL) |
| 0 | 0 | HLBOS-ONLY (NO CALL) |
| 0 | 0 | HLBOS-ONLY (NO CALL) |
| 0 | 0 | HLBOS-ONLY (NO CALL) |
| 0 | 0 | HLBOS-ONLY (NO CALL) |
| 0 | 0 | HLBOS-ONLY (NO CALL) |
| 0 | 0 | HLBOS-ONLY (NO CALL) |
| 0 | 0 | HLBOS-ONLY (NO CALL) |
| 0 | 0 | HLBOS-ONLY (NO CALL) |
| 0 | 0 | HLBOS-ONLY (NO CALL) |
| 0 | 0 | HLBOS-ONLY (NO CALL) |
| 0 | 0 | HLBOS-ONLY (NO CALL) |

| | | |
| --- | --- | --- |
| 0 | 0 | NO DATA |
| 0 | 0 | NO DATA |
| 0 | 0 | NO DATA |
| 0 | 0 | NO DATA |
| 0 | 0 | NO DATA |
| 0 | 0 | NO DATA |
| 0 | 0 | NO DATA |
| 0 | 0 | NO DATA |
| 0 | 0 | NO DATA |
| 0 | 0 | NO DATA |
| 0 | 0 | NO DATA |
| 0 | 0 | NO DATA |
| 0 | 0 | NO DATA |
| 0 | 0 | NO DATA |
| 0 | 0 | NO DATA |
| 2 | 2 | INTACT |
| 0 | 0 | NO DATA |
| 0 | 0 | NO DATA |
| 0 | 0 | NO DATA |
| 0 | 0 | NO DATA |
| 0 | 0 | NO DATA |
| 0 | 0 | NO DATA |

| manual_correction | final_tier |
| --- | --- |
| | INTACT |
| | INTACT |
| | INTACT |
| | INTACT |
| | INTACT |
| | INTACT |
| | INTACT |
| | INTACT |
| | INTACT |
| | INTACT |
| | INTACT |
| | ROBUST PSEUDOGENE |
| | ROBUST PSEUDOGENE |
| | INTACT |
| | INTACT |
| | WEAK PSEUDOGENE |
| | WEAK PSEUDOGENE |
| | INTACT |
| | INTACT |
| | INTACT |
| | INTACT |
| | INTACT |
| | INTACT |
| | INTACT |
| | ROBUST PSEUDOGENE |
| | INTACT |
| | INTACT |
| | INTACT |
| | ROBUST PSEUDOGENE |
| | WEAK PSEUDOGENE |
| | INTACT |
| | INTACT |
| | INTACT |
| | INTACT |
| | INTACT |
| | ROBUST PSEUDOGENE |
| | INTACT |
| | INTACT |
| | ROBUST PSEUDOGENE |
| | ROBUST PSEUDOGENE |
| | ROBUST PSEUDOGENE |
| | ROBUST PSEUDOGENE |
| | ROBUST PSEUDOGENE |
| | ROBUST PSEUDOGENE |
| | INTACT |
| | INTACT |
| | INTACT |

| | |
|---|---|
| | WEAK PSEUDOGENE |
| | WEAK PSEUDOGENE |
| | INTACT |
| | INTACT |
| | WEAK PSEUDOGENE |
| | INTACT |
| | INTACT |
| | INTACT |
| | INTACT |
| | INTACT |
| | INTACT |
| | INTACT |
| | INTACT |
| | INTACT |
| | INTACT |
| | INTACT |
| | INTACT |
| | INTACT |
| | INTACT |
| | INTACT |
| | INTACT |
| | INTACT |
| | INTACT |
| | INTACT |
| | INTACT |
| | INTACT |
| | INTACT |
| | INTACT |
| | INTACT |
| | ROBUST PSEUDOGENE |
| | INTACT |
| | INTACT |
| | INTACT |
| | INTACT |
| | INTACT |
| | INTACT |
| | INTACT |
| | INTACT |
| | INTACT |
| | INTACT |
| | INTACT |
| | INTACT |
| | INTACT |
| | INTACT |
| | INTACT |
| | INTACT |
| | INTACT |
| | INTACT |

| | |
|---|---|
| | INTACT |
| | INTACT |
| | INTACT |
| | INTACT |
| | INTACT |
| | INTACT |
| | INTACT |
| | WEAK PSEUDOGENE |
| | WEAK PSEUDOGENE |
| | WEAK PSEUDOGENE |
| | WEAK PSEUDOGENE |
| | INTACT |
| | INTACT |
| | INTACT |
| | INTACT |
| | INTACT |
| | INTACT |
| | INTACT |
| | INTACT |
| | INTACT |
| | INTACT |
| | WEAK PSEUDOGENE |
| | INTACT |
| | WEAK PSEUDOGENE |
| | WEAK PSEUDOGENE |
| | INTACT |
| | INTACT |
| | INTACT |
| | INTACT |
| | INTACT |
| | INTACT |
| | INTACT |
| | WEAK PSEUDOGENE |
| | INTACT |
| | INTACT |
| | INTACT |
| | INTACT |
| | INTACT |
| | INTACT |
| | INTACT |
| | INTACT |
| | WEAK PSEUDOGENE |
| | WEAK PSEUDOGENE |
| | INTACT |
| | INTACT |
| | INTACT |
| | INTACT |
| | INTACT |

| | |
|---|---|
| INCONCLUSIVE (MASKED SEQ[illegible] | INCONCLUSIVE (MASKED SEQUENCE) |
| | ROBUST PSEUDOGENE |
| | ROBUST PSEUDOGENE |
| | WEAK PSEUDOGENE |
| | ROBUST PSEUDOGENE |
| | ROBUST PSEUDOGENE |
| | ROBUST PSEUDOGENE |
| | INTACT |
| | INTACT |
| | INTACT |
| | INTACT |
| | INTACT |
| | INTACT |
| | INTACT |
| | INTACT |
| | INTACT |
| | INTACT |
| | INTACT |
| | INTACT |
| | INTACT |
| | INTACT |
| | INTACT |
| | INTACT |
| | INTACT |
| | INTACT |
| | ROBUST PSEUDOGENE |
| | ROBUST PSEUDOGENE |
| | ROBUST PSEUDOGENE |
| | ROBUST PSEUDOGENE |
| | ROBUST PSEUDOGENE |
| | ROBUST PSEUDOGENE |
| | INTACT |
| | INTACT |
| | INTACT |
| | INTACT |
| | INTACT |
| | INTACT |
| | INTACT |
| | INTACT |
| | INTACT |
| | INTACT |
| | INTACT |
| | ROBUST PSEUDOGENE |
| | INTACT |
| | INTACT |
| | INTACT |
| | ROBUST PSEUDOGENE |
| | INTACT |

| | |
|---|---|
| | INTACT |
| | INTACT |
| | INTACT |
| | INTACT |
| | INTACT |
| | INTACT |
| | INTACT |
| | INTACT |
| | INTACT |
| | INTACT |
| | INTACT |
| | INTACT |
| | HLBOS-ONLY (NO CALL) |
| | INTACT |
| | INTACT |
| | INTACT |
| | INTACT |
| | INTACT |
| | INTACT |
| | INTACT |
| | INTACT |
| | ROBUST PSEUDOGENE |
| | INTACT |
| | INTACT |
| | INTACT |
| | INTACT |
| | INTACT |
| | INTACT |
| | ROBUST PSEUDOGENE |
| | ROBUST PSEUDOGENE |
| | INTACT |
| | INTACT |
| | INTACT |
| | INTACT |
| | INTACT |
| | INTACT |
| | INTACT |
| | INTACT |
| | INTACT |
| | INTACT |
| | INTACT |
| | INTACT |
| | ROBUST PSEUDOGENE |
| | INTACT |
| | INTACT |
| | INTACT |
| | INTACT |
| | INTACT |

| | |
|---|---|
| | INTACT |
| | INTACT |
| | WEAK PSEUDOGENE |
| | INTACT |
| | INTACT |
| | INTACT |
| | INTACT |
| | INTACT |
| | INTACT |
| | ROBUST PSEUDOGENE |
| | INTACT |
| | INTACT |
| | INTACT |
| | INTACT |
| | INTACT |
| | INTACT |
| | INTACT |
| | INTACT |
| | INTACT |
| | INTACT |
| | INTACT |
| | INTACT |
| | INTACT |
| | INTACT |
| | INTACT |
| | INTACT |
| | ROBUST PSEUDOGENE |
| | INTACT |
| | INTACT |
| | INTACT |
| | INTACT |
| | INTACT |
| | INTACT |
| | INTACT |
| | INTACT |
| | INTACT |
| | INTACT |
| | INTACT |
| | INTACT |
| | INTACT |
| | INTACT |
| | ROBUST PSEUDOGENE |
| | ROBUST PSEUDOGENE |
| | INTACT |
| | INTACT |
| | INTACT |
| | WEAK PSEUDOGENE |
| | INTACT |

| | |
|---|---|
| | INTACT |
| | INTACT |
| | INTACT |
| | INTACT |
| | INTACT |
| | INTACT |
| | INTACT |
| | INTACT |
| | WEAK PSEUDOGENE |
| | WEAK PSEUDOGENE |
| | INTACT |
| | INTACT |
| | INTACT |
| | INTACT |
| | INTACT |
| | WEAK PSEUDOGENE |
| | INTACT |
| | INTACT |
| | INTACT |
| | INTACT |
| | INTACT |
| | INTACT |
| | ROBUST PSEUDOGENE |
| | ROBUST PSEUDOGENE |
| | ROBUST PSEUDOGENE |
| | INTACT |
| | INTACT |
| | INTACT |
| | INTACT |
| | INTACT |
| | INTACT |
| | INTACT |
| | INTACT |
| | INTACT |
| | INTACT |
| | INTACT |
| | INTACT |
| | INTACT |
| | INTACT |
| | INTACT |
| | ROBUST PSEUDOGENE |
| | ROBUST PSEUDOGENE |
| | INTACT |
| | INTACT |
| | INTACT |
| | INTACT |
| | INTACT |
| | INTACT |

| | |
| --- | --- |
| | ROBUST PSEUDOGENE |
| | INTACT |
| | ROBUST PSEUDOGENE |
| | ROBUST PSEUDOGENE |
| | INTACT |
| | INTACT |
| | INTACT |
| | INTACT |
| | INTACT |
| | ROBUST PSEUDOGENE |
| | INTACT |
| | INTACT |
| | INTACT |
| | INTACT |
| | INTACT |
| | WEAK PSEUDOGENE |
| | WEAK PSEUDOGENE |
| | ROBUST PSEUDOGENE |
| | ROBUST PSEUDOGENE |
| | INTACT |
| | INTACT |
| | INTACT |
| | INTACT |
| | INTACT |
| | INTACT |
| | WEAK PSEUDOGENE |
| | INTACT |
| | INTACT |
| | WEAK PSEUDOGENE |
| | WEAK PSEUDOGENE |
| | WEAK PSEUDOGENE |
| | INTACT |
| | INTACT |
| | INTACT |
| | ROBUST PSEUDOGENE |
| | INTACT |
| | INTACT |
| | WEAK PSEUDOGENE |
| | INTACT |
| | INTACT |
| | INTACT |
| | INTACT |
| | WEAK PSEUDOGENE |
| | INTACT |
| | INTACT |
| | ROBUST PSEUDOGENE |
| | ROBUST PSEUDOGENE |
| | WEAK PSEUDOGENE |

| | |
|---|---|
| | INTACT |
| | INTACT |
| | ROBUST PSEUDOGENE |
| | INTACT |
| | INTACT |
| | INTACT |
| | INTACT |
| | INTACT |
| | INTACT |
| | INTACT |
| | INTACT |
| | INTACT |
| | INTACT |
| | INTACT |
| | INTACT |
| | INTACT |
| | INTACT |
| | INTACT |
| | INTACT |
| | INTACT |
| | WEAK PSEUDOGENE |
| | INTACT |
| | INTACT |
| | INTACT |
| | INTACT |
| | INTACT |
| | INTACT |
| | INTACT |
| | ROBUST PSEUDOGENE |
| | ROBUST PSEUDOGENE |
| | ROBUST PSEUDOGENE |
| | INTACT |
| | INTACT |
| | INTACT |
| | INTACT |
| | INTACT |
| | INTACT |
| | INTACT |
| | INTACT |
| | WEAK PSEUDOGENE |
| | WEAK PSEUDOGENE |
| | INTACT |
| | INTACT |
| | INTACT |
| | INTACT |
| | INTACT |
| | INTACT |
| | INTACT |

| | |
|---|---|
| | ROBUST PSEUDOGENE |
| | INTACT |
| | INTACT |
| | INTACT |
| | WEAK PSEUDOGENE |
| | WEAK PSEUDOGENE |
| | INTACT |
| | INTACT |
| | INTACT |
| | INTACT |
| | INTACT |
| | INTACT |
| | INTACT |
| | INTACT |
| | INTACT |
| | INTACT |
| | INTACT |
| | INTACT |
| | ROBUST PSEUDOGENE |
| | ROBUST PSEUDOGENE |
| | ROBUST PSEUDOGENE |
| | ROBUST PSEUDOGENE |
| | ROBUST PSEUDOGENE |
| | ROBUST PSEUDOGENE |
| | ROBUST PSEUDOGENE |
| | INTACT |
| | INTACT |
| | INTACT |
| | INTACT |
| | INTACT |
| | INTACT |
| | INTACT |
| | INTACT |
| | INTACT |
| | INTACT |
| | INTACT |
| | INTACT |
| | INTACT |
| | INTACT |
| | INTACT |
| | INTACT |
| | INTACT |
| | INTACT |
| | INTACT |
| | INTACT |
| | INTACT |
| | INTACT |
| | INTACT |

| | |
|---|---|
| | ROBUST PSEUDOGENE |
| | ROBUST PSEUDOGENE |
| | INTACT |
| | ROBUST PSEUDOGENE |
| | ROBUST PSEUDOGENE |
| | ROBUST PSEUDOGENE |
| | ROBUST PSEUDOGENE |
| | ROBUST PSEUDOGENE |
| | ROBUST PSEUDOGENE |
| | INTACT |
| | INTACT |
| | INTACT |
| | INTACT |
| | WEAK PSEUDOGENE |
| | INTACT |
| | INTACT |
| | INTACT |
| | INTACT |
| | WEAK PSEUDOGENE |
| | INTACT |
| | INTACT |
| | INTACT |
| | INTACT |
| | INTACT |
| | INTACT |
| | INTACT |
| | INTACT |
| | INTACT |
| | INTACT |
| | INTACT |
| | INTACT |
| | INTACT |
| | INTACT |
| | INTACT |
| | INTACT |
| | INTACT |
| | INTACT |
| | INTACT |
| | INTACT |
| | WEAK PSEUDOGENE |
| | ROBUST PSEUDOGENE |
| | ROBUST PSEUDOGENE |
| | ROBUST PSEUDOGENE |
| | ROBUST PSEUDOGENE |
| | ROBUST PSEUDOGENE |
| | ROBUST PSEUDOGENE |
| | ROBUST PSEUDOGENE |
| | ROBUST PSEUDOGENE |

| | |
|---|---|
| | ROBUST PSEUDOGENE |
| | INTACT |
| | INTACT |
| | INTACT |
| | INTACT |
| | INTACT |
| | INTACT |
| | INTACT |
| | INTACT |
| | INTACT |
| | INTACT |
| | INTACT |
| | INTACT |
| | INTACT |
| | INTACT |
| | INTACT |
| | INTACT |
| | INTACT |
| | INTACT |
| | INTACT |
| | INTACT |
| | INTACT |
| | INTACT |
| | INTACT |
| | INTACT |
| | INTACT |
| | INTACT |
| | INTACT |
| | INTACT |
| | INTACT |
| | INTACT |
| | INTACT |
| | INTACT |
| | INTACT |
| | INTACT |
| | INTACT |
| | WEAK PSEUDOGENE |
| | INTACT |
| | INTACT |
| | INTACT |
| | INTACT |
| | INTACT |
| | INTACT |
| | INTACT |
| | ROBUST PSEUDOGENE |
| | ROBUST PSEUDOGENE |
| | INTACT |
| | INTACT |

| | |
| --- | --- |
| | INTACT |
| | INTACT |
| | INTACT |
| | INTACT |
| | INTACT |
| | INTACT |
| | INTACT |
| | INTACT |
| | INTACT |
| | WEAK PSEUDOGENE |
| | WEAK PSEUDOGENE |
| | WEAK PSEUDOGENE |
| | INTACT |
| | INTACT |
| | INTACT |
| | INTACT |
| | INTACT |
| | INTACT |
| | INTACT |
| | INTACT |
| | INTACT |
| | WEAK PSEUDOGENE |
| | INTACT |
| | INTACT |
| | ROBUST PSEUDOGENE |
| | INTACT |
| | INTACT |
| | INTACT |
| | INTACT |
| | WEAK PSEUDOGENE |
| | INTACT |
| | INTACT |
| | INTACT |
| | INTACT |
| | INTACT |
| | INTACT |
| | INTACT |
| | INTACT |
| | INTACT |
| | INTACT |
| | INTACT |
| | INTACT |
| | ROBUST PSEUDOGENE |
| | ROBUST PSEUDOGENE |
| | INTACT |
| | INTACT |
| | INTACT |
| | INTACT |

| | |
| --- | --- |
| | INTACT |
| | INTACT |
| | INTACT |
| | INTACT |
| | INTACT |
| | INTACT |
| | INTACT |
| | INTACT |
| | INTACT |
| | INTACT |
| | INTACT |
| | INTACT |
| | INTACT |
| | INTACT |
| | INTACT |
| | INTACT |
| | INTACT |
| | INTACT |
| | INTACT |
| | INTACT |
| | INTACT |
| | INTACT |
| | INTACT |
| | INTACT |
| | INTACT |
| | INTACT |
| | INTACT |
| | INTACT |
| | INTACT |
| | INTACT |
| | INTACT |
| | INTACT |
| | INTACT |
| | INTACT |
| | INTACT |
| | INTACT |
| | INTACT |
| | INTACT |
| | INTACT |
| | INTACT |
| | INTACT |
| | WEAK PSEUDOGENE |
| | INTACT |
| | INTACT |
| | INTACT |
| | INTACT |
| | INTACT |
| | INTACT |

| | |
| --- | --- |
| | INTACT |
| | INTACT |
| | INTACT |
| | INTACT |
| | INTACT |
| | INTACT |
| | INTACT |
| | INTACT |
| | INTACT |
| | ROBUST PSEUDOGENE |
| | ROBUST PSEUDOGENE |
| | INTACT |
| | INTACT |
| | INTACT |
| | INTACT |
| | INTACT |
| | INTACT |
| | INTACT |
| | WEAK PSEUDOGENE |
| | WEAK PSEUDOGENE |
| | INTACT |
| | INTACT |
| | INTACT |
| | INTACT |
| | INTACT |
| | INTACT |
| | INTACT |
| | INTACT |
| | INTACT |
| | INTACT |
| | INTACT |
| | INTACT |
| | INTACT |
| | INTACT |
| | INTACT |
| | INTACT |
| | INTACT |
| | INTACT |
| | INTACT |
| | INTACT |
| | INTACT |
| | INTACT |
| | INTACT |
| | ROBUST PSEUDOGENE |
| | ROBUST PSEUDOGENE |
| | INTACT |
| | INTACT |
| | HLBOS-ONLY (NO CALL) |

| | |
|---|---|
| | HLBOS-ONLY (NO CALL) |
| | INTACT |
| | INTACT |
| | INTACT |
| | INTACT |
| | INTACT |
| | INTACT |
| | INTACT |
| | INTACT |
| | INTACT |
| | WEAK PSEUDOGENE |
| | INTACT |
| | INTACT |
| | WEAK PSEUDOGENE |
| | INTACT |
| | INTACT |
| | INTACT |
| | INTACT |
| | INTACT |
| | INTACT |
| | INTACT |
| | INTACT |
| | INTACT |
| | WEAK PSEUDOGENE |
| | WEAK PSEUDOGENE |
| | WEAK PSEUDOGENE |
| | WEAK PSEUDOGENE |
| | INTACT |
| | INTACT |
| | INTACT |
| | INTACT |
| | WEAK PSEUDOGENE |
| | INTACT |
| | INTACT |
| | INTACT |
| | INTACT |
| | INTACT |
| | INTACT |
| | INTACT |
| | INTACT |
| | INTACT |
| | INTACT |
| | INTACT |
| | INTACT |
| | INTACT |
| | INTACT |
| | INTACT |
| | INTACT |

| | |
|---|---|
| | INTACT |
| | INTACT |
| | INTACT |
| | INTACT |
| | INTACT |
| | INTACT |
| | INTACT |
| | INTACT |
| | INTACT |
| | INTACT |
| | INTACT |
| | INTACT |
| | INTACT |
| | INTACT |
| | INTACT |
| | INTACT |
| | INTACT |
| | INTACT |
| | INTACT |
| | INTACT |
| | INTACT |
| | INTACT |
| | INTACT |
| | INTACT |
| | INTACT |
| | INTACT |
| | INTACT |
| | INTACT |
| | INTACT |
| | INTACT |
| | WEAK PSEUDOGENE |
| | WEAK PSEUDOGENE |
| | INTACT |
| | INTACT |
| | INTACT |
| | INTACT |
| | INTACT |
| | INTACT |
| | INTACT |
| | INTACT |
| | INTACT |
| | INTACT |
| | INTACT |
| | ROBUST PSEUDOGENE |
| | ROBUST PSEUDOGENE |
| | ROBUST PSEUDOGENE |
| | INTACT |
| | ROBUST PSEUDOGENE |

| | |
| --- | --- |
| | ROBUST PSEUDOGENE |
| | ROBUST PSEUDOGENE |
| | INTACT |
| | INTACT |
| | INTACT |
| | INTACT |
| | INTACT |
| | INTACT |
| | INTACT |
| | INTACT |
| | INTACT |
| | INTACT |
| | INTACT |
| | INTACT |
| | ROBUST PSEUDOGENE |
| | INTACT |
| | INTACT |
| | INTACT |
| | INTACT |
| | INTACT |
| | INTACT |
| | INTACT |
| | INTACT |
| | WEAK PSEUDOGENE |
| | INTACT |
| | INTACT |
| | INTACT |
| | ROBUST PSEUDOGENE |
| | ROBUST PSEUDOGENE |
| | INTACT |
| | INTACT |
| | INTACT |
| | INTACT |
| | WEAK PSEUDOGENE |
| | INTACT |
| | WEAK PSEUDOGENE |
| | ROBUST PSEUDOGENE |
| | ROBUST PSEUDOGENE |
| | INTACT |
| | INTACT |
| | INTACT |
| | INTACT |
| | INTACT |
| | INTACT |
| | INTACT |
| | INTACT |
| | INTACT |
| | WEAK PSEUDOGENE |

| | |
|---|---|
| | WEAK PSEUDOGENE |
| | INTACT |
| | ROBUST PSEUDOGENE |
| | ROBUST PSEUDOGENE |
| | INTACT |
| | INTACT |
| | INTACT |
| | INTACT |
| | WEAK PSEUDOGENE |
| | INTACT |
| | INTACT |
| | INTACT |
| | INTACT |
| | INTACT |
| | INTACT |
| | INTACT |
| | INTACT |
| | INTACT |
| | INTACT |
| | INTACT |
| | INTACT |
| | INTACT |
| | WEAK PSEUDOGENE |
| | WEAK PSEUDOGENE |
| | INTACT |
| | INTACT |
| | INTACT |
| | INTACT |
| | ROBUST PSEUDOGENE |
| | WEAK PSEUDOGENE |
| | INTACT |
| | INTACT |
| | INTACT |
| | INTACT |
| | INTACT |
| | INTACT |
| | INTACT |
| | INTACT |
| | INTACT |
| | INTACT |
| | WEAK PSEUDOGENE |
| | WEAK PSEUDOGENE |
| | INTACT |
| | INTACT |
| | INTACT |
| | INTACT |
| | INTACT |
| | INTACT |

| | |
|---|---|
| | INTACT |
| | INTACT |
| | INTACT |
| | INTACT |
| | INTACT |
| | INTACT |
| | INTACT |
| | INTACT |
| | INTACT |
| | INTACT |
| | INTACT |
| | INTACT |
| | INTACT |
| | INTACT |
| | INTACT |
| | INTACT |
| | INTACT |
| | INTACT |
| | INTACT |
| | INTACT |
| | INTACT |
| | INTACT |
| | INTACT |
| | INTACT |
| | INTACT |
| | INTACT |
| | INTACT |
| | INTACT |
| | INTACT |
| | INTACT |
| | INTACT |
| | INTACT |
| | INTACT |
| | WEAK PSEUDOGENE |
| | WEAK PSEUDOGENE |
| | INTACT |
| | INTACT |
| | INTACT |
| | INTACT |
| | INTACT |
| | INTACT |
| | INTACT |
| | INTACT |
| | INTACT |
| | INTACT |
| | INTACT |
| | HLBOS-ONLY (NO CALL) |
| | HLBOS-ONLY (NO CALL) |

| | |
|---|---|
| | HLBOS-ONLY (NO CALL) |
| | HLBOS-ONLY (NO CALL) |
| | HLBOS-ONLY (NO CALL) |
| | HLBOS-ONLY (NO CALL) |
| | HLBOS-ONLY (NO CALL) |
| | HLBOS-ONLY (NO CALL) |
| | HLBOS-ONLY (NO CALL) |
| | HLBOS-ONLY (NO CALL) |
| | HLBOS-ONLY (NO CALL) |
| | HLBOS-ONLY (NO CALL) |
| | HLBOS-ONLY (NO CALL) |
| | HLBOS-ONLY (NO CALL) |
| | HLBOS-ONLY (NO CALL) |
| | HLBOS-ONLY (NO CALL) |
| | HLBOS-ONLY (NO CALL) |
| | HLBOS-ONLY (NO CALL) |
| | HLBOS-ONLY (NO CALL) |
| | HLBOS-ONLY (NO CALL) |
| | HLBOS-ONLY (NO CALL) |
| | HLBOS-ONLY (NO CALL) |
| | HLBOS-ONLY (NO CALL) |
| | HLBOS-ONLY (NO CALL) |
| | HLBOS-ONLY (NO CALL) |
| | HLBOS-ONLY (NO CALL) |
| | HLBOS-ONLY (NO CALL) |
| | HLBOS-ONLY (NO CALL) |
| | HLBOS-ONLY (NO CALL) |
| | HLBOS-ONLY (NO CALL) |
| | HLBOS-ONLY (NO CALL) |
| | HLBOS-ONLY (NO CALL) |
| | HLBOS-ONLY (NO CALL) |
| | HLBOS-ONLY (NO CALL) |
| | HLBOS-ONLY (NO CALL) |
| | HLBOS-ONLY (NO CALL) |
| | HLBOS-ONLY (NO CALL) |
| | HLBOS-ONLY (NO CALL) |
| | HLBOS-ONLY (NO CALL) |
| | HLBOS-ONLY (NO CALL) |
| | HLBOS-ONLY (NO CALL) |
| | HLBOS-ONLY (NO CALL) |
| | HLBOS-ONLY (NO CALL) |
| | HLBOS-ONLY (NO CALL) |
| | HLBOS-ONLY (NO CALL) |
| | HLBOS-ONLY (NO CALL) |
| | HLBOS-ONLY (NO CALL) |
| | HLBOS-ONLY (NO CALL) |
| | HLBOS-ONLY (NO CALL) |
| | HLBOS-ONLY (NO CALL) |

| | |
| --- | --- |
| | NO DATA |
| | NO DATA |
| | NO DATA |
| | NO DATA |
| | NO DATA |
| | NO DATA |
| | NO DATA |
| | NO DATA |
| | NO DATA |
| | NO DATA |
| | NO DATA |
| | NO DATA |
| | NO DATA |
| | NO DATA |
| | NO DATA |
| | INTACT |
| | NO DATA |
| | NO DATA |
| | NO DATA |
| | NO DATA |
| | NO DATA |
| | NO DATA |
