## Supplementary Table 7 for "Evolutionary Analysis of Interferon Epsilon Reveals Eutherian Origin, Pseudogenisation and Divergent Promoter Region Structure across Phylogeny"

| FEL/MEME site | Original alignment site | Reference AA position | Reference codon | Reference AA | Selection evidence |
| --- | --- | --- | --- | --- | --- |
| 18 | 113 | 31 | CAA | Q | Positive (MEME, nominal) |
| 22 | 118 | 36 | CAA | Q | Positive (FEL + MEME, nominal) |
| 34 | 130 | 48 | TTG | L | Purifying (FEL, FDR < 0.05) |
| 45 | 142 | 60 | TTT | F | Purifying (FEL, FDR < 0.05) |
| 48 | 145 | 63 | CCT | P | Purifying (FEL, FDR < 0.05) |
| 49 | 146 | 64 | CAG | Q | Positive (FEL, nominal) |
| 81 | 178 | 96 | ATT | I | Positive (FEL + MEME, nominal) |
| 114 | 213 | 130 | AAG | K | Positive (MEME, nominal) |
| 130 | 229 | 146 | ATG | M | Positive (MEME, nominal) |
| 132 | 231 | 148 | TTC | F | Purifying (FEL, FDR < 0.05) |
| 133 | 232 | 149 | CGA | R | Positive (MEME, nominal) |
| 145 | 246 | 163 | TGT | C | Positive (MEME, nominal) |
| 156 | 257 | 174 | CGA | R | Purifying (FEL, FDR < 0.05) |
| 157 | 258 | 175 | TGT | C | Purifying (FEL, FDR < 0.05) |
