## Supplementary Table 8 for "Evolutionary Analysis of Interferon Epsilon Reveals Eutherian Origin, Pseudogenisation and Divergent Promoter Region Structure across Phylogeny"

| Source | Motif_ID | Alt_ID |
| --- | --- | --- |
| JASPAR | MA0007.2 | AR |
| | MA0465.1 | CDX2 |
| | MA0024.1 | E2F1 |
| | MA0470.1 | E2F4 |
| | MA0473.1 | ELF1 |
| | MA0473.2 | ELF1 |
| | MA0473.3 | ELF1 |
| | MA0473.4 | ELF1 |
| | MA1483.1 | ELF2 |
| | MA1483.2 | ELF2 |
| | MA1483.3 | ELF2 |
| | MA0640.1 | ELF3 |
| | MA0640.2 | ELF3 |
| | MA0640.3 | ELF3 |
| | MA0641.1 | ELF4 |
| | MA0136.2 | ELF5 |
| | MA0028.1 | ELK1 |
| | MA0028.2 | ELK1 |
| | MA0028.3 | ELK1 |
| | MA0800.1 | EOMES |
| | MA1936.1 | ERF::FOXO1 |
| | MA0112.2 | ESR1 |
| | MA0112.3 | ESR1 |
| | MA0112.4 | ESR1 |
| | MA0258.1 | ESR2 |
| | MA0258.2 | ESR2 |
| | MA0141.3 | ESRRB |
| | MA0098.1 | ETS1 |
| | MA0098.2 | Ets1 |
| | MA0098.3 | ETS1 |
| | MA0098.4 | ETS1 |
| | MA0099.1 | Fos::Jun |
| | MA0099.2 | FOS::JUN |
| | MA0099.3 | FOS::JUN |
| | MA0099.4 | FOS::JUN |
| | MA0157.1 | FOXO3 |
| | MA0036.1 | GATA2 |
| | MA0036.2 | GATA2 |
| | MA0036.3 | GATA2 |
| | MA0036.4 | GATA2 |
| | MA0037.1 | GATA3 |
| | MA0037.2 | GATA3 |
| | MA0037.3 | GATA3 |
| | MA0037.4 | Gata3 |
| | MA0037.5 | Gata3 |
| | MA0050.1 | IRF1 |
| | MA0050.2 | IRF1 |

| | |
|---|---|
| MA0050.3 | Irf1 |
| MA0050.4 | Irf1 |
| MA0772.1 | IRF7 |
| MA0772.2 | IRF7 |
| MA0653.1 | IRF9 |
| MA0495.1 | MAFF |
| MA0496.1 | MAFK |
| MA0119.1 | NFIC::TLX1 |
| MA0105.1 | NFKB1 |
| MA0105.2 | NFKB1 |
| MA0105.3 | NFKB1 |
| MA0105.4 | NFKB1 |
| MA2327.1 | PGR |
| MA0107.1 | RELA |
| MA0079.1 | SP1 |
| MA0079.2 | SP1 |
| MA0079.3 | SP1 |
| MA0079.4 | SP1 |
| MA0079.5 | SP1 |
| MA0090.1 | TEAD1 |
| MA1121.1 | TEAD2 |
| MA0808.1 | TEAD3 |
| MA0809.1 | TEAD4 |
| MA0524.1 | TFAP2C |
| MA0106.1 | TP53 |
| ANDR.H14CORE.0.P.B | ANDR |
| ANDR.H14CORE.2.P.B | ANDR |
| ANDR.H14CORE.1.S.C | ANDR |
| AP2C.H14CORE.0.PSM.A | AP2C |
| ASCL2.H14CORE.0.PSM.A | ASCL2 |
| CDX2.H14CORE.0.PS.A | CDX2 |
| E2F1.H14CORE.0.P.B | E2F1 |
| E2F4.H14CORE.0.P.B | E2F4 |
| ELF1.H14CORE.0.PSM.A | ELF1 |
| MA1483.1 | ELF2 |
| MA1483.2 | ELF2 |
| ELF3.H14CORE.1.PM.A | ELF3 |
| ELF3.H14CORE.0.S.B | ELF3 |
| ELF4.H14CORE.0.PS.A | ELF4 |
| ELF4.H14CORE.1.M.B | ELF4 |
| ELF5.H14CORE.0.PSM.A | ELF5 |
| ELF5.H14CORE.1.S.B | ELF5 |
| ELK1.H14CORE.0.PSM.A | ELK1 |
| EOMES.H14CORE.0.PSM.A | EOMES |
| ESR1.H14CORE.0.P.B | ESR1 |
| ESR1.H14CORE.1.P.B | ESR1 |
| ESR2.H14CORE.0.P.B | ESR2 |

| | | |
| --- | --- | --- |
| | ESR2.H14CORE.1.P.B | ESR2 |
| | ETS1.H14CORE.1.P.B | ETS1 |
| HOCOMOCO | ETS1.H14CORE.0.S.B | ETS1 |
| | FOXO1.H14CORE.0.PS.A | FOXO1 |
| | FOXO3.H14CORE.0.PS.A | FOXO3 |
| | GATA2.H14CORE.0.PSM.A | GATA2 |
| | GATA2.H14CORE.1.P.B | GATA2 |
| | GATA3.H14CORE.0.PS.A | GATA3 |
| | GATA3.H14CORE.1.SM.B | GATA3 |
| | IRF1.H14CORE.0.P.B | IRF1 |
| | IRF7.H14CORE.0.S.B | IRF7 |
| | IRF7.H14CORE.1.SM.B | IRF7 |
| | IRF9.H14CORE.0.PSM.A | IRF9 |
| | MAFF.H14CORE.0.PSM.A | MAFF |
| | MAFK.H14CORE.0.PS.A | MAFK |
| | NFKB1.H14CORE.0.PS.A | NFKB1 |
| | P53.H14CORE.0.P.B | P53 |
| | PRGR.H14CORE.0.P.B | PGR |
| | PRGR.H14CORE.1.P.B | PGR |
| | REL.H14CORE.0.P.B | RELA |
| | SP1.H14CORE.0.P.B | SP1 |
| | SP1.H14CORE.1.SM.B | SP1 |
| | SP1.H14CORE.2.P.B | SP1 |
| | TEAD1.H14CORE.0.PSM.A | TEAD1 |
| | TEAD2.H14CORE.0.PSM.A | TEAD2 |
| | TEAD3.H14CORE.0.PS.A | TEAD3 |
| | TEAD4.H14CORE.0.PS.A | TEAD4 |
